# A Wnt/β-Catenin–Related Transcriptional Signature and LEF1 Expression Improve Adrenocortical Carcinoma Classification and Reveal Immune Suppression

**DOI:** 10.64898/2026.12.18.775200

**Authors:** Laura Fancello, Justine Cristante, Josiane Denis, Nadia Cherradi, Laurent Guyon

## Abstract

Aberrant activation of the Wnt/β-Catenin pathway is frequently observed in adrenocortical carcinoma (ACC) and is associated with poor patient survival. Large genomic studies have identified somatic activating mutations in the CTNNB1 gene, coding for β-Catenin, or inactivating alterations in negative regulators of the pathway. However, many aggressive tumors present aberrant Wnt/β-Catenin pathway activation in absence of such genetic alterations. In clinical practice, β-Catenin immunostaining is employed to infer β-Catenin protein localization and thereby pathway activation, but it is challenging to interpret. In this study, we propose the use of LEF1 expression or a 9-gene transcriptional signature to more accurately assess the Wnt/β-Catenin pathway activation status in ACC. We further exploit this signature to infer Wnt/β-Catenin pathway activation and characterize the associated transcriptional changes across a broader range of transcriptomic datasets than would be possible using somatic mutations or β-Catenin protein localization alone (n = 267 patients), an important advantage in the context of a rare malignancy such as ACC. Our analyses reveal that Wnt/β-Catenin pathway activation is associated with MYC-driven transcriptional programs and reduced immune response, independent of cortisol excess. Furthermore, they point to novel candidate β-Catenin transcriptional targets in adrenocortical carcinoma.

## INTRODUCTION

Adrenocortical carcinoma (ACC) is a rare and aggressive cancer of the adrenal cortex. Aberrant activation of the Wnt/β-Catenin signaling is observed in nearly 40% of ACC cases and is associated to poor prognosis. Activating mutations in the CTNNB1 gene, encoding β-Catenin, occur in about 16% of tumors, while inactivating mutations or deletions affecting the negative regulators of Wnt/β-Catenin signaling, ZNRF3 and APC, are found in up to 21% and 3% of tumors, respectively). Together, these alterations rank among the most frequent genetic events in ACC according to pangenomic studies (Assié et al. 2014; Zheng et al. 2016). Gain-of-function mutations in CTNNB1 gene lead to β-Catenin protein stabilization and nuclear import with subsequent constitutive activation of transcription of β-Catenin target genes by the members of the T-cell factor/lymphoid enhancer factor (TCF/LEF) complex (TCF7L1, TCF7L2, LEF1, TCF7). Nonetheless, several tumors present aberrant Wnt/β-Catenin pathway activation in the absence of such alterations (Tissier et al. 2005; Gaujoux et al. 2011). Alternatively, immunostaining of β-catenin protein can be used to identify tumors with aberrant activation of the Wnt/β-catenin pathway, as in such tumors β-catenin translocates from the cell membrane to the nucleus. β-Catenin protein immunodetection is widely used in diagnostics. However, accurately quantifying nuclear versus membrane localization can be challenging. Therefore, developing complementary strategies to more effectively capture and characterize Wnt/β-catenin pathway activation states in ACC tumors would be highly valuable. In a research context, such approaches could facilitate the investigation of pathway activation across a broader range of datasets, independently of the availability of somatic alteration data or β-catenin immunostaining results. This is particularly important given the rarity of this cancer type and the consequent limitations in sample availability.

We recently observed that mRNA expression levels of LEF1, a member of the TCF/LEF transcriptional complex and a canonical transcriptional target of Wnt/β-Catenin signaling, may represent a valuable marker of the pathway activity in ACC (Cristante et al. 2023). Similarly, LEF1 protein immunostaining has recently been proposed as a marker of Wnt/β-catenin pathway activity in other cancer types, owing to its more straightforward interpretation compared with assessing nuclear versus membranous β-catenin immunostaining (Hewer et al. 2024; Ranade et al. 2025). In this work, we confirm the potential of LEF1 gene expression as a surrogate marker of Wnt/β-Catenin pathway activation in ACC and additionally propose the use of a broader transcriptional signature. We show that such a transcriptional signature allows to identify adrenocortical carcinomas with aberrant Wnt/β-Catenin pathway activation, even in cases driven by alterations other than the well-known CTNNB1 and ZNRF3 gene mutations. Furthermore, it allows to investigate transcriptional changes associated with Wnt/β-Catenin pathway activation in a larger panel of transcriptomes than the few for which somatic alterations or β-Catenin localization are available to determine the Wnt/β-Catenin pathway activation status. In particular, it enabled us to highlight the association between Wnt/β-Catenin pathway activation and downregulation of the immune response, independently of cortisol excess. Finally, we exploited the signature to identify novel candidate transcriptional targets of the Wnt/β-Catenin pathway in ACC, to gain deeper insight into the effects of pathway activation and uncover potential therapeutic targets.

## RESULTS

### LEF1 mRNA expression level is a reliable proxy for Wnt/β-Catenin pathway activation

In a previous work exploring the expression of microRNAs in ACC, we showed that miR-139 levels are increased in tumors with aberrant Wnt/β-Catenin pathway activation and that LEF1 mRNA levels are better associated with this increase than the mutational status of the Wnt/β-Catenin pathway (Cristante et al. 2023). LEF1 is both a canonical transcriptional target of the Wnt/β-Catenin pathway and a transcription factor mediating the pathway activation effects. Our previous results suggest that LEF1 may represent a convenient marker for Wnt/β-Catenin pathway activation in ACC. To corroborate this hypothesis, we directly evaluated the power of LEF1 mRNA expression to discriminate between tumors according to their Wnt/β-Catenin pathway activation status. We analyzed two ACC transcriptomes for which the Wnt/β-Catenin pathway activation can be inferred from CTNNB1 or ZNRF3 somatic alterations (Assié et al. 2014; Zheng et al. 2016), and an additional one for which the Wnt/β-Catenin pathway activation status is provided by β-Catenin protein nuclear localization (Heaton et al. 2012) (Supp Table 1). We found that LEF1 expression is distributed according to two different modes between tumors with or without known mutations in CTNNB1 (or between tumors with nuclear or membranous localization of β-Catenin). LEF1 effectively discriminated these two groups, achieving an AUC-ROC of 0.82–0.86 (**Figure 1A**). On the contrary, tumors presenting ZNRF3 alterations have intermediate LEF1 levels and weaker upregulation of β-Catenin targets, consistent with previous observations (Assié et al. 2014; Basham et al. 2019) (**Figure 1A** and Supp Figure 1). Moreover, high LEF1-expressing tumors present a significant upregulation of known β-Catenin targets, as well as a significant enrichment in the Wnt/β-Catenin pathway genes (Supp Figure 2A-B). In addition, genes upregulated in tumors with high LEF1 expression are enriched for Transcription Factor Binding Sites (TFBS) recognized by the TCF/LEF complex -the downstream transcriptional effector of the Wnt/β-Catenin pathway (Supp Table 2) -indicating that their increased expression is driven by activation of Wnt/β-Catenin signaling.

**Figure 1.**
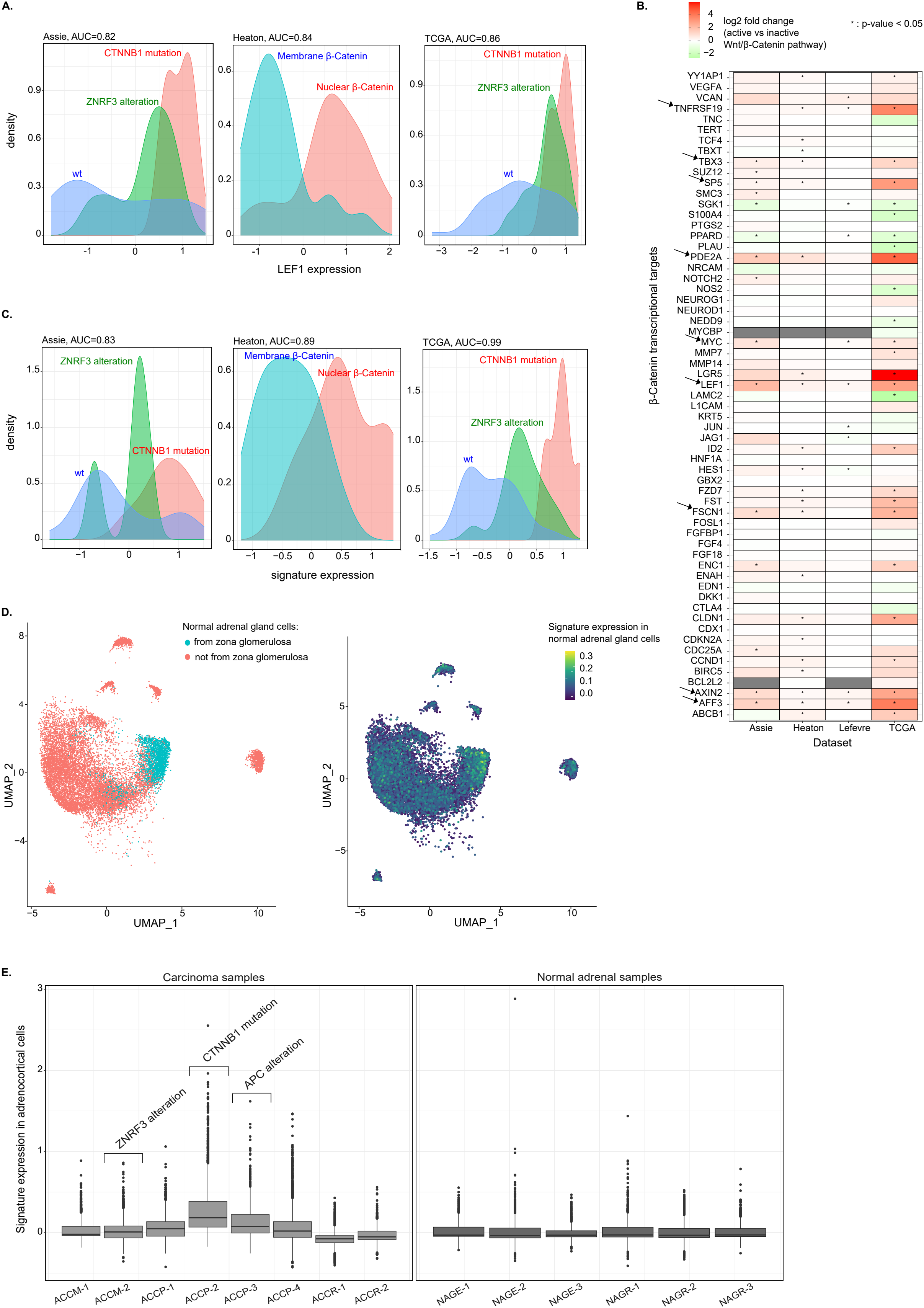
Identification of a 9-gene transcriptional signature of Wnt/β-Catenin pathway activation in ACC. **A.** Density plots representing the distribution of LEF1 expression across tumors grouped by known Wnt/β-Catenin pathway activation status (based on CTNNB1 and ZNRF3 somatic alterations or based on β-Catenin localization). ROC AUC is indicated. **B.** Expression changes of well-known β-Catenin targets between samples with Wnt/β-Catenin pathway activation (tumors with CTNNB1 mutation in Assié and TCGA datasets, or tumors with β-Catenin nuclear accumulation in Heaton dataset, or H295R cells with constitutive CTNNB1 expression in Lefevre dataset) or not (tumors with wild type CTNNB1 in Assié and TCGA datasets, or tumors with β-Catenin membrane localization in Heaton dataset, or H295R cells with β-Catenin inactivation by shRNA in Lefevre dataset). Arrows highlight the nine β-Catenin transcriptional targets that were found to be significantly upregulated in the majority of the datasets and thus included in the signature (p-value <0.05). **C.** Density plots representing the distribution of the signature mean expression across CTNNB1-mutated tumors (or tumors with β-Catenin nuclear accumulation) and tumors with wild type CTNNB1 (or with β-Catenin membrane localization). ROC AUC is indicated. **D.** Signature expression in adrenocortical cells from the zona glomerulosa, in the normal adrenal gland, based on single-nuclei RNA-seq (Tourigny et al. dataset). Left panel, UMAP showing adrenocortical cells of the zona glomerulosa (according to cell type annotation from the original article associated to the single-nuclei RNA-seq dataset). Right panel, UMAP representing the same single cells, colored by signature expression levels. **E.** Signature expression, based on single-nuclei RNA-seq (Tourigny et al. dataset), in adrenocortical cells from different tumors, including three tumors harboring a CTNNB1, ZNRF3 or APC mutation, and from normal adrenal glands.

### Construction and validation of a transcriptional signature to assess the Wnt/β-Catenin pathway activation

Although these findings support the relevance of LEF1 and highlight the clinical utility of a single-gene marker, we sought to identify a transcriptional signature of Wnt/β-catenin pathway activation, which is expected to provide greater robustness than a single-gene approach (Brueffer et al. 2018; Su et al. 2021; Bustamante Eduardo et al. 2019) and to be more suitable for use in sparse single-cell RNA-seq data. We built the signature using a simple empirical approach: we chose the most consistently upregulated β-Catenin transcriptional targets (p-value <0.05) in tumors with known Wnt/β-Catenin pathway activation across the three already mentioned transcriptomes from ACC tumors and a supplementary one from a H295R cell line engineered to repress β-Catenin expression using shRNA. Given the intermediate phenotype observed by us and others in tumors harboring ZNRF3 alterations, these cases were excluded from the analysis. We therefore compared tumors with Wnt/β-catenin pathway activation—defined by CTNNB1 mutations or nuclear β-catenin localization—with tumors that were CTNNB1 wild type and exhibited membranous β-catenin localization. Based on these criteria, we defined a 9-gene transcriptional signature (AFF3, AXIN2, FSCN1, LEF1, MYC, PDE2A, SP5, TBX3, TNFRSF19) (**Figure 1B**, Supp Figure 1). Then, we separated tumors by signature levels (mean log2-transformed normalized expression of signature genes) based on the median cut-off. As expected, tumors expressing the highest signature levels present a significant upregulation of β-Catenin target genes (included or not in the signature) and a positive enrichment in the Wnt/β-Catenin pathway (Supp Figure 2C-D). Notably, the set of all genes upregulated in high signature-expressing tumors compared to low signature-expressing tumors is enriched in TFBS of the TCF/LEF complex, suggesting that the TCF/LEF complex may be a major driver of their overexpression (Supp Table 3). To prevent highly expressed genes to drive the signature signal, gene expression data were standardized using Z-score transformation. The signature was defined as the mean Z-score of the signature genes and was used for all subsequent bulk transcriptome analyses. We found that the expression of this signature effectively discriminates tumors according to their Wnt/β-Catenin pathway activation status, with AUC-ROC values ranging from 0.83 to 0.99 (**Figure 1C)**.

Given the ability of LEF1 and the gene signature to stratify tumors based on their Wnt/β-Catenin pathway activation status, we investigated whether we could achieve the same performance using the expression of other β-Catenin targets (AXIN2, LGR5, MYC, AFF3, PDE2A), of other key actors of the Wnt/β-Catenin pathway (CTNNB1, ZNRF3, APC) or other transcription factors of the TCF/LEF complex (TCF7, TCF7L1, TCF7L2). We therefore tested the mean expression of a set of 61 known β-Catenin targets or of a set of 151 actors of the Wnt/β-Catenin pathway from KEGG. Overall, the signature demonstrated superior and more consistent performance across datasets compared with all other tested genes or gene sets (Supp Figure 3). LEF1, as well as the well-known β-Catenin canonical target AXIN2, also showed a strong and robust performance (Supp Figure 3).

We additionally validated the use of the signature on a publicly available single-nucleus RNA-seq dataset (Tourigny et al. 2024), based on the following two assumptions: *i.* higher scores of the Wnt/β-Catenin pathway activation are expected for steroidogenic cells from the zona glomerulosa in the normal adrenal gland, *ii.* higher scores of the Wnt/β-Catenin pathway activation are expected in steroidogenic cells from tumors with an activating CTNNB1 mutation. We therefore evaluated the signature at the single-nucleus level using Seurat’s *AddModuleScore* function, which showed higher scores in zona glomerulosa cells from normal adrenal glands, as well as in steroidogenic cells from the CTNNB1-mutated tumor (**Figure 1D-E**).

Finally, we investigated the signature performance in other cancer types known to be affected by aberrant activation of the Wnt/β-Catenin pathway and observed variable classification power depending on cancer types (**Supp Figure 4A**). We could achieve a better performance for the poorly classified SKCM and PAAD cancer types by using a more generalizable signature, consisting of the β-Catenin transcriptional targets that are consistently upregulated in CTNNB1-mutated tumors across cancer types in TCGA datasets (**Supp Figure 4A-D**). These results underline the specificity of the signature developed for ACC, not to be used for a multi-cancer application, despite its very high performance for the LIHC and UCEC cancer types.

### The signature allows to better identify tumors with Wnt/β-Catenin pathway activation

Previous studies have reported that nuclear β-Catenin accumulation is observed in a higher proportion of tumors than can be accounted for by alterations in CTNNB1, ZNRF3, or the less frequent APC alterations (Gaujoux et al. 2011; Tissier et al. 2005), suggesting that other still unknown mechanisms lead to the activation of the pathway. Alternatively, nuclear β-Catenin accumulation may be used as a marker, although its assessment by immunohistochemistry is challenging and requires expert interpretation (Van Aalten et al. 2011). Therefore, the use of the above-defined signature may enable the classification of tumors according to their Wnt/β-Catenin pathway activation status. To verify this hypothesis, we employed the three previously described tumor transcriptomes and compared LEF1 and the signature expression with the known activation status of the Wnt/β-Catenin pathway (as defined by CTNNB1 or ZNRF3 alterations or β-Catenin accumulation). As expected, samples with a known mutation almost all harbored high levels of both LEF1 and the signature (**Figure 2A**). However, a subset of tumors shows no CTNNB1 or ZNRF3 alterations despite high expression levels of the signature and of LEF1; notably, many of these tumors are also associated with poor survival, a feature commonly linked to Wnt/β-Catenin pathway activation (the green triangles in the top right of **Figure 2A**). This suggests a potential misclassification of their Wnt/β-Catenin pathway activation status when using CTNNB1 and ZNRF3 alterations. We therefore conducted a genome-wide analysis of mutations and copy number alterations reported in these tumors to identify additional genomic events that may drive Wnt/β-Catenin pathway activation, using the two datasets for which such data were available. We observed that one of the potentially misclassified TCGA tumors harbors an inactivating mutation on APC, a gene coding for a member of the β-Catenin destruction complex whose inactivation is a well-known but infrequent cause of β-Catenin stabilization and activation in ACC (Gaujoux et al. 2010; Assié et al. 2014) (**Figure 2A**). Furthermore, in the Assié dataset, two patients express low signature and LEF1 levels, despite ZNFR3 alterations. Closer analysis revealed that such alterations are missense mutations of uncertain functional impact, predicted to be benign to moderate. It can be speculated that these mutations are unlikely to cause a relevant ZNRF3 inactivation, so that the corresponding tumors have no or very weak Wnt/β-Catenin pathway activation, as indicated by the low signature and LEF1 expression levels (**Figure 2A**). Finally, we observed that, when performing a classical differential expression analysis between tumors with or without CTNNB1 activating mutations (excluding tumors with ZNRF3 alterations) in the Assié dataset, none of the canonical β-Catenin targets were significantly (FDR<0.1) upregulated in CTNNB1 mutant tumors, which was unexpected. Interestingly, when repeating the analysis after excluding the five potentially misclassified tumors (i.e. wild type for both CTNNB1 and ZNRF3 but exhibiting high signature expression), we identified thirteen canonical β-Catenin targets significantly (FDR<0.1) upregulated in the CTNNB1 mutant tumors, including eight targets not included in the signature (**Supp Table 4**). Taken together, these findings highlight the value of the signature for identifying patients with Wnt/β-Catenin pathway activation.

**Figure 2.**
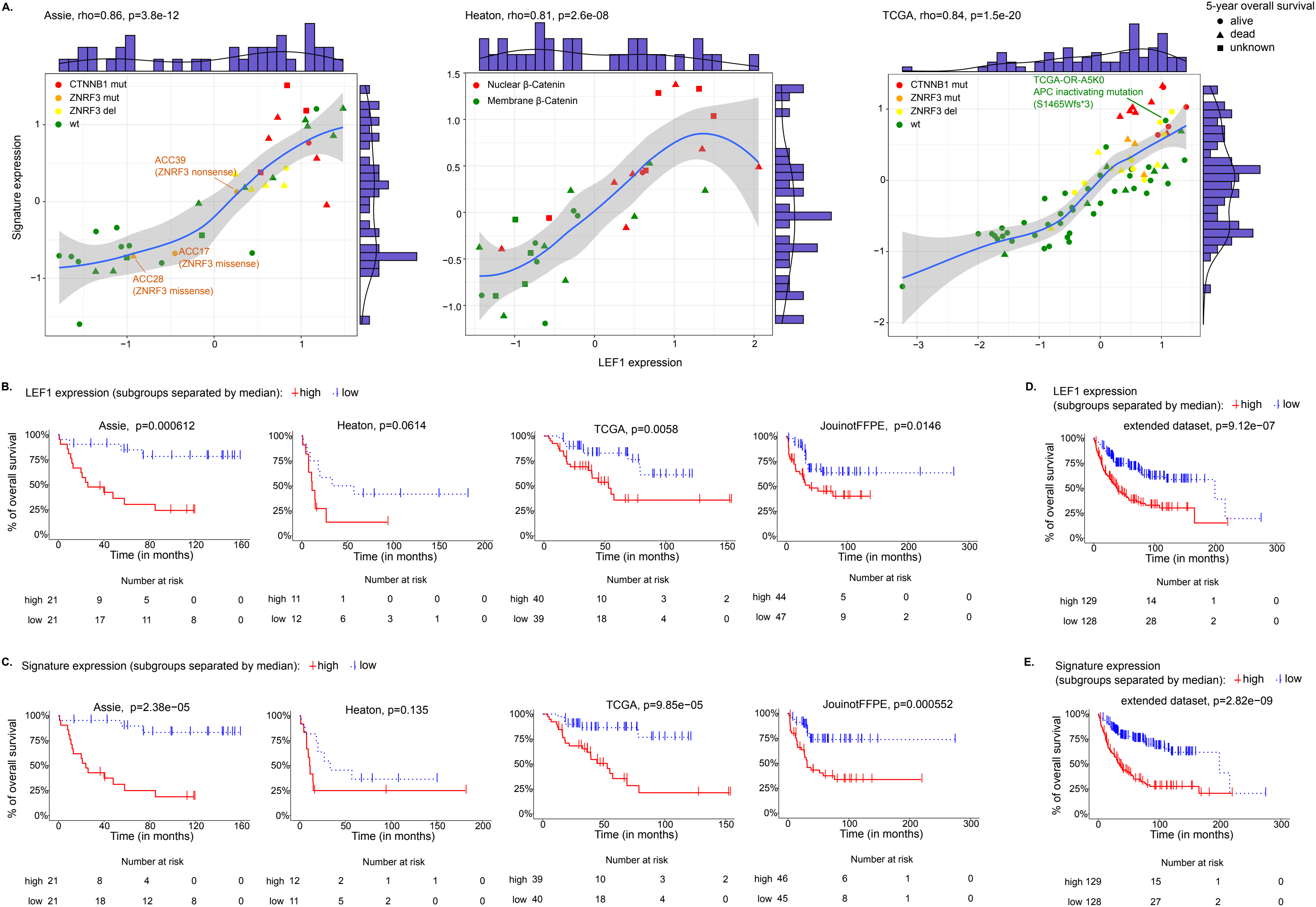
The signature allows to better identify patients with Wnt/β-Catenin pathway activation. **A.** Scatter plots showing the correlation between LEF1 expression and the signature score in ACC tumors from the Assié (left), Heaton (middle) and TCGA (right) transcriptome datasets. Each tumor is colored according to its known β-Catenin status, based on CTNNB1 and ZNRF3 somatic alterations or on β-Catenin nuclear localization. An APC mutation potentially accounting for Wnt/β-Catenin pathway activation in a tumor with high signature and LEF1 expression despite the absence of CTNNB1 or ZNRF3 alterations, was also identified. BLOSUM (version BLOSUM100) and AlphaMissense (version 03-July-2024) predictions were obtained from Varsome human genomic variant search engine, (https://varsome.com/), while the Polyphen2 prediction was retrieved from the original article associated with the Assié dataset. **B-C.** Kaplan-Meier curves representing patients’ overall survival rates depending on LEF1 (**B.**) or the signature (**C.**) expression levels in the Assié, Heaton, TCGA and JouinotFFPE datasets. **D-E.** Kaplan-Meier curves representing patients’ overall survival rates depending on LEF1 (**D.**) or the signature (**E.**) expression levels in the extended dataset built by concatenating public ACC transcriptomes for which clinical data was available.

Further supporting their use as markers of the Wnt/β-Catenin pathway activation, the expression of LEF1 and of the signature were significantly associated with decreased overall survival in the Assié and TCGA datasets, and confirmed in an additional ACC transcriptome for which a sufficient number of tumors and overall survival data were available (**Figure 2B-C**, Supp Table 1). This is expected for markers of the Wnt/β-Catenin pathway activation, since the pathway activation was reported as an independent prognostic factor of overall survival in ACC patients (Maharjan et al. 2018; Gaujoux et al. 2011). To increase the statistical power, we collected all publicly available ACC transcriptomic datasets that met the following criteria: a minimum of 15 primary tumor samples from adult patients (Supp Table 1). We gathered six transcriptomes, from RNA-seq or microarray technology, for a total of 267 samples. Then, we Z-score transformed gene expression values from each of the six collected transcriptomes and incorporated them into a single extended dataset. Notably, no detectable batch effects were observed according to dataset origin, high-throughput technology (RNA-seq or microarray), or microarray platform **(Supp. Figure 5A)**. Principal component analysis further revealed a continuous gradient of signature expression along the first principal component, which was consistent with the known Wnt/β-catenin pathway activation status, as determined from somatic alterations or β-catenin nuclear localization when available **(Supp. Figure 5B)**. Finally, we performed survival analyses on all samples with available overall survival information (n=257, as 10 lacks survival information) from the extended dataset. As expected, the association of LEF1 and the signature expression with overall survival in the extended dataset appears even clearer (**Figure 2D-E**).

### The Wnt/β-Catenin pathway activation signature correlates with immune response downregulation, regardless of cortisol excess

We next characterized the pathways associated with Wnt/β-Catenin pathway activation in ACC primary tumors by analyzing the largest available number of tumors as gathered in the extended dataset combining six different public ACC transcriptomic cohorts, for a total of 267 tumors. This nearly doubled the number of samples that could be classified for Wnt/β-catenin pathway activation compared with relying solely on somatic alterations or β-catenin localization (**Supp Table 1**).

To identify the molecular pathways associated with and likely elicited by Wnt/β-Catenin pathway activation, we computed the correlation between the expression of each gene and the signature, and performed Gene Set Enrichment Analysis (GSEA) on genes ranked by correlation values. GSEAs on gene-signature correlation values are meant to identify which sets of genes are collectively enriched towards positive or negative correlations with the signature, namely the pathways most positively or negatively associated with Wnt/β-Catenin pathway activation and potentially driven by this activation. As expected, among significantly (FDR<0.1) enriched pathways positively associated with Wnt/β-Catenin pathway activation, we found the Wnt/β-Catenin pathway, as well as cell cycle and proliferation-related pathways (*Hallmark_G2M_checkpoint*, *Hallmark_Mitotic_Spindle*) and the epithelial to mesenchymal transition process, already known to be elicited by Wnt/β-Catenin pathway activation (Gaujoux et al. 2013; Penny et al. 2023) (**Figure 3A**). Interestingly, we also identified additional transcriptional programs associated with Wnt/β-catenin pathway activation. In particular, the positive association with MYC target gene sets suggests that Wnt/β-catenin activation extends beyond MYC induction to a broader MYC-driven transcriptional program, while several immune-related gene sets, including the inflammatory response, were negatively associated with pathway activation. (**Figure 3A**).

**Figure 3.**
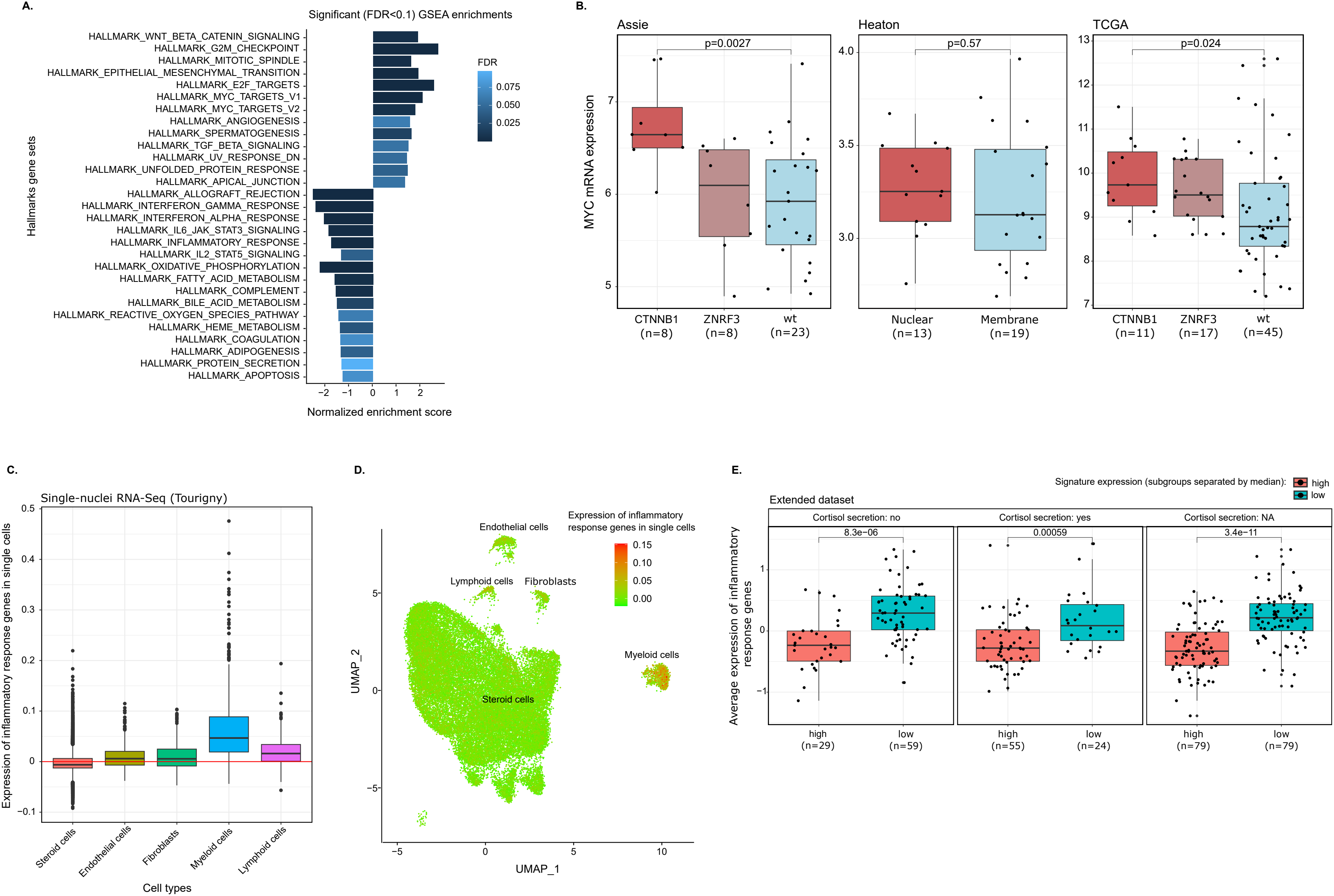
Use of the signature to investigate pathways associated with Wnt/β-Catenin pathway activation. **A.** Overview of the significant (FDR<0.1) positive or negative gene set enrichments in tumors with Wnt/β-Catenin pathway activation. Enrichments were calculated by GSEA on genes ranked by decreasing Pearson correlation with the signature expression, using the Hallmarks gene sets from the Molecular Signatures Database. **B.** Boxplots representing MYC mRNA expression depending on the known Wnt/β-Catenin pathway activation status (based on somatic mutations or β-Catenin nuclear accumulation), for the three tumor transcriptomes for which this information was available. P-values for the comparison between β-Catenin active tumors (*CTNNB1* or *nuclear*) versus inactive tumors (*wt* or *membrane*) were calculated by Wilcoxon test. *CTNNB1*: with somatic mutations on CTNNB1; *ZNRF3*: with somatic mutations or deletions on ZNRF3; *wt*: wild type for CTNNB1 and ZNRF3; *nuclear*: with β-Catenin nuclear localization; *membrane*: with β-Catenin membrane localization. **C-D.** Expression of inflammatory response genes in single-cell populations from ACC single-nuclei RNA-seq. The considered inflammatory response genes are only those most driving the inflammatory response-negative enrichment in association with Wnt/β-Catenin pathway activation (*e.g.,* genes of the Hallmark gene set in the leading edge of the negative enrichment resulting from GSEA on genes ordered by correlation with the signature). A module score for these genes was calculated from single-nucleus RNA-seq data (Tourigny et al. dataset) using Seurat’s AddModuleScore function and visualized on UMAPs (**C.**) and boxplots (**D.**). Cell type annotation was obtained from the original article associated with the single-nuclei RNAseq data. **E.** Boxplots showing the average Z-score expression of inflammatory response genes in six ACC bulk transcriptomes, depending on the signature expression levels and the presence or absence of cortisol secretion. The considered inflammatory response genes are those most driving the negative enrichment of inflammatory response in association with Wnt/β-Catenin pathway activation in bulk transcriptomes (genes of the Hallmark gene set in the leading edge of the negative enrichment resulting from GSEA on genes ordered by correlation with the signature). Reported p-values were calculated using the Wilcoxon test.

**Figure 4.**
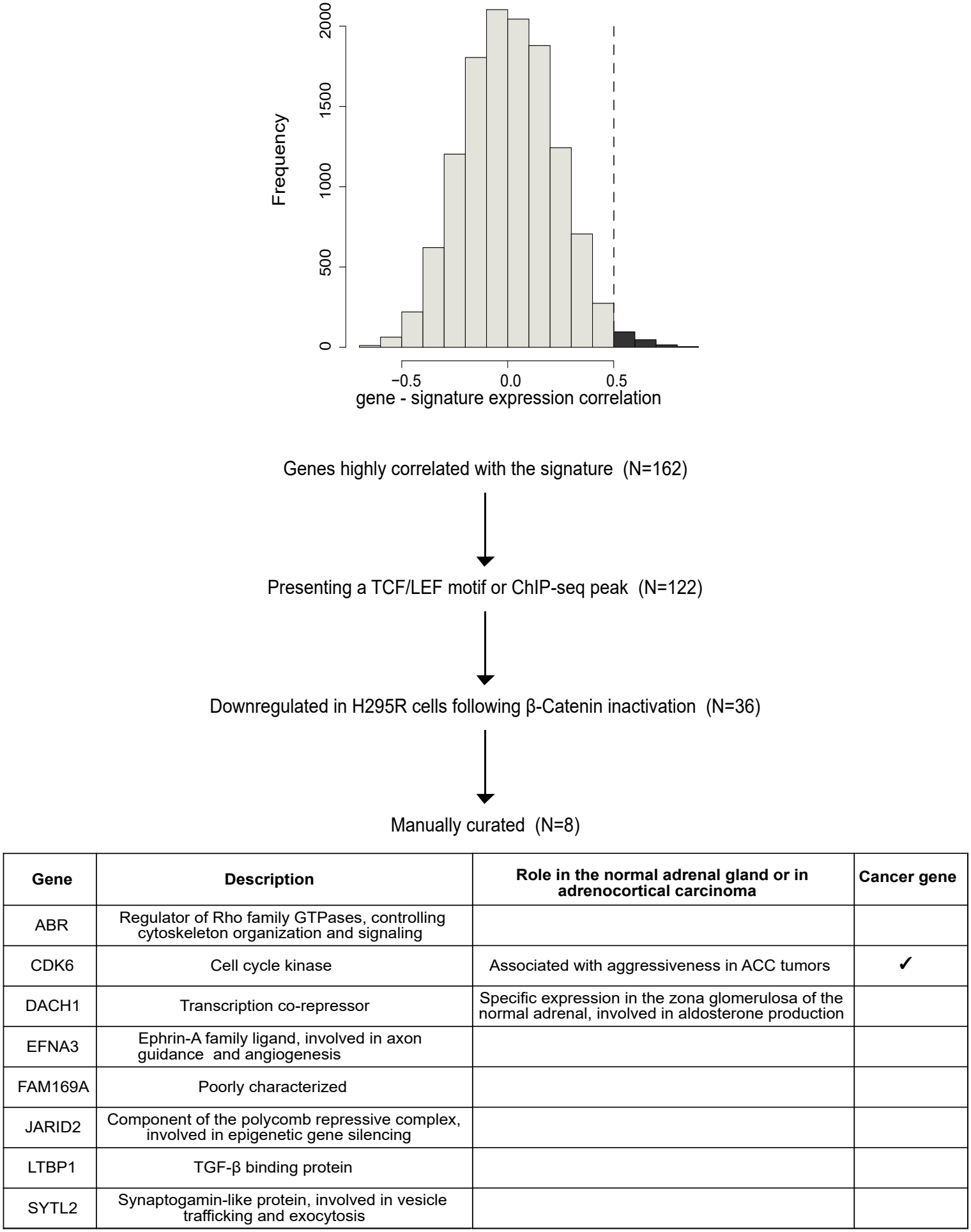
Identification of novel candidate β-Catenin targets in ACC. Criteria used to select novel candidate β-Catenin targets in ACC and description of the eight candidates identified.

The contribution of MYC to ACC oncogenesis has received limited attention, as MYC mutations or copy-number alterations have not been reported in ACC tumors, and MYC expression has even been found to be lower in malignant ACCs than in benign adrenocortical adenomas (ACAs) (Giordano et al. 2009; de Reyniès et al. 2009; Tömböl et al. 2009; Szabó et al. 2010). We similarly observed a reduced MYC mRNA expression in ACCs compared to ACAs and the normal adrenal (**Supp Figure 6A**), but we also found that, within ACCs, MYC expression is significantly higher in tumors with Wnt/β-Catenin pathway activation assessed using somatic alterations (**Figure 3B**). Moreover, MYC mRNA expression was significantly reduced in H295R cells following shRNA-mediated β-catenin inactivation, as shown by both publicly available microarray data and quantitative PCR (**Supp Figure 6B-C**). Consistent with this finding, MYC targets are positively enriched in tumors with Wnt/β-Catenin pathway activation, whether assessed using somatic alterations and β-Catenin nuclear localization or signature expression (**Figure 3A**, **Supp Figure 6D**). As expected, these genes were collectively downregulated in H295R cells following β-catenin inactivation, consistent with MYC being a well-established transcriptional target of β-catenin signaling (**Supp Figure 6E**).

Another notable finding was the downregulation of several immune-related gene sets (*Allograft rejection, Interferon alpha response, Interferon gamma response, IL6-JAK-STAT3 signaling, Inflammatory response, IL2-STAT5 signaling*) with increasing signature expression, which was confirmed in individual datasets based on CTNNB1 mutations or β-Catenin nuclear accumulation (**Figure 3A, Supp Figure 7A-B**). In ACC, an anti-correlation between Wnt/β-Catenin pathway activity and immune cell infiltration, especially CD8+ cells, was observed by both immunostaining and deconvolution analyses (Luke et al. 2019; Liu et al. 2018; Thorsson 2018). Moreover, a reduction in the inflammatory macrophages signature in the ACC C1A subtype, enriched in alterations of the Wnt/β-Catenin pathway, was previously reported (Jouinot et al. 2025). However, direct mechanistic data on the link between Wnt/β-Catenin pathway activation and immune response are incomplete in ACC. This link was instead better described in hepatocellular carcinoma and melanoma, where Wnt/β-Catenin pathway activation was found to impair dendritic cell recruitment, leading to little T cell infiltration and thus reduced IFN-γ levels (Spranger, Bao, and Gajewski 2015; Xiao, Mo, and Tu 2020; Ruiz de Galarreta et al. 2020; Yaguchi et al. 2012). Our analysis highlights a downregulation of interferon gamma response and of the IL2-STAT5 signaling involved in T cell activation following WNT/β-catenin pathway activation, which suggests that similar mechanisms may occur in ACC. Furthermore, we find a collective downregulation of inflammatory response genes in association with increasing signature expression (**Supp Figure 7B**). We then examined which cell populations express these inflammatory response genes based on publicly available single-cell RNA-seq data (Tourigny et al. 2024), and we could observe that they are mainly expressed by myeloid cells (**Figure 3C-D**). Therefore, we speculate that the downregulation of inflammatory genes observed in bulk data is likely due to a decrease in the fraction of inflammatory myeloid cells or, more specifically, inflammatory macrophages. Our data confirm previous reports on the reduced inflammatory macrophage signature in the ACC C1A subtype (Jouinot et al. 2025) but it also more directly links it to the Wnt/β-Catenin pathway activation, rather than the molecular subtype. Immune escape in ACC could also be triggered by glucocorticoid excess: notably an association between glucocorticoid excess and lower macrophage fraction and, more generally, lower immune infiltration, was reported in ACC, mainly based on classical deconvolution techniques on TCGA data (Muzzi et al. 2021; Wu et al. 2023). Since tumors with Wnt/β-Catenin pathway alterations are prevalent among those with glucocorticoid excess, it is debated whether the association between Wnt/β-Catenin pathway activation and immune response downregulation is only due to concurrent glucocorticoid excess or, at least in part, directly attributable to the Wnt/β-Catenin pathway (Maier et al. 2025). Therefore, we exploited the large number of samples present in the extended datasets to investigate the expression of these immune-related gene sets in ACC tumors, considering both Wnt/β-Catenin pathway activation and secretion of cortisol, the main glucocorticoid steroid hormone produced by the adrenal glands. We observed a significant downregulation of the considered immune-related gene sets in tumors with high signature expression (*e.g.*, with Wnt/β-Catenin pathway activation) both in the group with cortisol excess and in the group without (**Figure 3E, Supp. Figure 7C)**. These findings support a direct association between the Wnt/β-Catenin pathway activation and the reduced immune response, irrespective of cortisol excess.

Overall, our analysis opens the hypothesis of a potential role of MYC in ACCs with aberrant Wnt/β-Catenin pathway activation and of important changes in tumor microenvironment in terms of reduced immune response, notably inflammation, directly associated with Wnt/β-Catenin pathway activation.

### The Wnt/β-catenin signature reveals eight novel candidate β-catenin targets

Finally, we used the signature expression in public ACC transcriptomes to identify novel candidate β-Catenin transcriptional targets in ACC. To this end, we first picked out the genes most positively correlated with the signature (Pearson correlation > 0.5). We then assessed whether these genes were enriched in TCF/LEF transcription factor binding sites, using both known binding motifs and publicly available ChIP-seq datasets. Indeed, such an enrichment would be expected if the genes strongly correlated with the signature are preferentially regulated by β-Catenin. Therefore, we selected genes: *i.* highly correlated with the signature, *ii.* presenting evidence of a TFBS recognized by the TCF/LEF complex transcription factors, *iii.* showing reduced expression following β-Catenin inactivation in H295R cells (**Figure 4**). This filtering strategy yielded 36 candidate β-catenin targets (**Supp Table 5**). Nine of these genes have previously been reported as β-catenin transcriptional targets (AFF3, AXIN2, LEF1, TNFRSF19, CLDN1, VCAN, NKD1, ISM1 and BMP4). Importantly, the latter five are not included in the signature used for this analysis, providing an internal positive control for our approach. We further refined this list by a manual curation. Candidate genes were retained only when a TCF/LEF ChIP-seq peak overlapped a known TCF/LEF binding motif located upstream of the target gene, within a few kilobases of the transcription start site. After excluding already known β-catenin targets, we obtained a list of 8 novel candidate β-Catenin transcriptional targets in ACC (**Figure 4**). Further reinforcing the hypothesis that their expression is driven by β-Catenin transcriptional activity, they are, overall, upregulated in tumors with known Wnt/β-Catenin pathway activation (based on CTNNB1 mutations or β-Catenin nuclear localization) while their expression is reduced by β-Catenin inactivation in H295R cells **(Supp. Figure 8)**.

Interestingly, among them, DACH1 is a marker of the zona glomerulosa in the adrenal gland, where the Wnt/β-Catenin pathway is physiologically activated (Zhou et al. 2015) and CDK6, whose expression is associated to overall survival in ACC, was reported to be successfully targetable by CDK4/CDK6 inhibitors *in vitro* (Hadjadj et al. 2017).

## DISCUSSION

In this study, we established a transcriptomic signature of Wnt/β-catenin pathway activation in ACC that provides a mutation- and immunohistochemistry-independent readout of pathway activity and enabled a comprehensive analysis of its transcriptional consequences across six publicly available bulk transcriptomic cohorts. We first confirmed previous observations by Cristante et al. (Cristante et al. 2023) highlighting the value of LEF1 mRNA expression as a marker of Wnt/β-Catenin pathway activation. This is also consistent with earlier reports showing that LEF1 immunostaining can reliably reflect Wnt/β-catenin pathway activation in other cancer types, supporting its potential application to ACC (Hewer et al. 2024). While single-gene markers such as LEF1 may be particularly attractive for clinical applications because of their simplicity, broader transcriptional signatures offer several advantages in research settings, including greater robustness and reproducibility (Brueffer et al. 2018; Su et al. 2021; Bustamante Eduardo et al. 2019). They are also better suited to sparse single-cell RNA-sequencing data, in which individual genes may not be consistently detected. Various signatures of Wnt/β-Catenin pathway activation have been already developed for hepatocellular carcinoma, another cancer frequently harboring alterations in this pathway, whereas no comparable signature has yet been established for ACC (Lachenmayer et al. 2012; Wang and Zhu 2023; Lehrich et al. 2024; Boyault et al. 2007). The signature we developed is specific for ACC and does not retain sufficient robustness for pan-cancer applications. Indeed, heterogeneous phenotypes for the Wnt/β-Catenin pathway activation may be expected according to the context and the tissue (Söderholm and Cantù 2021).

We further demonstrated that the signature, or LEF1 expression alone, improves tumor classification according to Wnt/β-catenin pathway activation status. Current assessment of Wnt/β-Catenin pathway activation relies on immunohistochemical evaluation of β-Catenin nuclear localization or the detection of somatic alterations in CTNNB1 or ZNRF3. However, molecular profiling of these genes is not routinely performed, cases of Wnt/β-Catenin pathway activation in the absence of these alterations have been reported and assessment of β-Catenin localization by immunohistochemistry remains technically challenging. The signature or LEF1 expression proved useful for classifying ACC tumors according to Wnt/β-Catenin pathway activation, identifying pathway-active tumors lacking CTNNB1 or ZNRF3 alterations and, conversely, supporting the absence of pathway activation in tumors harboring ZNRF3 missense variants of uncertain functional significance.

Beyond classification, we employed the signature to explore biological pathways associated with Wnt/β-Catenin pathway activation across multiple ACC transcriptomic datasets, including datasets for which histopathological or somatic alteration data were unavailable. The signature allowed to extend the number of samples available for the analysis (n=267), which is especially valuable for a rare cancer such as ACC. Through this approach, we identified a potentially overlooked role for MYC in ACC, which was upregulated alongside its transcriptional targets in β-Catenin–activated tumors. Moreover, we observed a consistent downregulation of immune-related pathways in tumors with Wnt/β-Catenin pathway activation, supporting an immunomodulatory role of the pathway in ACC. In particular, we observed a decrease in inflammatory gene expression, mainly in myeloid cells. A reduced inflammatory macrophages signature has already been described in the more aggressive C1A ACC subtype, which more frequently harbors alterations affecting the Wnt/β-Catenin pathway (Jouinot et al. 2025). However, our findings suggest that this association is more directly linked to Wnt/β-catenin pathway activation than to the C1A subtype per se, and their replication across a broader set of ACC transcriptomic datasets beyond TCGA strengthens the generalizability of these observations. Most importantly, we also provide evidence that the correlation between decreased expression of inflammatory genes and Wnt/β-Catenin pathway activation can be, at least in part, direct and not only a spurious association due to cortisol excess. Indeed, glucocorticoid excess is a known cause of immune escape in ACC and is prevalent in tumors with Wnt/β-Catenin pathway activation, hindering discrimination between an indirect or a direct role of β-Catenin on the immune response. Our expanded dataset analysis allows to mitigate this confounding factor and to highlight a direct contribution of β-Catenin in immune evasion, in line with what was already reported in other malignancies such as liver cancer or melanoma (Spranger, Bao, and Gajewski 2015; Xiao, Mo, and Tu 2020; Ruiz de Galarreta et al. 2020; Yaguchi et al. 2012). Interestingly, the signature of Wnt/β-Catenin pathway activation developed in ACC performs very well in hepatocellular carcinoma, while not in other cancer types: this suggests that similar mechanisms and effects of Wnt/β-Catenin pathway activation occur in liver cancer and ACC and that studies on the rare tumor type ACC could take advantage and inspiration from those obtained on the more prevalent and extensively studied liver cancer. The association between Wnt/β-Catenin pathway activation and reduced immune response may also be of clinical interest in light of the limited and heterogeneous efficacy of immunotherapy in ACC patients. Recent studies have explored glucocorticoid activity both as a potential predictive biomarker of immunotherapy response and as a therapeutic target to limit immune escape and enhance the clinical benefit of immunotherapy (Landwehr et al. 2020; Wu et al. 2023). Our results suggest that Wnt/β-Catenin pathway activation could likewise be considered in addition to glucocorticoid signaling.

Finally, we exploited the signature to identify novel putative β-Catenin target genes in ACC, and we identified, among others, CDK6, a gene of clinical interest due to its association with ACC aggressiveness and the availability of targeted CDK4/6 inhibitors (Hadjadj et al. 2017). Therefore, these findings not only extend our knowledge of the repertoire of transcriptional targets of β-Catenin signaling in ACC but may also be useful for future therapeutic applications.

Nevertheless, a few limitations of our study should be acknowledged. First, while LEF1 shows promise as a marker, its implementation in a clinical setting may be easier by protein immunohistochemistry, as performed in other tumor types, rather than by mRNA quantification, and thus requires further ACC-specific validation. Second, although our signature effectively captures the strong transcriptional effects associated with CTNNB1-driven activation, it appears less sensitive to the more subtle transcriptional changes associated with ZNRF3 alterations, and its performance in other contexts remains to be established. Finally, the newly identified candidate β-Catenin targets will require experimental validation.

In conclusion, we propose that LEF1 serves as a practical clinical marker for Wnt/β-Catenin pathway activation, while our transcriptional signature offers a powerful research tool to investigate and identify ACC tumors with active Wnt/β-Catenin signaling in bulk and single-cell transcriptomes. The application of this signature broadens our understanding of the biological consequences of Wnt/β-Catenin pathway activation in ACC, notably by uncovering a potential role for MYC, immune modulation beyond cortisol-mediated effects, and novel candidate β-Catenin transcriptional targets of potential therapeutic relevance. Taken together, these findings open new avenues for translational investigation in ACC.

## MATERIALS AND METHODS

### Public ACC tumor transcriptomes

A total of six publicly available bulk transcriptomic datasets of ACC primary tumors were used in this study. The status of Wnt/β-Catenin pathway activation was available for only three of them, based either on somatic alterations in CTNNB1 and ZNTRF3, two major components of the pathway (Assié and TCGA datasets) or on nuclear β-Catenin localization (Heaton dataset). Further details about these public datasets are provided in **Supp Table 1**.

TCGA transcriptome raw counts were retrieved via the R/Bioconductor *TCGAbiolinks v.2.26.0* package, then normalized using the *DESeq2 v.1.38.3* R package and log2 transformed (with pseudocount of 1). The JouinotFFPE dataset was retrieved from a supplementary table of the original article, as DESeq-normalized log2 transformed counts. All microarray datasets CEL files except for the Caramuta dataset were downloaded using the *GEOquery v.2.66.0* R package and already represented log2 transformed normalized counts by the RMA algorithm (Irizarry et al. 2012). The Caramuta CEL files were manually downloaded from ArrayExpress.

### Public H295R cell transcriptome

A publicly available bulk transcriptome generated for the ACC cell line H295R with constitutive expression of mutated β-Catenin (S45P) or its inactivation by a doxycycline-inducible shRNA was also used in our analyses (Lefèvre et al. 2015). In this public work, H295R cells carrying a doxycycline-inducible shRNA targeting β-catenin were cultured in the presence or absence of doxycycline, resulting in β-catenin-repressed and β-catenin-expressing cells, respectively. Transcriptomic profiles were generated by microarray. Two additional control conditions were included to account for potential effects of the construct and doxycycline treatment: H295R cells carrying the corresponding empty construct, cultured either without or with doxycycline.

### Tumor classification according to known Wnt/β-Catenin pathway activation status

Using the transcriptomes with known Wnt/β-Catenin pathway activation status (*e.g.,* somatic alterations affecting the Wnt/β-Catenin pathway or β-Catenin protein localization by immunostaining), we classified tumors as “β-Catenin activated” if they harbor CTNNB1 or ZNRF3 alterations or if they presented nuclear β-Catenin protein accumulation. Tumors were classified as “β-catenin non-activated” or wild type (wt) when they lacked CTNNB1 or ZNRF3 alterations or showed membranous β-catenin localization.

### Differential expression analyses

Differential expression analyses were performed using linear models implemented in the *DESeq2 v.1.38.3* R package for RNA-seq datasets and the *limma v.3.54.2* R package (Ritchie et al. 2015) for microarray datasets. Tumors were stratified into high- and low-expression groups using the median LEF1 expression or signature score as the cutoff. The signature score was defined as the mean expression of the genes included in the signature.

### Gene Set Enrichment Analyses

Gene Set Enrichment Analyses (GSEA) were performed using the *fgsea v.1.24.0* R package. The “Hallmark” gene sets from the human Molecular Signatures Database, downloaded using the *msigdbr v.7.5.1* R package, were chosen as a reference. As input to GSEA, we used either genes ranked by fold change of expression between two conditions (high vs low LEF1 expressing tumors or high versus low signature expressing tumors) or genes ranked by Pearson correlation between their expression and the signature expression, as specified in the text.

### Identification of transcription factors likely driving the expression of the genes of interest

We identified the transcription factors most likely driving the expression of significantly upregulated genes in LEF1 high or in tumors with high expressing of the signature (FDR<0.1 in the corresponding differential expression analyses) or most likely driving the expression of the genes highly correlated with the signature (Pearson > 0.5), using the iRegulon computational method v.1.3 (Janky et al. 2014). iRegulon first identifies enriched transcription factor binding sites (TFBS) or ChIP-Seq peaks in the input list of genes, then it identifies their associated transcriptional factor(s) and their target genes within the input gene set. We scanned transcription factor centric results from iRegulon searching for transcription factors of the TCF/LEF complex, to find evidence for their regulation by β-catenin transcriptional activity. iRegulon analysis was performed with the following default parameters: gene-based approach, database of 10kb centered around the TSS (10 species), a motif collection of 9,713 Position Weight Matrices, a track collection of 1,120 ChIP-Seq tracks, a NES threshold of 3, a ROC threshold of 3% and a Rank threshold of 5,000.

### Reference list of known β-Catenin transcriptional targets

Known β-Catenin transcriptional targets were retrieved from the publicly available resource provided by the Nusse laboratory (https://wnt.stanford.edu/signaling-components-wnt-targets) and complemented with PDE2A (Pignatti et al. 2020; Cristante et al, 2023) and AFF3 (Lefèvre et al. 2015) as well as with additional targets described in colorectal carcinoma cell lines by Herbst et al (Herbst et al. 2014). Only direct and upregulated targets were kept from Nusse and Herbst resources. Targets identified in only Xenopus, Zebrafish or Drosophila according to the Nusse resource were removed.

### Construction of a signature of Wnt/β-Catenin pathway activation in ACC

The signature for Wnt/β-Catenin pathway activation was built by including all the known β-Catenin targets for which the expression is significantly higher in CTNNB1-mutated tumors (Assié and TCGA datasets) or in tumors with β-Catenin nuclear localization (Heaton dataset) or in H295R cells with constitutive Wnt/β-Catenin pathway activation (compared to cells with β-Catenin inactivation by shRNA) (Lefèvre dataset). Differences in expression for known β-catenin target genes were estimated using the Wilcoxon test for all primary tumor datasets and the t-test for the H295R cell line dataset, given the low number of replicates per condition (n=3). The β-Catenin targets with a significantly higher expression in at least three of the four datasets were included in the signature. Signature levels were defined as the mean expression of genes included in the signature.

### Z-score transformation of gene expression values

A Z-score transformation was applied on gene expression values (after RNA-seq specific or microarray-specific normalization and log2 transformation) within each dataset. Z-score transformed expression values were used for all analyses of bulk transcriptomic datasets, except for differential expression analyses performed with DESeq2 or limma. Non-transformed expression values were also used for Wilcoxon or t-tests comparing β-catenin target expression according to Wnt/β-catenin pathway activation status, which served to select the targets included in the signature.

### Extended dataset

We retrieved all publicly available bulk transcriptomic datasets from ACC tumors that met the following criteria: only adult cases, primary tumors, with at least 15 ACC samples. We could collect a total of six different ACC bulk transcriptomes, generated by microarray or RNA-Seq, including five for which overall survival data was available. We performed Z-score transformation on log2-transformed normalized gene expression values on each transcriptome, then incorporated them into a single extended dataset. Only genes identified in all datasets were kept for downstream analyses. We verified that the extended dataset is not affected by detectable batch effects from dataset of origin, technology or microarray platform (for microarrays) using principal component analyses.

### Construction of a Wnt/β-Catenin pathway activation signature for multicancer application

We retrieved mutation, copy number alteration and RNA expression data from the TCGA GDC release for 6 cancer types: Colon Adenocarcinoma (COAD), Liver Hepatocellular Carcinoma (LIHC), Uterine Corpus Endometrial Carcinoma (UCEC), Skin Cutaneous Melanoma (SKCM), Stomach Adenocarcinoma (STAD) and Pancreatic Adenocarcinoma (PAAD). These cancer types were selected based on the observation of recurrent somatic alterations affecting main actors of the Wnt/β-Catenin pathway (Groenewald, Lund, and Gay 2023).

For each cancer type, tumors were classified into two groups based on the altered or wild type status of CTNNB1. All tumors with a somatic alteration in any of the other main actors of the Wnt/β-Catenin pathway (ZNRF3, APC, AXIN1, AXIN2, RNF43, RSPO1, RSPO2, RSPO3, RSPO4) were excluded from the analysis. We built the multicancer signature in an empirical way: we included in the signature the well-known β-Catenin targets for which expression is significantly higher in CTNNB1-mutated tumor (FDR<0.1), based on differential expression analysis by the *DESeq2 v.1.38.3* R package in at least four cancer types out of the seven considered (ACC and the six other above-mentioned cancer types).

Four independent cohorts were used for validation: ChiangLIHC, n = 87, an mRNA affymetrix dataset of hepatocellular carcinomas described in (Chiang et al. 2018), CPTAC3GDC_UCEC, n = 153, the mRNA dataset from the CPTAC cohort for endometrial carcinomas (Dou et al. 2020), Heaton (n = 32) and Assié (n=31) are adrenocortical carcinoma tumor transcriptomes that are described in the Supp Table 1.

### Performance to classify tumors based on their known Wnt/β-Catenin pathway activation status

We quantified the ability to classify tumors by their Wnt/β-Catenin pathway activation status using the expression of LEF1, of other genes involved in the Wnt/β-Catenin pathway, of the signature developed in ACC or of a multicancer signature. We used the expression of these genes or set of genes as predictors and the known Wnt/β-Catenin pathway activation status (from CTNNB1 mutations or β-Catenin nuclear localization) as the outcome. In order to compare the performances of the different predictors, we used the AUC ROC value from the classification, calculated using the *cutpointr* R package. Z-score transformed gene expression values were employed for this analysis.

### Expression of genes of interest in different cell type populations

Following the observation of a negative correlation between the expression of inflammatory response genes and expression of the signature in bulk ACC transcriptomes, we investigated their expression at the level of cell type populations. To this end, we used a public ACC single-nuclei RNA-seq dataset (Tourigny et al. 2024). First, we calculated an improved mean expression of inflammatory response genes in single-cell RNA-seq (using the *AddModuleScore* function from the *Seurat v.5.0.1* R package). Then we visualized it on UMAPs and boxplots by cell type (according to cell type annotations provided in the original article with the single-nuclei RNA-seq dataset).

### Identification of potential novel β-Catenin transcriptional targets

We identified candidate novel β-Catenin transcriptional targets as genes satisfying the following criteria: *i.* Pearson correlation with signature expression higher than 0.5, *ii.* the presence of a transcription factor binding site recognized by the TCF/LEF complex or a ChIP-Seq peak for the TCF/LEF complex (based on iRegulon analysis), *iii.* significantly reduced (FDR<0.1) expression in the H295R cell line following β-Catenin inactivation by shRNA (limma-based differential expression analysis reported in Supplementary Table 1 of the original article by Lefevre et al). To further restrict the list of candidates to the most trustworthy ones, we manually curated the results by examining the promoter regions in the UCSC genome browser (Perez et al. 2025). Candidate sites were retained only when ChIP-seq peaks overlapped known TCF/LEF transcription factor binding sites and were located upstream of the gene transcription start site, as defined using the SwitchGear TSS track in UCSC. We also filtered out already known β-Catenin targets, to focus on novel potential ones.

### Survival analyses

Survival analyses were performed using the method of Kaplan–Meier and the log-rank test was used to compare survival curves. A p-value lower than 0.05 was considered statistically significant. The R packages *survminer v.0.4.9*, *ggsurvfit v.1.0.0* and *survival v.3.5-7* were used to perform the analyses.

## CODE AVAILABILITY

The R scripts used throughout this work are are referenced on Zenodo as <u>10.5281/zenodo.25300428</u> and available on Github at https://github.com/laurafancello/ACC_WntBCateninPathwaySignature.git under MIT License, which allows their free use and modification. All scripts were run under R version 4.2.1.

## ACKNOWLEDGEMENTS

L.F. received funds from the call MIC 2022 (Interdisciplinary approaches to oncogenic processes and therapeutic perspectives: Contributions to oncology of mathematics and computer science), with financial support from ITMO Cancer of Aviesan within the framework of the 2021-2030 Cancer Control Strategy, on funds administered by Inserm.

## CONTRIBUTIONS

LG, LF and NC conceived and designed the analysis. LF performed the analysis with supervision of LG. JC and JD performed the experiment. LF wrote the manuscript with contributions of LG and NC. All authors have read and approved the manuscript.

