## Supplementary Figures for "A Wnt/β-Catenin–Related Transcriptional Signature and LEF1 Expression Improve Adrenocortical Carcinoma Classification and Reveal Immune Suppression"

Figures 1–8 | Contents



**Supplementary Figure 1** **2**
Expression of 61 well-known β-catenin targets depending on Wnt/β-catenin pathway activation status

**Supplementary Figure 2** **64**
Differential expression analysis based on LEF1 or signature levels shows a significant upregulation of well-known β-catenin targets and a significant enrichment in the Wnt/β-catenin pathway in high LEF1 or signature expressing tumors

**Supplementary Figure 3** **66**
Classification performance for Wnt/β-catenin pathway activation using individual genes, gene sets or the signature

**Supplementary Figure 4** **69**
Classification performance for Wnt/β-catenin pathway activation across multiple cancer types

**Supplementary Figure 5** **72**
Principal component analyses on six ACC transcriptomic datasets, after Z-score normalization

**Supplementary Figure 6** **74**
MYC upregulation and transcriptional activity in association with Wnt/β-catenin pathway activation

**Supplementary Figure 7** **77**
Expression of immune-related response genes depending on Wnt/β-catenin pathway activation and cortisol secretion

**Supplementary Figure 8** **80**
Expression of novel candidate β-catenin targets in ACC tumors

**Supplementary Figure 1. Expression of 61 well-known β-catenin targets depending on the Wnt/β-catenin pathway activation status.** The difference in expression between samples with Wnt/β-catenin pathway activation (tumors with CTNNB1 mutations or β-catenin nuclear accumulation, or H295R cells with constitutively active β-catenin) and without Wnt/β-catenin pathway activation (tumors with wild-type CTNNB1 or β-catenin membrane localization, or H295R cells with β-catenin expression inactivated by shRNA) was considered. P-values were calculated using the Wilcoxon test in the Assie, Heaton, and TCGA datasets and a t-test in the Lefevre dataset (n=3).
BCL2L2 and MYCBP were not available in all datasets.

### ABCB1

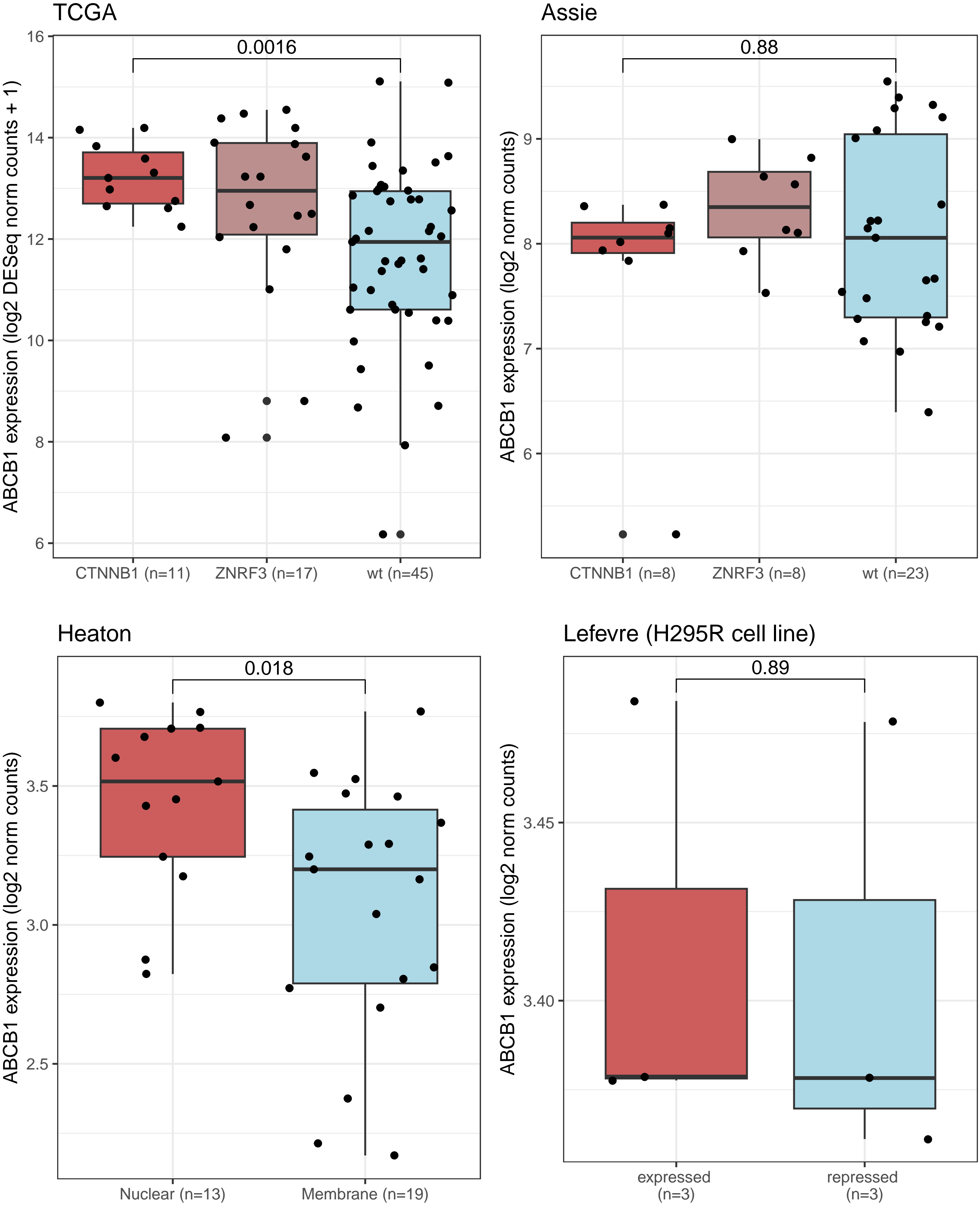


TCGA
ABCB1 expression (log2 DESeq norm counts + 1)
16
14
12
10
8
6
0.0016
CTNNB1 (n=11)
ZNRF3 (n=17)
wt (n=45)
Assie
ABCB1 expression (log2 norm counts)
9
8
7
6
0.88
CTNNB1 (n=8)
ZNRF3 (n=8)
wt (n=23)
Heaton
ABCB1 expression (log2 norm counts)
3.5
3.0
2.5
0.018
Nuclear (n=13)
Membrane (n=19)
Lefevre (H295R cell line)
ABCB1 expression (log2 norm counts)
3.45
3.40
0.89
expressed (n=3)
repressed (n=3)

### AFF3

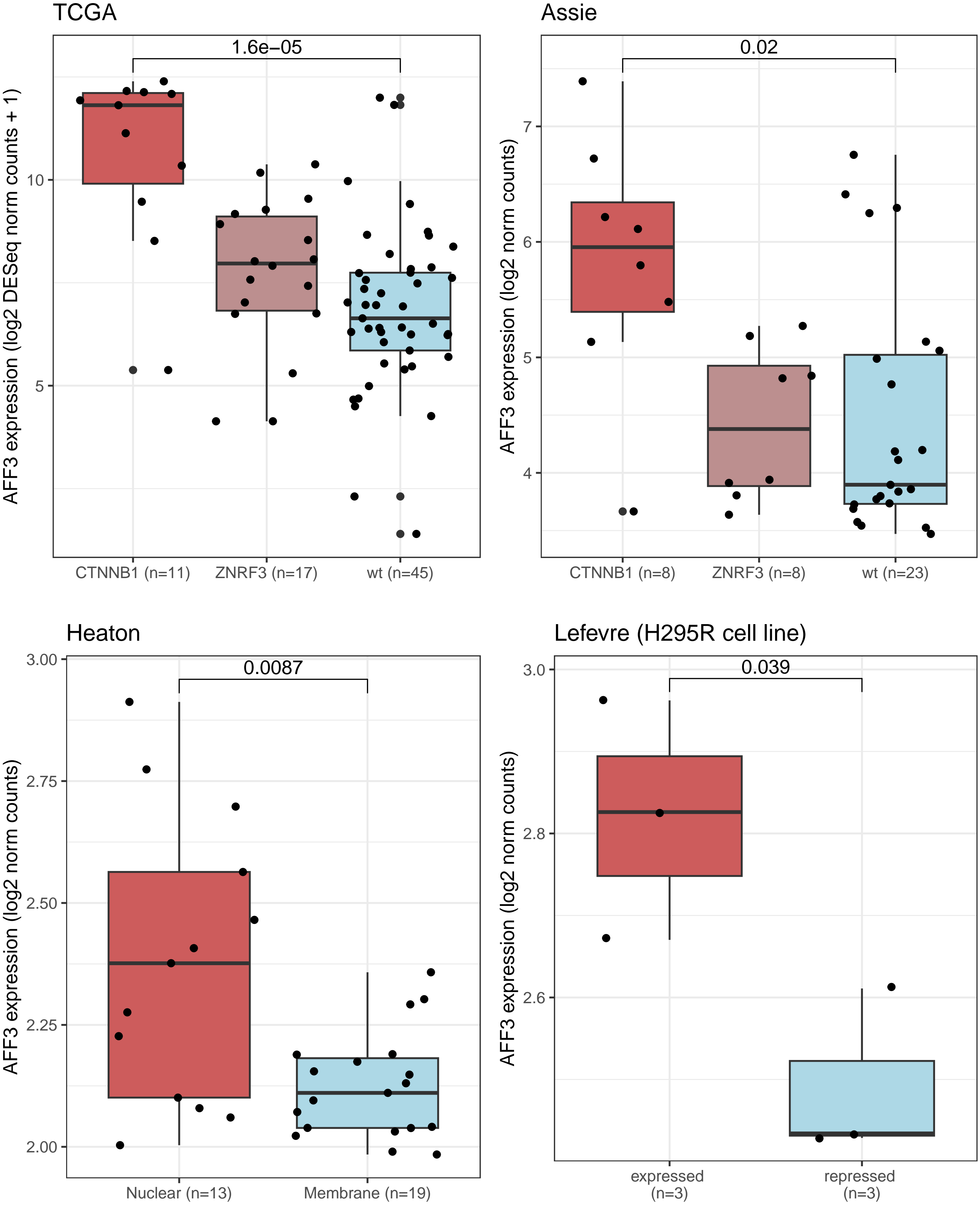


TCGA
1.6e−05
AFF3 expression (log2 DESeq norm counts + 1)
10
5
CTNNB1 (n=11)
ZNRF3 (n=17)
wt (n=45)
Assie
0.02
AFF3 expression (log2 norm counts)
7
6
5
4
CTNNB1 (n=8)
ZNRF3 (n=8)
wt (n=23)
Heaton
0.0087
AFF3 expression (log2 norm counts)
3.00
2.75
2.50
2.25
2.00
Nuclear (n=13)
Membrane (n=19)
Lefevre (H295R cell line)
0.039
AFF3 expression (log2 norm counts)
3.0
2.8
2.6
expressed (n=3)
repressed (n=3)

### AXIN2

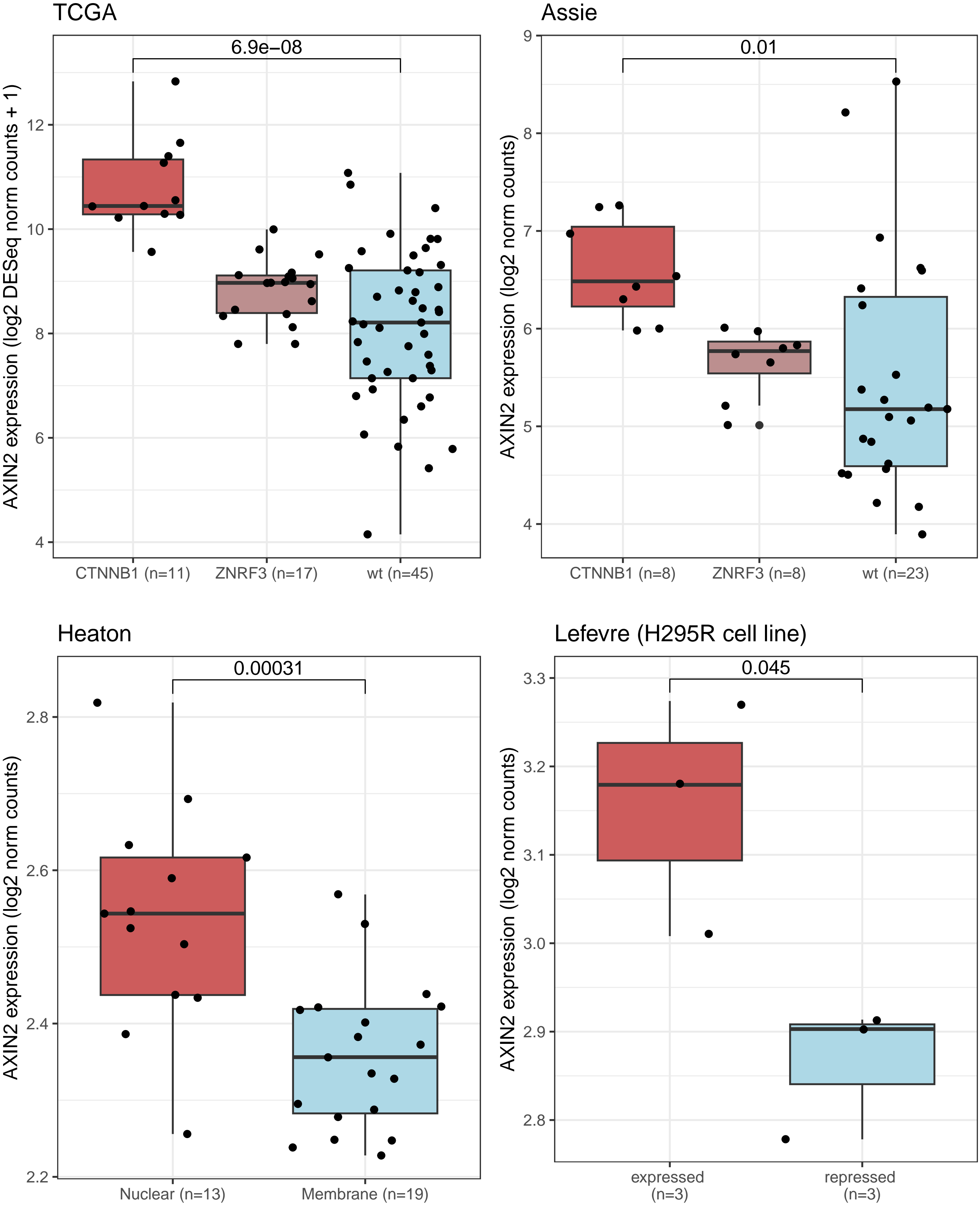

TCGA
AXIN2 expression (log2 DESeq norm counts + 1)
6.9e−08
12
10
8
6
4
CTNNB1 (n=11)
ZNRF3 (n=17)
wt (n=45)
Assie
AXIN2 expression (log2 norm counts)
0.01
9
8
7
6
5
4
CTNNB1 (n=8)
ZNRF3 (n=8)
wt (n=23)
Heaton
AXIN2 expression (log2 norm counts)
0.00031
2.8
2.6
2.4
2.2
Nuclear (n=13)
Membrane (n=19)
Lefevre (H295R cell line)
AXIN2 expression (log2 norm counts)
0.045
3.3
3.2
3.1
3.0
2.9
2.8
expressed (n=3)
repressed (n=3)

### BCL2L2

TCGA

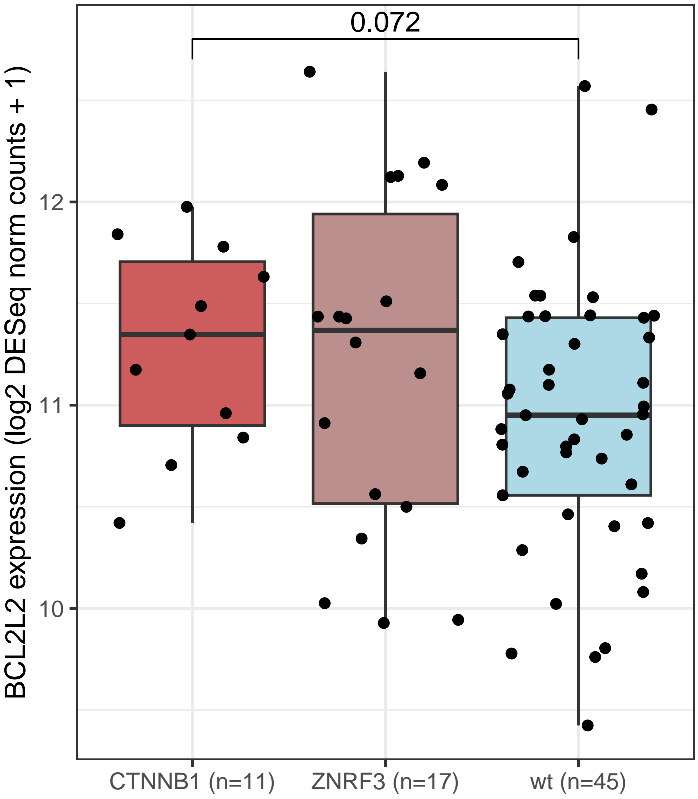


Heaton

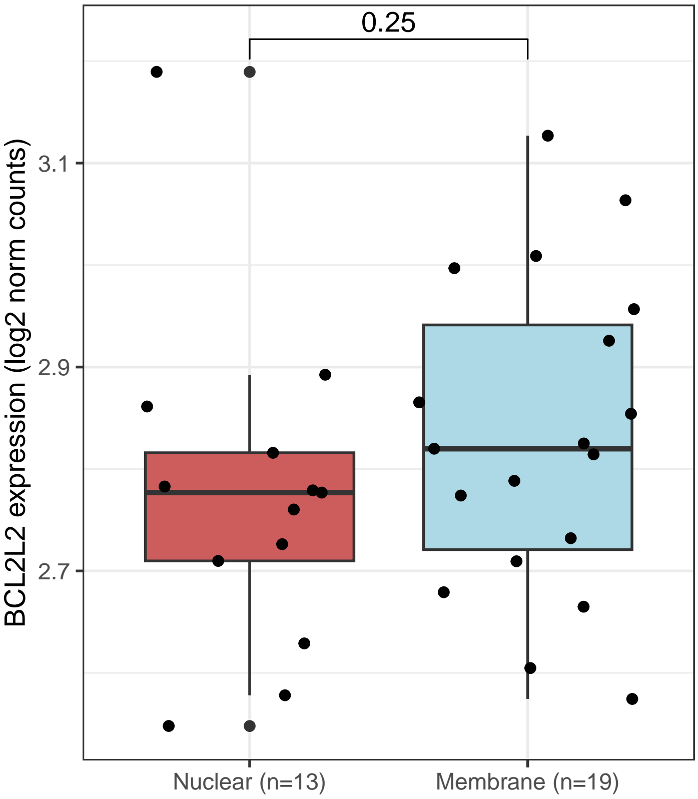

### BIRC5

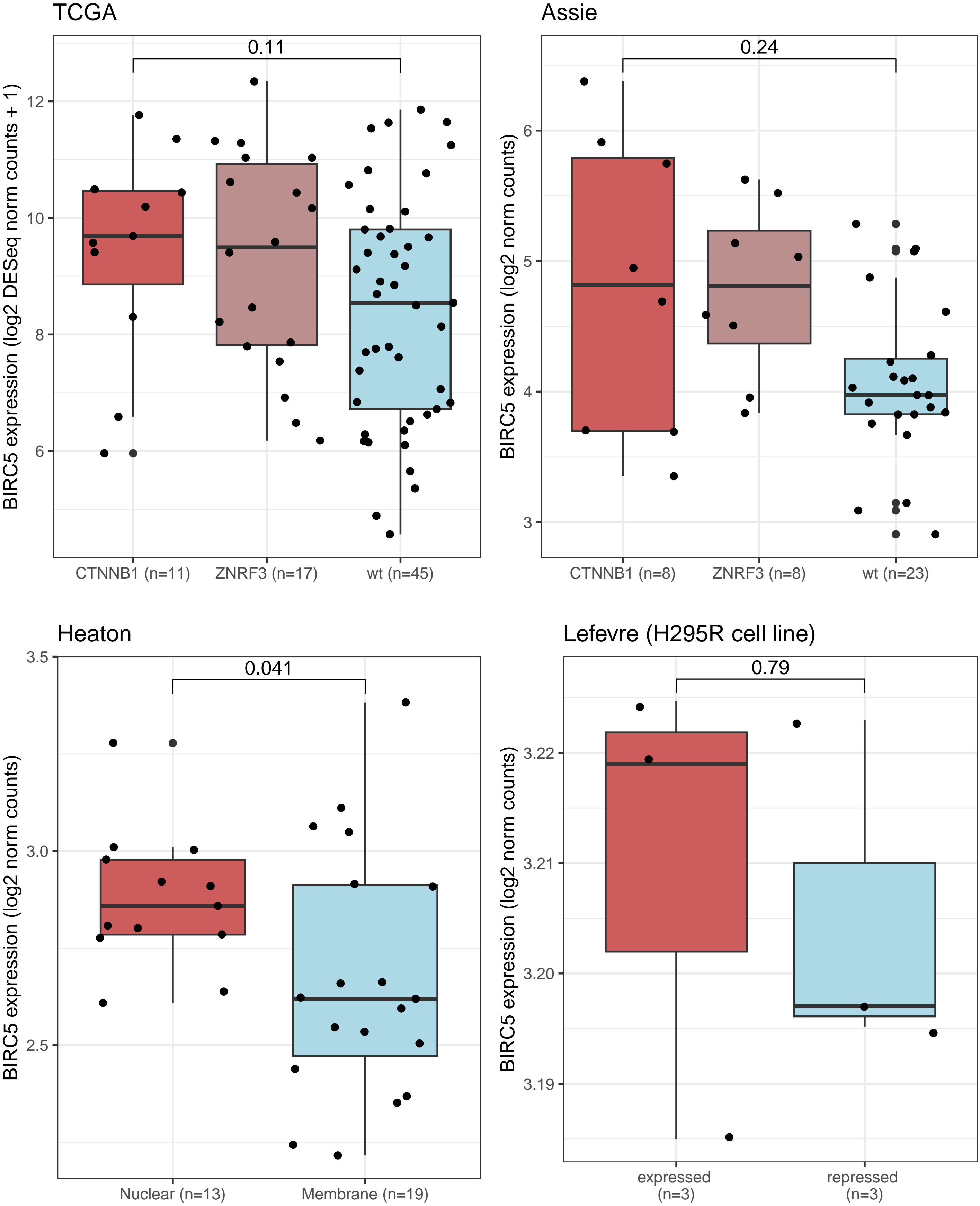


TCGA
BIRC5 expression (log2 DESeq norm counts + 1)
12
10
8
6
0.11
CTNNB1 (n=11)
ZNRF3 (n=17)
wt (n=45)
Assie
BIRC5 expression (log2 norm counts)
6
5
4
3
0.24
CTNNB1 (n=8)
ZNRF3 (n=8)
wt (n=23)
Heaton
BIRC5 expression (log2 norm counts)
3.5
3.0
2.5
0.041
Nuclear (n=13)
Membrane (n=19)
Lefevre (H295R cell line)
BIRC5 expression (log2 norm counts)
3.22
3.21
3.20
3.19
0.79
expressed (n=3)
repressed (n=3)

### CCND1

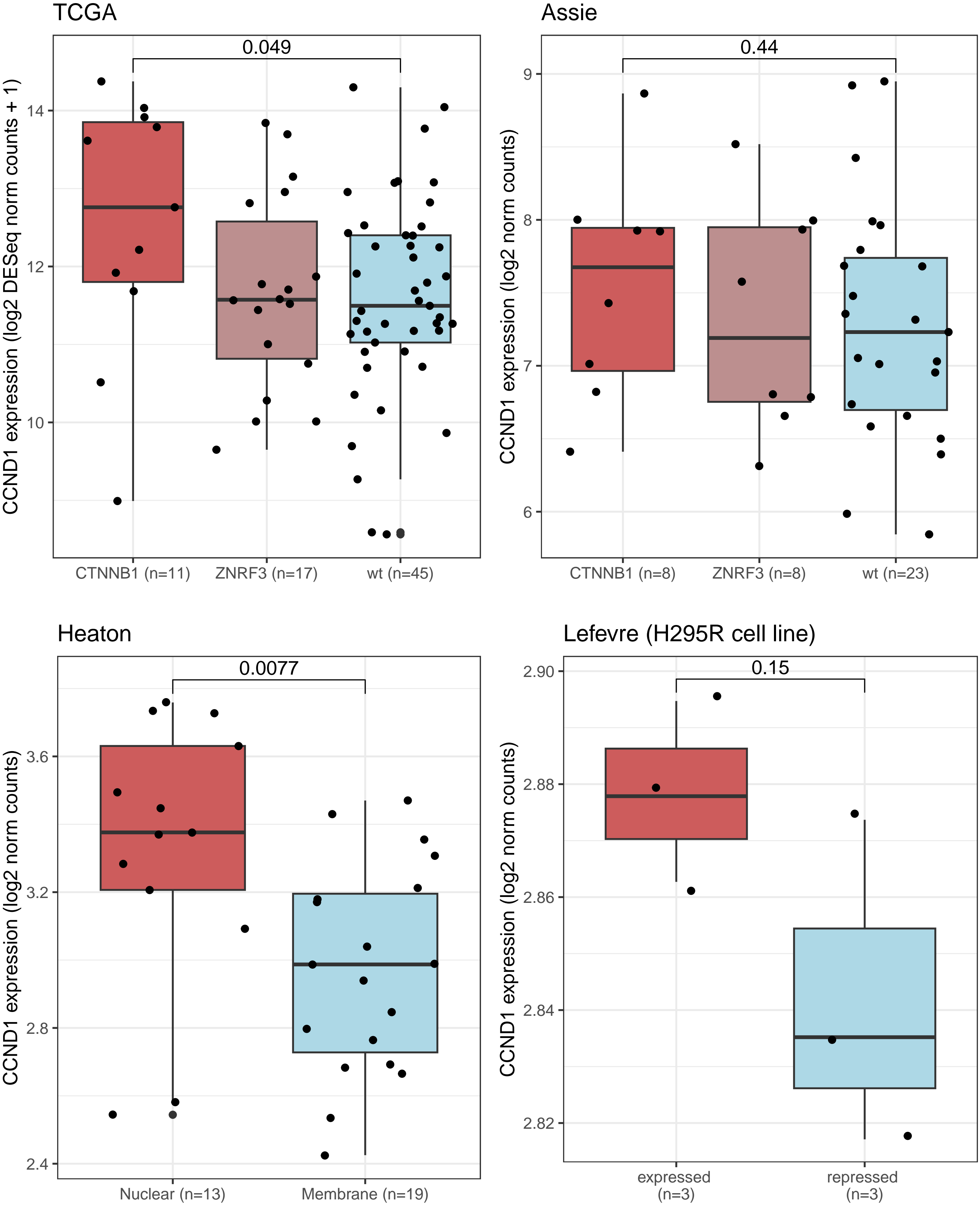

TCGA
CCND1 expression (log2 DESeq norm counts + 1)
14
12
10
0.049
CTNNB1 (n=11)
ZNRF3 (n=17)
wt (n=45)
Assie
CCND1 expression (log2 norm counts)
9
8
7
6
0.44
CTNNB1 (n=8)
ZNRF3 (n=8)
wt (n=23)
Heaton
CCND1 expression (log2 norm counts)
3.6
3.2
2.8
2.4
0.0077
Nuclear (n=13)
Membrane (n=19)
Lefevre (H295R cell line)
CCND1 expression (log2 norm counts)
2.90
2.88
2.86
2.84
2.82
0.15
expressed (n=3)
repressed (n=3)

### CDC25A

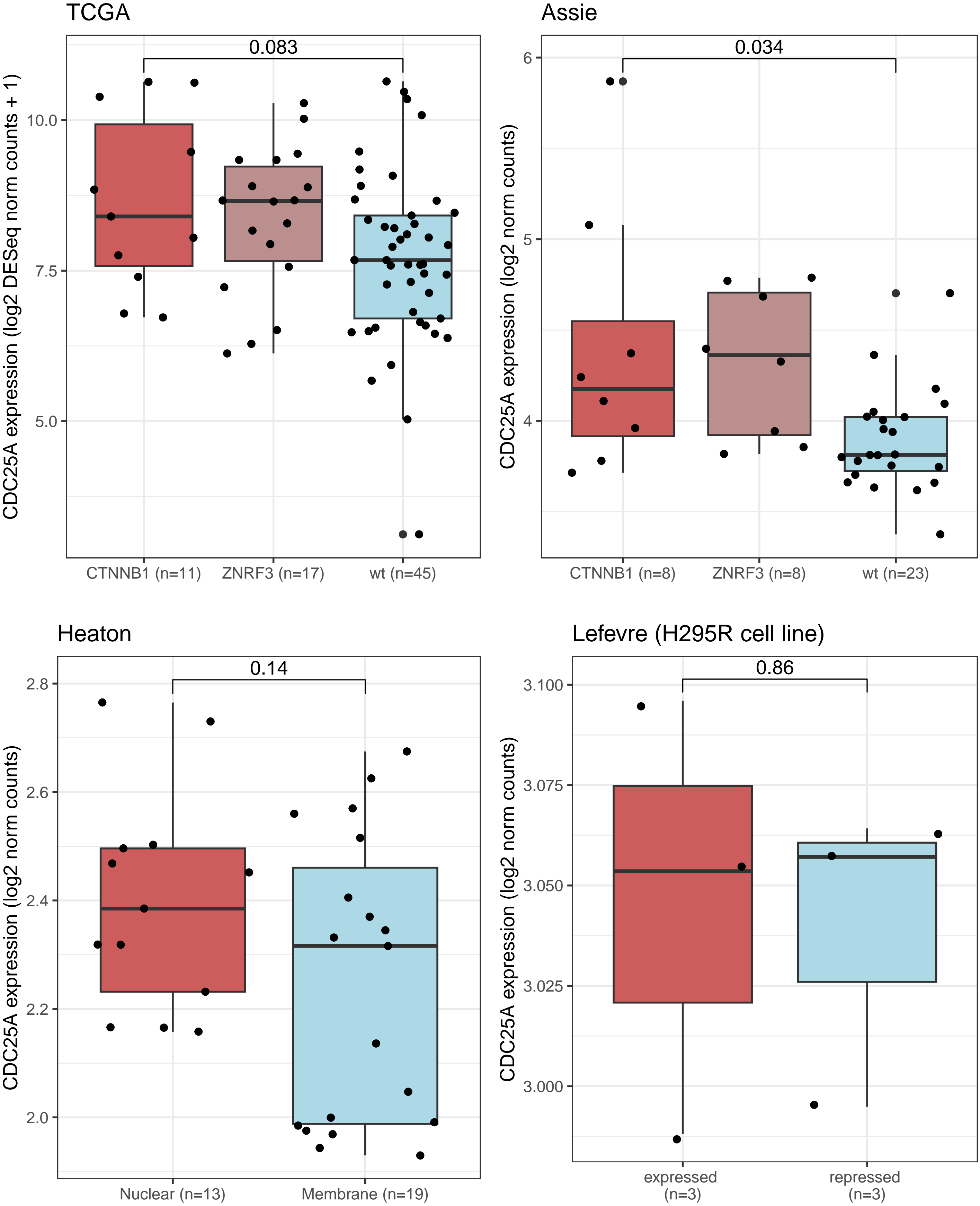


TCGA
CDC25A expression (log2 DESeq norm counts + 1)
10.0
7.5
5.0
0.083
CTNNB1 (n=11)
ZNRF3 (n=17)
wt (n=45)
Assie
CDC25A expression (log2 norm counts)
6
5
4
0.034
CTNNB1 (n=8)
ZNRF3 (n=8)
wt (n=23)
Heaton
CDC25A expression (log2 norm counts)
2.8
2.6
2.4
2.2
2.0
0.14
Nuclear (n=13)
Membrane (n=19)
Lefevre (H295R cell line)
CDC25A expression (log2 norm counts)
3.100
3.075
3.050
3.025
3.000
0.86
expressed (n=3)
repressed (n=3)

### CDKN2A

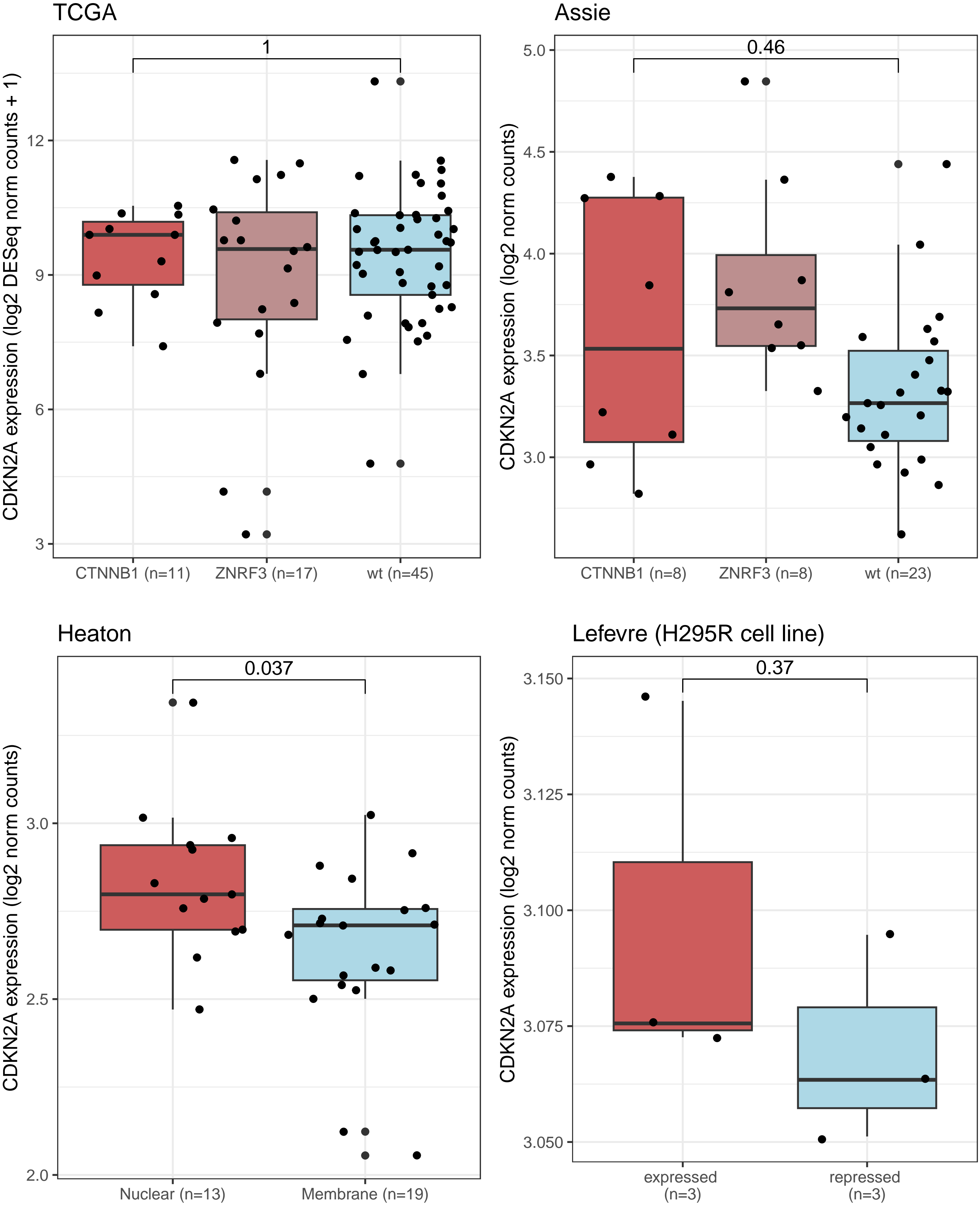


TCGA
CDKN2A expression (log2 DESeq norm counts + 1)
12
9
6
3
1
CTNNB1 (n=11)
ZNRF3 (n=17)
wt (n=45)
Assie
CDKN2A expression (log2 norm counts)
5.0
4.5
4.0
3.5
3.0
0.46
CTNNB1 (n=8)
ZNRF3 (n=8)
wt (n=23)
Heaton
CDKN2A expression (log2 norm counts)
3.0
2.5
2.0
0.037
Nuclear (n=13)
Membrane (n=19)
Lefevre (H295R cell line)
CDKN2A expression (log2 norm counts)
3.150
3.125
3.100
3.075
3.050
0.37
expressed (n=3)
repressed (n=3)

### CDX1

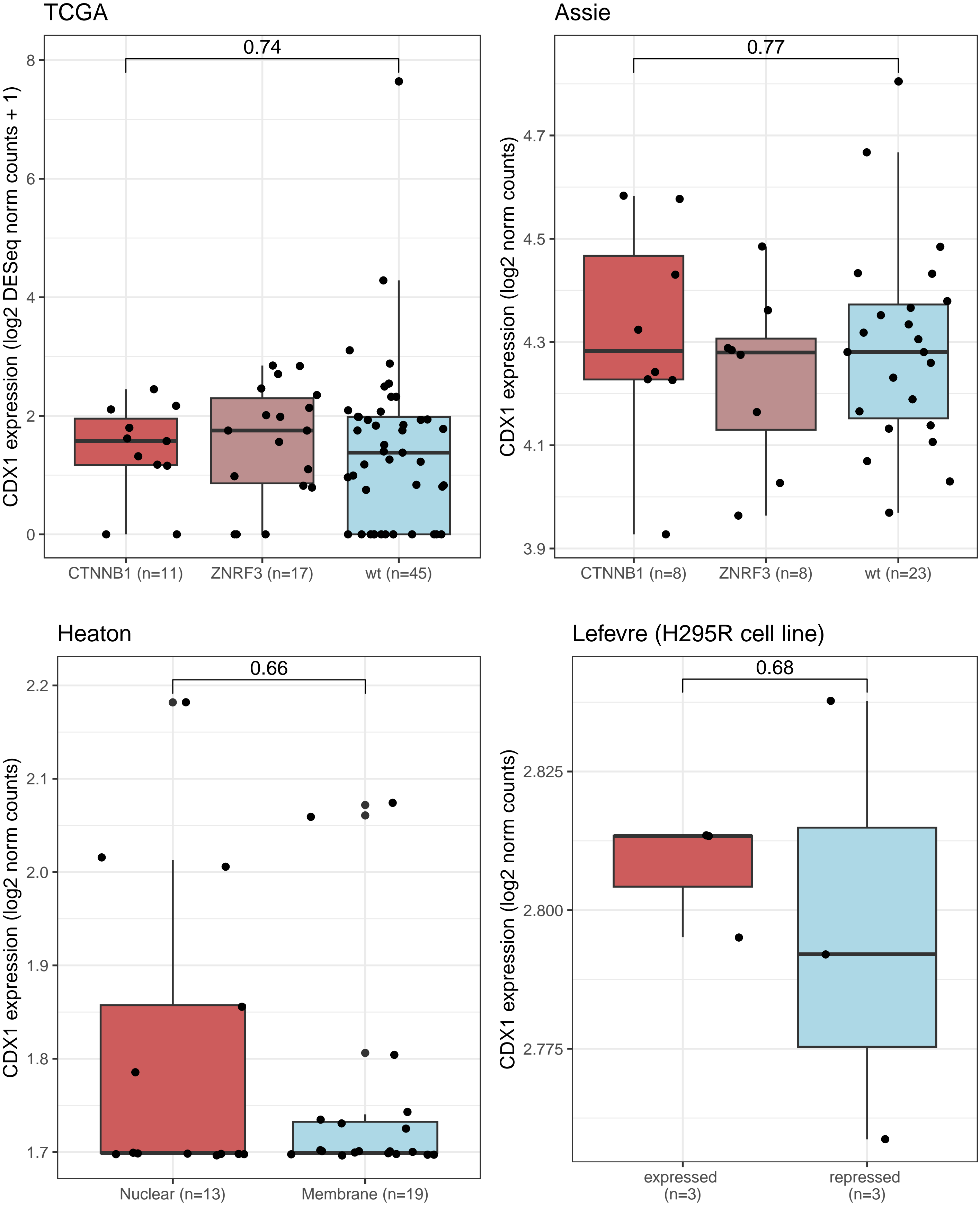


TCGA
CDX1 expression (log2 DESeq norm counts + 1)
0.74
8
6
4
2
0
CTNNB1 (n=11)
ZNRF3 (n=17)
wt (n=45)
Assie
CDX1 expression (log2 norm counts)
0.77
4.7
4.5
4.3
4.1
3.9
CTNNB1 (n=8)
ZNRF3 (n=8)
wt (n=23)
Heaton
CDX1 expression (log2 norm counts)
0.66
2.2
2.1
2.0
1.9
1.8
1.7
Nuclear (n=13)
Membrane (n=19)
Lefevre (H295R cell line)
CDX1 expression (log2 norm counts)
0.68
2.825
2.800
2.775
expressed (n=3)
repressed (n=3)

### CLDN1

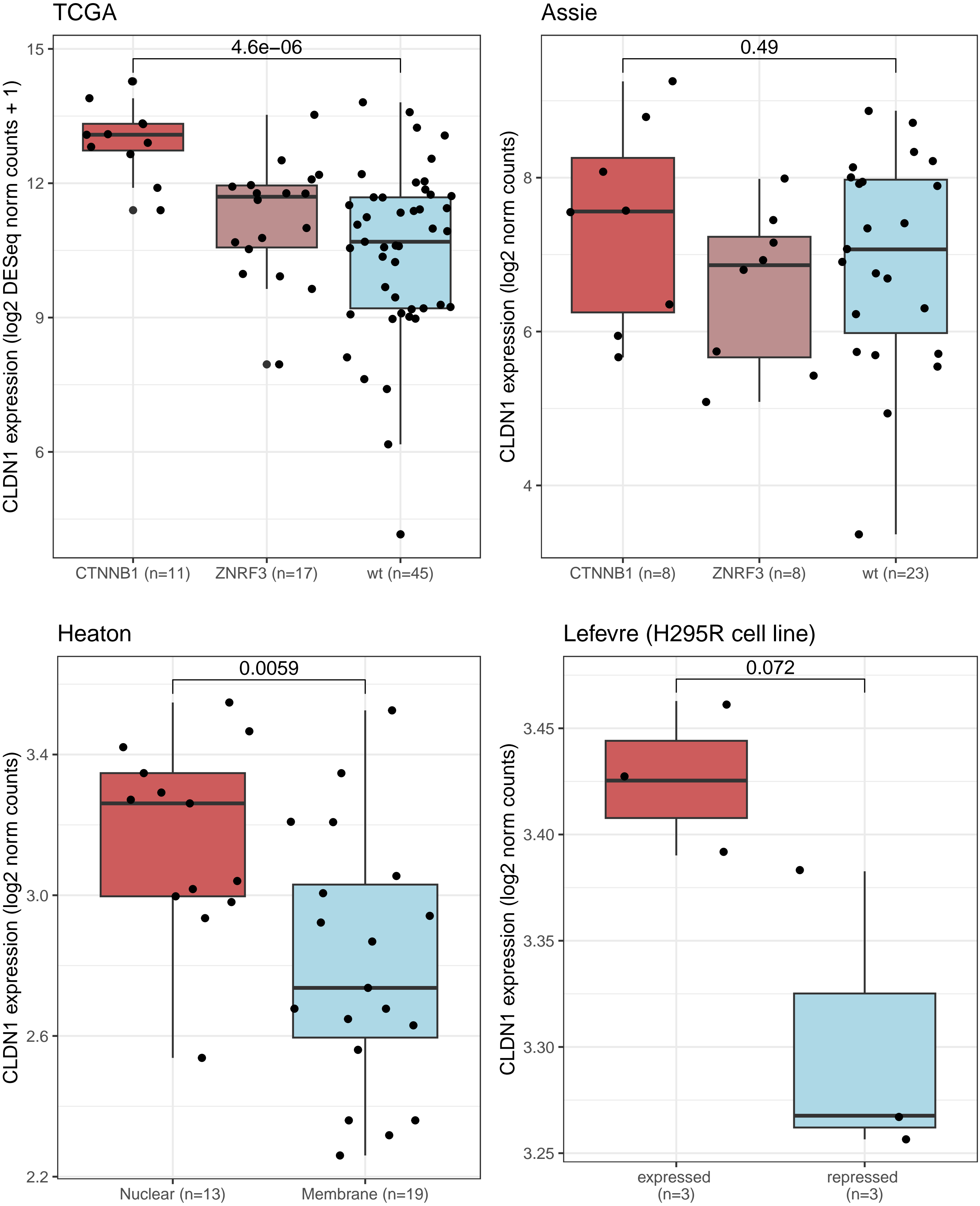

TCGA
CLDN1 expression (log2 DESeq norm counts + 1)
15
12
9
6
4.6e−06
CTNNB1 (n=11)
ZNRF3 (n=17)
wt (n=45)
Assie
CLDN1 expression (log2 norm counts)
8
6
4
0.49
CTNNB1 (n=8)
ZNRF3 (n=8)
wt (n=23)
Heaton
CLDN1 expression (log2 norm counts)
3.4
3.0
2.6
2.2
0.0059
Nuclear (n=13)
Membrane (n=19)
Lefevre (H295R cell line)
CLDN1 expression (log2 norm counts)
3.45
3.40
3.35
3.30
3.25
0.072
expressed (n=3)
repressed (n=3)

### CTLA4

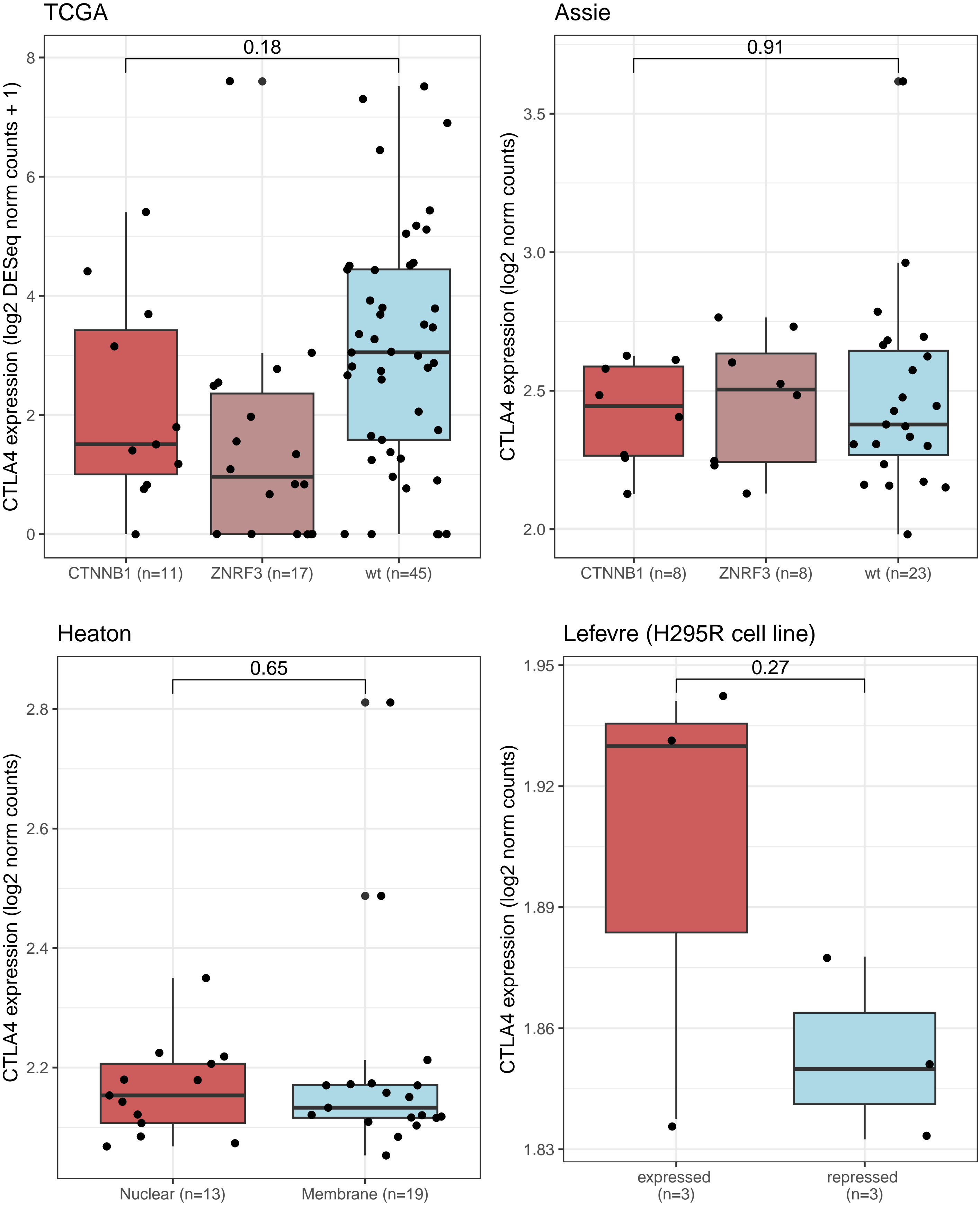

TCGA
CTLA4 expression (log2 DESeq norm counts + 1)
0.18
8
6
4
2
0
CTNNB1 (n=11)
ZNRF3 (n=17)
wt (n=45)
Assie
CTLA4 expression (log2 norm counts)
0.91
3.5
3.0
2.5
2.0
CTNNB1 (n=8)
ZNRF3 (n=8)
wt (n=23)
Heaton
CTLA4 expression (log2 norm counts)
0.65
2.8
2.6
2.4
2.2
Nuclear (n=13)
Membrane (n=19)
Lefevre (H295R cell line)
CTLA4 expression (log2 norm counts)
0.27
1.95
1.92
1.89
1.86
1.83
expressed (n=3)
repressed (n=3)

### DKK1

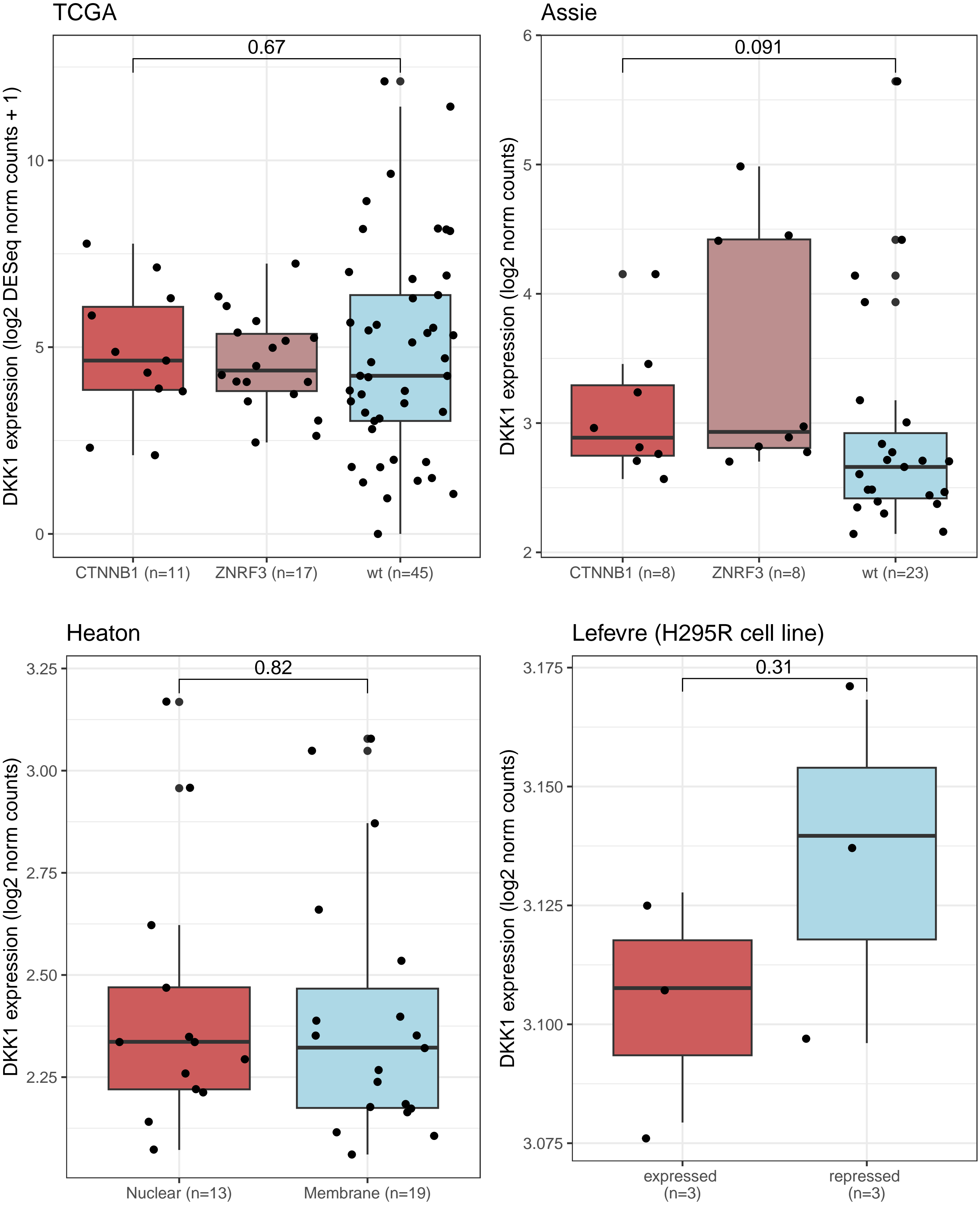

TCGA
DKK1 expression (log2 DESeq norm counts + 1)
0.67
10
5
0
CTNNB1 (n=11)
ZNRF3 (n=17)
wt (n=45)
Assie
DKK1 expression (log2 norm counts)
0.091
6
5
4
3
2
CTNNB1 (n=8)
ZNRF3 (n=8)
wt (n=23)
Heaton
DKK1 expression (log2 norm counts)
0.82
3.25
3.00
2.75
2.50
2.25
Nuclear (n=13)
Membrane (n=19)
Lefevre (H295R cell line)
DKK1 expression (log2 norm counts)
0.31
3.175
3.150
3.125
3.100
3.075
expressed (n=3)
repressed (n=3)

### EDN1

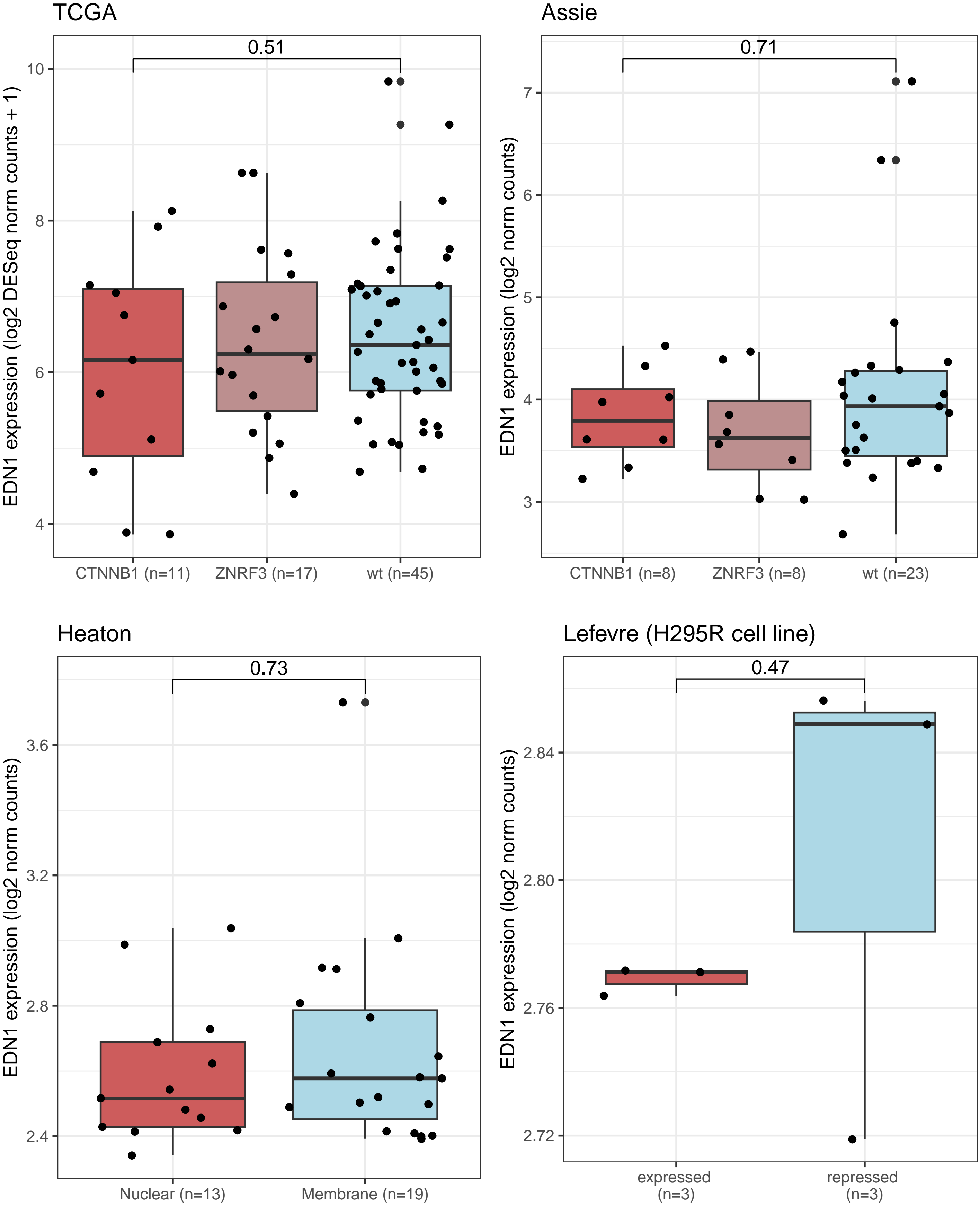

TCGA
EDN1 expression (log2 DESeq norm counts + 1)
10
8
6
4
0.51
CTNNB1 (n=11)
ZNRF3 (n=17)
wt (n=45)
Assie
EDN1 expression (log2 norm counts)
7
6
5
4
3
0.71
CTNNB1 (n=8)
ZNRF3 (n=8)
wt (n=23)
Heaton
EDN1 expression (log2 norm counts)
3.6
3.2
2.8
2.4
0.73
Nuclear (n=13)
Membrane (n=19)
Lefevre (H295R cell line)
EDN1 expression (log2 norm counts)
2.84
2.80
2.76
2.72
0.47
expressed (n=3)
repressed (n=3)

### ENAH

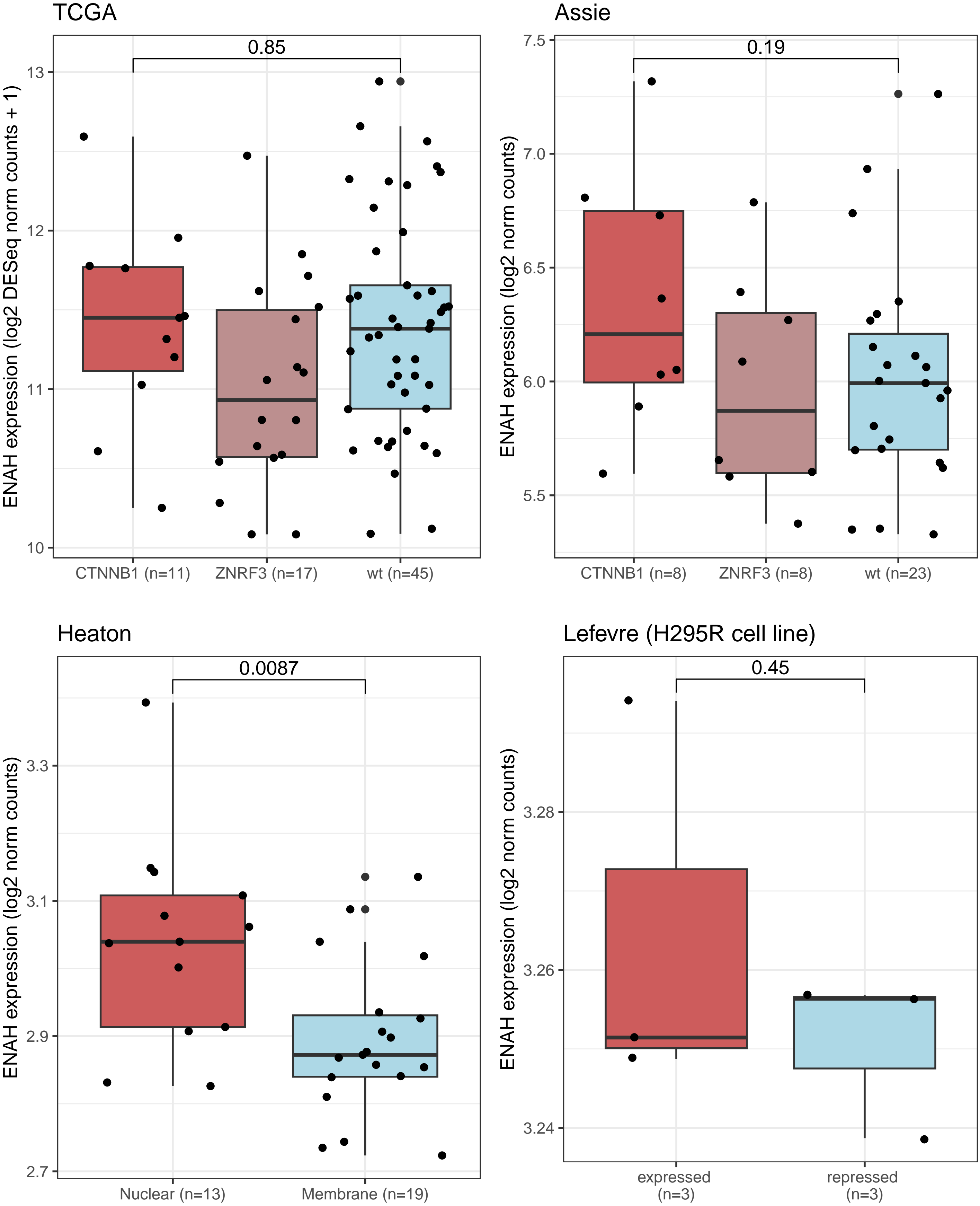


TCGA
ENAH expression (log2 DESeq norm counts + 1)
13
12
11
10
0.85
CTNNB1 (n=11)
ZNRF3 (n=17)
wt (n=45)
Assie
ENAH expression (log2 norm counts)
7.5
7.0
6.5
6.0
5.5
0.19
CTNNB1 (n=8)
ZNRF3 (n=8)
wt (n=23)
Heaton
ENAH expression (log2 norm counts)
3.3
3.1
2.9
2.7
0.0087
Nuclear (n=13)
Membrane (n=19)
Lefevre (H295R cell line)
ENAH expression (log2 norm counts)
3.28
3.26
3.24
0.45
expressed (n=3)
repressed (n=3)

### ENC1

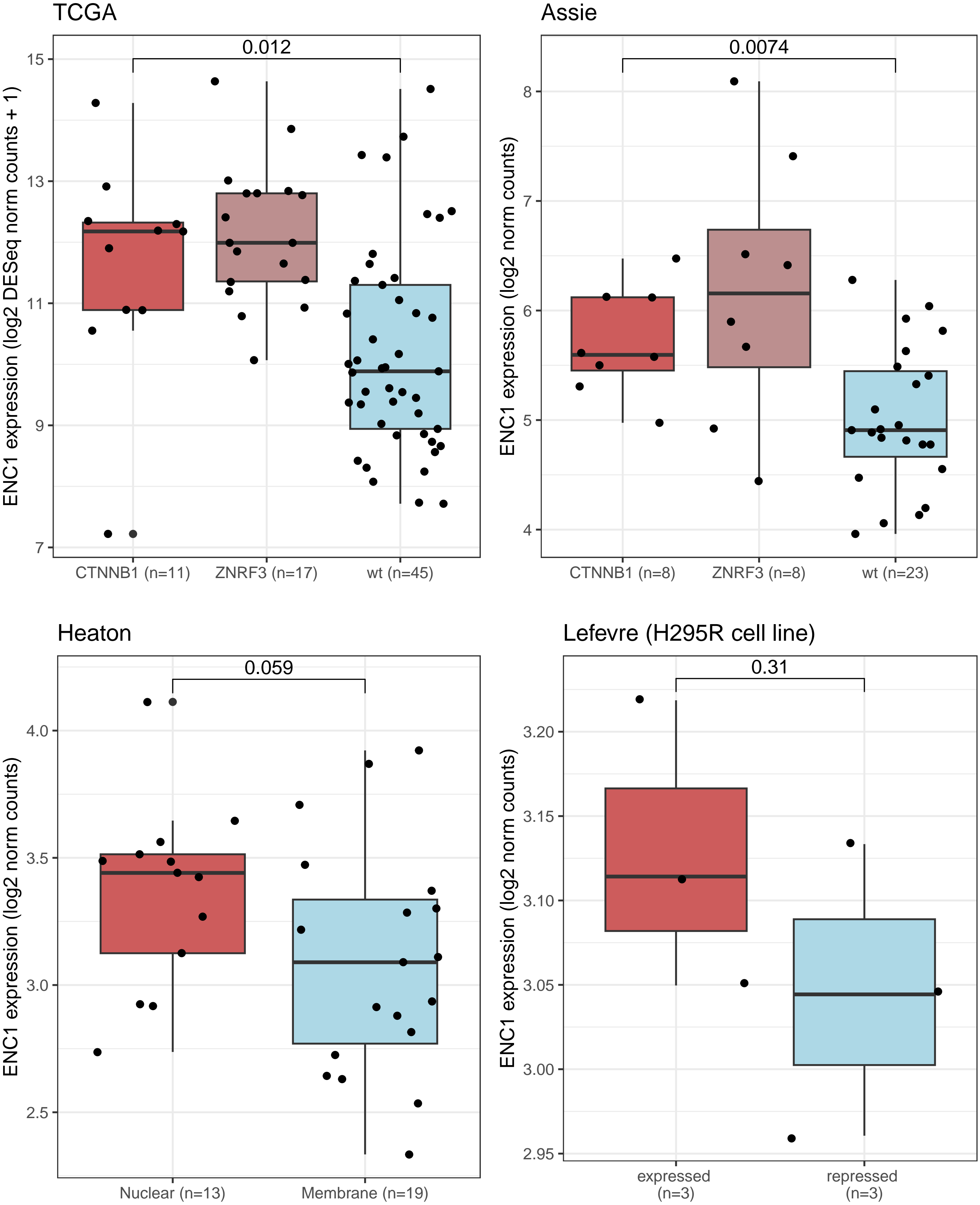

TCGA
ENC1 expression (log2 DESeq norm counts + 1)
15
13
11
9
7
0.012
CTNNB1 (n=11)
ZNRF3 (n=17)
wt (n=45)
Assie
ENC1 expression (log2 norm counts)
8
7
6
5
4
0.0074
CTNNB1 (n=8)
ZNRF3 (n=8)
wt (n=23)
Heaton
ENC1 expression (log2 norm counts)
4.0
3.5
3.0
2.5
0.059
Nuclear (n=13)
Membrane (n=19)
Lefevre (H295R cell line)
ENC1 expression (log2 norm counts)
3.20
3.15
3.10
3.05
3.00
2.95
0.31
expressed (n=3)
repressed (n=3)

### FGF18

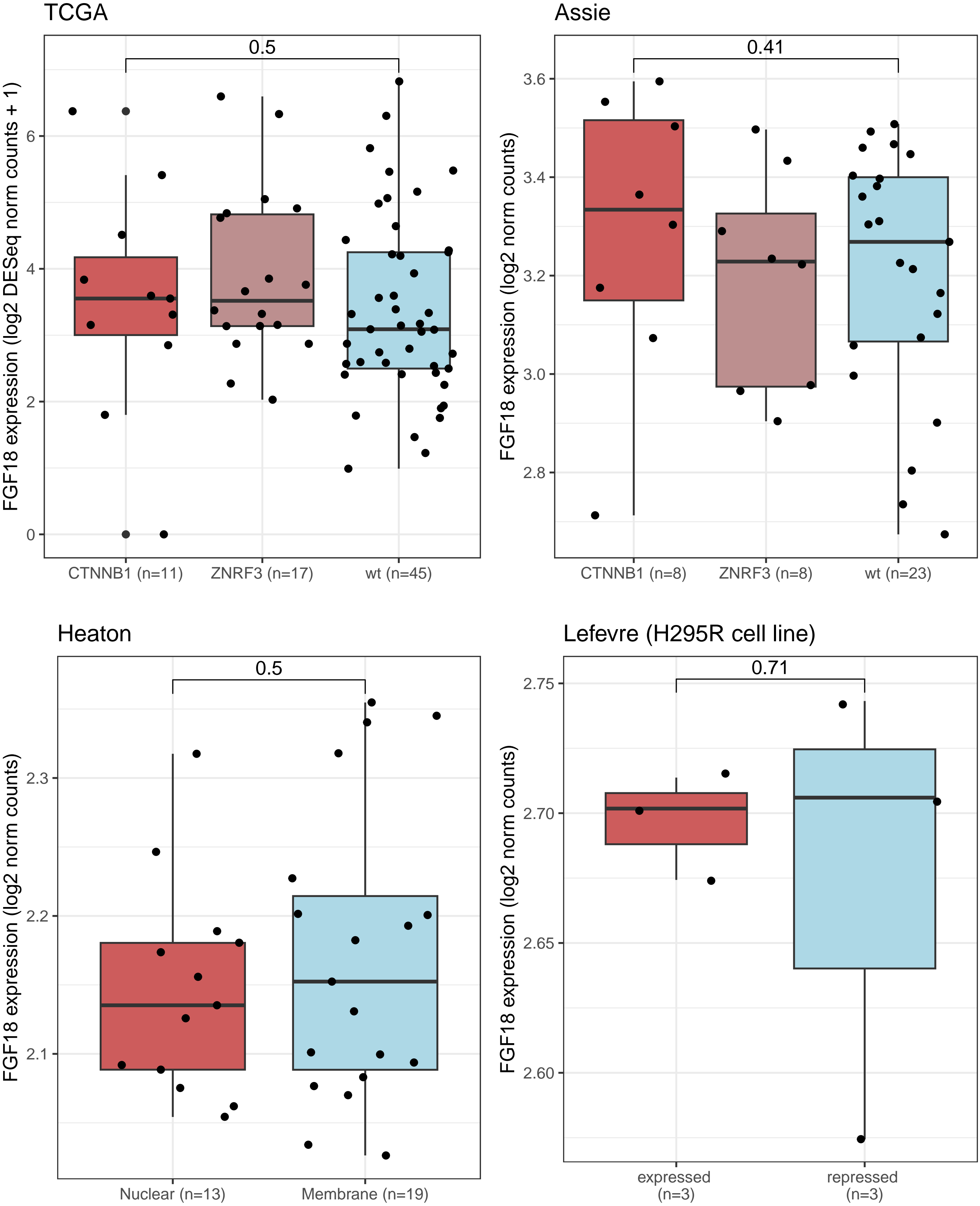

TCGA
FGF18 expression (log2 DESeq norm counts + 1)
0.5
6
4
2
0
CTNNB1 (n=11)
ZNRF3 (n=17)
wt (n=45)
Assie
FGF18 expression (log2 norm counts)
0.41
3.6
3.4
3.2
3.0
2.8
CTNNB1 (n=8)
ZNRF3 (n=8)
wt (n=23)
Heaton
FGF18 expression (log2 norm counts)
0.5
2.3
2.2
2.1
Nuclear (n=13)
Membrane (n=19)
Lefevre (H295R cell line)
FGF18 expression (log2 norm counts)
0.71
2.75
2.70
2.65
2.60
expressed (n=3)
repressed (n=3)

### FGF4

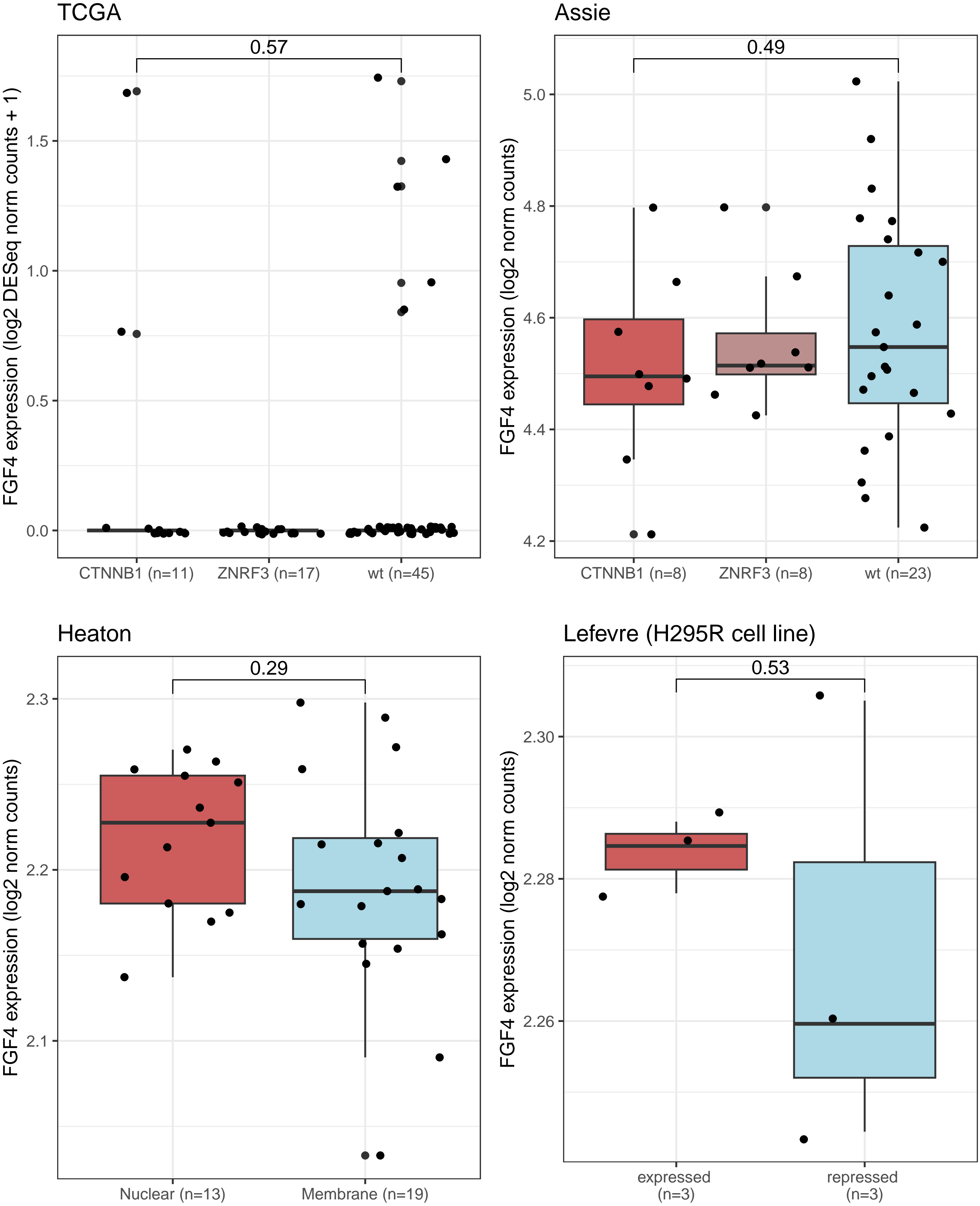

TCGA
0.57
FGF4 expression (log2 DESeq norm counts + 1)
1.5
1.0
0.5
0.0
CTNNB1 (n=11)
ZNRF3 (n=17)
wt (n=45)
Assie
0.49
FGF4 expression (log2 norm counts)
5.0
4.8
4.6
4.4
4.2
CTNNB1 (n=8)
ZNRF3 (n=8)
wt (n=23)
Heaton
0.29
FGF4 expression (log2 norm counts)
2.3
2.2
2.1
Nuclear (n=13)
Membrane (n=19)
Lefevre (H295R cell line)
0.53
FGF4 expression (log2 norm counts)
2.30
2.28
2.26
expressed (n=3)
repressed (n=3)

### FGFBP1

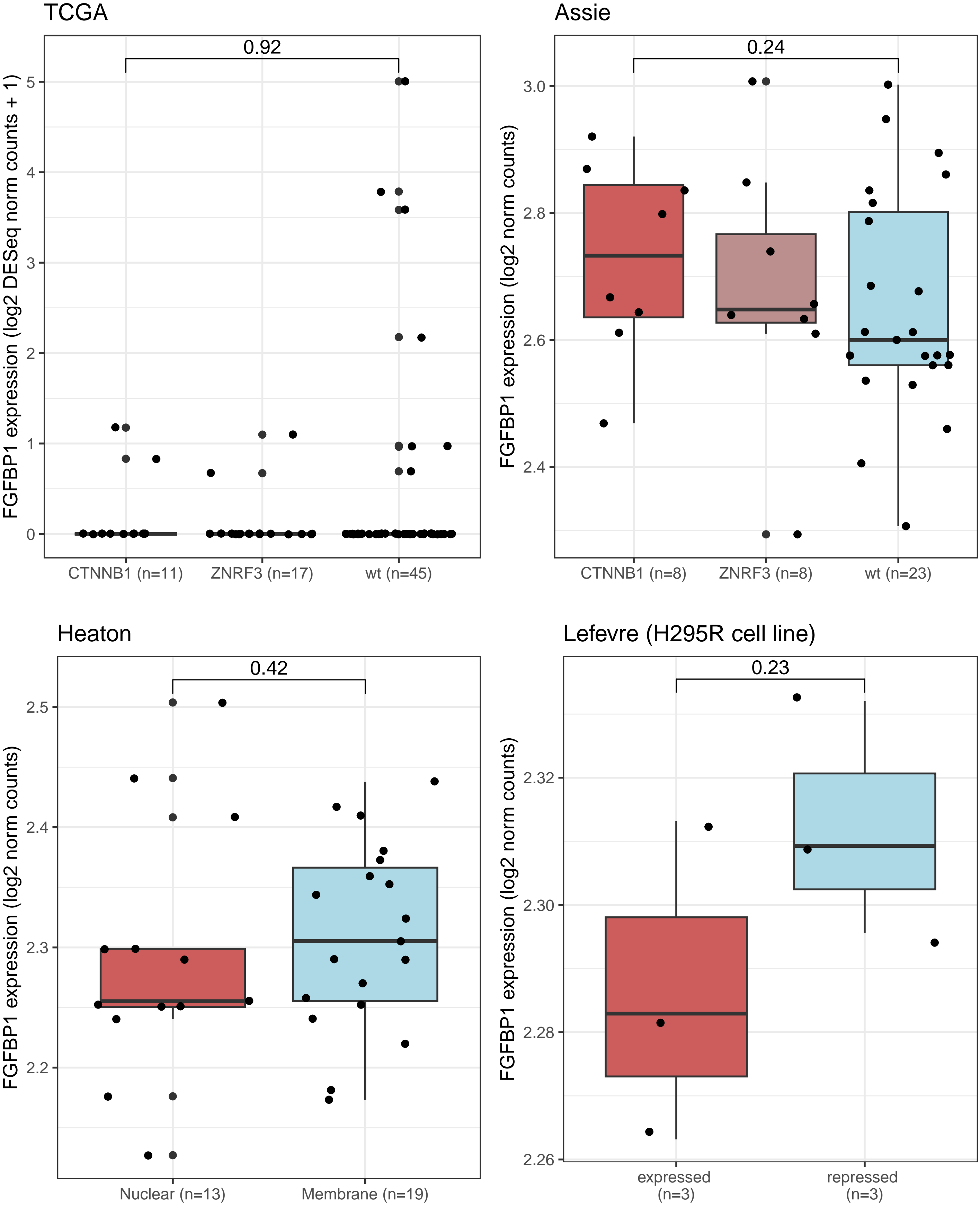


TCGA
FGFBP1 expression (log2 DESeq norm counts + 1)
0.92
5
4
3
2
1
0
CTNNB1 (n=11)
ZNRF3 (n=17)
wt (n=45)
Assie
FGFBP1 expression (log2 norm counts)
0.24
3.0
2.8
2.6
2.4
CTNNB1 (n=8)
ZNRF3 (n=8)
wt (n=23)
Heaton
FGFBP1 expression (log2 norm counts)
0.42
2.5
2.4
2.3
2.2
Nuclear (n=13)
Membrane (n=19)
Lefevre (H295R cell line)
FGFBP1 expression (log2 norm counts)
0.23
2.32
2.30
2.28
2.26
expressed (n=3)
repressed (n=3)

### FOSL1

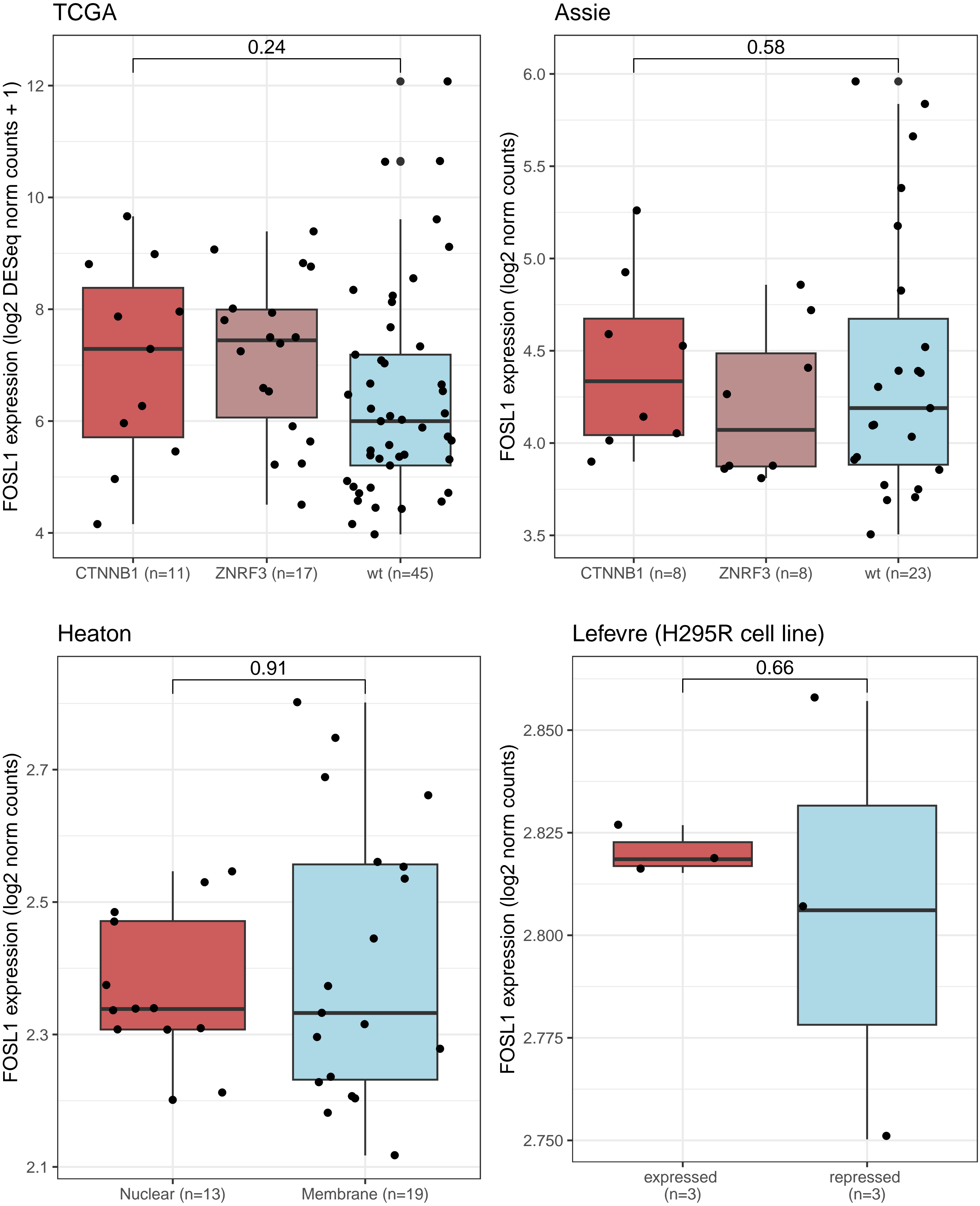

TCGA
0.24
FOSL1 expression (log2 DESeq norm counts + 1)
12
10
8
6
4
CTNNB1 (n=11)
ZNRF3 (n=17)
wt (n=45)
Assie
0.58
FOSL1 expression (log2 norm counts)
6.0
5.5
5.0
4.5
4.0
3.5
CTNNB1 (n=8)
ZNRF3 (n=8)
wt (n=23)
Heaton
0.91
FOSL1 expression (log2 norm counts)
2.7
2.5
2.3
2.1
Nuclear (n=13)
Membrane (n=19)
Lefevre (H295R cell line)
0.66
FOSL1 expression (log2 norm counts)
2.850
2.825
2.800
2.775
2.750
expressed (n=3)
repressed (n=3)

### FSCN1

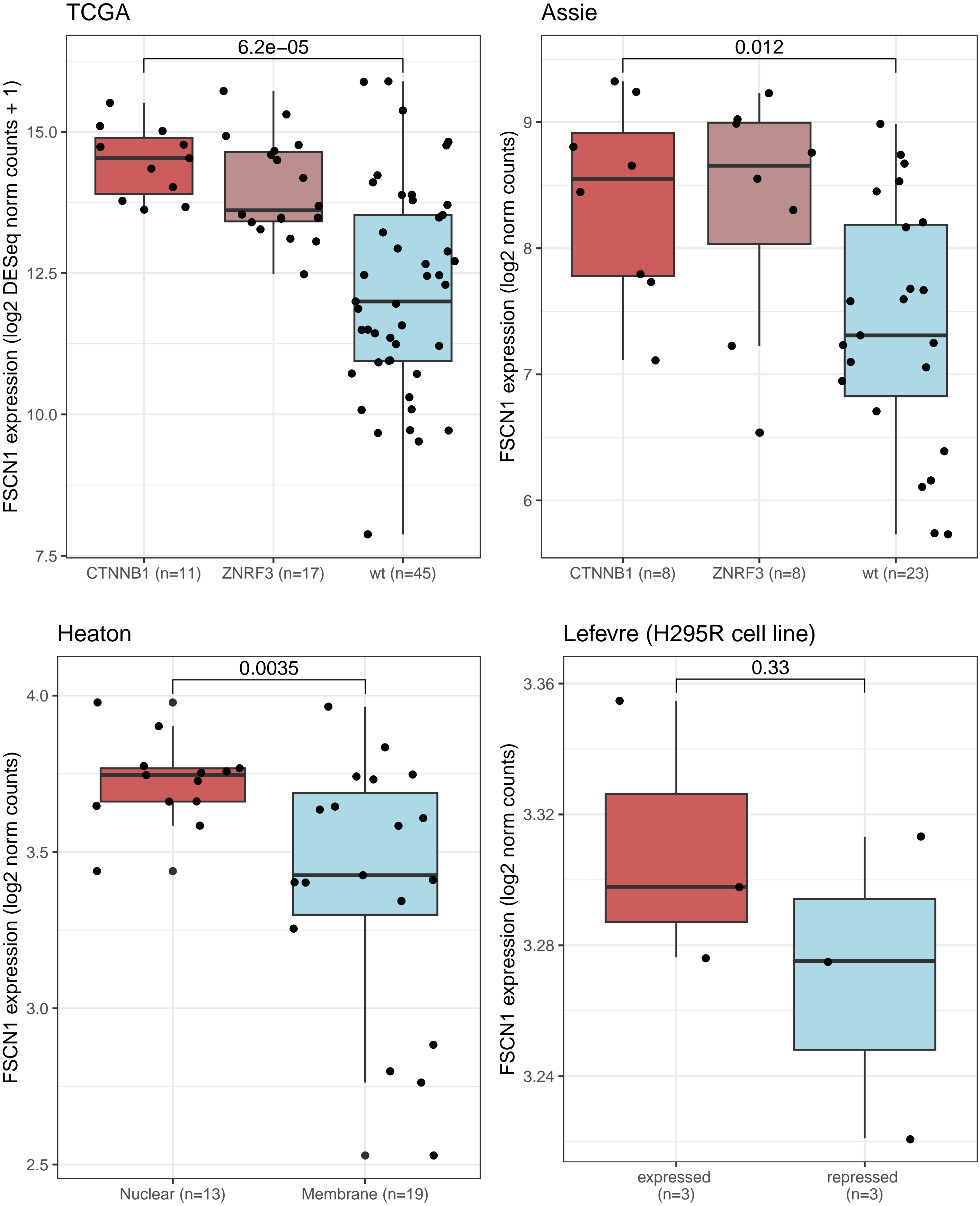

TCGA
6.2e–05
FSCN1 expression (log2 DESeq norm counts + 1)
15.0
12.5
10.0
7.5
CTNNB1 (n=11)
ZNRF3 (n=17)
wt (n=45)
Assie
0.012
FSCN1 expression (log2 norm counts)
9
8
7
6
CTNNB1 (n=8)
ZNRF3 (n=8)
wt (n=23)
Heaton
0.0035
FSCN1 expression (log2 norm counts)
4.0
3.5
3.0
2.5
Nuclear (n=13)
Membrane (n=19)
Lefevre (H295R cell line)
0.33
FSCN1 expression (log2 norm counts)
3.36
3.32
3.28
3.24
expressed (n=3)
repressed (n=3)

### FST

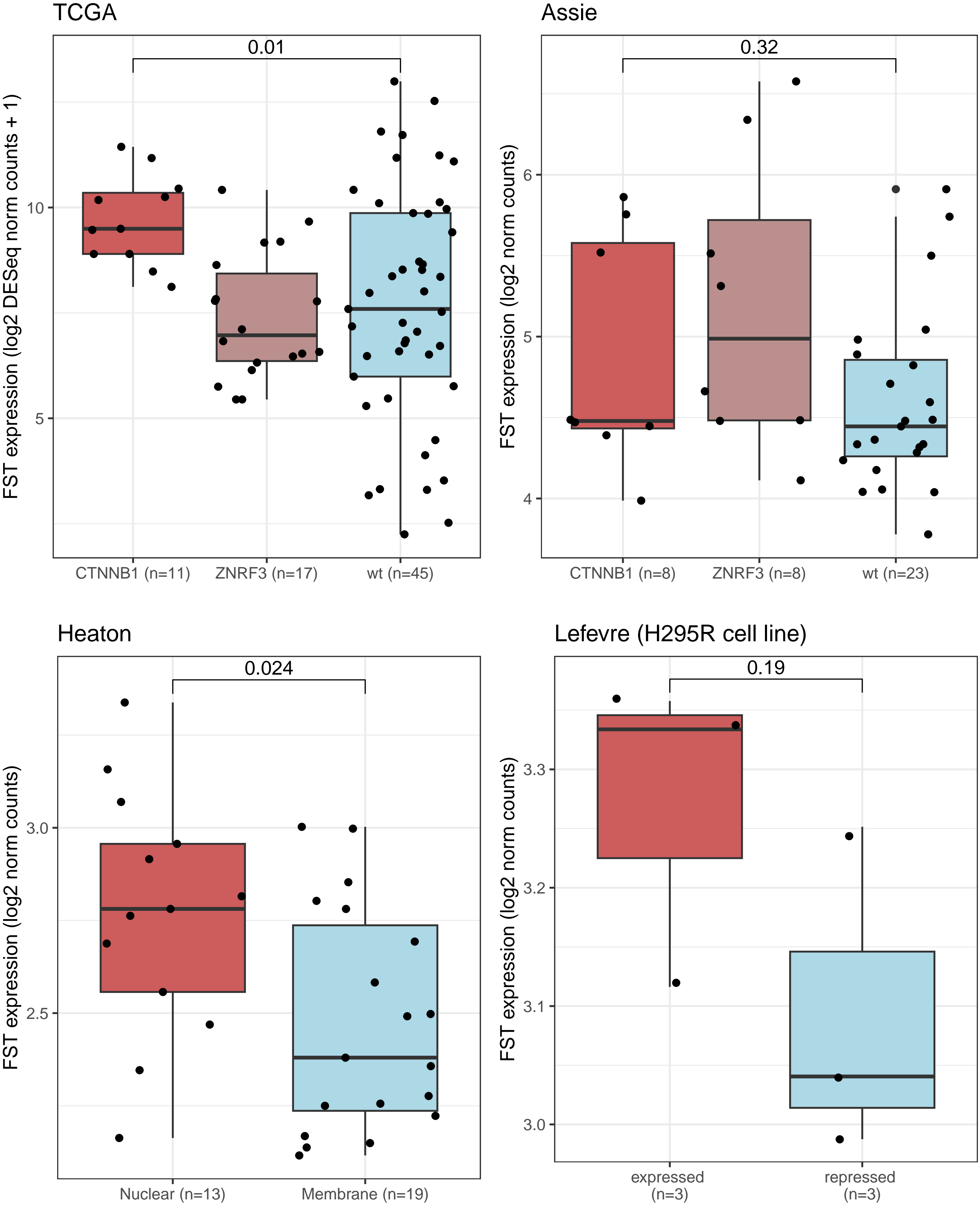


TCGA
0.01
FST expression (log2 DESeq norm counts + 1)
10
5
CTNNB1 (n=11)
ZNRF3 (n=17)
wt (n=45)
Assie
0.32
FST expression (log2 norm counts)
6
5
4
CTNNB1 (n=8)
ZNRF3 (n=8)
wt (n=23)
Heaton
0.024
FST expression (log2 norm counts)
3.0
2.5
Nuclear (n=13)
Membrane (n=19)
Lefevre (H295R cell line)
0.19
FST expression (log2 norm counts)
3.3
3.2
3.1
3.0
expressed (n=3)
repressed (n=3)

### FZD7

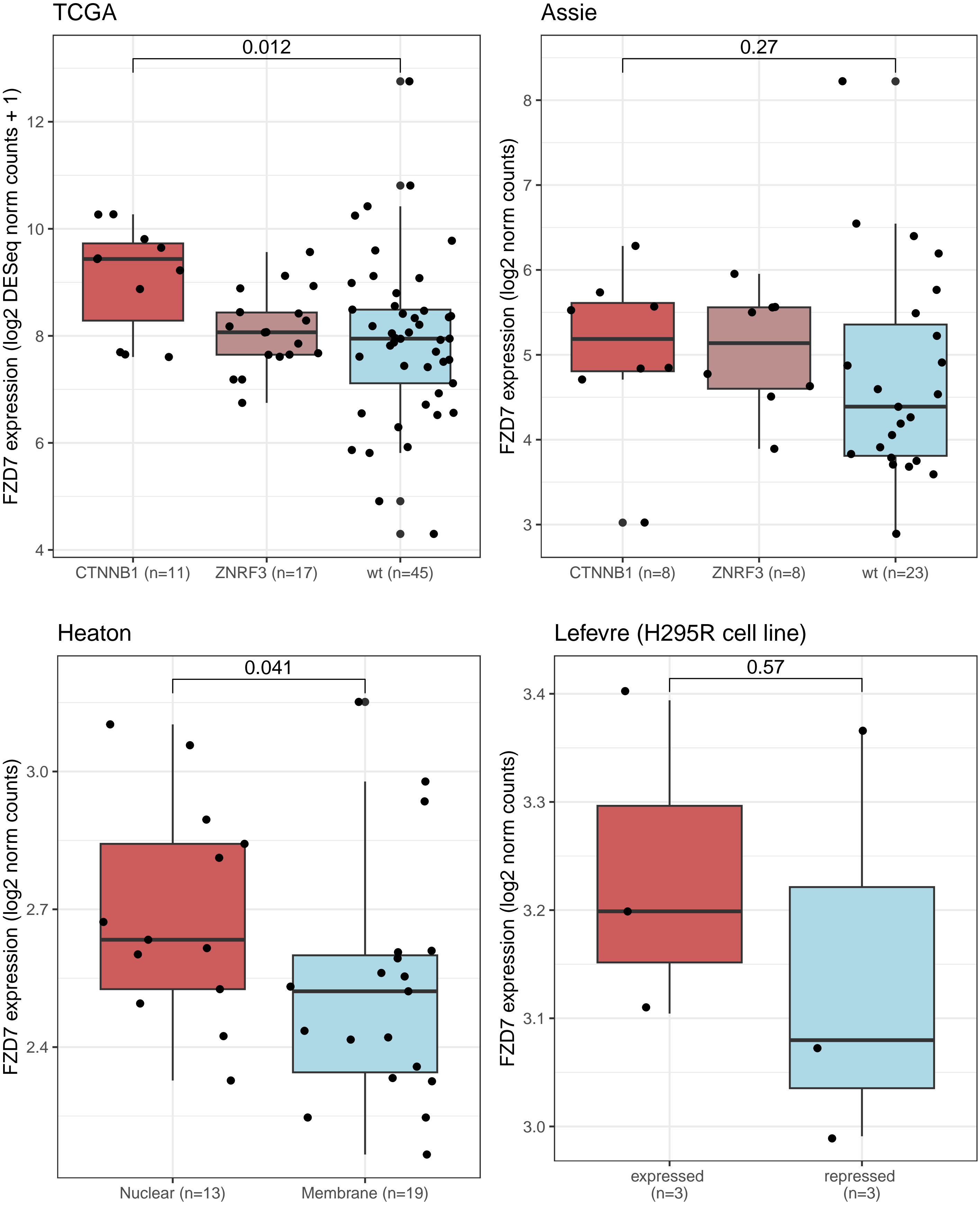

TCGA
0.012
FZD7 expression (log2 DESeq norm counts + 1)
12
10
8
6
4
CTNNB1 (n=11)
ZNRF3 (n=17)
wt (n=45)
Assie
0.27
FZD7 expression (log2 norm counts)
8
7
6
5
4
3
CTNNB1 (n=8)
ZNRF3 (n=8)
wt (n=23)
Heaton
0.041
FZD7 expression (log2 norm counts)
3.0
2.7
2.4
Nuclear (n=13)
Membrane (n=19)
Lefevre (H295R cell line)
0.57
FZD7 expression (log2 norm counts)
3.4
3.3
3.2
3.1
3.0
expressed (n=3)
repressed (n=3)

### GBX2

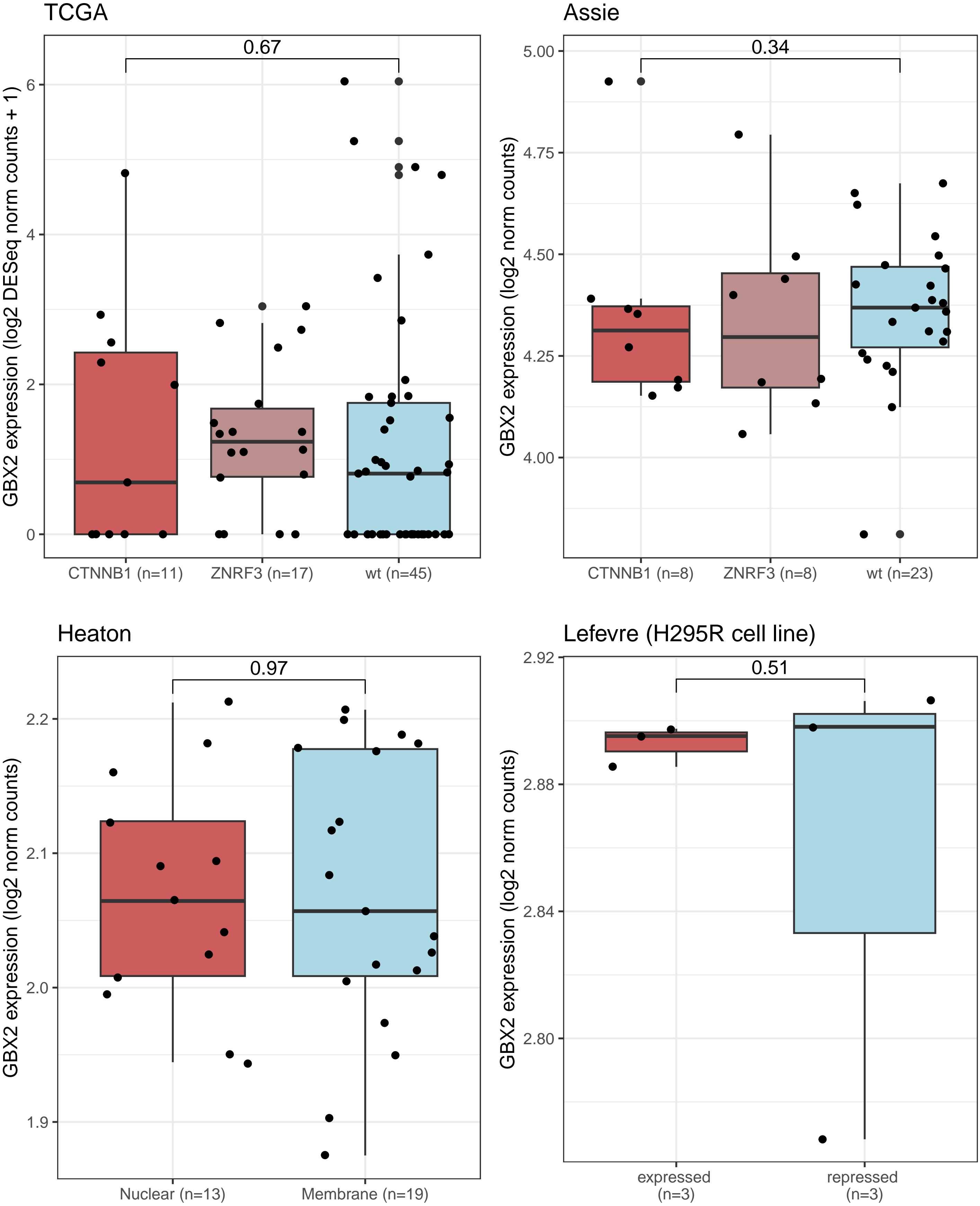

TCGA
GBX2 expression (log2 DESeq norm counts + 1)
0.67
6
4
2
0
CTNNB1 (n=11)
ZNRF3 (n=17)
wt (n=45)
Assie
GBX2 expression (log2 norm counts)
0.34
5.00
4.75
4.50
4.25
4.00
CTNNB1 (n=8)
ZNRF3 (n=8)
wt (n=23)
Heaton
GBX2 expression (log2 norm counts)
0.97
2.2
2.1
2.0
1.9
Nuclear (n=13)
Membrane (n=19)
Lefevre (H295R cell line)
GBX2 expression (log2 norm counts)
0.51
2.92
2.88
2.84
2.80
expressed (n=3)
repressed (n=3)

### HES1

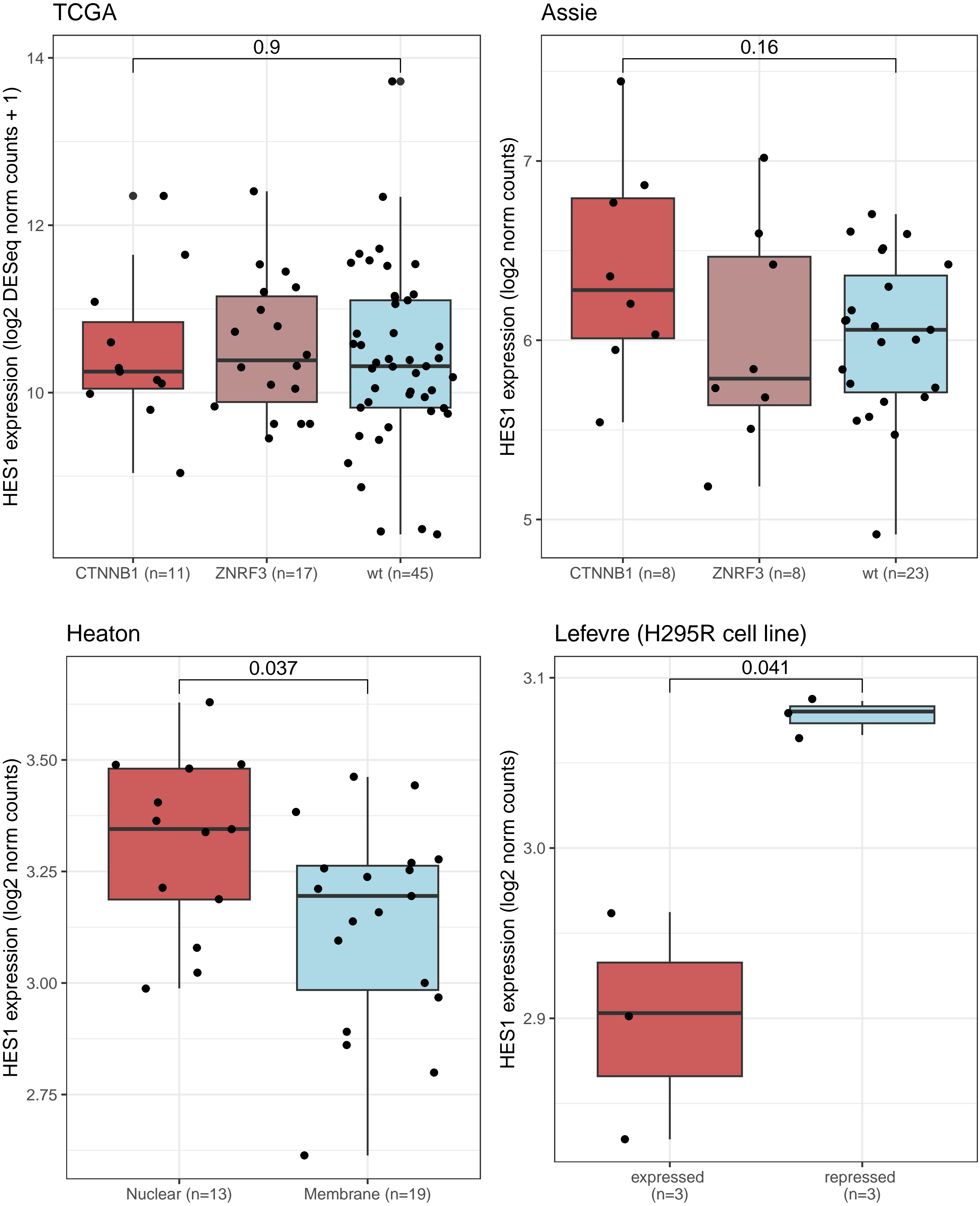

TCGA
HES1 expression (log2 DESeq norm counts + 1)
14
12
10
0.9
CTNNB1 (n=11)
ZNRF3 (n=17)
wt (n=45)
Assie
HES1 expression (log2 norm counts)
7
6
5
0.16
CTNNB1 (n=8)
ZNRF3 (n=8)
wt (n=23)
Heaton
HES1 expression (log2 norm counts)
3.50
3.25
3.00
2.75
0.037
Nuclear (n=13)
Membrane (n=19)
Lefevre (H295R cell line)
HES1 expression (log2 norm counts)
3.1
3.0
2.9
0.041
expressed (n=3)
repressed (n=3)

### HNF1A

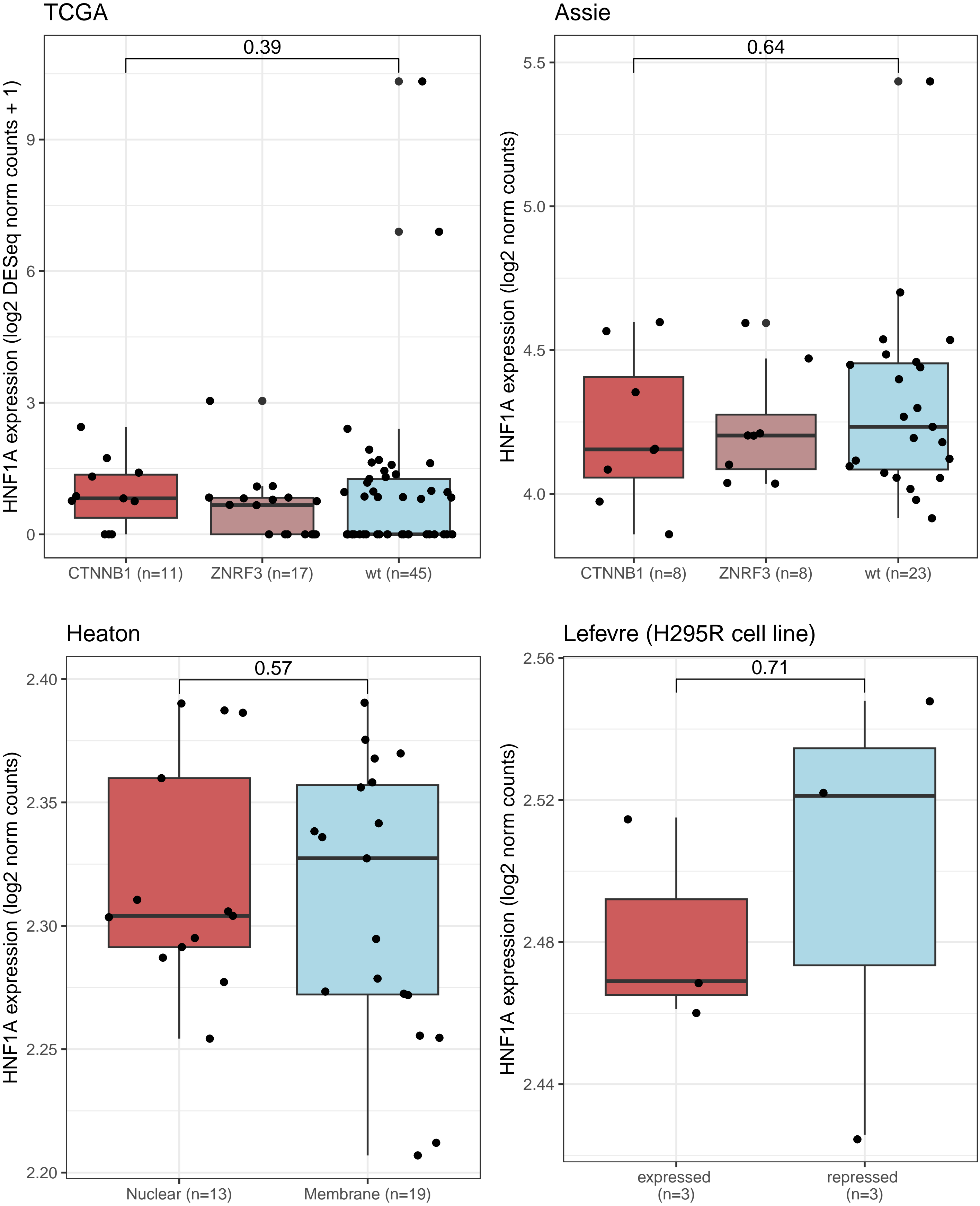

TCGA
HNF1A expression (log2 DESeq norm counts + 1)
0.39
9
6
3
0
CTNNB1 (n=11)
ZNRF3 (n=17)
wt (n=45)
Assie
HNF1A expression (log2 norm counts)
0.64
5.5
5.0
4.5
4.0
CTNNB1 (n=8)
ZNRF3 (n=8)
wt (n=23)
Heaton
HNF1A expression (log2 norm counts)
0.57
2.40
2.35
2.30
2.25
2.20
Nuclear (n=13)
Membrane (n=19)
Lefevre (H295R cell line)
HNF1A expression (log2 norm counts)
0.71
2.56
2.52
2.48
2.44
expressed (n=3)
repressed (n=3)

# ID2

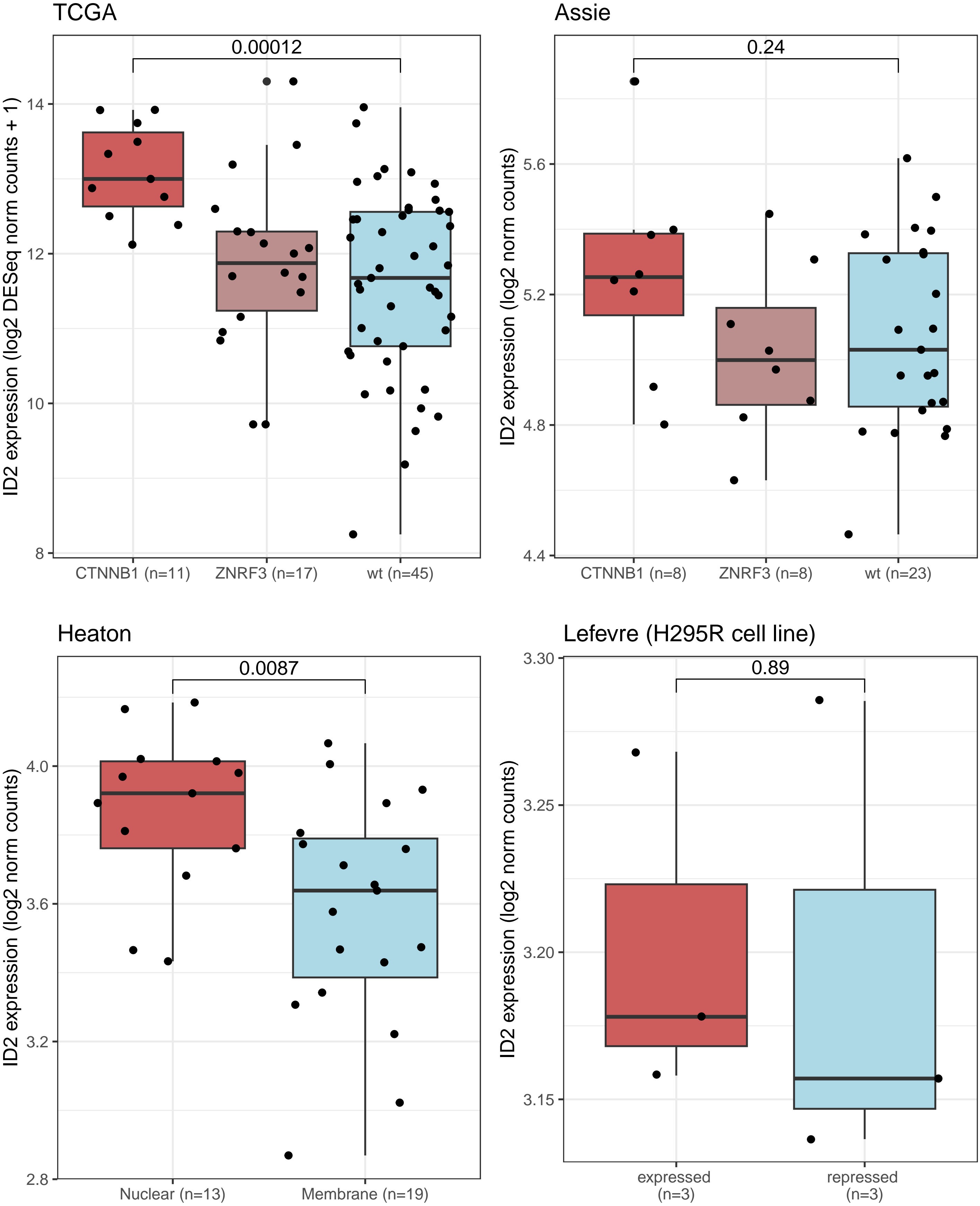

TCGA
0.00012
ID2 expression (log2 DESeq norm counts + 1)
14
12
10
8
CTNNB1 (n=11)
ZNRF3 (n=17)
wt (n=45)
Assie
0.24
ID2 expression (log2 norm counts)
5.6
5.2
4.8
4.4
CTNNB1 (n=8)
ZNRF3 (n=8)
wt (n=23)
Heaton
0.0087
ID2 expression (log2 norm counts)
4.0
3.6
3.2
2.8
Nuclear (n=13)
Membrane (n=19)
Lefevre (H295R cell line)
0.89
ID2 expression (log2 norm counts)
3.30
3.25
3.20
3.15
expressed (n=3)
repressed (n=3)

### JAG1

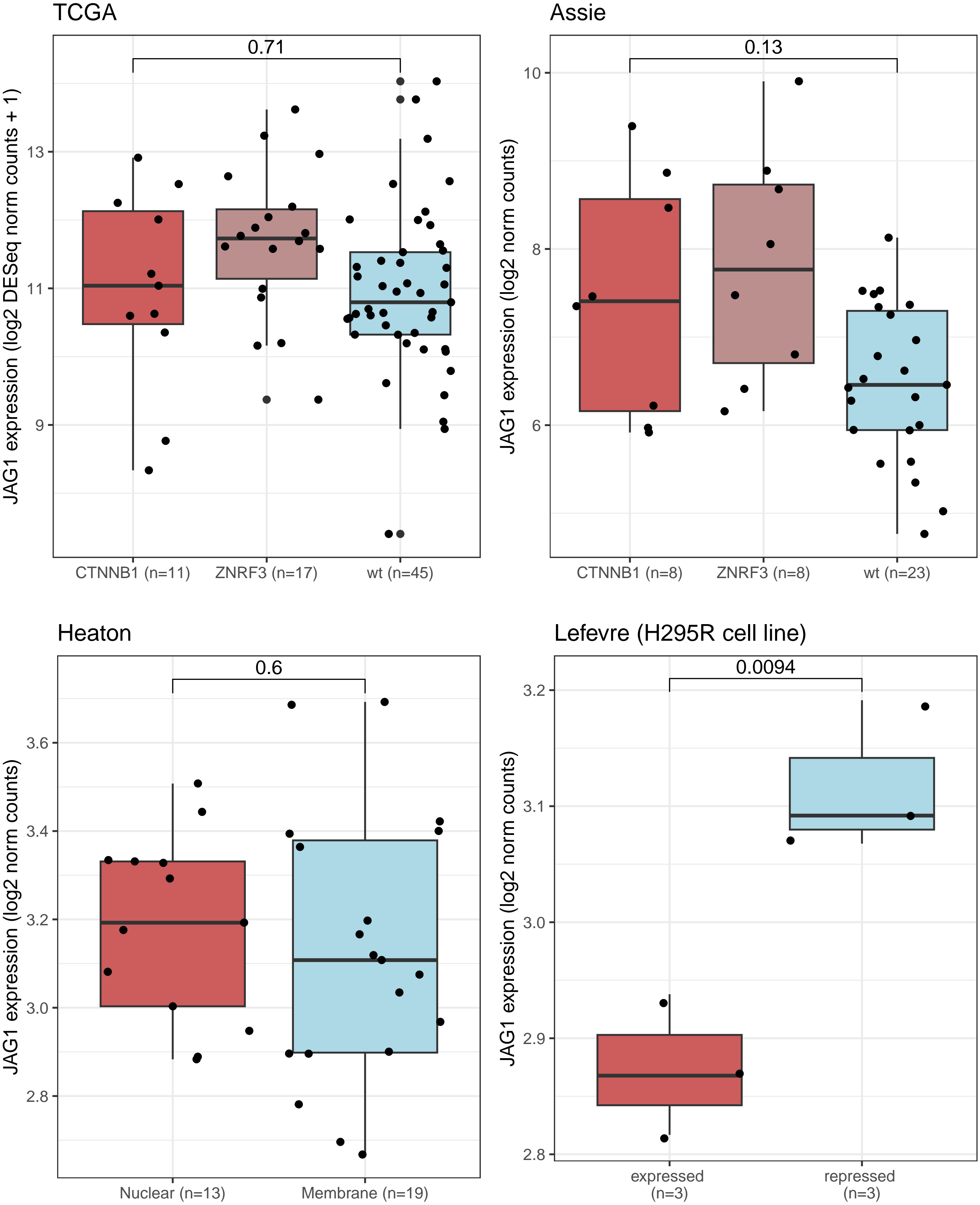

TCGA
JAG1 expression (log2 DESeq norm counts + 1)
13
11
9
0.71
CTNNB1 (n=11)
ZNRF3 (n=17)
wt (n=45)
Assie
JAG1 expression (log2 norm counts)
10
8
6
0.13
CTNNB1 (n=8)
ZNRF3 (n=8)
wt (n=23)
Heaton
JAG1 expression (log2 norm counts)
3.6
3.4
3.2
3.0
2.8
0.6
Nuclear (n=13)
Membrane (n=19)
Lefevre (H295R cell line)
JAG1 expression (log2 norm counts)
3.2
3.1
3.0
2.9
2.8
0.0094
expressed (n=3)
repressed (n=3)

### JUN

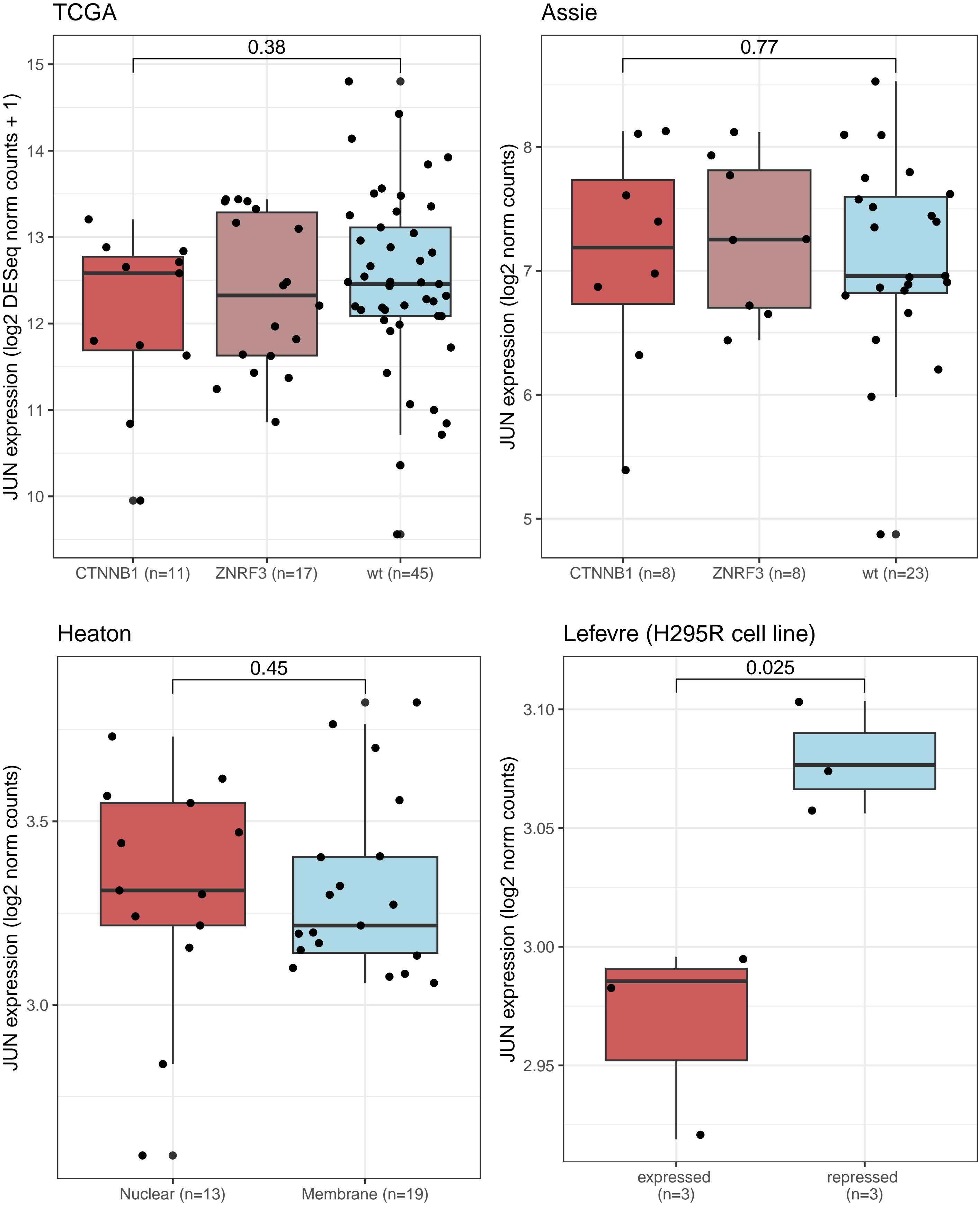

TCGA
JUN expression (log2 DESeq norm counts + 1)
15
14
13
12
11
10
0.38
CTNNB1 (n=11)
ZNRF3 (n=17)
wt (n=45)
Assie
JUN expression (log2 norm counts)
8
7
6
5
0.77
CTNNB1 (n=8)
ZNRF3 (n=8)
wt (n=23)
Heaton
JUN expression (log2 norm counts)
3.5
3.0
0.45
Nuclear (n=13)
Membrane (n=19)
Lefevre (H295R cell line)
JUN expression (log2 norm counts)
3.10
3.05
3.00
2.95
0.025
expressed (n=3)
repressed (n=3)

### KRT5

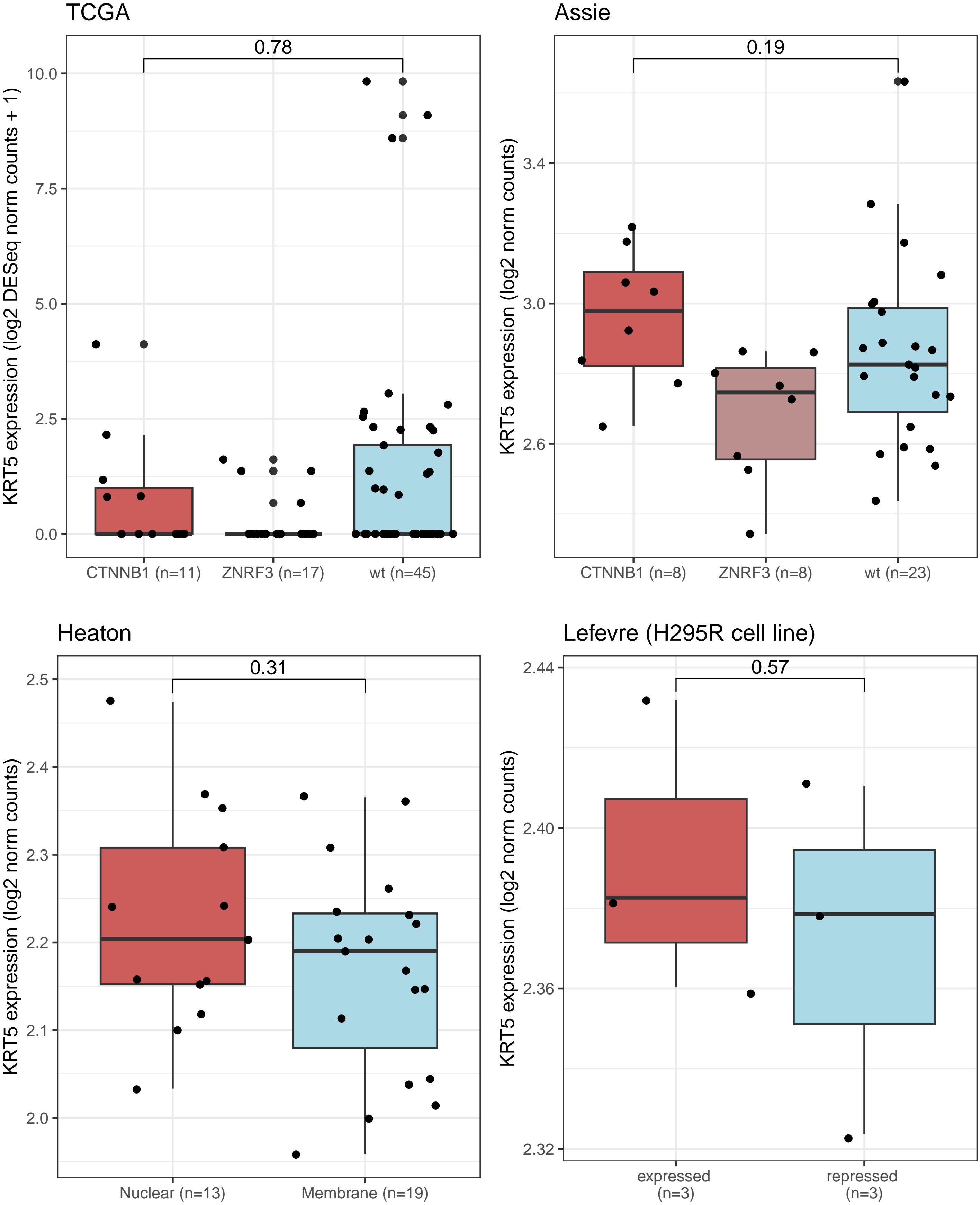

TCGA
KRT5 expression (log2 DESeq norm counts + 1)
0.78
10.0
7.5
5.0
2.5
0.0
CTNNB1 (n=11)
ZNRF3 (n=17)
wt (n=45)
Assie
KRT5 expression (log2 norm counts)
0.19
3.4
3.0
2.6
CTNNB1 (n=8)
ZNRF3 (n=8)
wt (n=23)
Heaton
KRT5 expression (log2 norm counts)
0.31
2.5
2.4
2.3
2.2
2.1
2.0
Nuclear (n=13)
Membrane (n=19)
Lefevre (H295R cell line)
KRT5 expression (log2 norm counts)
0.57
2.44
2.40
2.36
2.32
expressed (n=3)
repressed (n=3)

### L1CAM

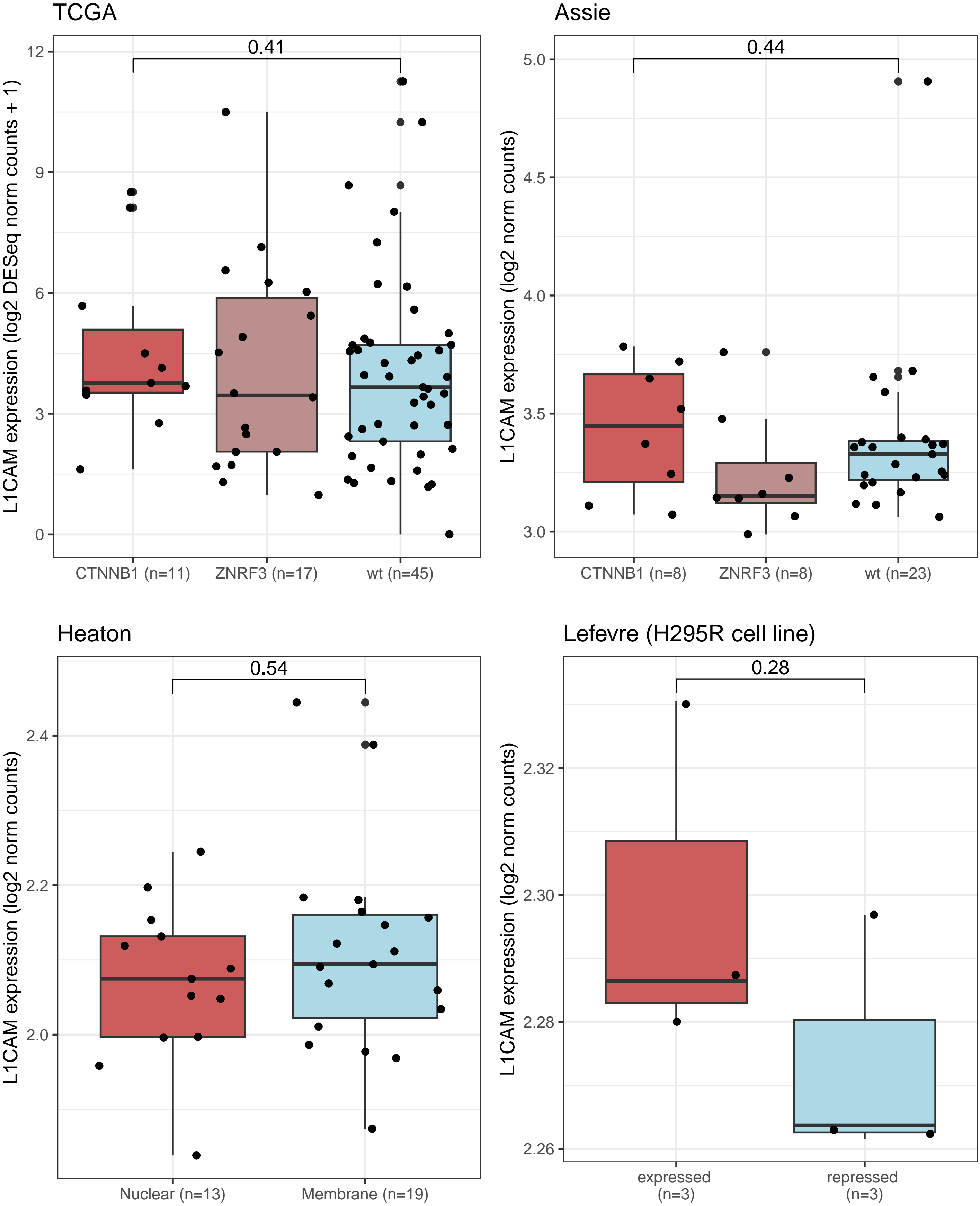

TCGA
L1CAM expression (log2 DESeq norm counts + 1)
12
9
6
3
0
0.41
CTNNB1 (n=11)
ZNRF3 (n=17)
wt (n=45)
Assie
L1CAM expression (log2 norm counts)
5.0
4.5
4.0
3.5
3.0
0.44
CTNNB1 (n=8)
ZNRF3 (n=8)
wt (n=23)
Heaton
L1CAM expression (log2 norm counts)
2.4
2.2
2.0
0.54
Nuclear (n=13)
Membrane (n=19)
Lefevre (H295R cell line)
L1CAM expression (log2 norm counts)
2.32
2.30
2.28
2.26
0.28
expressed (n=3)
repressed (n=3)

### LAMC2

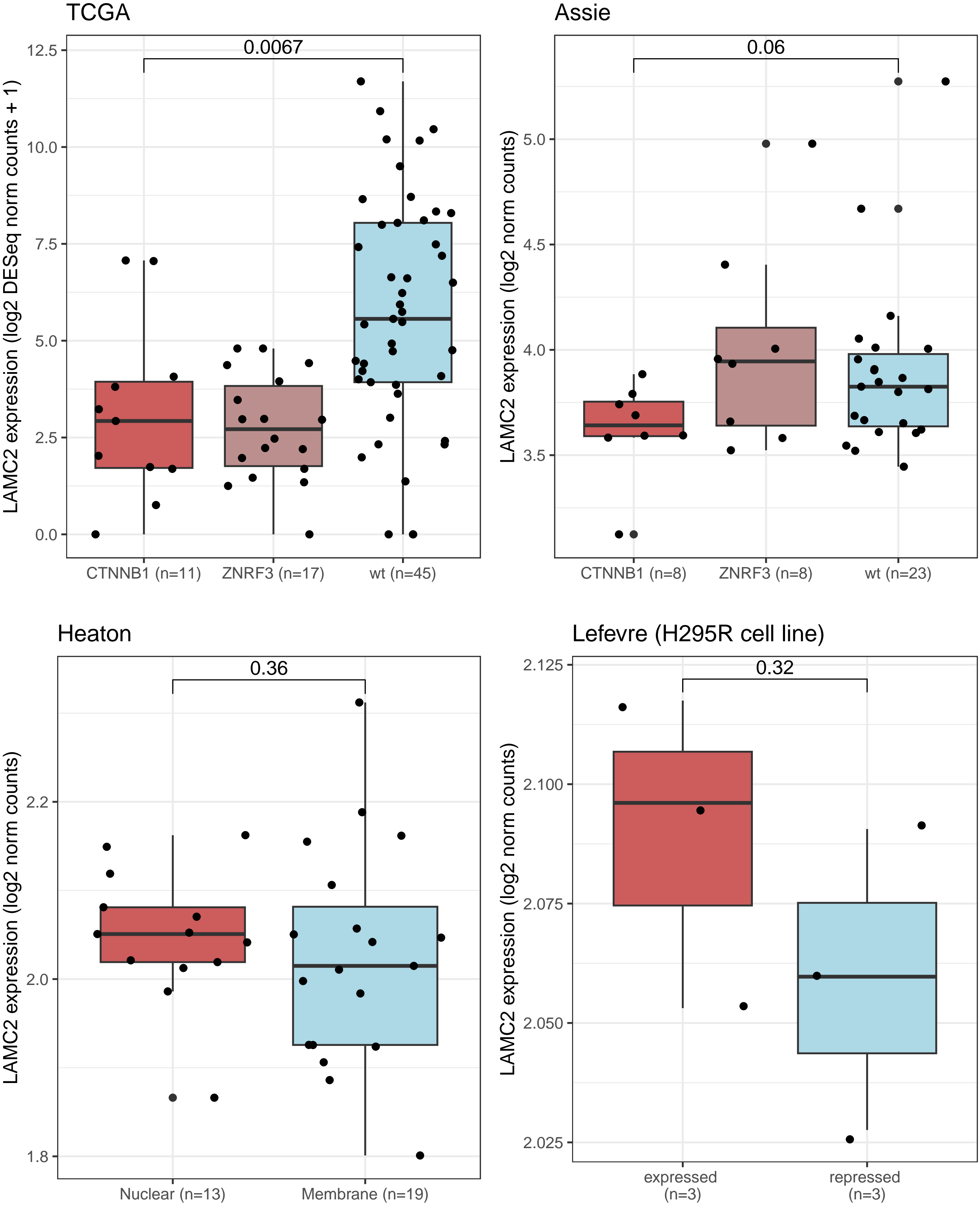

TCGA
LAMC2 expression (log2 DESeq norm counts + 1)
12.5
10.0
7.5
5.0
2.5
0.0
0.0067
CTNNB1 (n=11)
ZNRF3 (n=17)
wt (n=45)
Assie
LAMC2 expression (log2 norm counts)
5.0
4.5
4.0
3.5
0.06
CTNNB1 (n=8)
ZNRF3 (n=8)
wt (n=23)
Heaton
LAMC2 expression (log2 norm counts)
2.2
2.0
1.8
0.36
Nuclear (n=13)
Membrane (n=19)
Lefevre (H295R cell line)
LAMC2 expression (log2 norm counts)
2.125
2.100
2.075
2.050
2.025
0.32
expressed (n=3)
repressed (n=3)

### LEF1

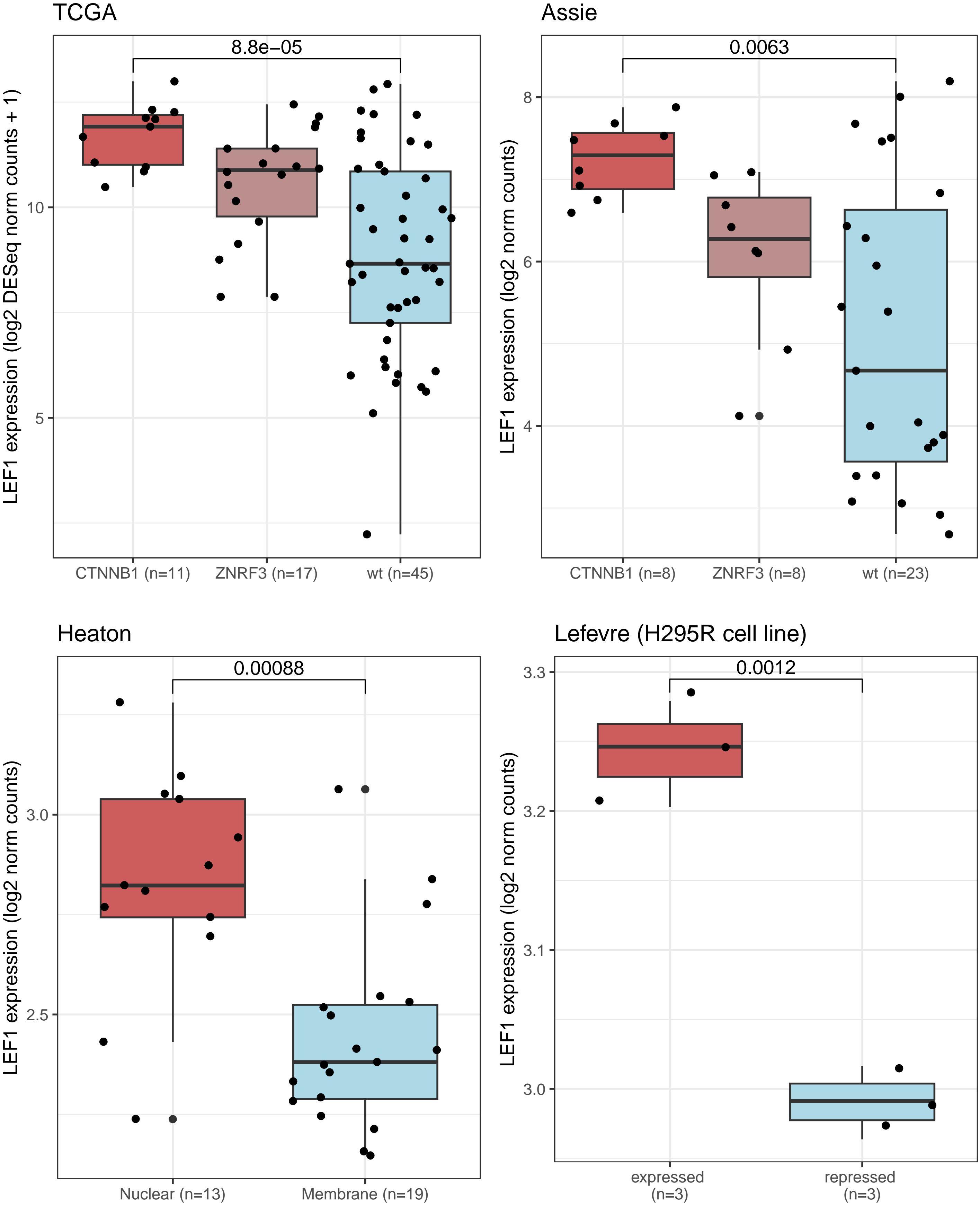

TCGA
LEF1 expression (log2 DESeq norm counts + 1)
10
5
8.8e−05
CTNNB1 (n=11)
ZNRF3 (n=17)
wt (n=45)
Assie
LEF1 expression (log2 norm counts)
8
6
4
0.0063
CTNNB1 (n=8)
ZNRF3 (n=8)
wt (n=23)
Heaton
LEF1 expression (log2 norm counts)
3.0
2.5
0.00088
Nuclear (n=13)
Membrane (n=19)
Lefevre (H295R cell line)
LEF1 expression (log2 norm counts)
3.3
3.2
3.1
3.0
0.0012
expressed (n=3)
repressed (n=3)

### LGR5

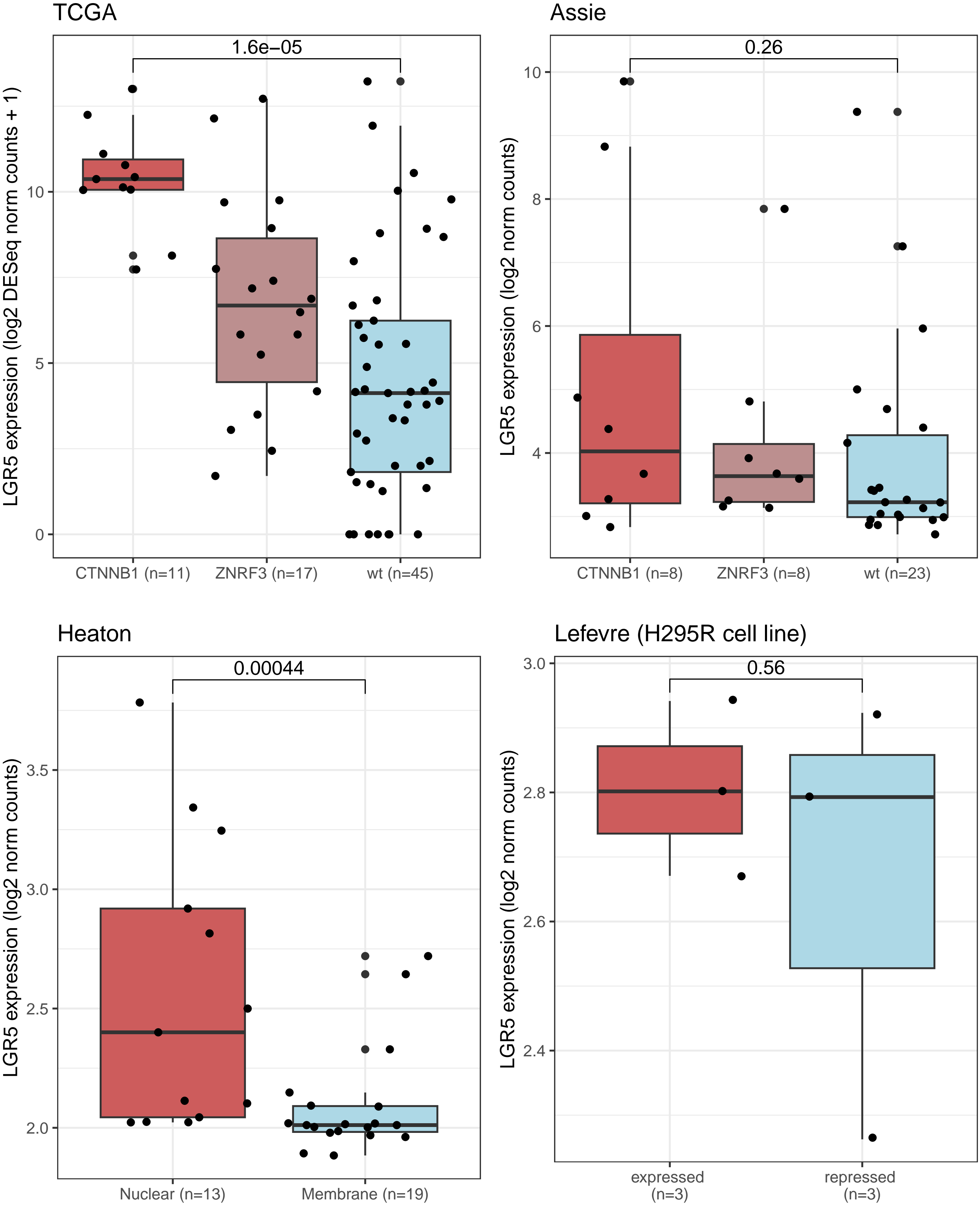


TCGA
LGR5 expression (log2 DESeq norm counts + 1)
1.6e−05
10
5
0
CTNNB1 (n=11)
ZNRF3 (n=17)
wt (n=45)
Assie
LGR5 expression (log2 norm counts)
0.26
10
8
6
4
CTNNB1 (n=8)
ZNRF3 (n=8)
wt (n=23)
Heaton
LGR5 expression (log2 norm counts)
0.00044
3.5
3.0
2.5
2.0
Nuclear (n=13)
Membrane (n=19)
Lefevre (H295R cell line)
LGR5 expression (log2 norm counts)
0.56
3.0
2.8
2.6
2.4
expressed (n=3)
repressed (n=3)

### MMP14

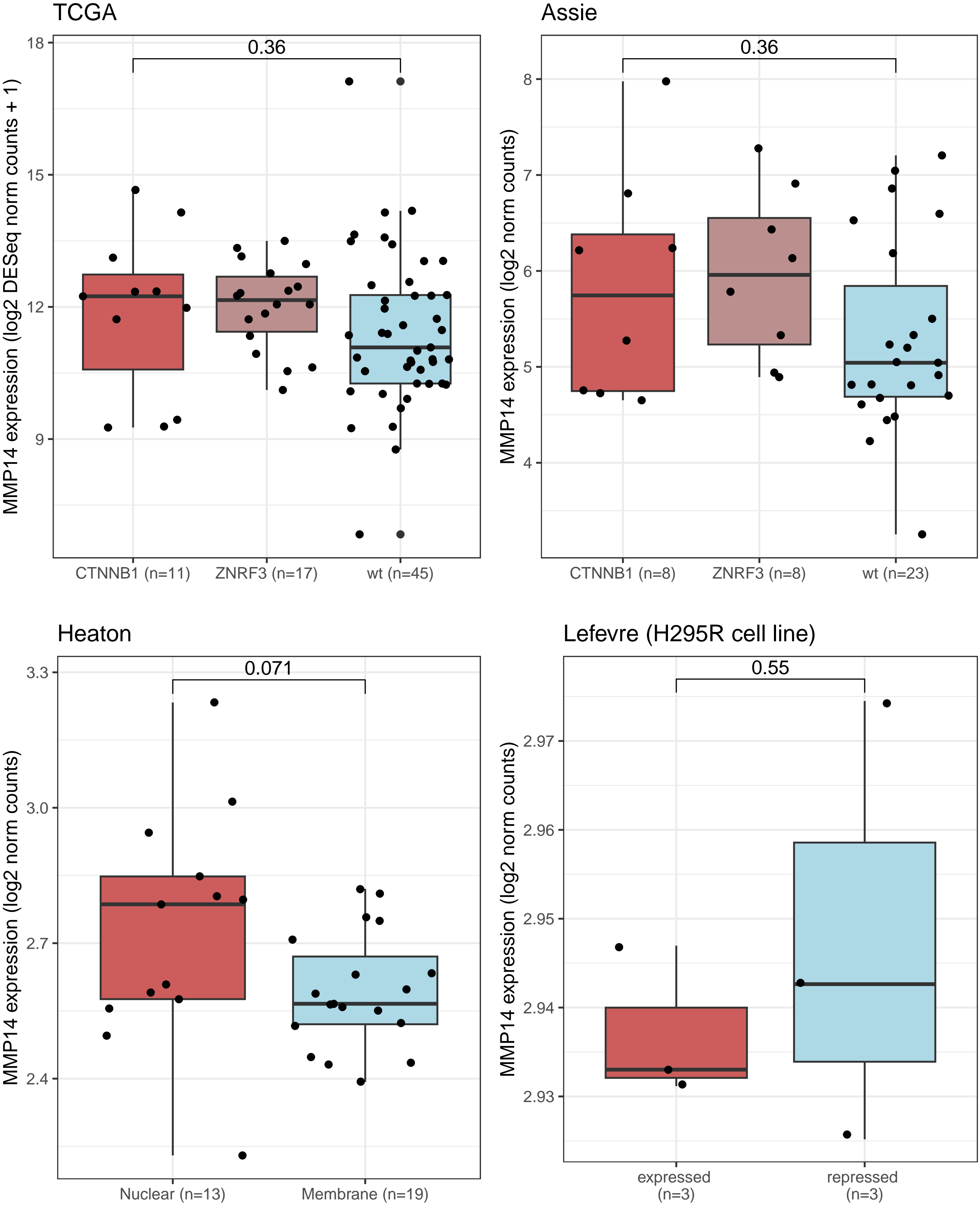

TCGA
0.36
MMP14 expression (log2 DESeq norm counts + 1)
18
15
12
9
CTNNB1 (n=11)
ZNRF3 (n=17)
wt (n=45)
Assie
0.36
MMP14 expression (log2 norm counts)
8
7
6
5
4
CTNNB1 (n=8)
ZNRF3 (n=8)
wt (n=23)
Heaton
0.071
MMP14 expression (log2 norm counts)
3.3
3.0
2.7
2.4
Nuclear (n=13)
Membrane (n=19)
Lefevre (H295R cell line)
0.55
MMP14 expression (log2 norm counts)
2.97
2.96
2.95
2.94
2.93
expressed (n=3)
repressed (n=3)

### MMP7

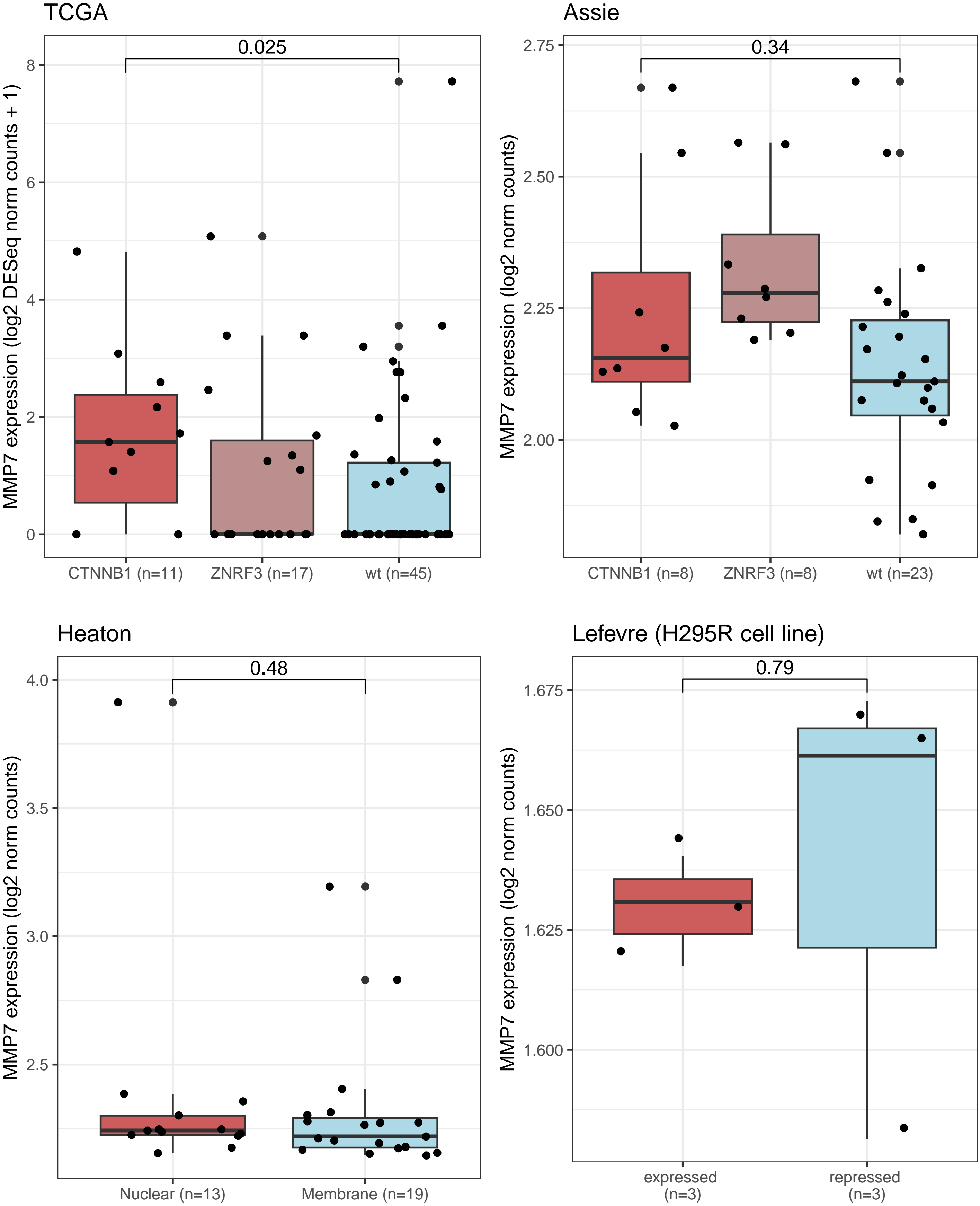

TCGA
0.025
MMP7 expression (log2 DESeq norm counts + 1)
8
6
4
2
0
CTNNB1 (n=11)
ZNRF3 (n=17)
wt (n=45)
Assie
0.34
MMP7 expression (log2 norm counts)
2.75
2.50
2.25
2.00
CTNNB1 (n=8)
ZNRF3 (n=8)
wt (n=23)
Heaton
0.48
MMP7 expression (log2 norm counts)
4.0
3.5
3.0
2.5
Nuclear (n=13)
Membrane (n=19)
Lefevre (H295R cell line)
0.79
MMP7 expression (log2 norm counts)
1.675
1.650
1.625
1.600
expressed (n=3)
repressed (n=3)

### MYC

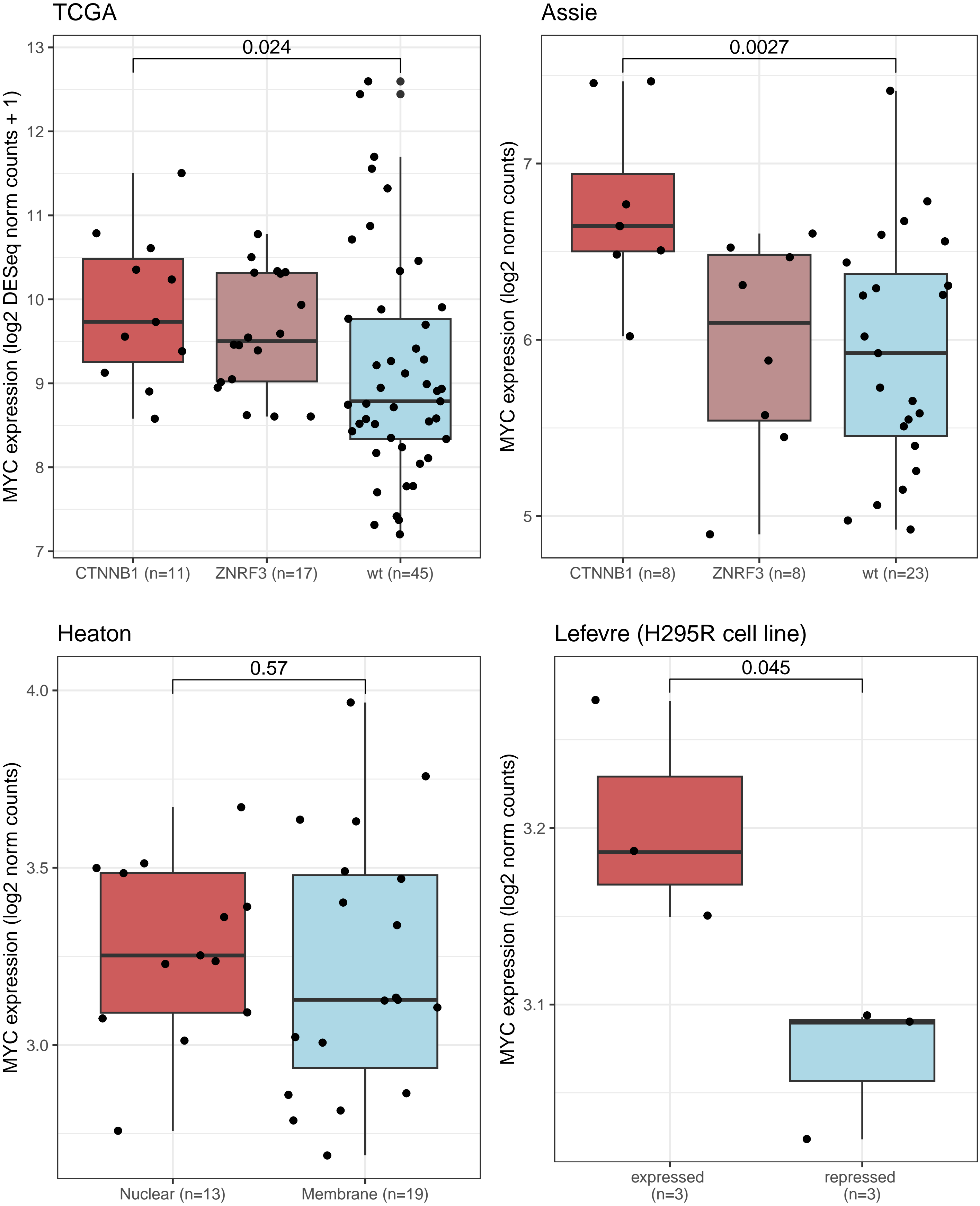

TCGA
MYC expression (log2 DESeq norm counts + 1)
0.024
13
12
11
10
9
8
7
CTNNB1 (n=11)
ZNRF3 (n=17)
wt (n=45)
Assie
MYC expression (log2 norm counts)
0.0027
7
6
5
CTNNB1 (n=8)
ZNRF3 (n=8)
wt (n=23)
Heaton
MYC expression (log2 norm counts)
0.57
4.0
3.5
3.0
Nuclear (n=13)
Membrane (n=19)
Lefevre (H295R cell line)
MYC expression (log2 norm counts)
0.045
3.2
3.1
expressed (n=3)
repressed (n=3)

### MYCBP

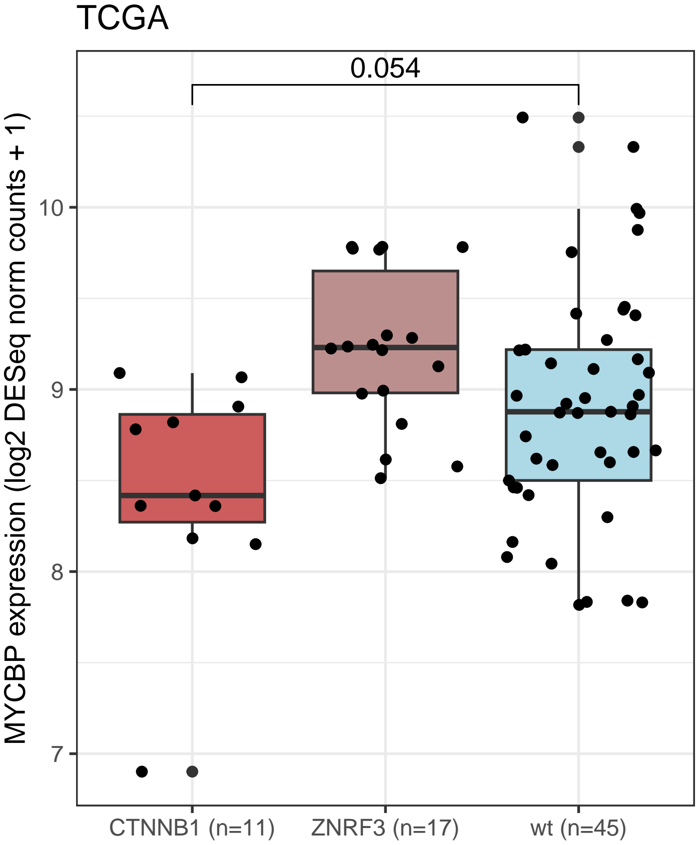

TCGA
0.054
MYCBP expression (log2 DESeq norm counts + 1)
10
9
8
7
CTNNB1 (n=11)
ZNRF3 (n=17)
wt (n=45)

### NEDD9

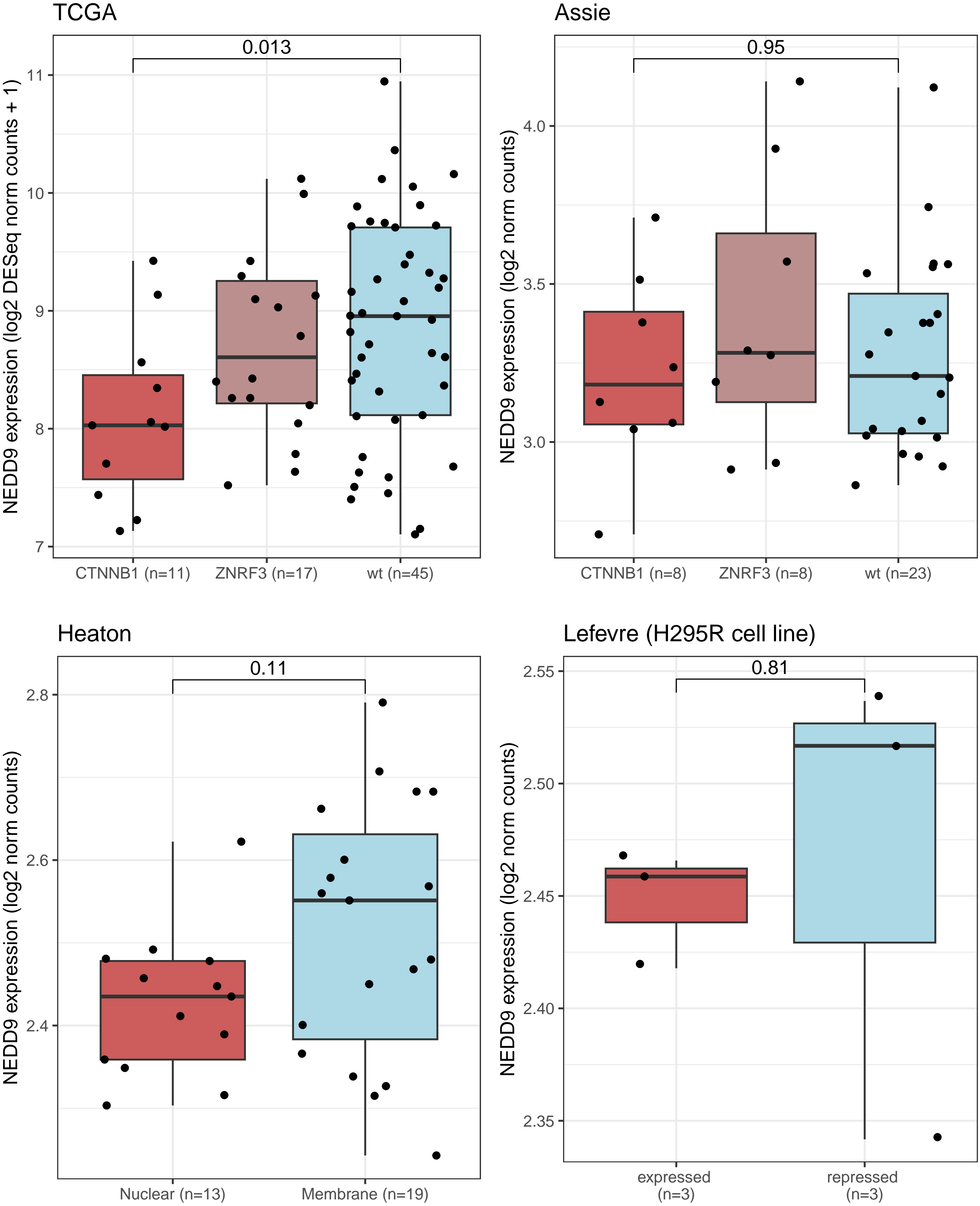

TCGA
NEDD9 expression (log2 DESeq norm counts + 1)
0.013
11
10
9
8
7
CTNNB1 (n=11)
ZNRF3 (n=17)
wt (n=45)
Assie
NEDD9 expression (log2 norm counts)
0.95
4.0
3.5
3.0
CTNNB1 (n=8)
ZNRF3 (n=8)
wt (n=23)
Heaton
NEDD9 expression (log2 norm counts)
0.11
2.8
2.6
2.4
Nuclear (n=13)
Membrane (n=19)
Lefevre (H295R cell line)
NEDD9 expression (log2 norm counts)
0.81
2.55
2.50
2.45
2.40
2.35
expressed (n=3)
repressed (n=3)

### NEUROD1

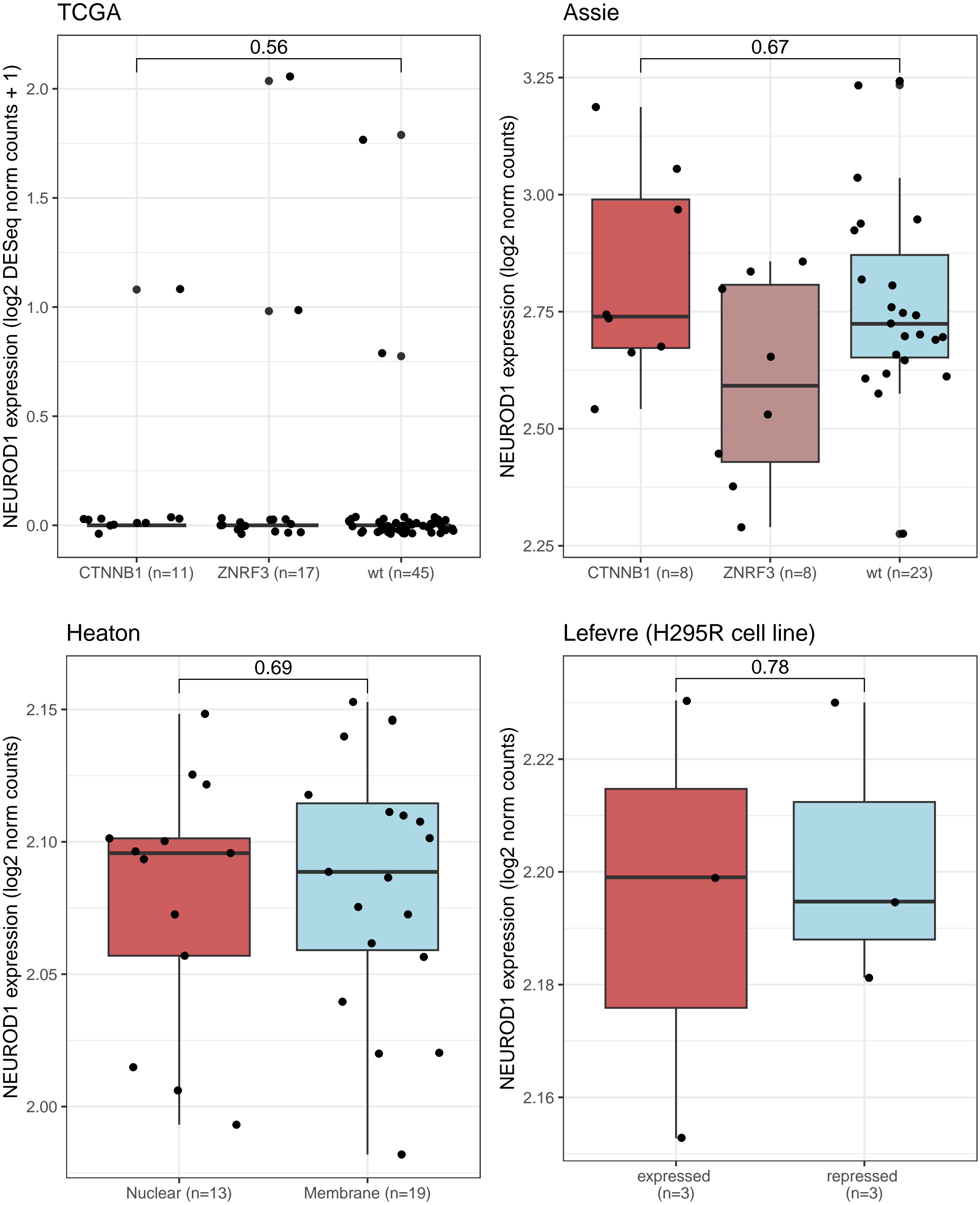

TCGA
NEUROD1 expression (log2 DESeq norm counts + 1)
0.56
2.0
1.5
1.0
0.5
0.0
CTNNB1 (n=11)
ZNRF3 (n=17)
wt (n=45)
Assie
NEUROD1 expression (log2 norm counts)
0.67
3.25
3.00
2.75
2.50
2.25
CTNNB1 (n=8)
ZNRF3 (n=8)
wt (n=23)
Heaton
NEUROD1 expression (log2 norm counts)
0.69
2.15
2.10
2.05
2.00
Nuclear (n=13)
Membrane (n=19)
Lefevre (H295R cell line)
NEUROD1 expression (log2 norm counts)
0.78
2.22
2.20
2.18
2.16
expressed (n=3)
repressed (n=3)

### NEUROG1

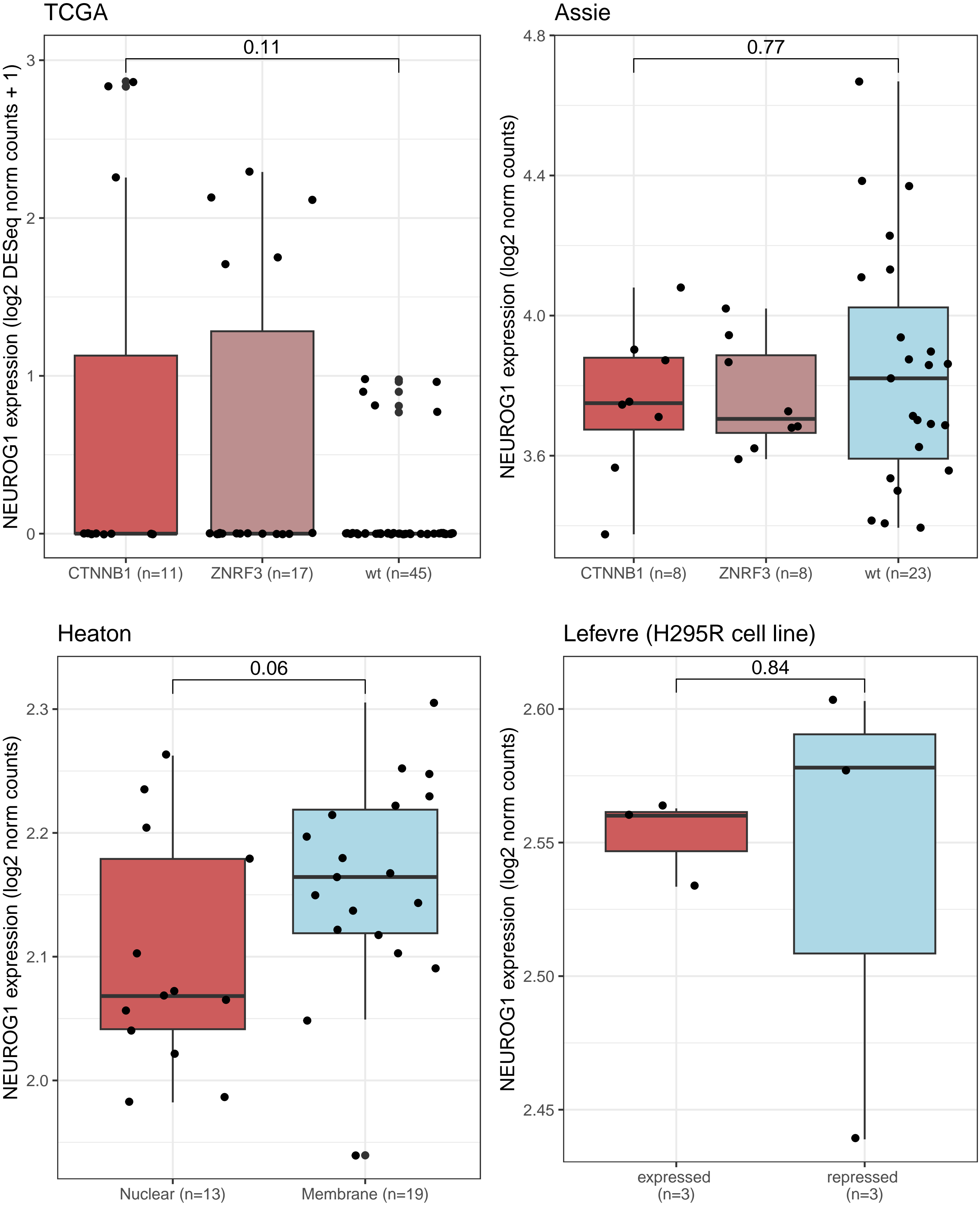


TCGA
NEUROG1 expression (log2 DESeq norm counts + 1)
3
2
1
0
0.11
CTNNB1 (n=11)
ZNRF3 (n=17)
wt (n=45)
Assie
NEUROG1 expression (log2 norm counts)
4.8
4.4
4.0
3.6
0.77
CTNNB1 (n=8)
ZNRF3 (n=8)
wt (n=23)
Heaton
NEUROG1 expression (log2 norm counts)
2.3
2.2
2.1
2.0
0.06
Nuclear (n=13)
Membrane (n=19)
Lefevre (H295R cell line)
NEUROG1 expression (log2 norm counts)
2.60
2.55
2.50
2.45
0.84
expressed (n=3)
repressed (n=3)

### NOS2

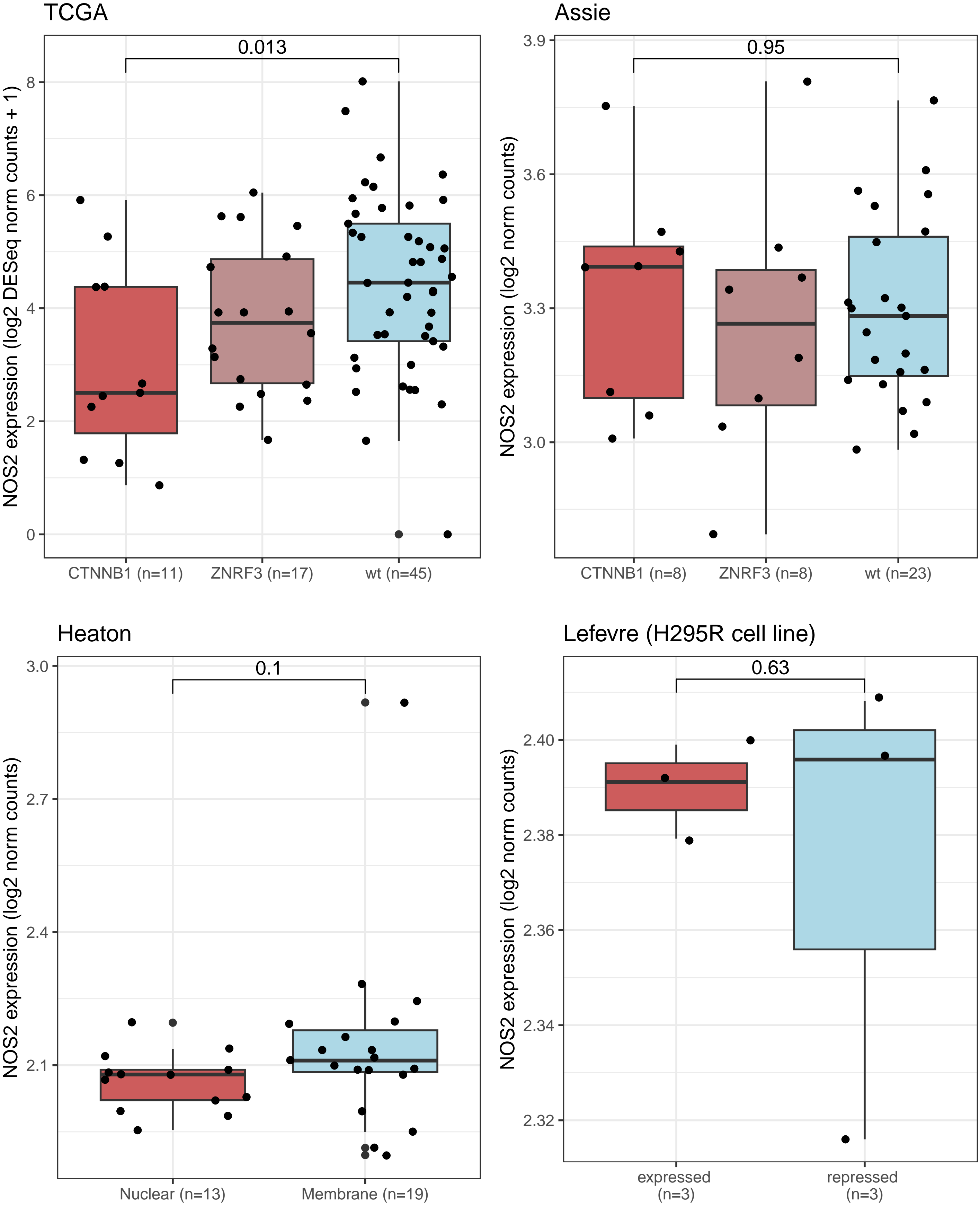


TCGA
NOS2 expression (log2 DESeq norm counts + 1)
0.013
8
6
4
2
0
CTNNB1 (n=11)
ZNRF3 (n=17)
wt (n=45)
Assie
NOS2 expression (log2 norm counts)
0.95
3.9
3.6
3.3
3.0
CTNNB1 (n=8)
ZNRF3 (n=8)
wt (n=23)
Heaton
NOS2 expression (log2 norm counts)
0.1
3.0
2.7
2.4
2.1
Nuclear (n=13)
Membrane (n=19)
Lefevre (H295R cell line)
NOS2 expression (log2 norm counts)
0.63
2.40
2.38
2.36
2.34
2.32
expressed (n=3)
repressed (n=3)

### NOTCH2

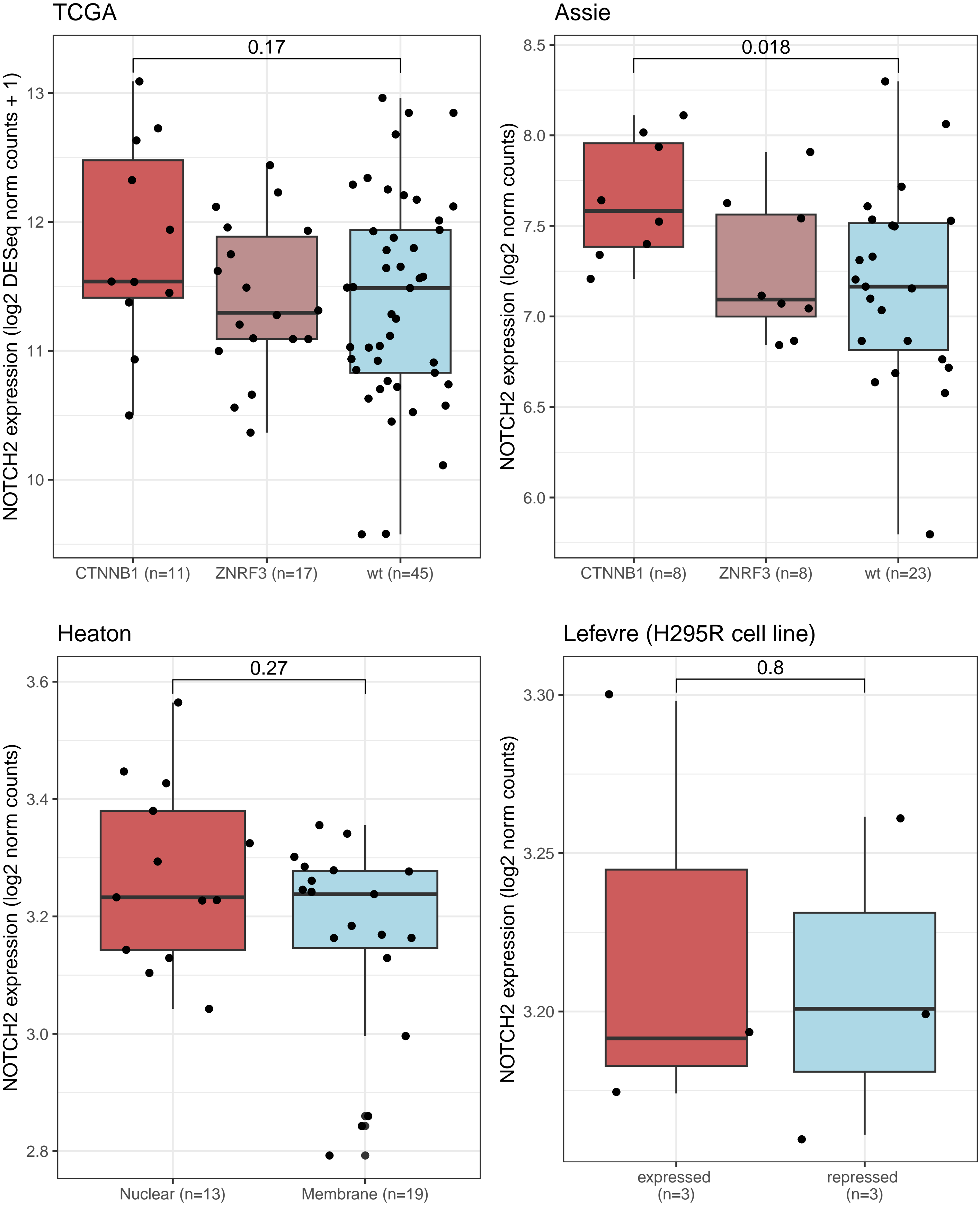

TCGA
NOTCH2 expression (log2 DESeq norm counts + 1)
13
12
11
10
0.17
CTNNB1 (n=11)
ZNRF3 (n=17)
wt (n=45)
Assie
NOTCH2 expression (log2 norm counts)
8.5
8.0
7.5
7.0
6.5
6.0
0.018
CTNNB1 (n=8)
ZNRF3 (n=8)
wt (n=23)
Heaton
NOTCH2 expression (log2 norm counts)
3.6
3.4
3.2
3.0
2.8
0.27
Nuclear (n=13)
Membrane (n=19)
Lefevre (H295R cell line)
NOTCH2 expression (log2 norm counts)
3.30
3.25
3.20
0.8
expressed (n=3)
repressed (n=3)

### NRCAM

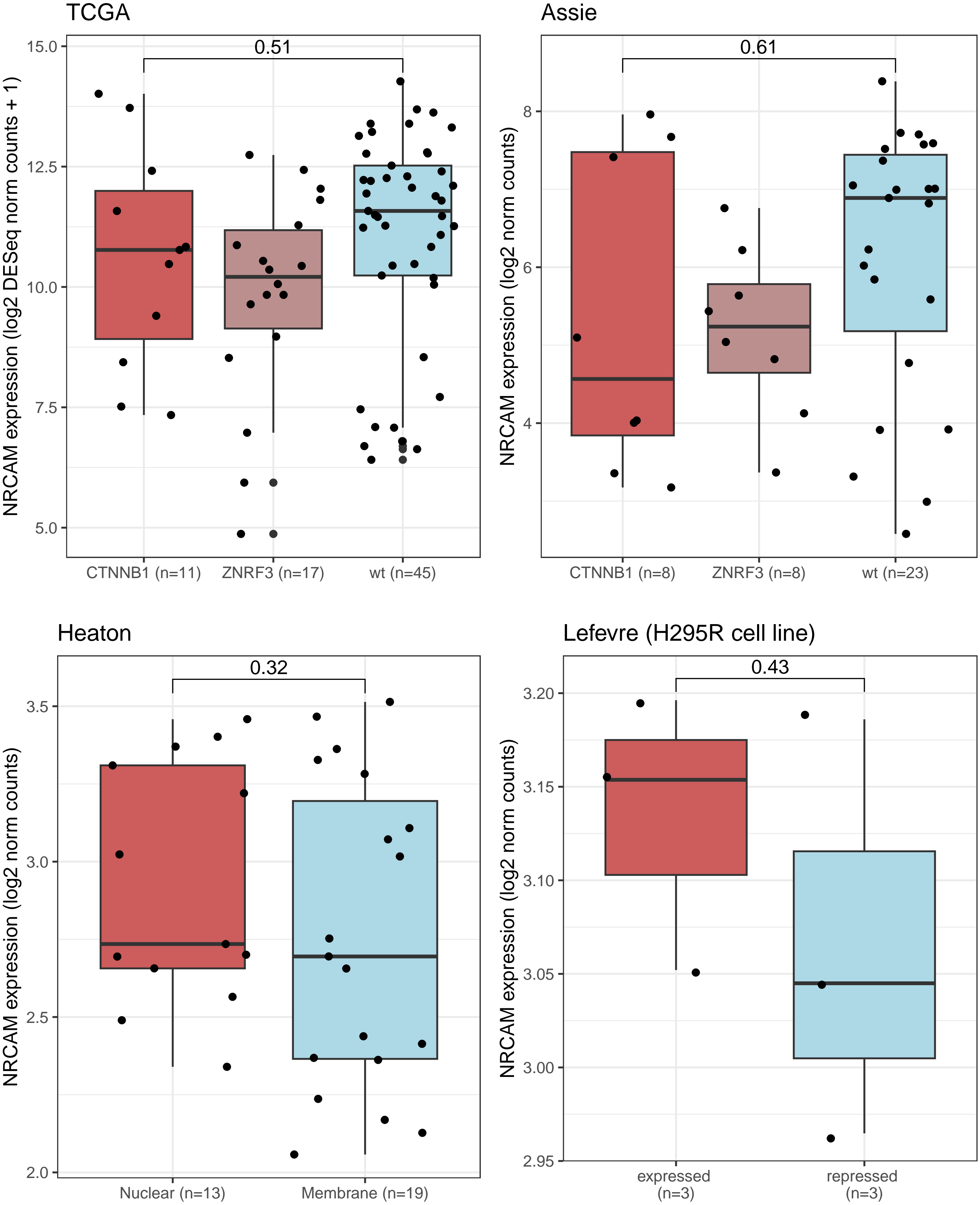

TCGA
NRCAM expression (log2 DESeq norm counts + 1)
15.0
12.5
10.0
7.5
5.0
0.51
CTNNB1 (n=11)
ZNRF3 (n=17)
wt (n=45)
Assie
NRCAM expression (log2 norm counts)
8
6
4
0.61
CTNNB1 (n=8)
ZNRF3 (n=8)
wt (n=23)
Heaton
NRCAM expression (log2 norm counts)
3.5
3.0
2.5
2.0
0.32
Nuclear (n=13)
Membrane (n=19)
Lefevre (H295R cell line)
NRCAM expression (log2 norm counts)
3.20
3.15
3.10
3.05
3.00
2.95
0.43
expressed (n=3)
repressed (n=3)

### PDE2A

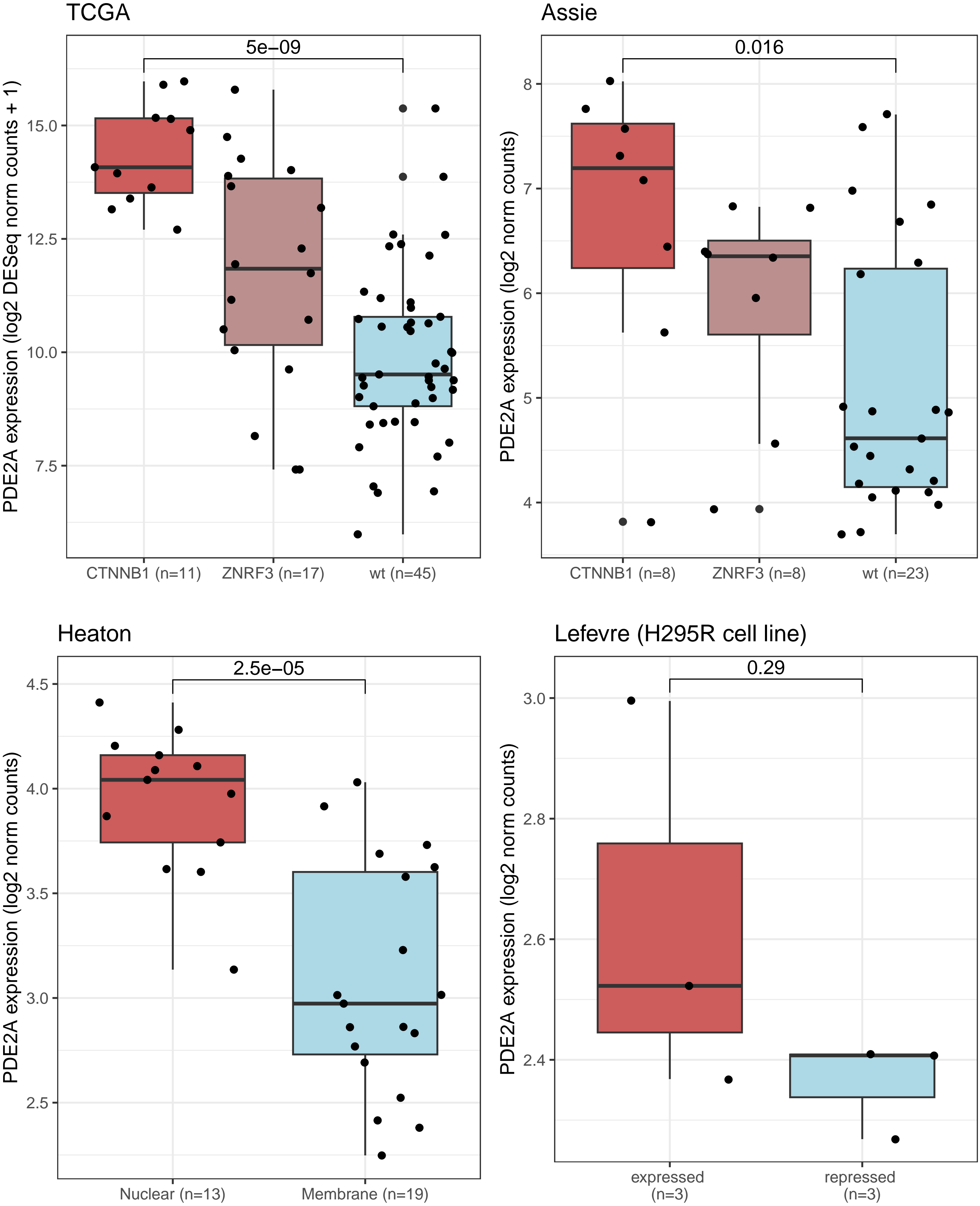


TCGA
PDE2A expression (log2 DESeq norm counts + 1)
15.0
12.5
10.0
7.5
5e−09
CTNNB1 (n=11)
ZNRF3 (n=17)
wt (n=45)
Assie
PDE2A expression (log2 norm counts)
8
7
6
5
4
0.016
CTNNB1 (n=8)
ZNRF3 (n=8)
wt (n=23)
Heaton
PDE2A expression (log2 norm counts)
4.5
4.0
3.5
3.0
2.5
2.5e−05
Nuclear (n=13)
Membrane (n=19)
Lefevre (H295R cell line)
PDE2A expression (log2 norm counts)
3.0
2.8
2.6
2.4
0.29
expressed (n=3)
repressed (n=3)

### PLAU

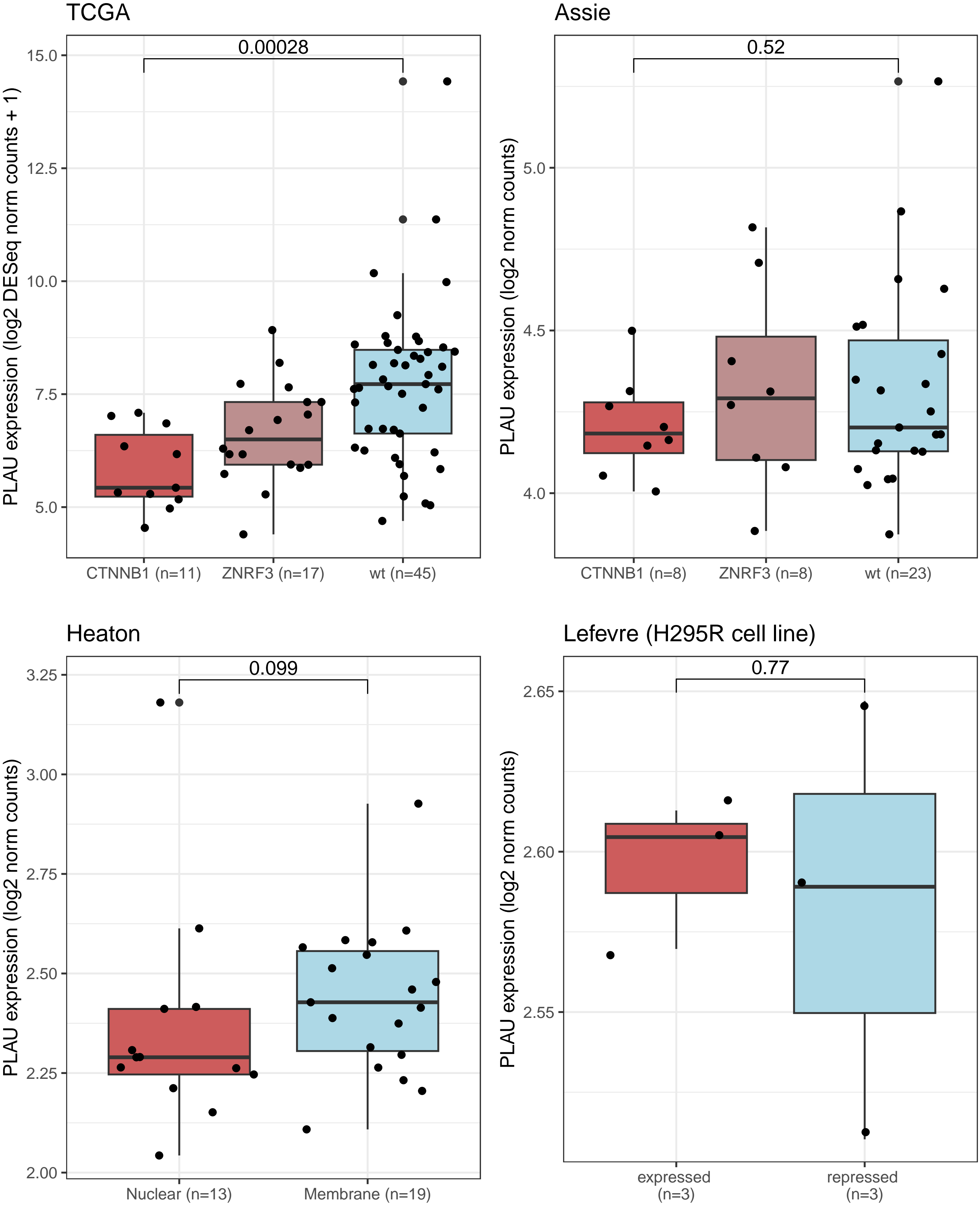

TCGA
PLAU expression (log2 DESeq norm counts + 1)
15.0
12.5
10.0
7.5
5.0
0.00028
CTNNB1 (n=11)
ZNRF3 (n=17)
wt (n=45)
Assie
PLAU expression (log2 norm counts)
5.0
4.5
4.0
0.52
CTNNB1 (n=8)
ZNRF3 (n=8)
wt (n=23)
Heaton
PLAU expression (log2 norm counts)
3.25
3.00
2.75
2.50
2.25
2.00
0.099
Nuclear (n=13)
Membrane (n=19)
Lefevre (H295R cell line)
PLAU expression (log2 norm counts)
2.65
2.60
2.55
0.77
expressed (n=3)
repressed (n=3)

### PPARD

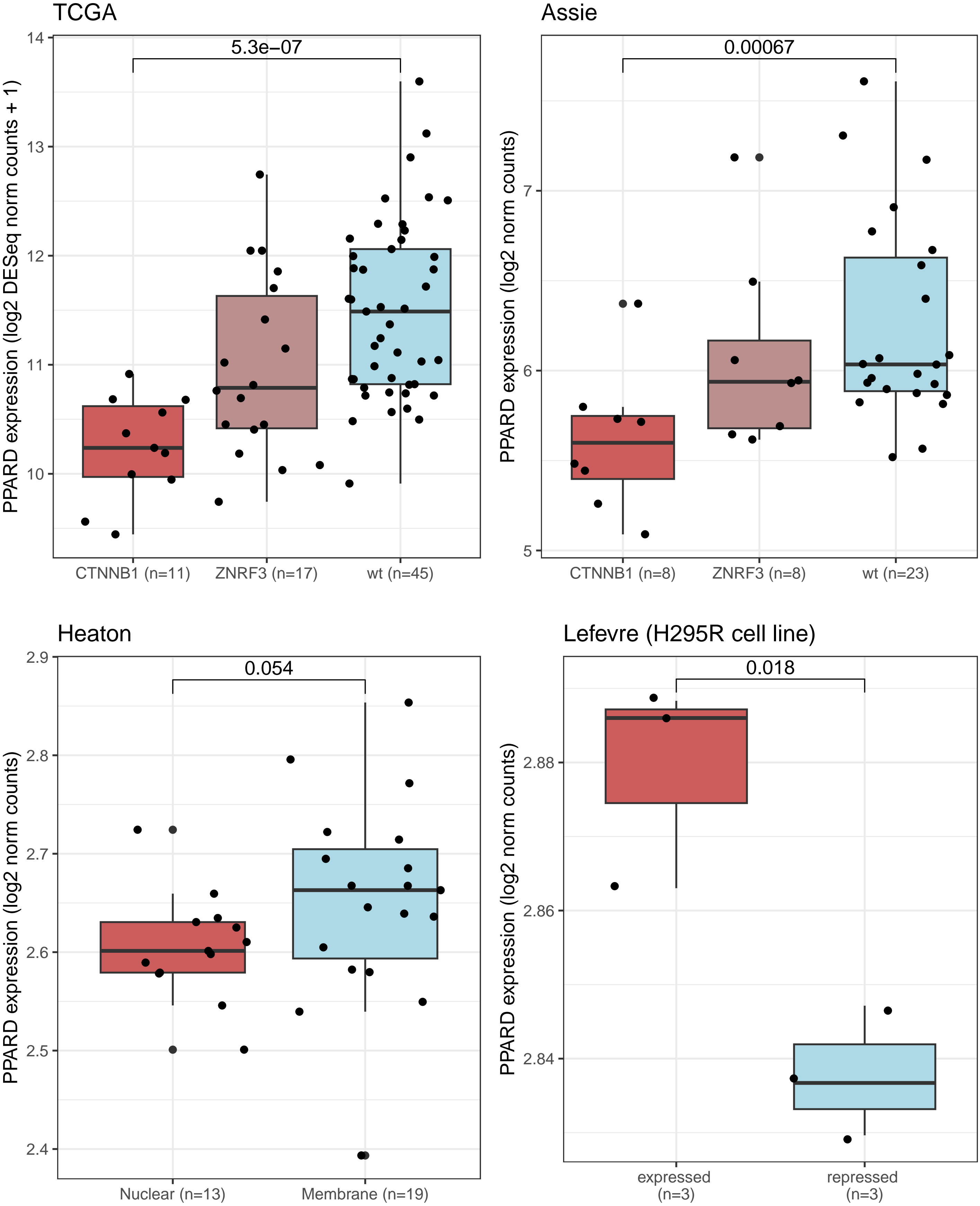


TCGA
PPARD expression (log2 DESeq norm counts + 1)
14
13
12
11
10
5.3e−07
CTNNB1 (n=11)
ZNRF3 (n=17)
wt (n=45)
Assie
PPARD expression (log2 norm counts)
7
6
5
0.00067
CTNNB1 (n=8)
ZNRF3 (n=8)
wt (n=23)
Heaton
PPARD expression (log2 norm counts)
2.9
2.8
2.7
2.6
2.5
2.4
0.054
Nuclear (n=13)
Membrane (n=19)
Lefevre (H295R cell line)
PPARD expression (log2 norm counts)
2.88
2.86
2.84
0.018
expressed (n=3)
repressed (n=3)

### PTGS2

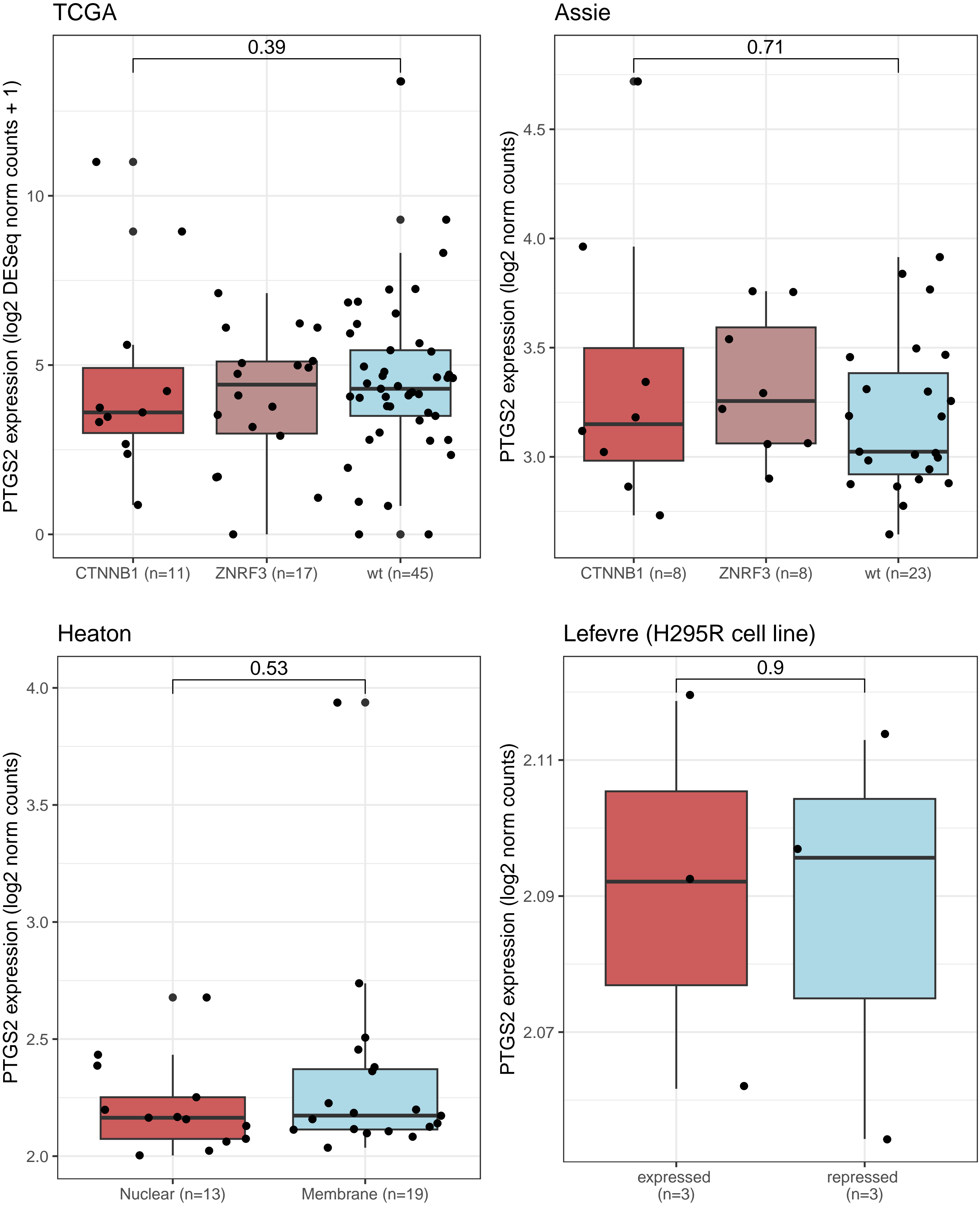

TCGA
PTGS2 expression (log2 DESeq norm counts + 1)
0.39
10
5
0
CTNNB1 (n=11)
ZNRF3 (n=17)
wt (n=45)
Assie
PTGS2 expression (log2 norm counts)
0.71
4.5
4.0
3.5
3.0
CTNNB1 (n=8)
ZNRF3 (n=8)
wt (n=23)
Heaton
PTGS2 expression (log2 norm counts)
0.53
4.0
3.5
3.0
2.5
2.0
Nuclear (n=13)
Membrane (n=19)
Lefevre (H295R cell line)
PTGS2 expression (log2 norm counts)
0.9
2.11
2.09
2.07
expressed (n=3)
repressed (n=3)

# S100A4

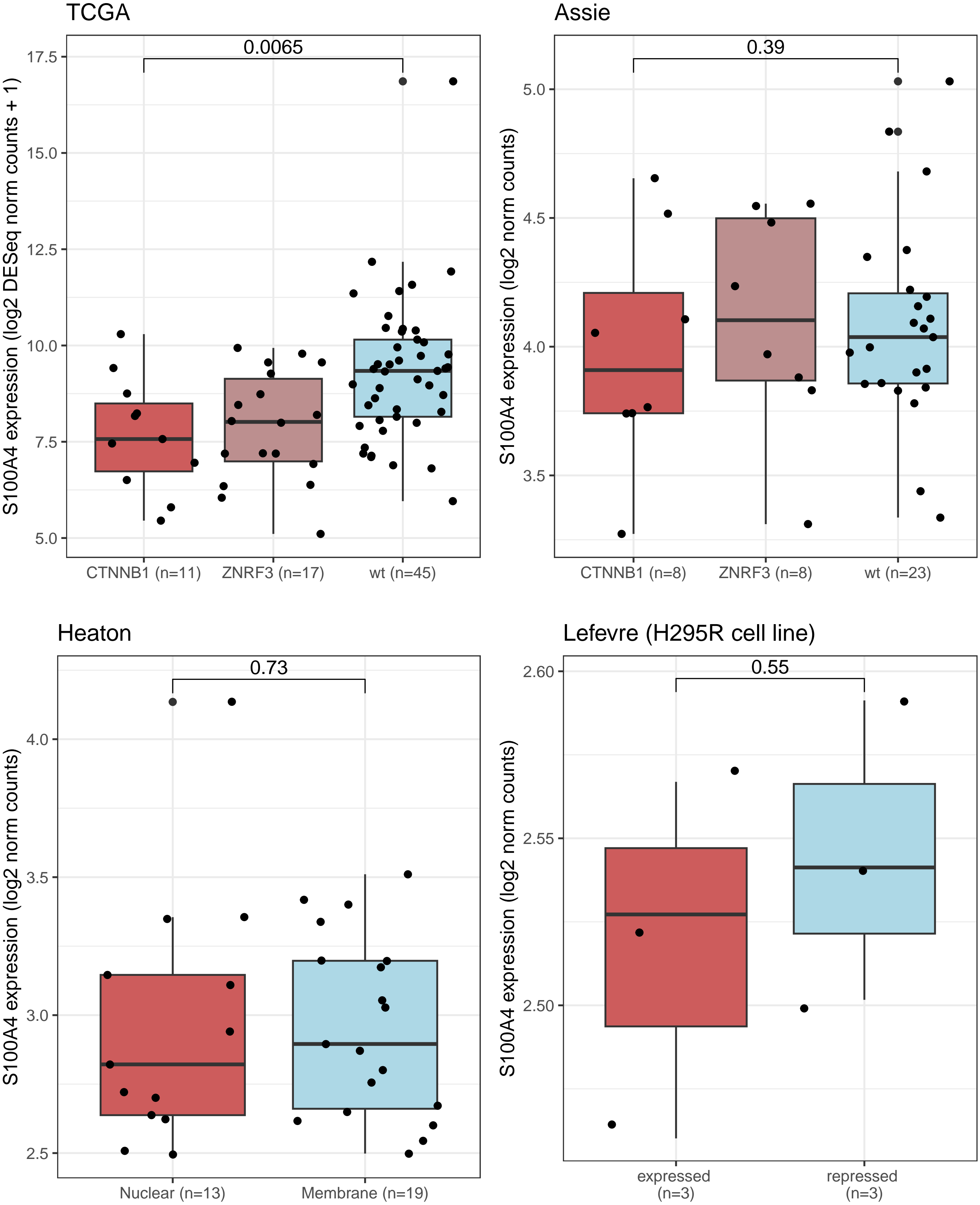


TCGA
S100A4 expression (log2 DESeq norm counts + 1)
17.5
15.0
12.5
10.0
7.5
5.0
0.0065
CTNNB1 (n=11)
ZNRF3 (n=17)
wt (n=45)
Assie
S100A4 expression (log2 norm counts)
5.0
4.5
4.0
3.5
0.39
CTNNB1 (n=8)
ZNRF3 (n=8)
wt (n=23)
Heaton
S100A4 expression (log2 norm counts)
4.0
3.5
3.0
2.5
0.73
Nuclear (n=13)
Membrane (n=19)
Lefevre (H295R cell line)
S100A4 expression (log2 norm counts)
2.60
2.55
2.50
0.55
expressed (n=3)
repressed (n=3)

### SGK1

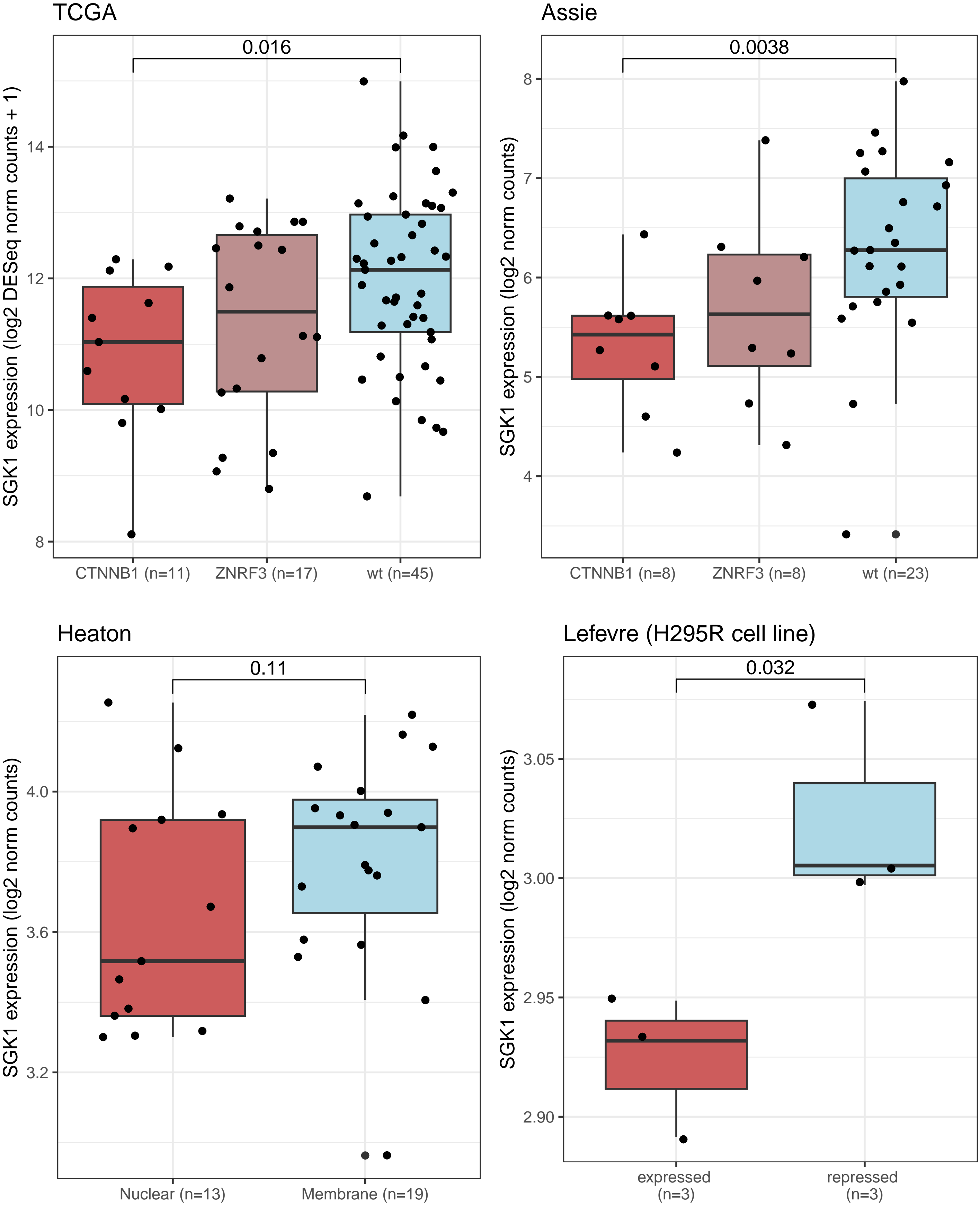

TCGA
0.016
SGK1 expression (log2 DESeq norm counts + 1)
14
12
10
8
CTNNB1 (n=11)
ZNRF3 (n=17)
wt (n=45)
Assie
0.0038
SGK1 expression (log2 norm counts)
8
7
6
5
4
CTNNB1 (n=8)
ZNRF3 (n=8)
wt (n=23)
Heaton
0.11
SGK1 expression (log2 norm counts)
4.0
3.6
3.2
Nuclear (n=13)
Membrane (n=19)
Lefevre (H295R cell line)
0.032
SGK1 expression (log2 norm counts)
3.05
3.00
2.95
2.90
expressed (n=3)
repressed (n=3)

### SMC3

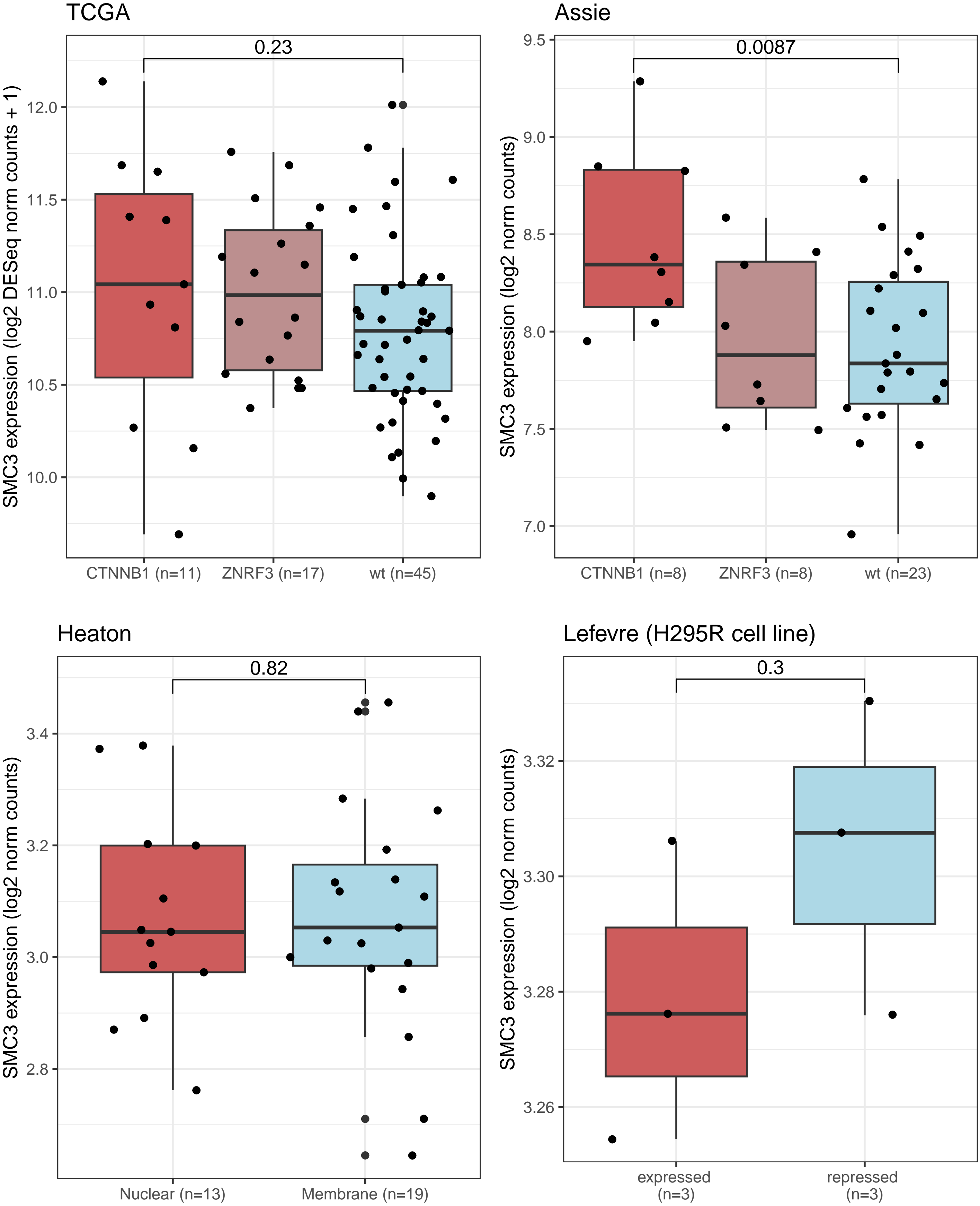

TCGA
SMC3 expression (log2 DESeq norm counts + 1)
12.0
11.5
11.0
10.5
10.0
0.23
CTNNB1 (n=11)
ZNRF3 (n=17)
wt (n=45)
Assie
SMC3 expression (log2 norm counts)
9.5
9.0
8.5
8.0
7.5
7.0
0.0087
CTNNB1 (n=8)
ZNRF3 (n=8)
wt (n=23)
Heaton
SMC3 expression (log2 norm counts)
3.4
3.2
3.0
2.8
0.82
Nuclear (n=13)
Membrane (n=19)
Lefevre (H295R cell line)
SMC3 expression (log2 norm counts)
3.32
3.30
3.28
3.26
0.3
expressed (n=3)
repressed (n=3)

# SP5

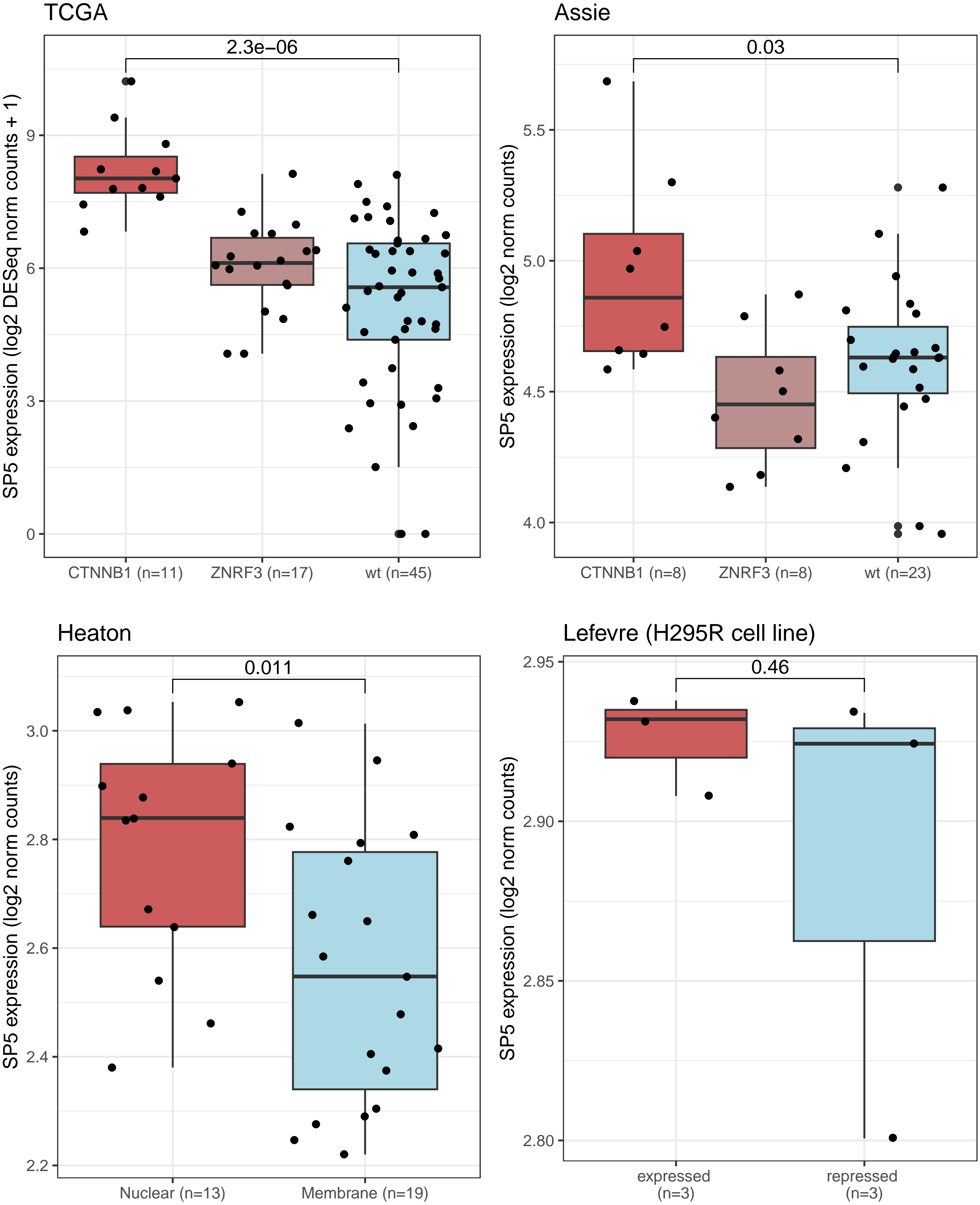

TCGA
SP5 expression (log2 DESeq norm counts + 1)
2.3e−06
9
6
3
0
CTNNB1 (n=11)
ZNRF3 (n=17)
wt (n=45)
Assie
SP5 expression (log2 norm counts)
0.03
5.5
5.0
4.5
4.0
CTNNB1 (n=8)
ZNRF3 (n=8)
wt (n=23)
Heaton
SP5 expression (log2 norm counts)
0.011
3.0
2.8
2.6
2.4
2.2
Nuclear (n=13)
Membrane (n=19)
Lefevre (H295R cell line)
SP5 expression (log2 norm counts)
0.46
2.95
2.90
2.85
2.80
expressed (n=3)
repressed (n=3)

### SUZ12

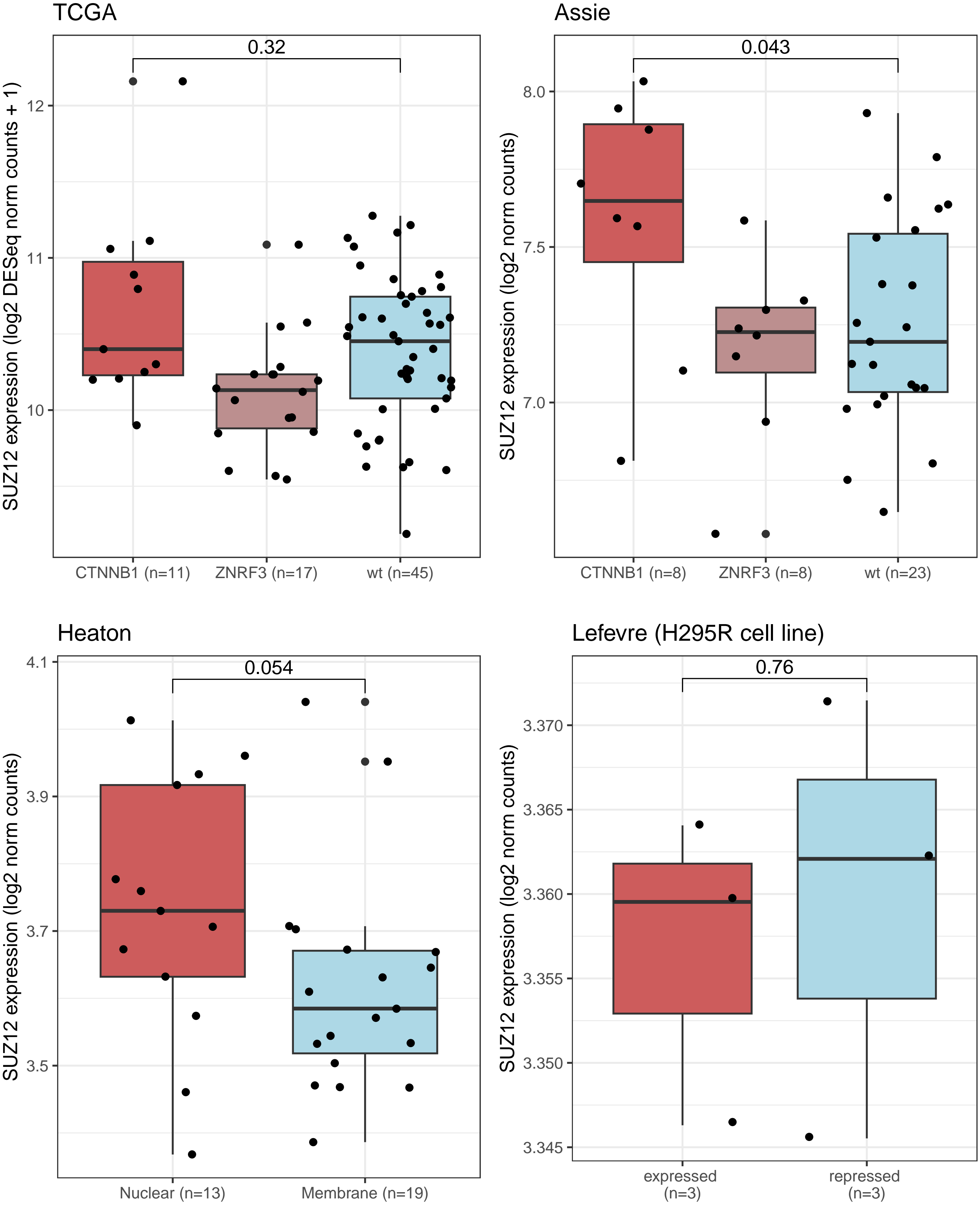

TCGA
SUZ12 expression (log2 DESeq norm counts + 1)
12
11
10
0.32
CTNNB1 (n=11)
ZNRF3 (n=17)
wt (n=45)
Assie
SUZ12 expression (log2 norm counts)
8.0
7.5
7.0
0.043
CTNNB1 (n=8)
ZNRF3 (n=8)
wt (n=23)
Heaton
SUZ12 expression (log2 norm counts)
4.1
3.9
3.7
3.5
0.054
Nuclear (n=13)
Membrane (n=19)
Lefevre (H295R cell line)
SUZ12 expression (log2 norm counts)
3.370
3.365
3.360
3.355
3.350
3.345
0.76
expressed (n=3)
repressed (n=3)

### TBX3

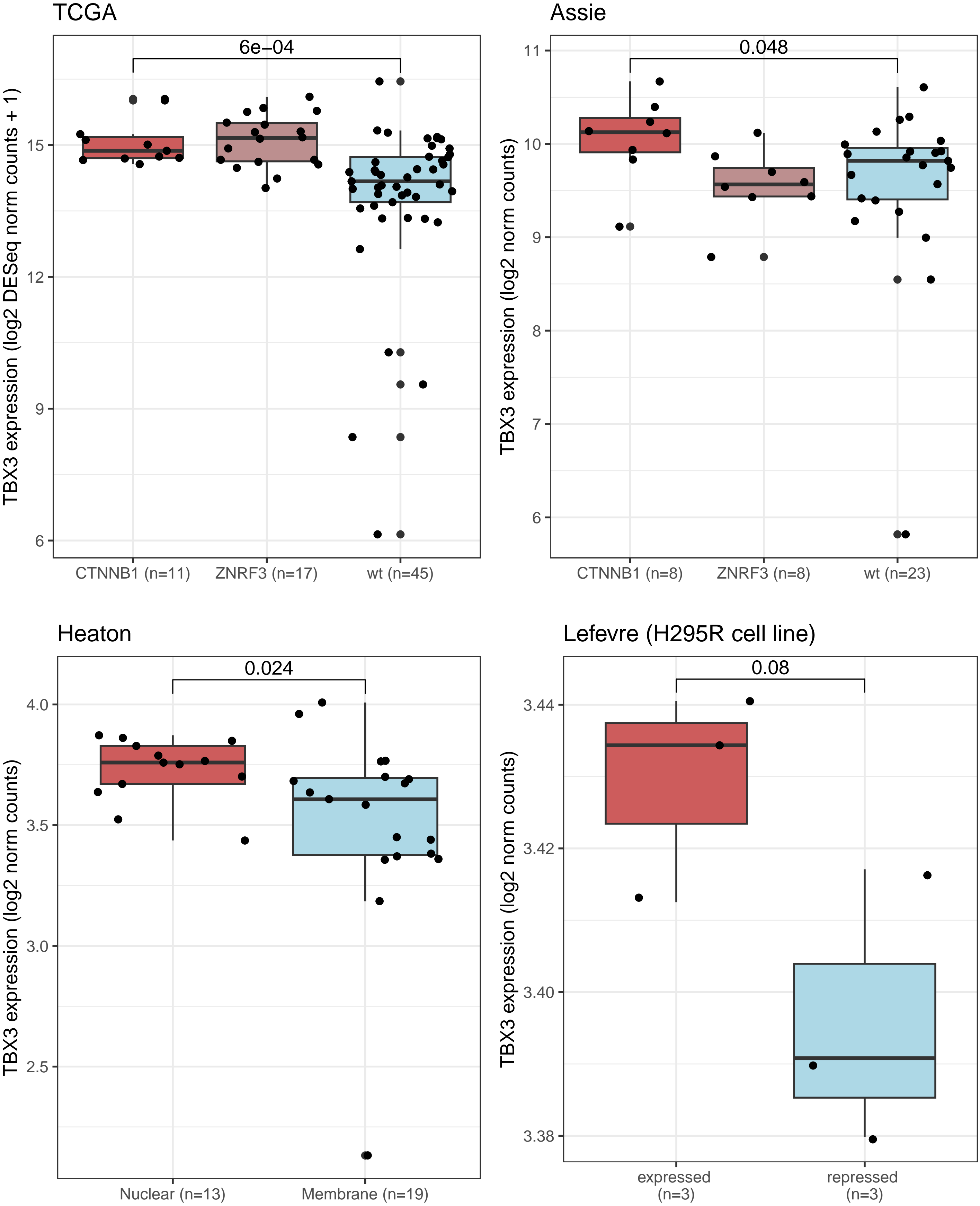

TCGA
TBX3 expression (log2 DESeq norm counts + 1)
6e−04
15
12
9
6
CTNNB1 (n=11)
ZNRF3 (n=17)
wt (n=45)
Assie
TBX3 expression (log2 norm counts)
0.048
11
10
9
8
7
6
CTNNB1 (n=8)
ZNRF3 (n=8)
wt (n=23)
Heaton
TBX3 expression (log2 norm counts)
0.024
4.0
3.5
3.0
2.5
Nuclear (n=13)
Membrane (n=19)
Lefevre (H295R cell line)
TBX3 expression (log2 norm counts)
0.08
3.44
3.42
3.40
3.38
expressed (n=3)
repressed (n=3)

### TBXT

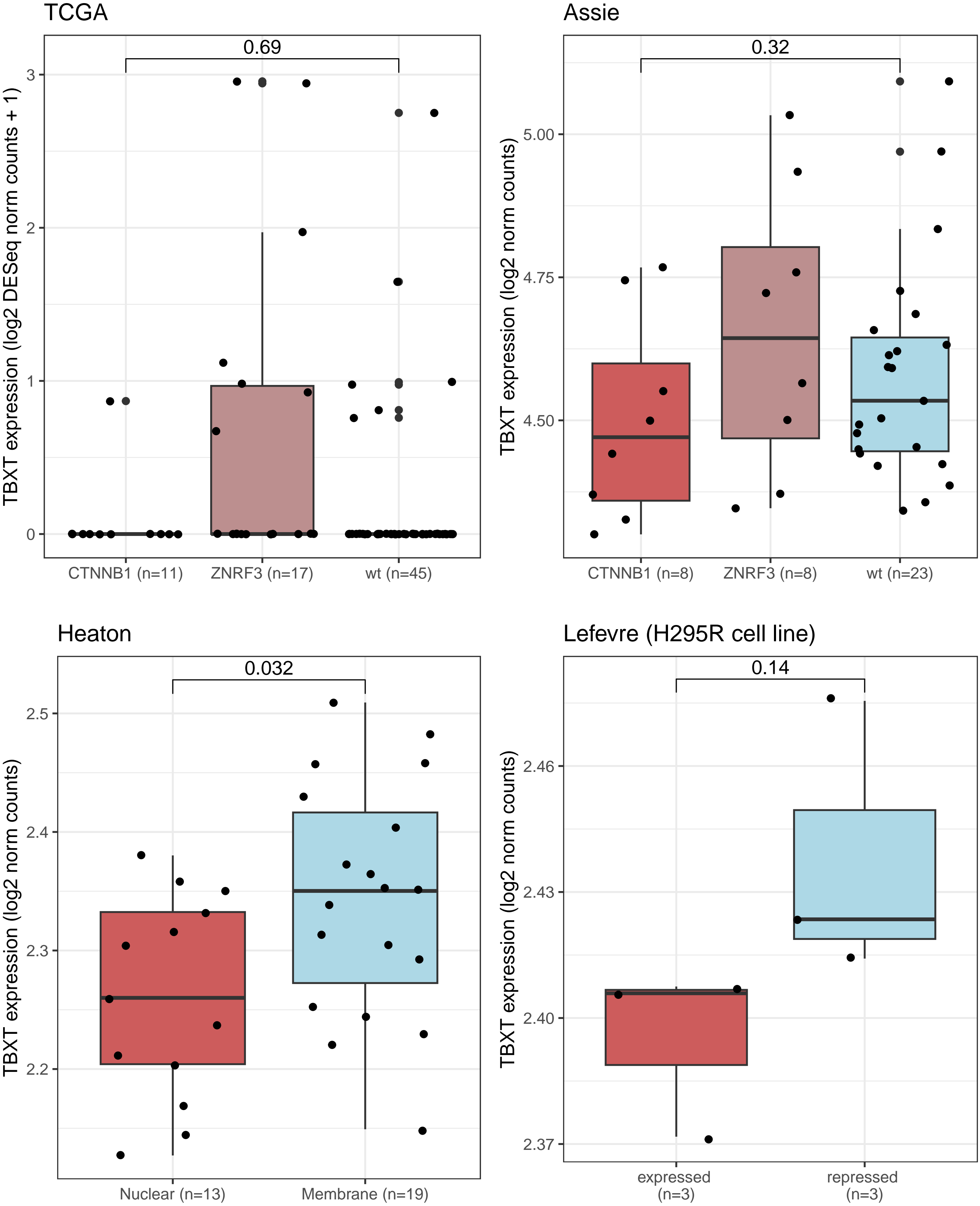


TCGA
TBXT expression (log2 DESeq norm counts + 1)
0.69
3
2
1
0
CTNNB1 (n=11)
ZNRF3 (n=17)
wt (n=45)
Assie
TBXT expression (log2 norm counts)
0.32
5.00
4.75
4.50
CTNNB1 (n=8)
ZNRF3 (n=8)
wt (n=23)
Heaton
TBXT expression (log2 norm counts)
0.032
2.5
2.4
2.3
2.2
Nuclear (n=13)
Membrane (n=19)
Lefevre (H295R cell line)
TBXT expression (log2 norm counts)
0.14
2.46
2.43
2.40
2.37
expressed (n=3)
repressed (n=3)

### TCF4

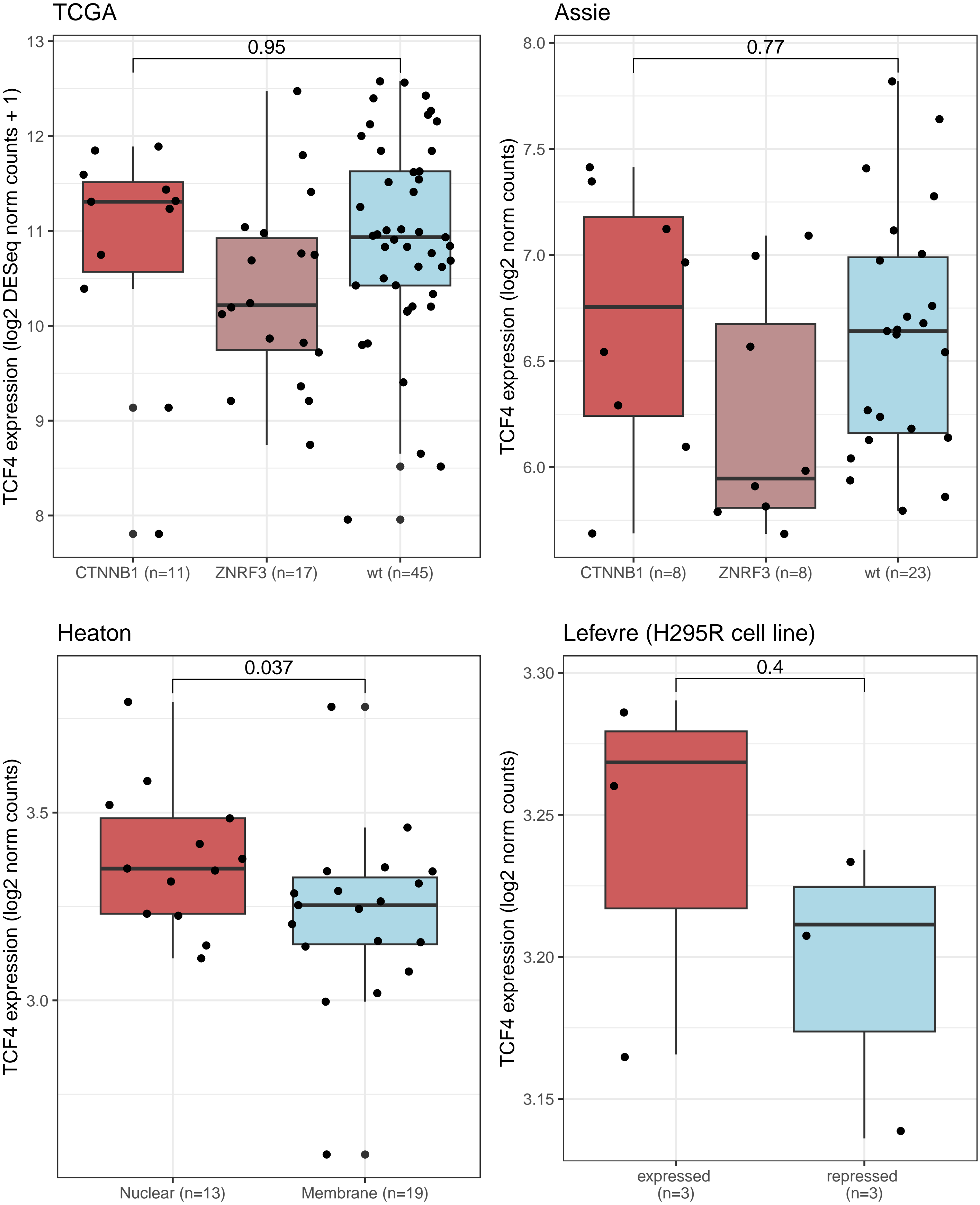


TCGA
TCF4 expression (log2 DESeq norm counts + 1)
13
12
11
10
9
8
0.95
CTNNB1 (n=11)
ZNRF3 (n=17)
wt (n=45)
Assie
TCF4 expression (log2 norm counts)
8.0
7.5
7.0
6.5
6.0
0.77
CTNNB1 (n=8)
ZNRF3 (n=8)
wt (n=23)
Heaton
TCF4 expression (log2 norm counts)
3.5
3.0
0.037
Nuclear (n=13)
Membrane (n=19)
Lefevre (H295R cell line)
TCF4 expression (log2 norm counts)
3.30
3.25
3.20
3.15
0.4
expressed (n=3)
repressed (n=3)

### TERT

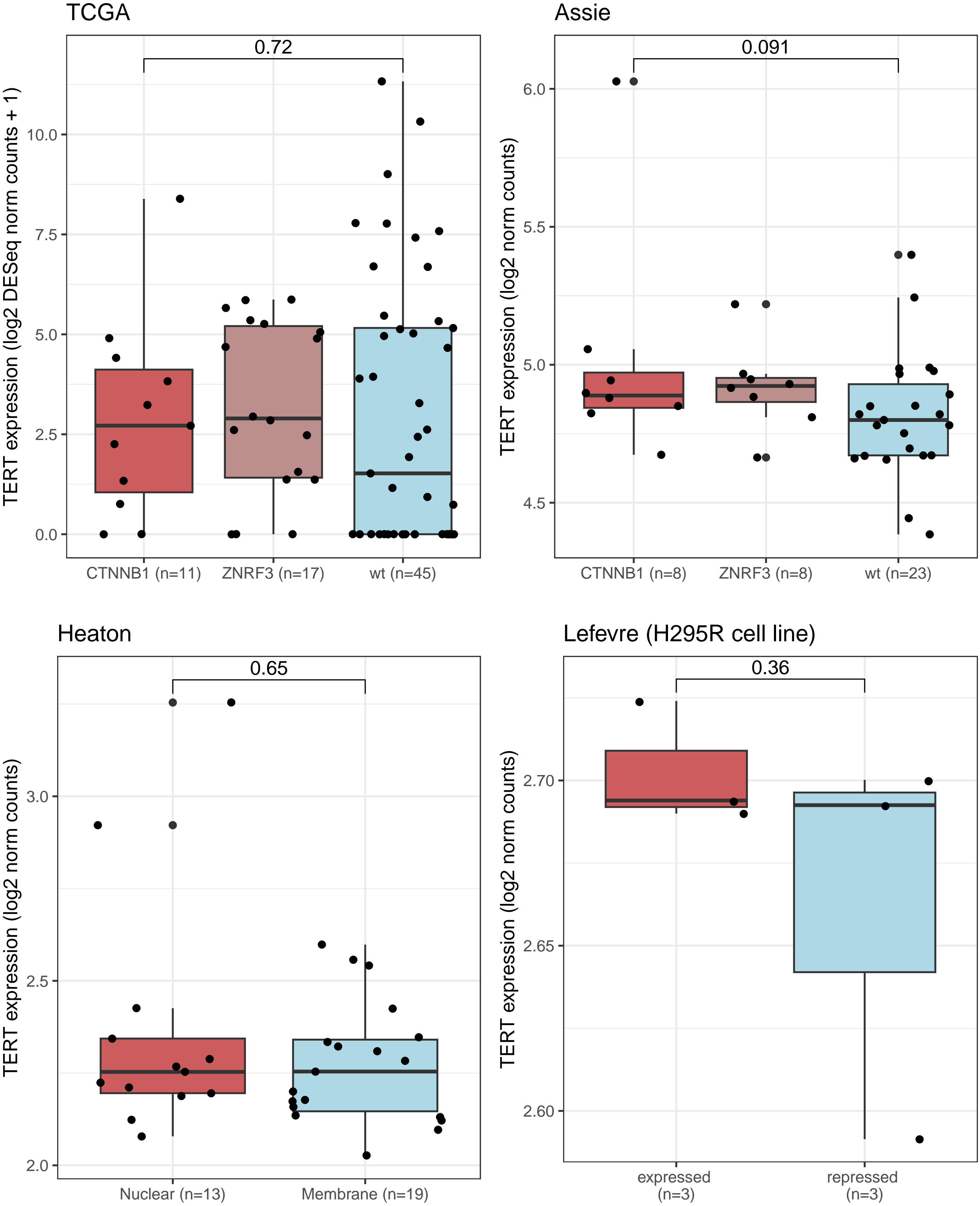


TCGA
0.72
TERT expression (log2 DESeq norm counts + 1)
10.0
7.5
5.0
2.5
0.0
CTNNB1 (n=11)
ZNRF3 (n=17)
wt (n=45)
Assie
0.091
TERT expression (log2 norm counts)
6.0
5.5
5.0
4.5
CTNNB1 (n=8)
ZNRF3 (n=8)
wt (n=23)
Heaton
0.65
TERT expression (log2 norm counts)
3.0
2.5
2.0
Nuclear (n=13)
Membrane (n=19)
Lefevre (H295R cell line)
0.36
TERT expression (log2 norm counts)
2.70
2.65
2.60
expressed (n=3)
repressed (n=3)

### TNC

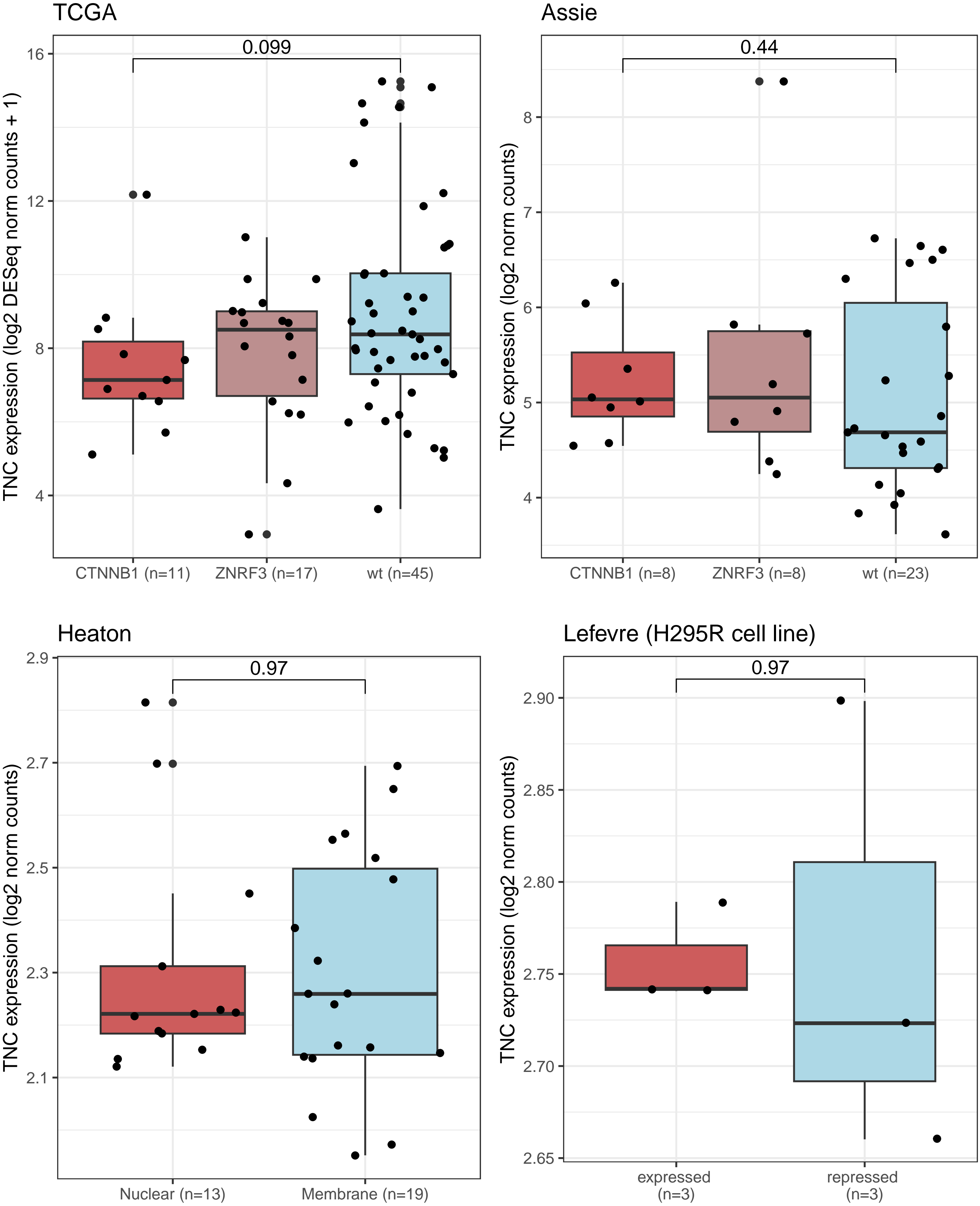

TCGA
TNC expression (log2 DESeq norm counts + 1)
16
12
8
4
0.099
CTNNB1 (n=11)
ZNRF3 (n=17)
wt (n=45)
Assie
TNC expression (log2 norm counts)
8
7
6
5
4
0.44
CTNNB1 (n=8)
ZNRF3 (n=8)
wt (n=23)
Heaton
TNC expression (log2 norm counts)
2.9
2.7
2.5
2.3
2.1
0.97
Nuclear (n=13)
Membrane (n=19)
Lefevre (H295R cell line)
TNC expression (log2 norm counts)
2.90
2.85
2.80
2.75
2.70
2.65
0.97
expressed (n=3)
repressed (n=3)

### TNFRSF19

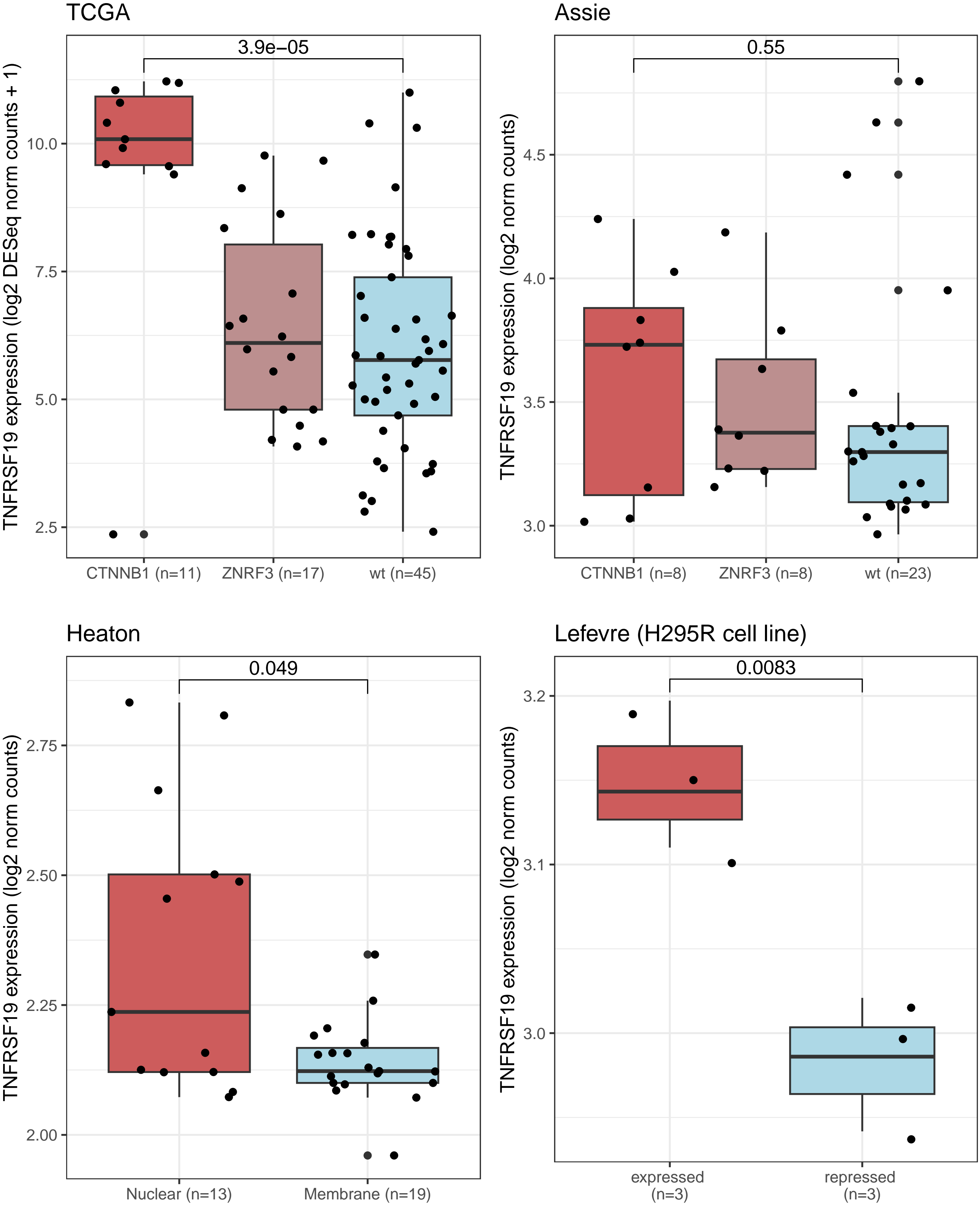

TCGA
TNFRSF19 expression (log2 DESeq norm counts + 1)
10.0
7.5
5.0
2.5
3.9e−05
CTNNB1 (n=11)
ZNRF3 (n=17)
wt (n=45)
Assie
TNFRSF19 expression (log2 norm counts)
4.5
4.0
3.5
3.0
0.55
CTNNB1 (n=8)
ZNRF3 (n=8)
wt (n=23)
Heaton
TNFRSF19 expression (log2 norm counts)
2.75
2.50
2.25
2.00
0.049
Nuclear (n=13)
Membrane (n=19)
Lefevre (H295R cell line)
TNFRSF19 expression (log2 norm counts)
3.2
3.1
3.0
0.0083
expressed (n=3)
repressed (n=3)

### VCAN

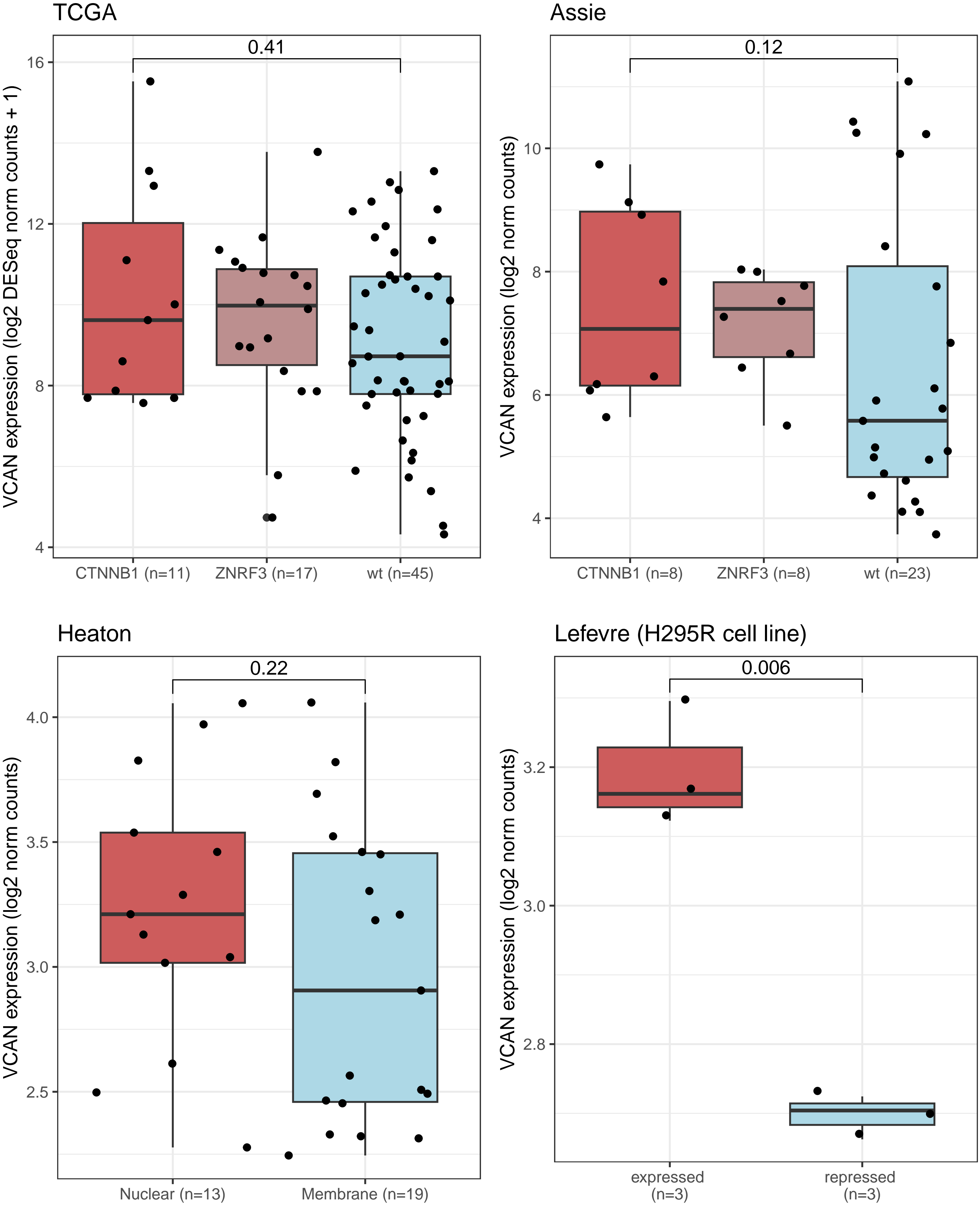


TCGA
VCAN expression (log2 DESeq norm counts + 1)
0.41
16
12
8
4
CTNNB1 (n=11)
ZNRF3 (n=17)
wt (n=45)
Assie
VCAN expression (log2 norm counts)
0.12
10
8
6
4
CTNNB1 (n=8)
ZNRF3 (n=8)
wt (n=23)
Heaton
VCAN expression (log2 norm counts)
0.22
4.0
3.5
3.0
2.5
Nuclear (n=13)
Membrane (n=19)
Lefevre (H295R cell line)
VCAN expression (log2 norm counts)
0.006
3.2
3.0
2.8
expressed (n=3)
repressed (n=3)

### VEGFA

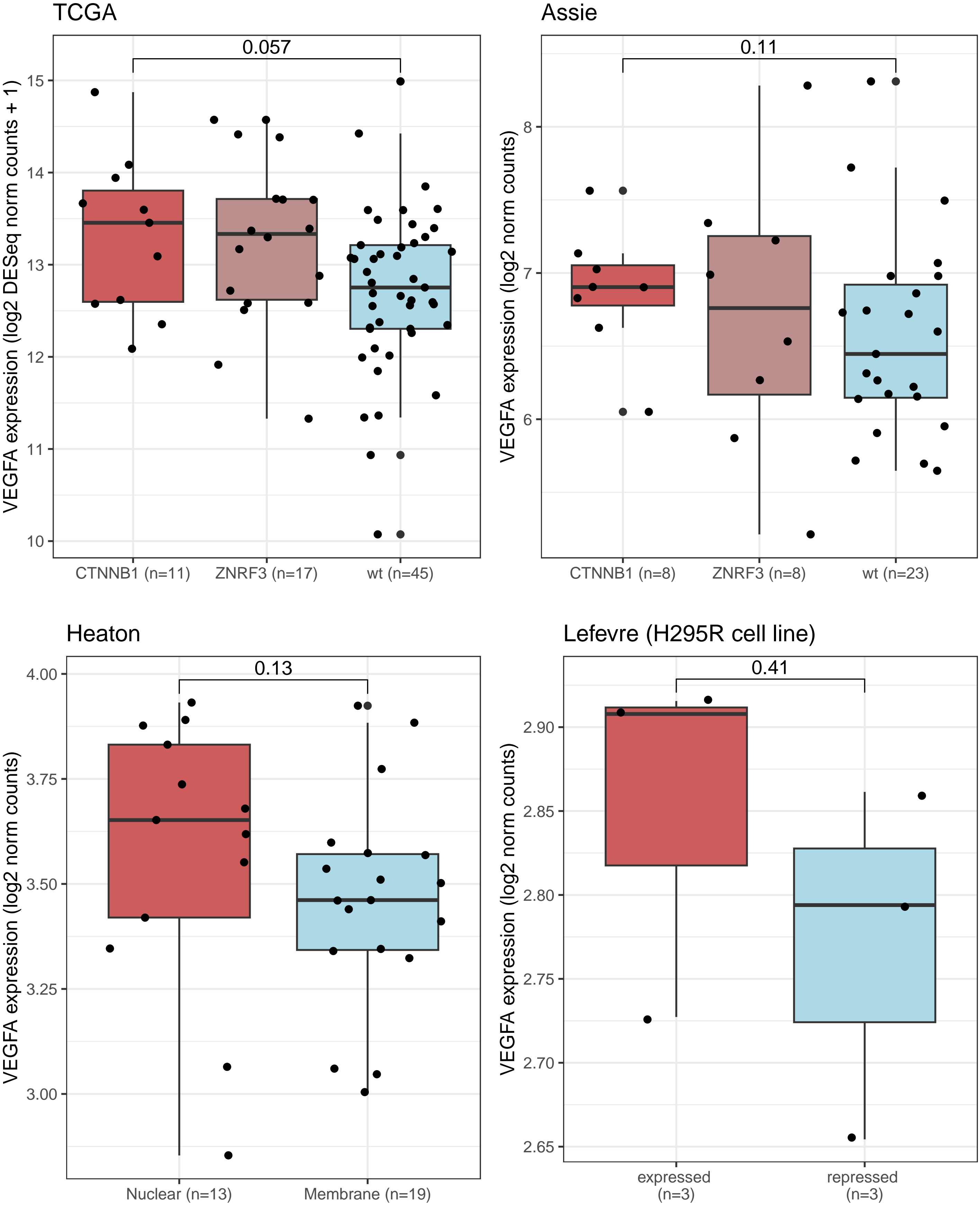

TCGA
VEGFA expression (log2 DESeq norm counts + 1)
15
14
13
12
11
10
0.057
CTNNB1 (n=11)
ZNRF3 (n=17)
wt (n=45)
Assie
VEGFA expression (log2 norm counts)
8
7
6
0.11
CTNNB1 (n=8)
ZNRF3 (n=8)
wt (n=23)
Heaton
VEGFA expression (log2 norm counts)
4.00
3.75
3.50
3.25
3.00
0.13
Nuclear (n=13)
Membrane (n=19)
Lefevre (H295R cell line)
VEGFA expression (log2 norm counts)
2.90
2.85
2.80
2.75
2.70
2.65
0.41
expressed (n=3)
repressed (n=3)

# YY1AP1

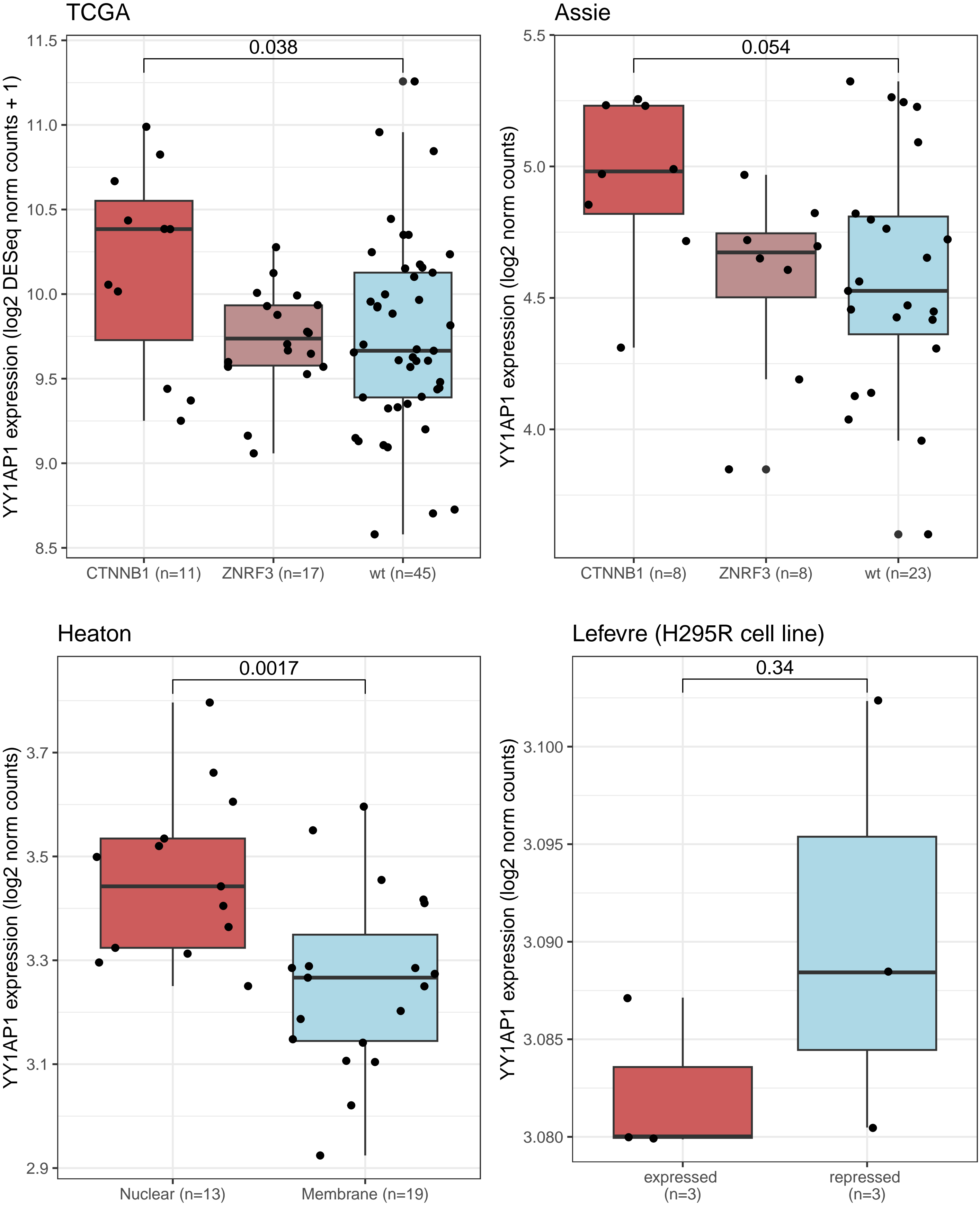

TCGA
YY1AP1 expression (log2 DESeq norm counts + 1)
11.5
11.0
10.5
10.0
9.5
9.0
8.5
0.038
CTNNB1 (n=11)
ZNRF3 (n=17)
wt (n=45)
Assie
YY1AP1 expression (log2 norm counts)
5.5
5.0
4.5
4.0
0.054
CTNNB1 (n=8)
ZNRF3 (n=8)
wt (n=23)
Heaton
YY1AP1 expression (log2 norm counts)
3.7
3.5
3.3
3.1
2.9
0.0017
Nuclear (n=13)
Membrane (n=19)
Lefevre (H295R cell line)
YY1AP1 expression (log2 norm counts)
3.100
3.095
3.090
3.085
3.080
0.34
expressed (n=3)
repressed (n=3)

**Supplementary Figure 2. Differential expression analysis based on LEF1 or signature levels shows a significant upregulation of well-known β-catenin targets and a significant enrichment in the Wnt/β-catenin pathway in high LEF1 or signature expressing tumors. A.** Volcano plots representing the fold change (x-axis) and the statistical significance (y-axis) of differential gene expression between tumors with high or low LEF1 expression, using the median as a cutoff. **B.** GSEA plot representing the significant enrichment in the Hallmark “Wnt/Beta-Catenin signaling” gene set in three tumor datasets. Enrichments were calculated by GSEA on a ranked list of genes ordered by the fold change of expression between tumors with high versus low LEF1 expression. **C.** Volcano plots representing the fold change (x-axis) and the statistical significance (y-axis) of differential gene expression between tumors with high or low signature expression, using the median as cutoff. **D.** GSEA plot representing the significant enrichment in the Hallmark “Wnt/Beta-Catenin signaling” in three tumor datasets. Enrichments were calculated by GSEA on a ranked list of genes ordered by the fold change of expression between tumors with CTNNB1 mutation (or with β-Catenin nuclear accumulation) and tumors with wild-type CTNNB1 (or with β-Catenin membrane localization).

**A.**

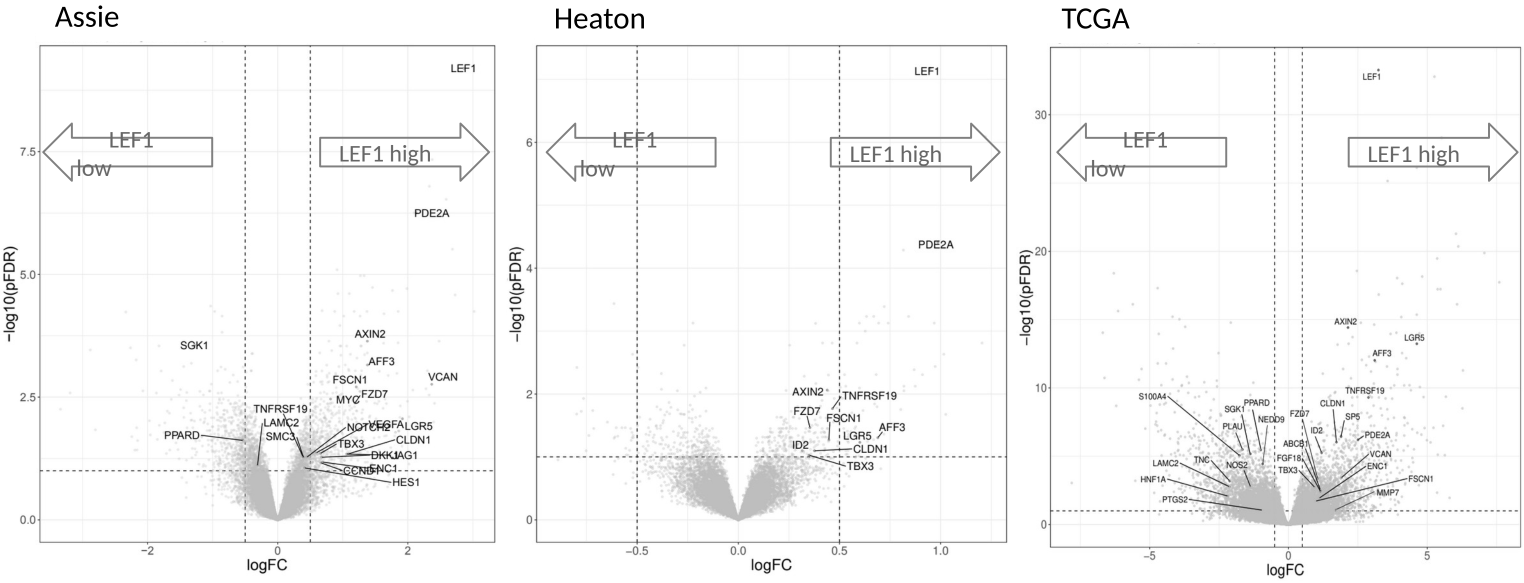



**B.**

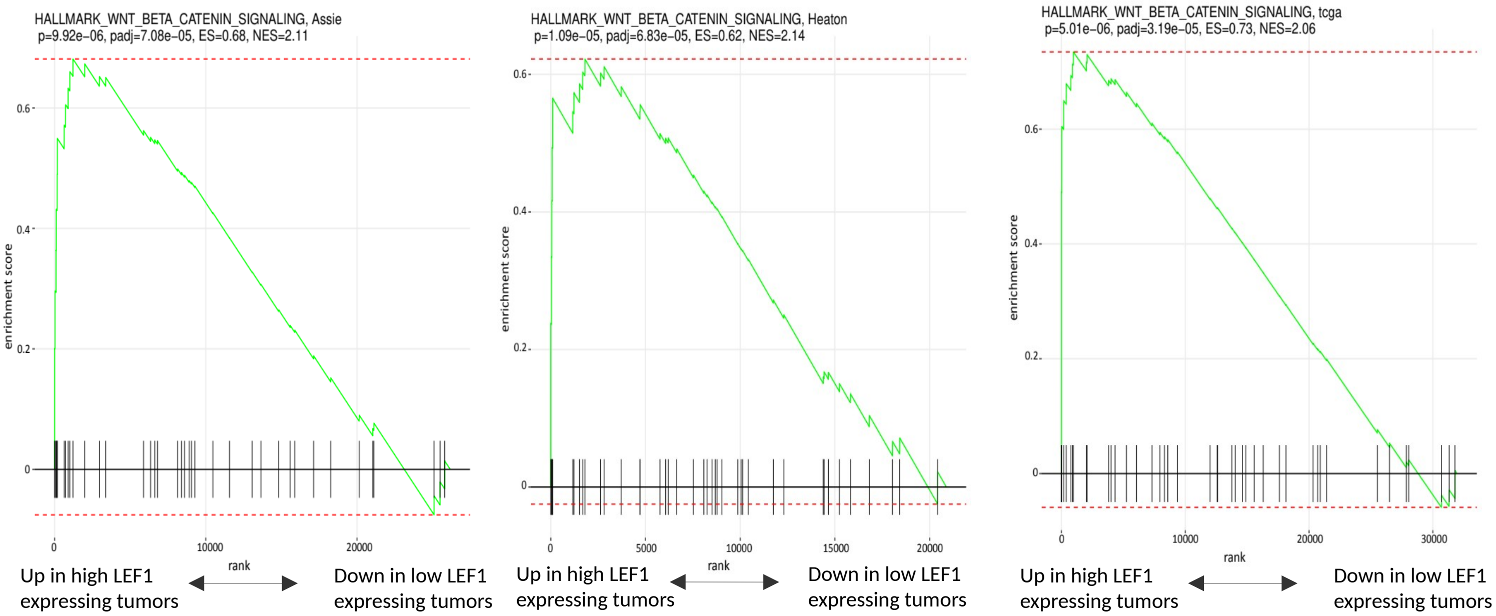

**C.**

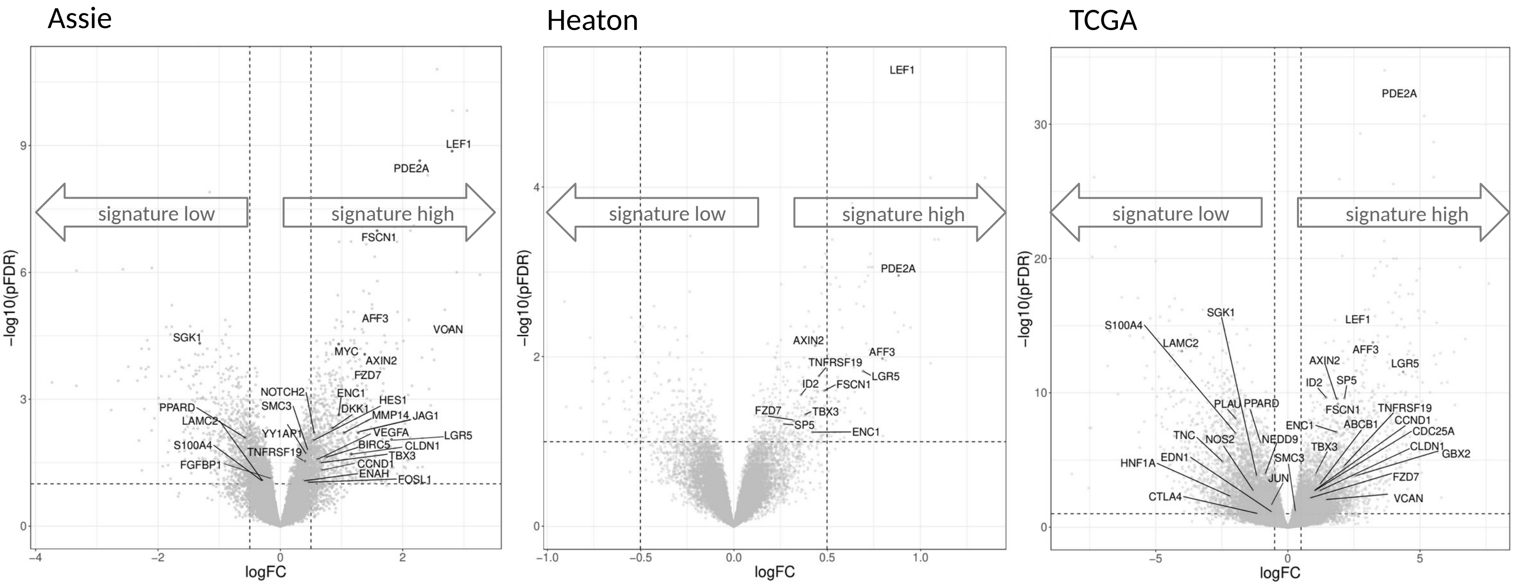


Assie
−log10(pFDR)
9
6
3
0
signature low
signature high
LEF1
PDE2A
FSCN1
AFF3
VCAN
SGK1
MYC
AXIN2
FZD7
NOTCH2
ENC1
SMC3
HES1
PPARD
DKK1
LAMC2
MMP14
JAG1
YY1AP1
VEGFA
LGR5
S100A4
BIRC5
CLDN1
TNFRSF19
TBX3
FGFBP1
CCND1
ENAH
FOSL1
−4
−2
0
2
logFC
Heaton
−log10(pFDR)
4
2
0
signature low
signature high
LEF1
PDE2A
AXIN2
AFF3
TNFRSF19
LGR5
ID2
FSCN1
FZD7
TBX3
SP5
ENC1
−1.0
−0.5
0.0
0.5
1.0
logFC
TCGA
−log10(pFDR)
30
20
10
0
signature low
signature high
PDE2A
SGK1
S100A4
LEF1
LAMC2
AFF3
AXIN2
LGR5
ID2
SP5
PLAU
PPARD
FSCN1
TNFRSF19
ENC1
ABCB1
CCND1
CDC25A
TNC
NOS2
NEDD9
TBX3
CLDN1
GBX2
HNF1A
EDN1
SMC3
JUN
FZD7
CTLA4
VCAN
−5
0
5
logFC


**D.**

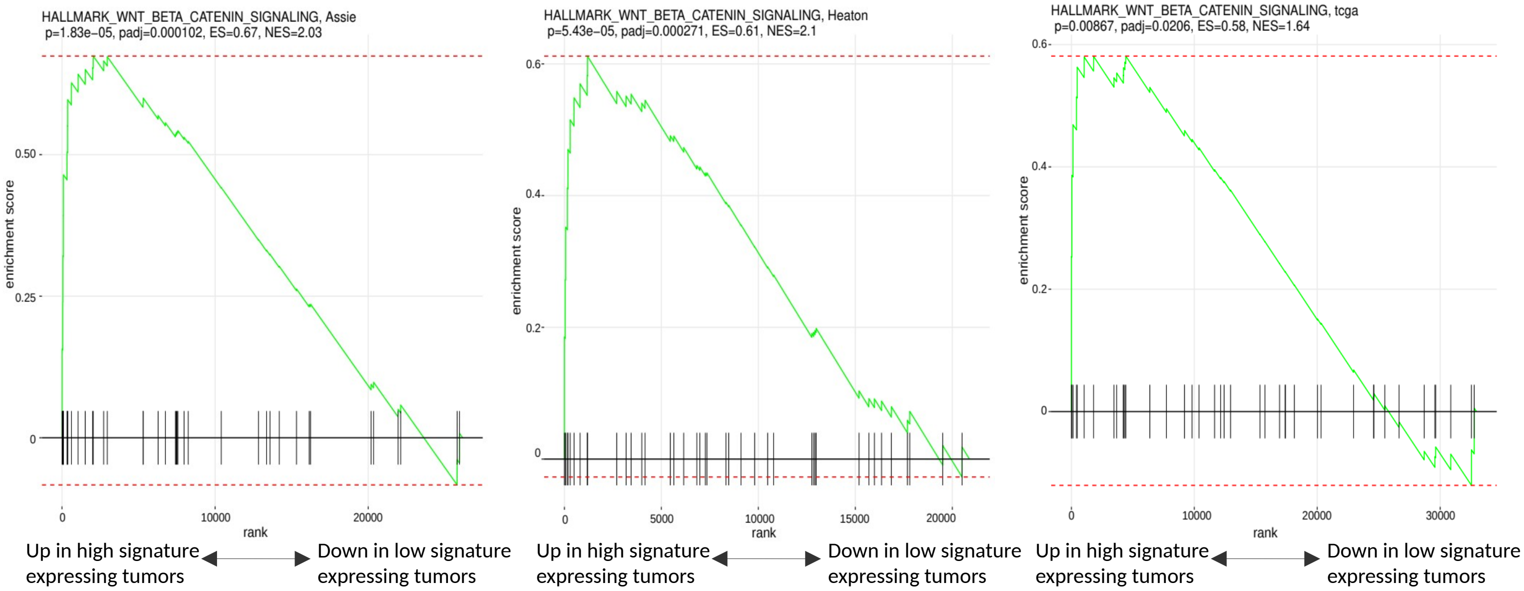


HALLMARK_WNT_BETA_CATENIN_SIGNALING, Assie
p=1.83e−05, padj=0.000102, ES=0.67, NES=2.03
enrichment score
0.50
0.25
0
0
10000
20000
rank
Up in high signature expressing tumors
Down in low signature expressing tumors
HALLMARK_WNT_BETA_CATENIN_SIGNALING, Heaton
p=5.43e−05, padj=0.000271, ES=0.61, NES=2.1
enrichment score
0.6
0.4
0.2
0
0
5000
10000
15000
20000
rank
Up in high signature expressing tumors
Down in low signature expressing tumors
HALLMARK_WNT_BETA_CATENIN_SIGNALING, tcga
p=0.00867, padj=0.0206, ES=0.58, NES=1.64
enrichment score
0.6
0.4
0.2
0
0
10000
20000
30000
rank
Up in high signature expressing tumors
Down in low signature expressing tumors

**Supplementary Figure 3. Classification performance for Wnt/β-catenin pathway activation using individual genes, gene sets or the signature. A–C.** Density plots representing the distribution of expression levels for each gene (or set of genes) across CTNNB1-mutated tumors (or tumors with β-catenin nuclear accumulation) and tumors with wild-type CTNNB1 (or with β-catenin membrane localization), from Assié (A), Heaton (B), and TCGA (C) datasets. The classification performance, reported as ROC AUC, was calculated using the *cutpointr* R package. **D.** Summary of ROC AUC values representing the accuracy of tumor classification by Wnt/β-catenin pathway activation status for each tested gene or various sets of genes including the signature.

#### A. Assie

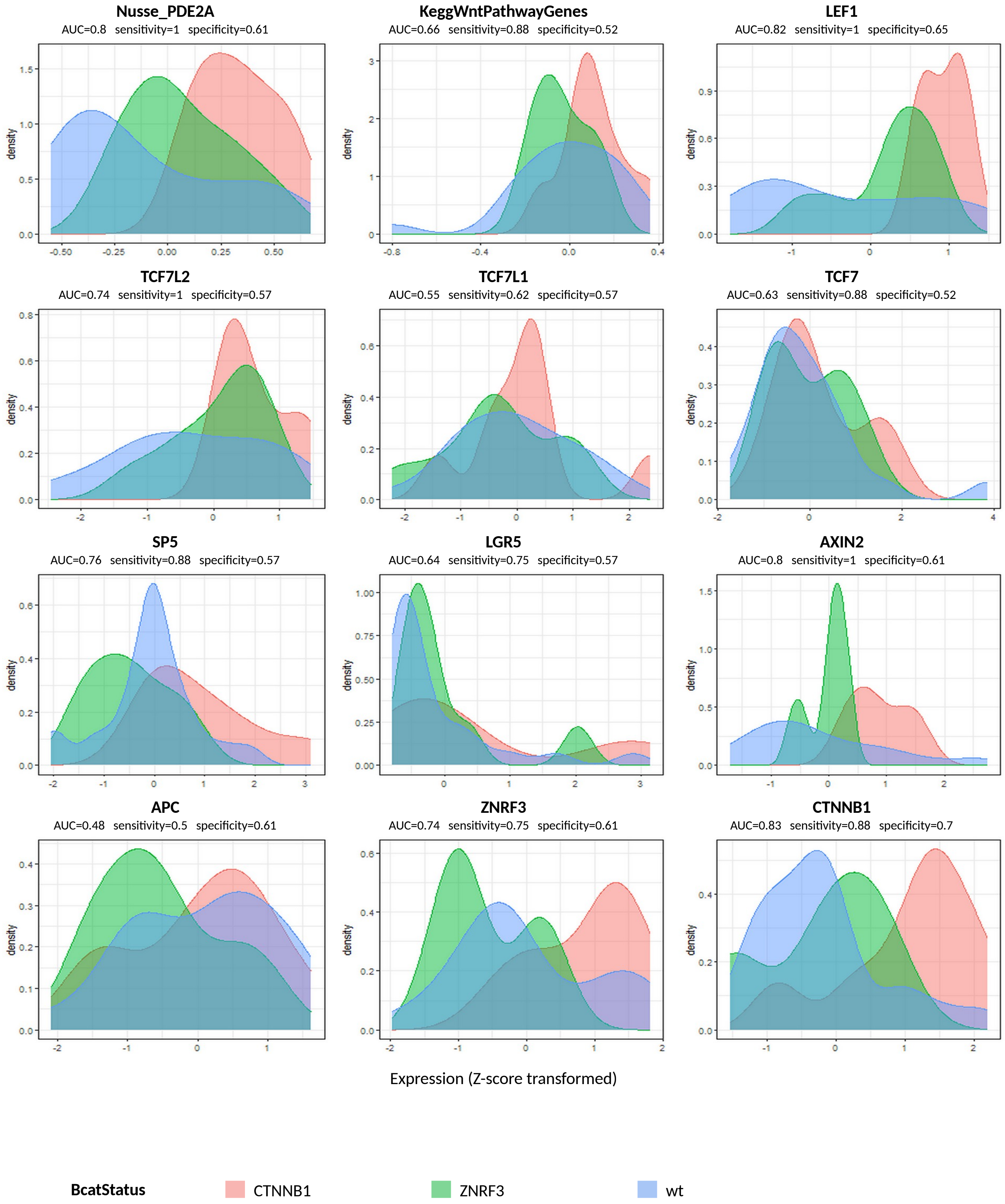

### B. Heaton

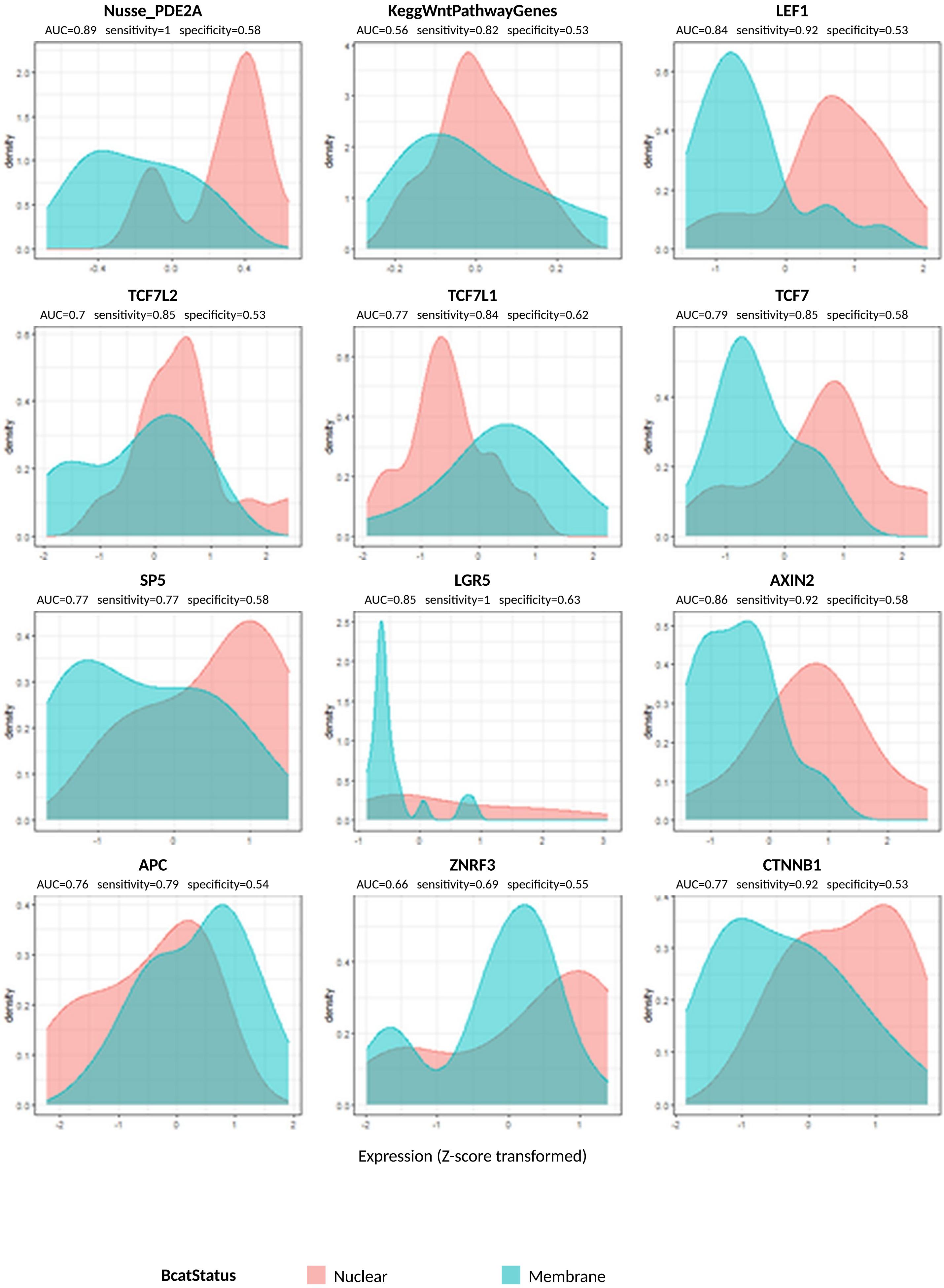

Nusse_PDE2A
AUC=0.89 sensitivity=1 specificity=0.58
density
2.0 1.5 1.0 0.5 0.0
-0.4 0.0 0.4
KeggWntPathwayGenes
AUC=0.56 sensitivity=0.82 specificity=0.53
density
4 3 2 1 0
-0.2 0.0 0.2
LEF1
AUC=0.84 sensitivity=0.92 specificity=0.53
density
0.6 0.4 0.2 0.0
-1 0 1 2
TCF7L2
AUC=0.7 sensitivity=0.85 specificity=0.53
density
0.6 0.4 0.2 0.0
-2 -1 0 1 2
TCF7L1
AUC=0.77 sensitivity=0.84 specificity=0.62
density
0.6 0.4 0.2 0.0
-2 -1 0 1 2
TCF7
AUC=0.79 sensitivity=0.85 specificity=0.58
density
0.4 0.2 0.0
-1 0 1 2
SP5
AUC=0.77 sensitivity=0.77 specificity=0.58
density
0.4 0.3 0.2 0.1 0.0
-1 0 1
LGR5
AUC=0.85 sensitivity=1 specificity=0.63
density
2.5 2.0 1.5 1.0 0.5 0.0
-1 0 1 2 3
AXIN2
AUC=0.86 sensitivity=0.92 specificity=0.58
density
0.5 0.4 0.3 0.2 0.1 0.0
-1 0 1 2
APC
AUC=0.76 sensitivity=0.79 specificity=0.54
density
0.4 0.3 0.2 0.1 0.0
-2 -1 0 1 2
ZNRF3
AUC=0.66 sensitivity=0.69 specificity=0.55
density
0.4 0.2 0.0
-2 -1 0 1
CTNNB1
AUC=0.77 sensitivity=0.92 specificity=0.53
density
0.3 0.2 0.1 0.0
-2 -1 0 1
Expression (Z-score transformed)
BcatStatus
Nuclear
Membrane

### C. TCGA

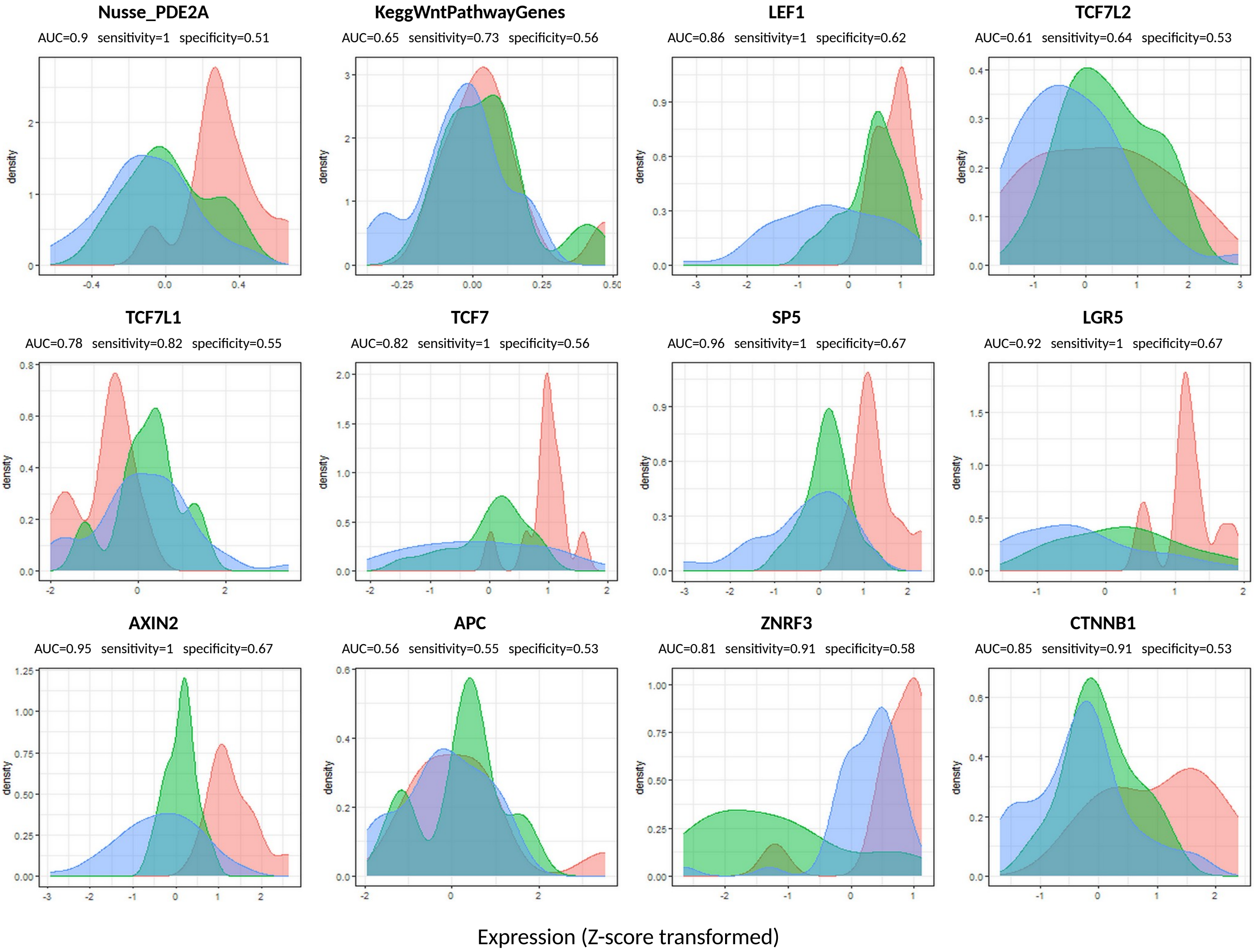


### D. AUC

| | | Assie | Heaton | tcga |
| --- | --- | --- | --- | --- |
| | signature | 0.826 | 0.887 | 0.99 |
| | 61 known β-Catenin targets | 0.804 | 0.895 | 0.903 |
| | KeggWntPathwayGenes | 0.658 | 0.559 | 0.648 |
| TCF/LEF complex transcription factors | LEF1 | 0.821 | 0.838 | 0.861 |
| | TCF7L2 | 0.745 | 0.7 | 0.612 |
| | TCF7L1 | 0.549 | 0.769 | 0.782 |
| | TCF7 | 0.63 | 0.785 | 0.816 |
| β-Catenin targets | SP5 | 0.761 | 0.765 | 0.964 |
| | LGR5 | 0.641 | 0.854 | 0.923 |
| | AXIN2 | 0.804 | 0.862 | 0.954 |
| Actors of the Wnt/ β-Catenin pathway | APC | 0.478 | 0.757 | 0.562 |
| | ZNRF3 | 0.745 | 0.664 | 0.808 |
| | CTNNB1 | 0.832 | 0.765 | 0.848 |

**AUC** 0.5 0.6 0.7 0.8 0.9

**BcatStatus** CTNNB1_mut ZNRF3_mut wt

**Supplementary Figure 4. Classification performance for Wnt/β-catenin pathway activation across multiple cancer types. A.** ROC AUC values assessing the performance of the ACC-derived signature in distinguishing CTNNB1-mutated from CTNNB1-wild-type tumors across multiple cancer types. The multicancer signature was developed using TCGA datasets and subsequently validated in external ACC, LIHC, and UCEC datasets. **B.** Heatmap showing the fold changes in the expression of β-catenin targets between CTNNB1-mutated and CTNNB1-wild-type tumors across cancer types known to exhibit aberrant Wnt/β-catenin signaling. Significant changes in expression (FDR < 0.1, as determined by differential expression analysis using the DESeq2 R package) are indicated by asterisks. The three genes most consistently and significantly upregulated across cancer types are indicated by arrows and were included in the multicancer signature. **C, D.** Distribution of multicancer signature expression in CTNNB1-mutated and CTNNB1-wild-type tumors. Classification performance, reported as ROC AUC, was calculated using the *cutpointr* R package. **C.** TCGA cancer cohorts: Adrenocortical Carcinoma (ACC), Liver Hepatocellular Carcinoma (LIHC), Uterine Corpus Endometrial Carcinoma (UCEC), Skin Cutaneous Melanoma (SKCM), Stomach Adenocarcinoma (STAD), Pancreatic Adenocarcinoma (PAAD), and Colon Adenocarcinoma (COAD). **D.** External validation datasets: hepatocellular carcinomas (ChiangLIHC), endometrial carcinomas (CPTAC3GDC_UCEC), and adrenocortical carcinomas (Heaton and Assie). **A–D.** Tumors harboring a somatic alteration in any of the other main components of the Wnt/β-catenin pathway (ZNRF3, APC, AXIN1, AXIN2, RNF43, RSPO1, RSPO2, RSPO3, RSPO4) were excluded from all analyses.

**A.**

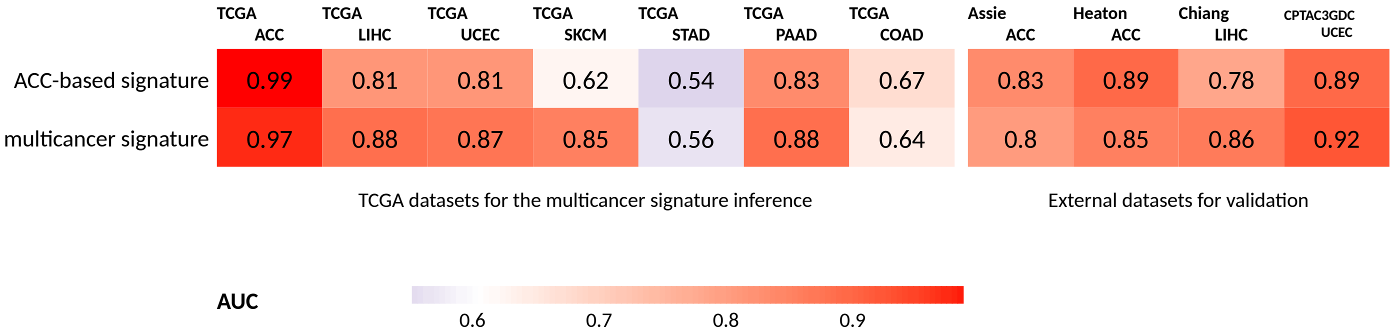

### B. β-Catenin targets

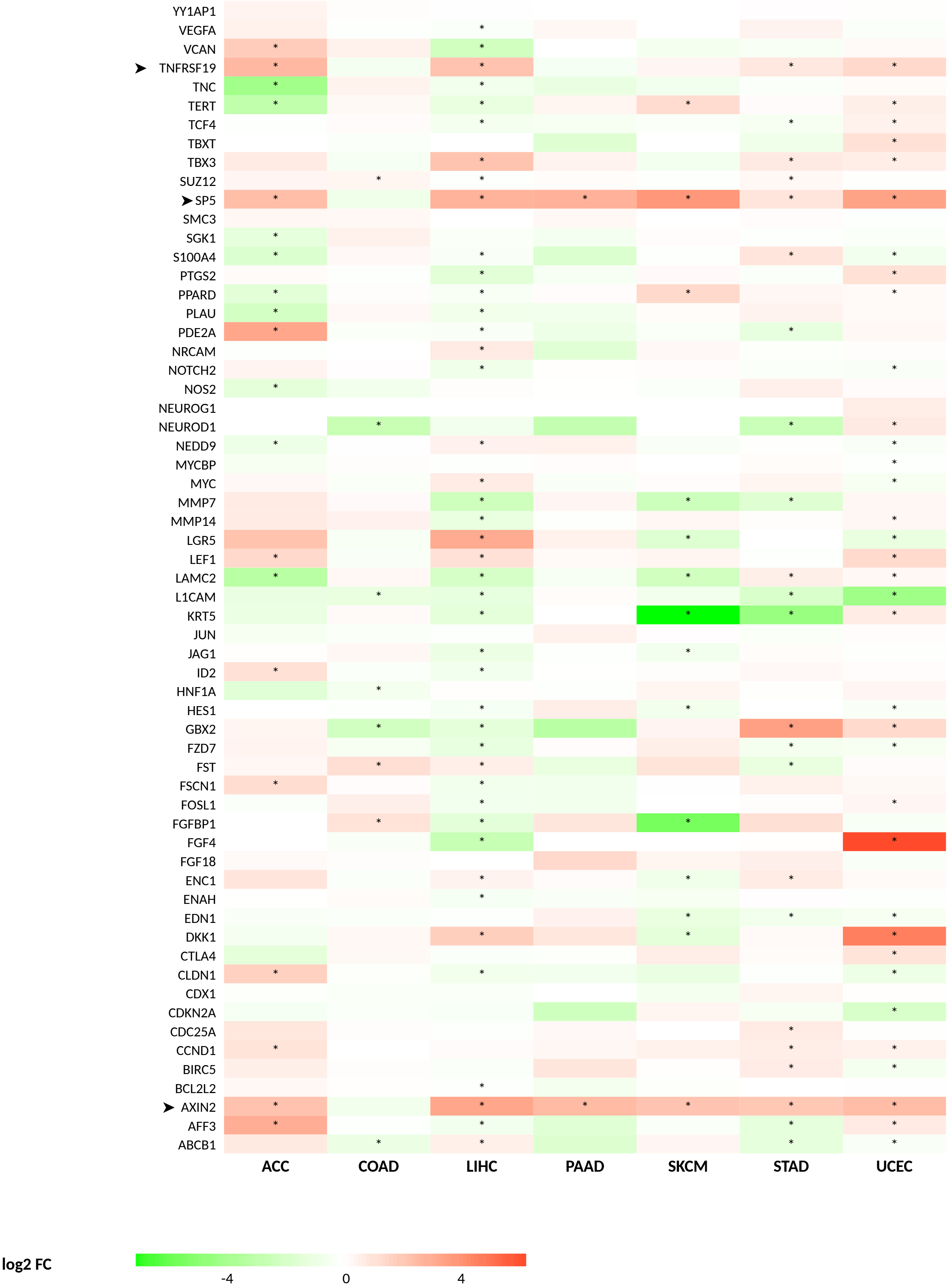


* significant (FDR<0.1) difference in expression between CTNNB1 mutant and wt samples

#### C. TCGA datasets

**TCGA_ACC, AUC=0.97**

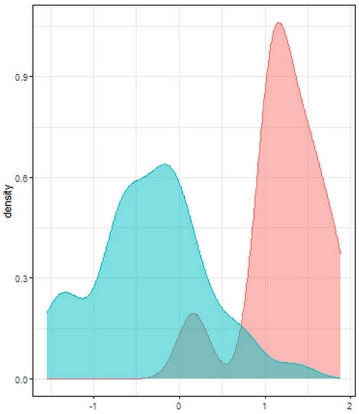


**TCGA_LIHC, AUC=0.88**

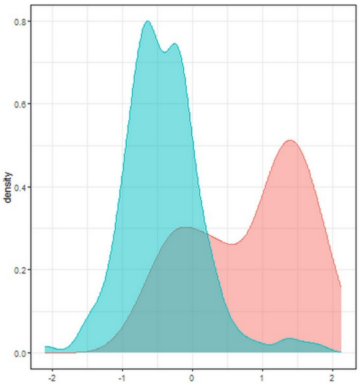


**TCGA_UCEC, AUC=0.87**

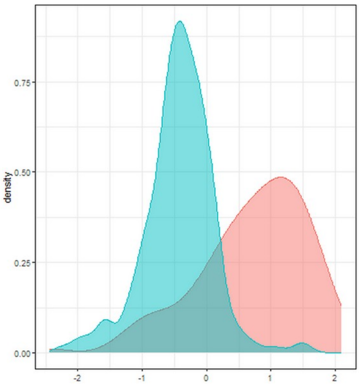


**TCGA_SKCM, AUC=0.85**

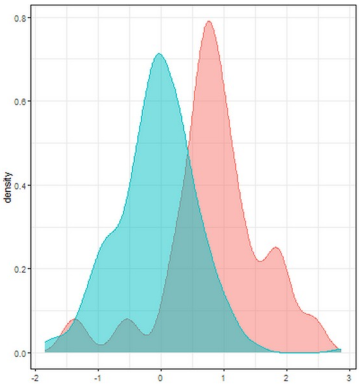


**TCGA_STAD, AUC=0.56**

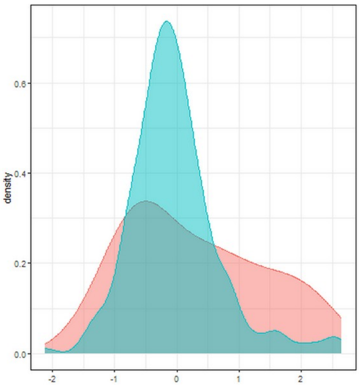


**TCGA_PAAD, AUC=0.88**

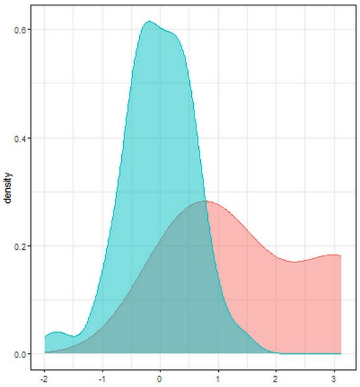


**TCGA_COAD, AUC=0.64**

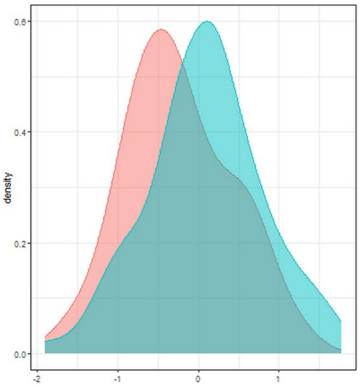


#### D. External datasets for validation

**Chiang_LIHC, AUC=0.86**

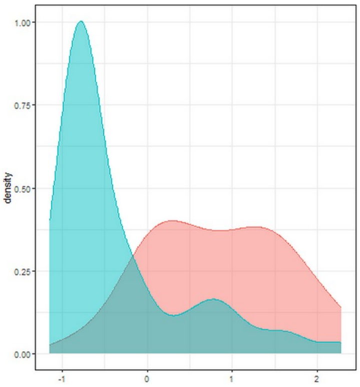


**CPTAC3GDC_UCEC, AUC=0.91**

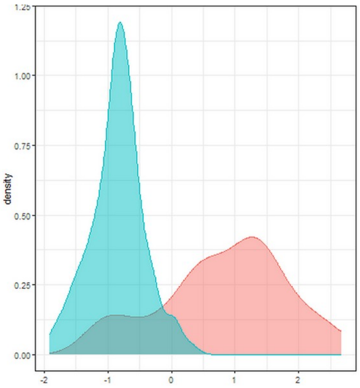


**Heaton_ACC, AUC=0.85**

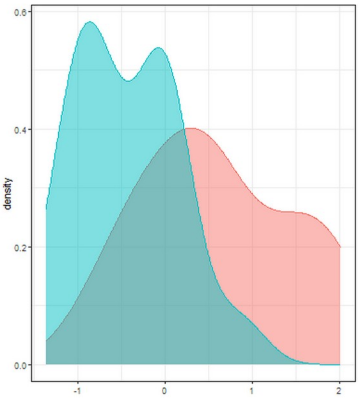


**Assie_ACC, AUC=0.8**

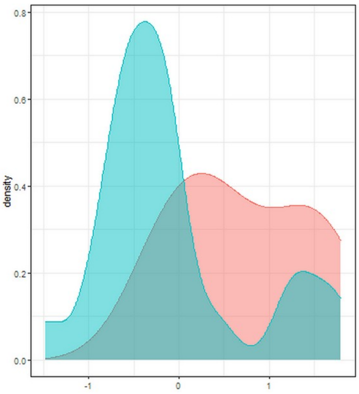


Multicancer signature expression (Z-score transformed)

| | | |
| --- | --- | --- |
| **TCGA, Chiang, CPTAC3GDC, Assie:** | CTNNB1 mutant | CTNNB1 wt |
| **Heaton:** | Nuclear β-Catenin | Membrane β-Catenin |

**Supplementary Figure 5. Principal component analyses on six ACC transcriptomic datasets, after Z-score normalization.** Each point is a tumor from any of the six ACC transcriptomes. The distribution of data points in the principal component analysis is based on their mRNA expression profiles, after Z-score normalization. **A.** Data points are colored by dataset of origin, technology or microarray platform, to verify whether batch effects from these variables are still present after Z-score normalization. **B.** Data points are colored by Wnt/β-catenin pathway activation status based on known mutations or β-catenin protein nuclear accumulation (left panel), continuous values of signature expression (middle panel) or signature expression discretized by tertiles (right panel). Note that the left panel reports fewer points because the information on CTNNB1 mutations or β-catenin protein localization was available for only a subset of samples.

**A.**

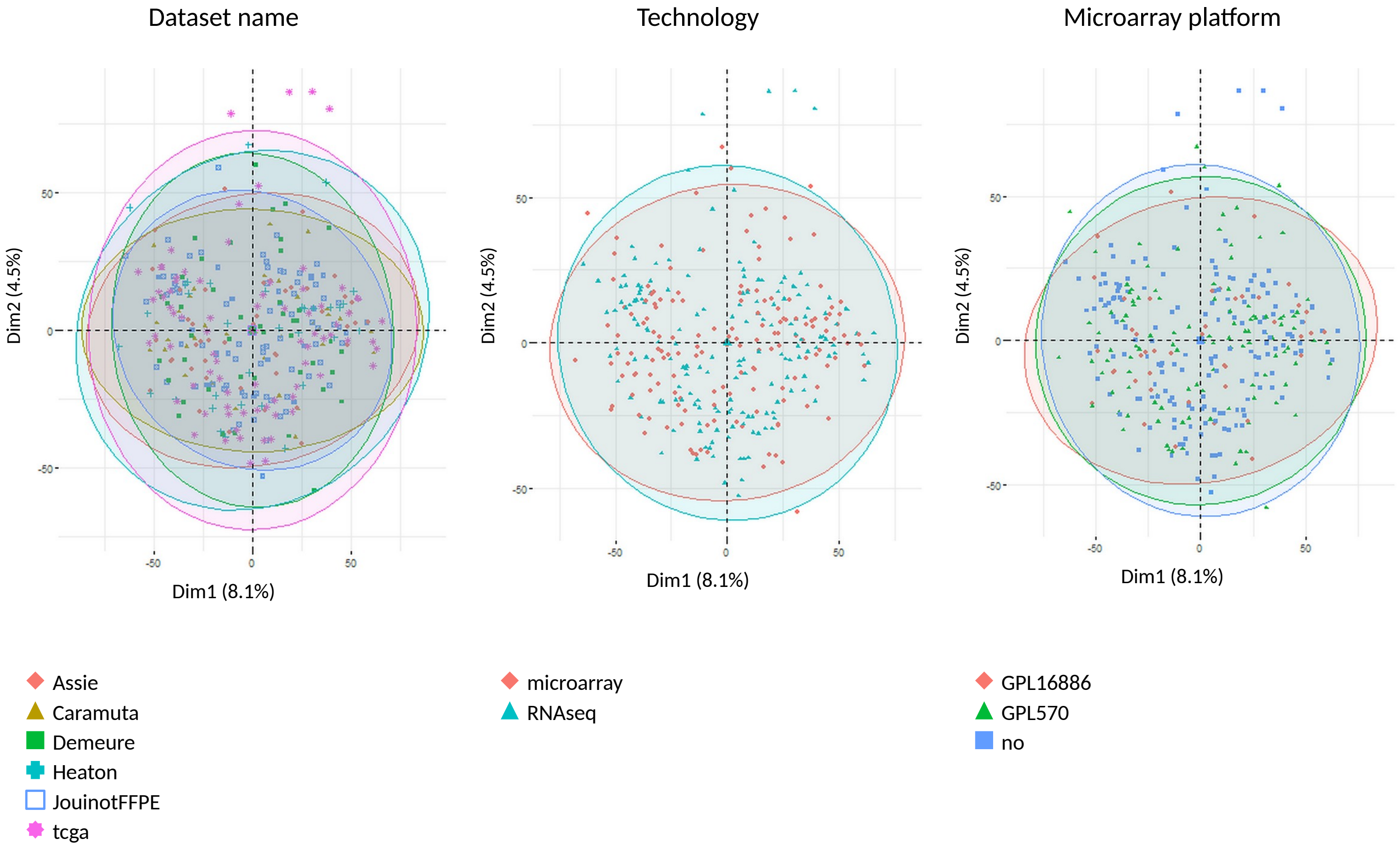

**B.**

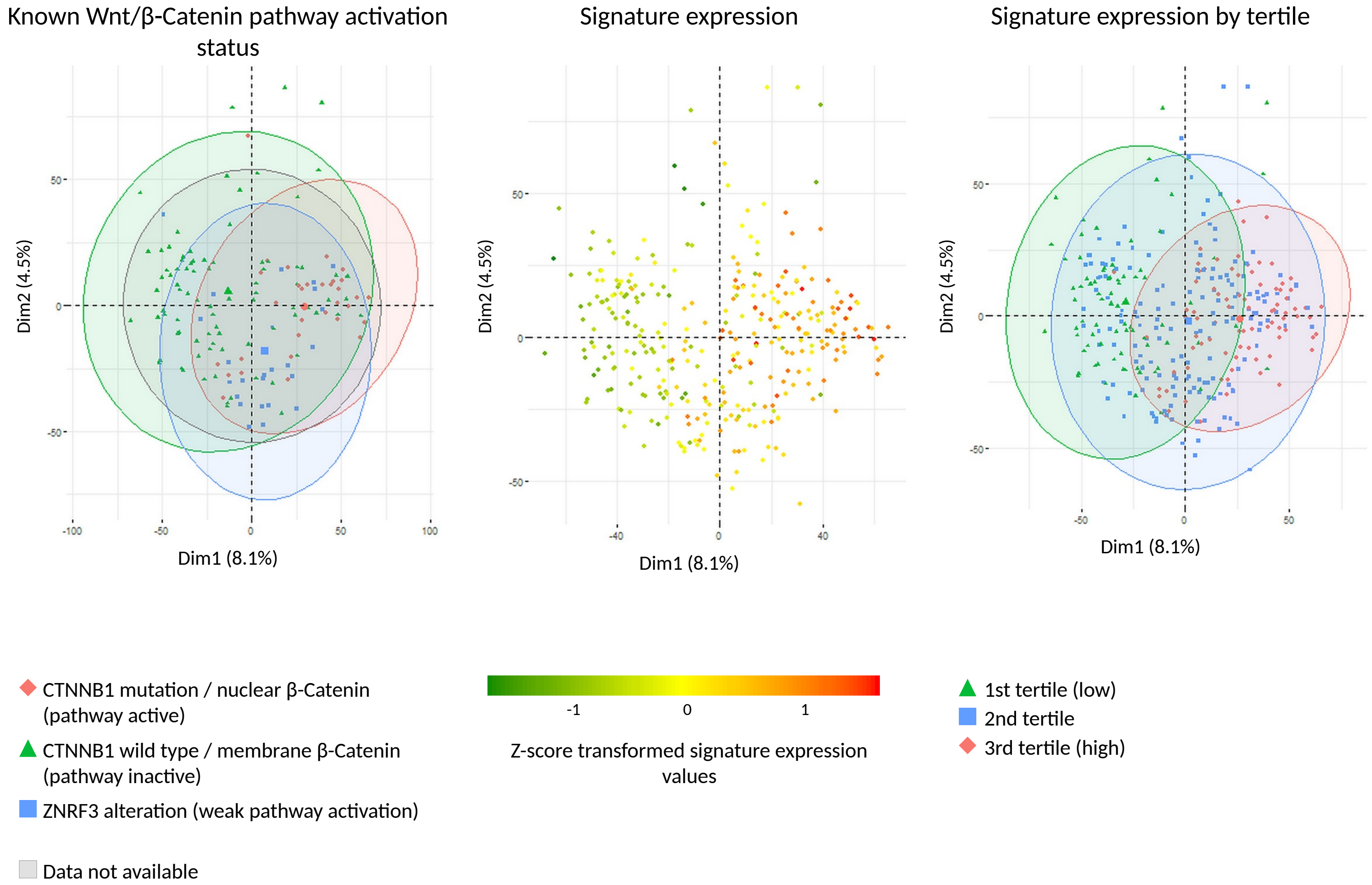

Known Wnt/β-Catenin pathway activation status
Dim2 (4.5%)
50
0
-50
-100
-50
0
50
100
Dim1 (8.1%)
CTNNB1 mutation / nuclear β-Catenin (pathway active)
CTNNB1 wild type / membrane β-Catenin (pathway inactive)
ZNRF3 alteration (weak pathway activation)
Data not available
Signature expression
Dim2 (4.5%)
50
0
-50
-40
0
40
Dim1 (8.1%)
-1
0
1
Z-score transformed signature expression values
Signature expression by tertile
Dim2 (4.5%)
50
0
-50
-50
0
50
Dim1 (8.1%)
1st tertile (low)
2nd tertile
3rd tertile (high)

**Supplementary Figure 6. MYC upregulation and transcriptional activity in association with Wnt/β-catenin pathway activation. A.** MYC mRNA expression in ACCs, ACAs and normal adrenals, with signature expression levels. **B.** Boxplot representing MYC mRNA expression in H295R cells (Lefevre dataset) with constitutive β-Catenin expression (*expressed*) or its inactivation by a doxycycline-inducible shRNA (*repressed*). P-values for the comparison between cells with active (*expressed*, *n=3*) versus inactive (*repressed*, *n=3*) Wnt/β-Catenin pathway were calculated by T test.

**C.** MYC mRNA expression measured by quantitative PCR in the H295R cell line with β-Catenin constitutive expression or inactivation by shRNA. H295R cells, stably expressing a pTer vector with a doxycycline-inducible shRNA targeting β-Catenin or an empty vector (control), were treated (+DOX) or not (-DOX) with doxycycline to control shRNA-mediated β-Catenin inactivation. **D.** Enrichment plots for MYC targets (top: “Hallmark MYC targets V1”; bottom: “Hallmark MYC targets V2”) from GSEA on genes ranked by their fold change of expression between tumors with CTNNB1 mutation (or with β-Catenin nuclear accumulation) and tumors with wild-type CTNNB1 (or with β-Catenin membrane localization). **E.** Enrichment plots for MYC targets (left: “Hallmark MYC targets V1”; right: “Hallmark MYC targets V2”) from GSEA on genes ranked by their fold change of expression between H295R cells with constitutive expression or shRNA-mediated inactivation of β-catenin.

**A.**

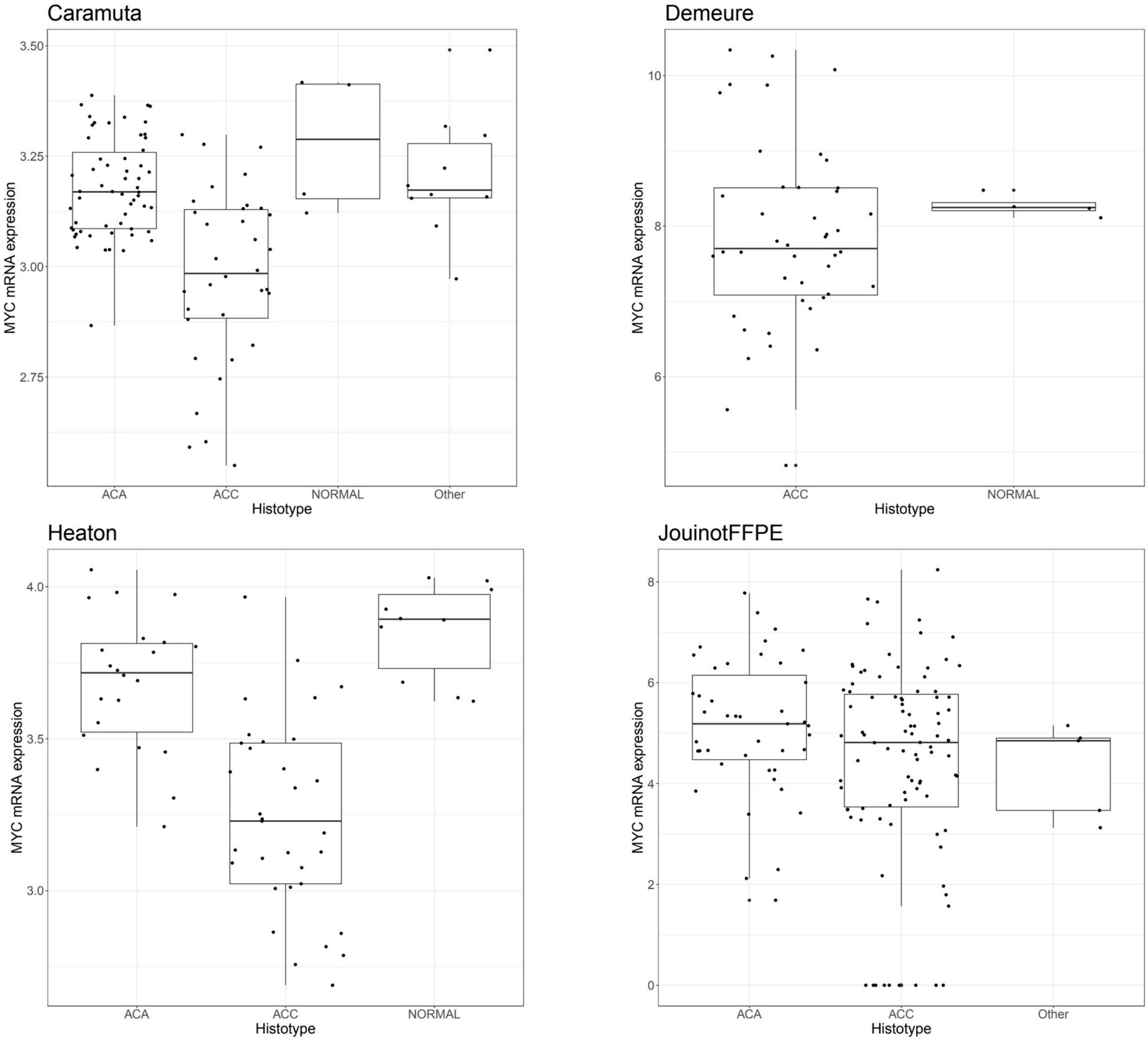

**B.**

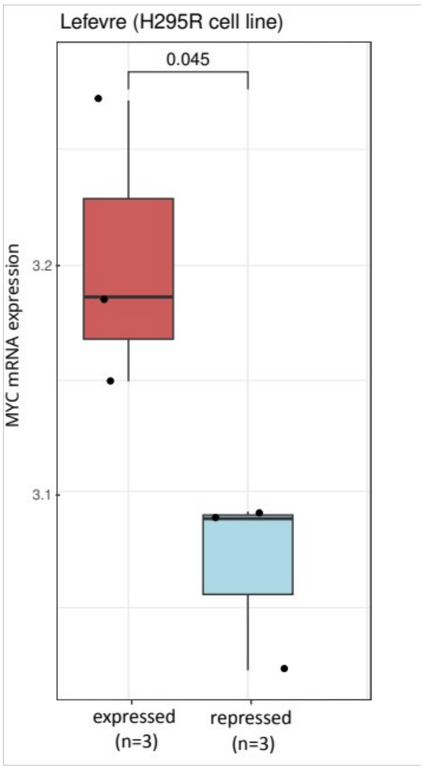

Lefevre (H295R cell line)
0.045
MYC mRNA expression
3.2
3.1
expressed
(n=3)
repressed
(n=3)


**C.**

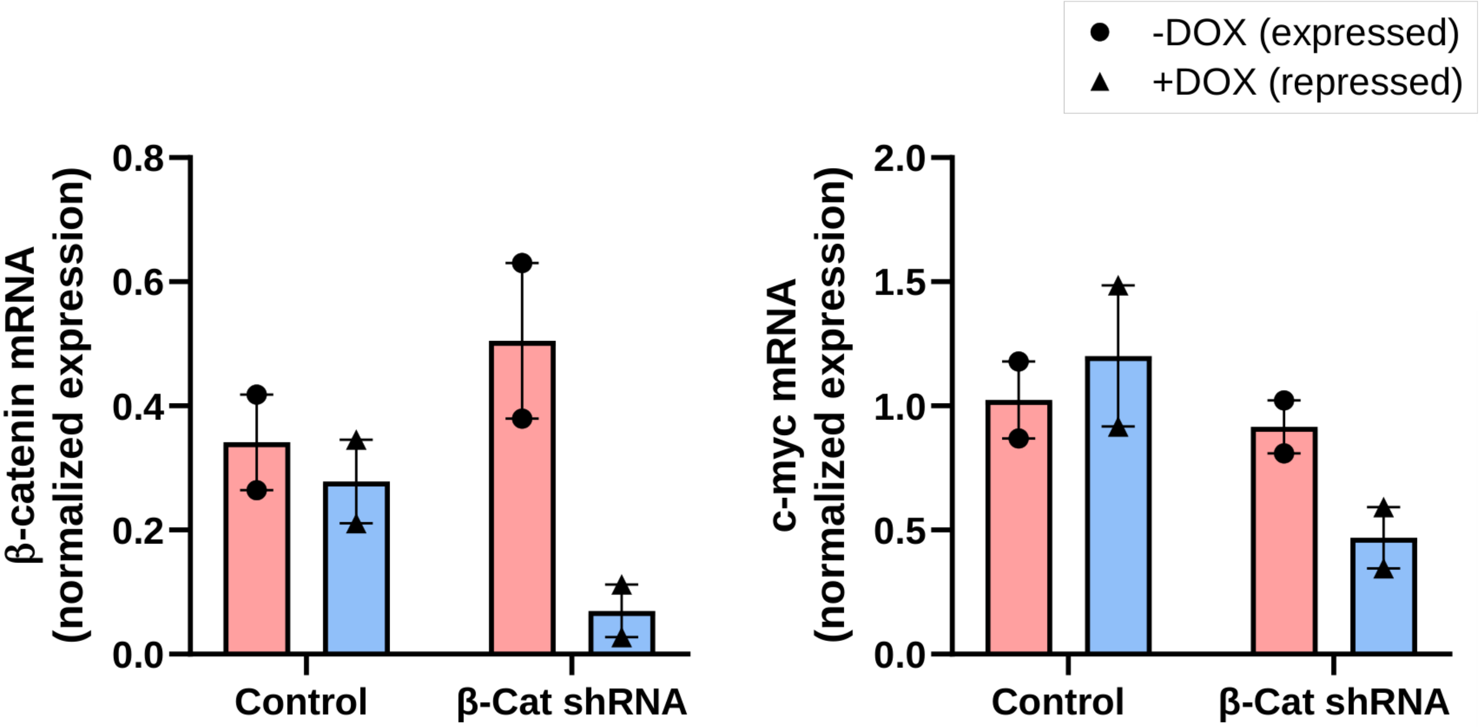

-DOX (expressed)
+DOX (repressed)
β-catenin mRNA
(normalized expression)
0.8
0.6
0.4
0.2
0.0
Control
β-Cat shRNA
c-myc mRNA
(normalized expression)
2.0
1.5
1.0
0.5
0.0
Control
β-Cat shRNA

**D.**

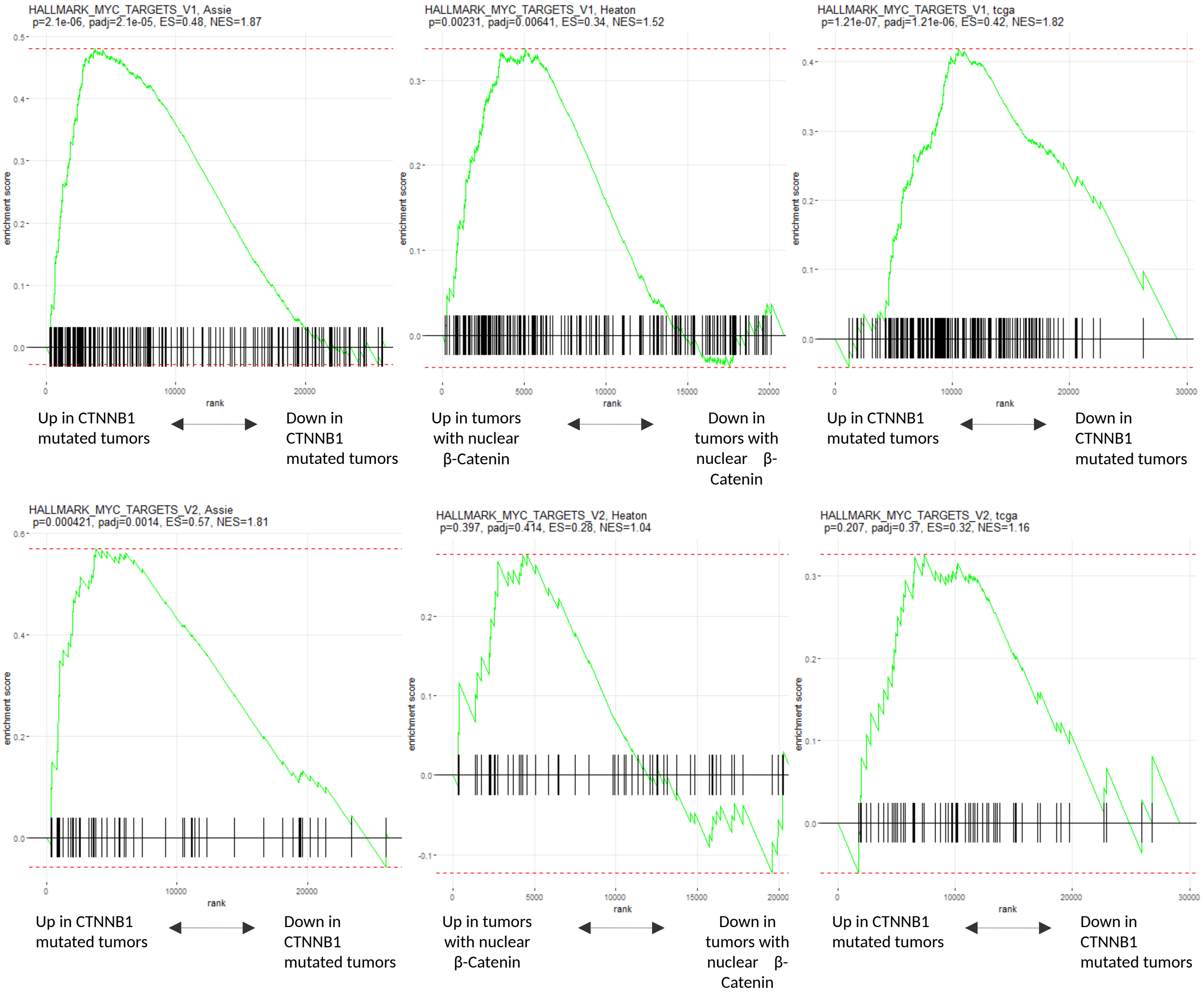


HALLMARK_MYC_TARGETS_V1, Assie
p=2.1e-06, padj=2.1e-05, ES=0.48, NES=1.87
enrichment score
0.5
0.4
0.3
0.2
0.1
0.0
0 10000 20000
rank
Up in CTNNB1 mutated tumors
Down in CTNNB1 mutated tumors
HALLMARK_MYC_TARGETS_V1, Heaton
p=0.00231, padj=0.00641, ES=0.34, NES=1.52
enrichment score
0.3
0.2
0.1
0.0
0 5000 10000 15000 20000
rank
Up in tumors with nuclear β-Catenin
Down in tumors with nuclear β-Catenin
HALLMARK_MYC_TARGETS_V1, tcga
p=1.21e-07, padj=1.21e-06, ES=0.42, NES=1.82
enrichment score
0.4
0.3
0.2
0.1
0.0
0 10000 20000 30000
rank
Up in CTNNB1 mutated tumors
Down in CTNNB1 mutated tumors
HALLMARK_MYC_TARGETS_V2, Assie
p=0.000421, padj=0.0014, ES=0.57, NES=1.81
enrichment score
0.6
0.4
0.2
0.0
0 10000 20000
rank
Up in CTNNB1 mutated tumors
Down in CTNNB1 mutated tumors
HALLMARK_MYC_TARGETS_V2, Heaton
p=0.397, padj=0.414, ES=0.28, NES=1.04
enrichment score
0.2
0.1
0.0
-0.1
0 5000 10000 15000 20000
rank
Up in tumors with nuclear β-Catenin
Down in tumors with nuclear β-Catenin
HALLMARK_MYC_TARGETS_V2, tcga
p=0.207, padj=0.37, ES=0.32, NES=1.16
enrichment score
0.3
0.2
0.1
0.0
0 10000 20000 30000
rank
Up in CTNNB1 mutated tumors
Down in CTNNB1 mutated tumors


**E.**

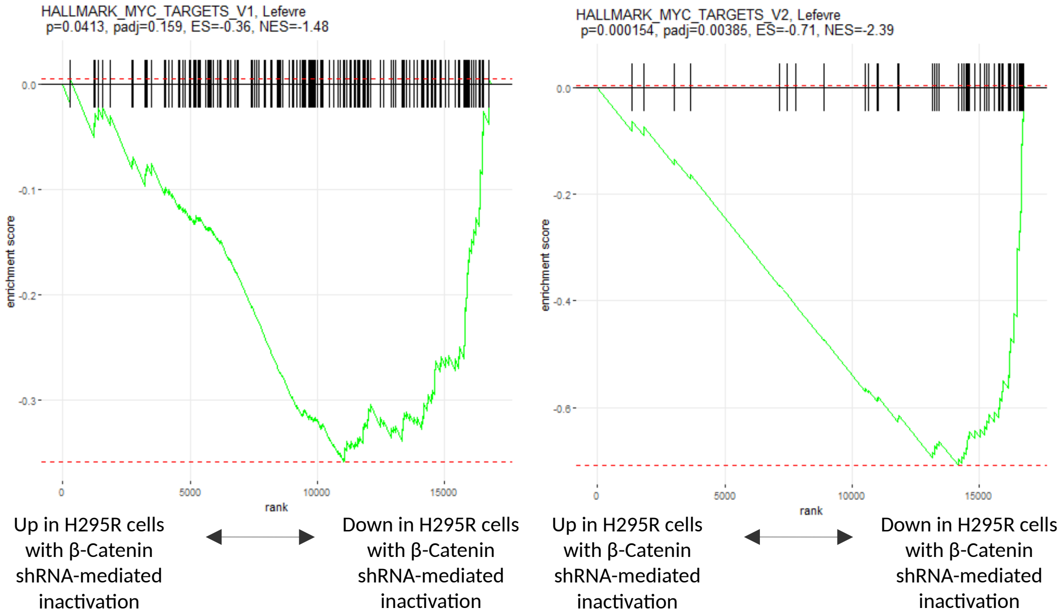


HALLMARK_MYC_TARGETS_V1, Lefevre
p=0.0413, padj=0.159, ES=-0.36, NES=-1.48
enrichment score
0.0
-0.1
-0.2
-0.3
0 5000 10000 15000
rank
Up in H295R cells with β-Catenin shRNA-mediated inactivation
Down in H295R cells with β-Catenin shRNA-mediated inactivation
HALLMARK_MYC_TARGETS_V2, Lefevre
p=0.000154, padj=0.00385, ES=-0.71, NES=-2.39
enrichment score
0.0
-0.2
-0.4
-0.6
0 5000 10000 15000
rank
Up in H295R cells with β-Catenin shRNA-mediated inactivation
Down in H295R cells with β-Catenin shRNA-mediated inactivation

**Supplementary Figure 7. Expression of immune-related response genes depending on Wnt/β-catenin pathway activation and cortisol secretion. A.** Expression of inflammatory response genes in six ACC bulk transcriptomic datasets, merged after Z-score transformation. The inflammatory response genes shown are those contributing most to the negative enrichment of inflammatory response pathways associated with Wnt/β-catenin pathway activation (*e.g.*, genes from the Hallmark “Inflammatory Response” gene set in the leading edge of the negative enrichment identified by GSEA on genes ranked by their correlation with the signature). Wnt/β-catenin pathway activation status, based on somatic alterations or β-catenin localization, is indicated above the heatmap when available. **B.** Normalized enrichment scores and adjusted p-values for immune-related gene sets from GSEA on genes ranked by their fold change in expression between tumors with CTNNB1 mutation (or β-catenin nuclear accumulation) and tumors with wild-type CTNNB1 (or β-catenin membrane localization), for the three transcriptomes for which this information was available. **C.** Boxplots showing the average expression of various immune-related gene sets in ACC tumors according to signature expression levels and the presence or absence of cortisol secretion. For each immune-related gene set, the genes considered are those contributing most to its negative enrichment associated with Wnt/β-catenin pathway activation in bulk transcriptomes (*e.g.*, genes from the corresponding Hallmark gene sets in the leading edge of the negative enrichment identified by GSEA on genes ranked by their correlation with the signature). Reported p-values were calculated using the Wilcoxon test.

**A.**

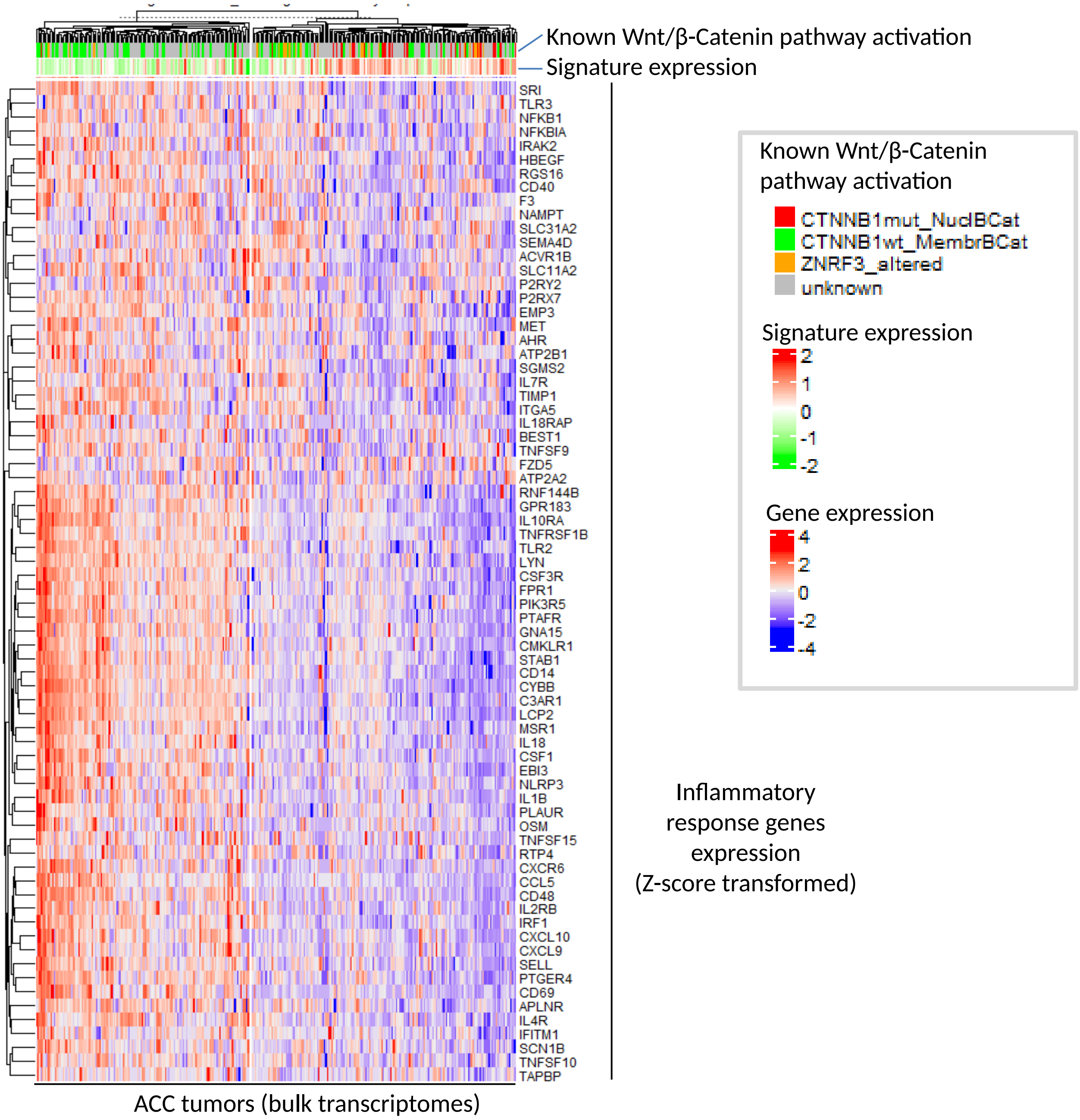

**B.**

Immune-related gene sets in GSEA on fold changes between CTNNB1-mutated (or nuclear β-catenin) and CTNNB1-wild-type (or membrane β-catenin) tumors

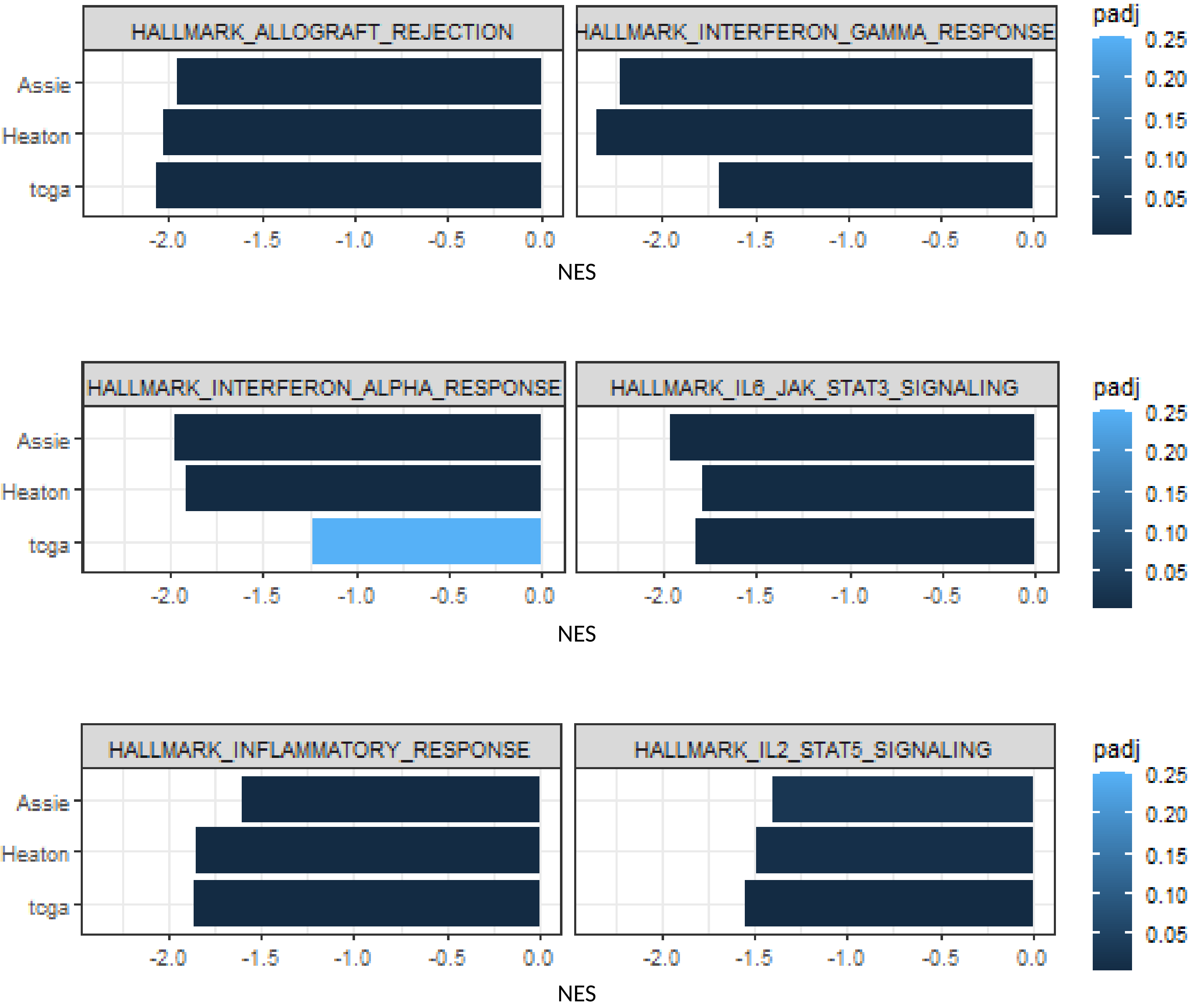

**C.**

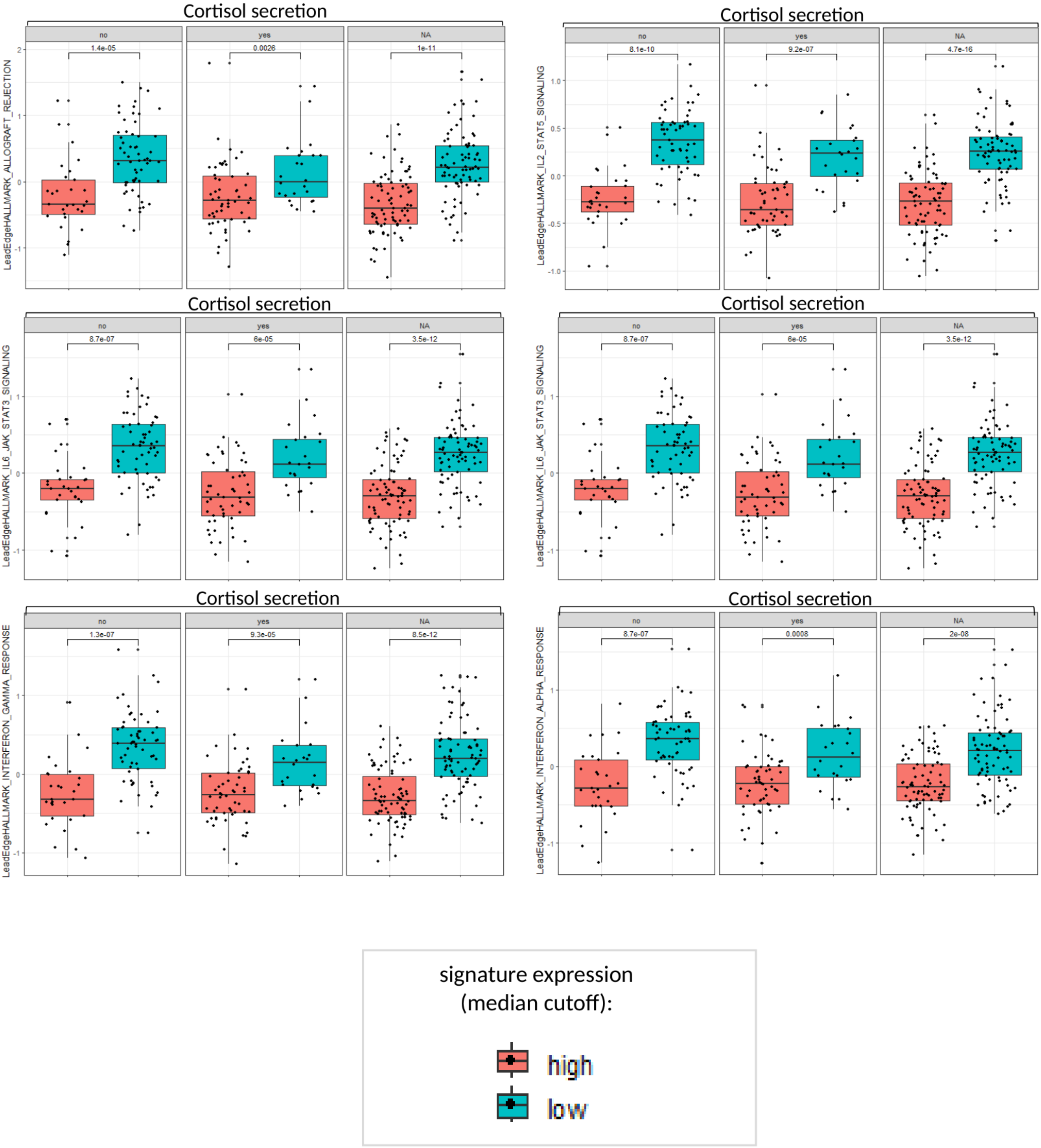

Cortisol secretion
LeadEdgeHALLMARK_ALLOGRAFT_REJECTION
2
1
0
-1
no
1.4e-05
yes
0.0026
NA
1e-11
Cortisol secretion
LeadEdgeHALLMARK_IL2_STAT5_SIGNALING
1.0
0.5
0.0
-0.5
-1.0
no
8.1e-10
yes
9.2e-07
NA
4.7e-16
Cortisol secretion
LeadEdgeHALLMARK_IL6_JAK_STAT3_SIGNALING
1
0
-1
no
8.7e-07
yes
6e-05
NA
3.5e-12
Cortisol secretion
LeadEdgeHALLMARK_IL6_JAK_STAT3_SIGNALING
1
0
-1
no
8.7e-07
yes
6e-05
NA
3.5e-12
Cortisol secretion
LeadEdgeHALLMARK_INTERFERON_GAMMA_RESPONSE
1
0
-1
no
1.3e-07
yes
9.3e-05
NA
8.5e-12
Cortisol secretion
LeadEdgeHALLMARK_INTERFERON_ALPHA_RESPONSE
1
0
-1
no
8.7e-07
yes
0.0008
NA
2e-08
signature expression
(median cutoff):
high
low

**Supplementary Figure 8. Expression of novel candidate β-catenin targets in ACC tumors.** Expression levels were compared between tumors with CTNNB1 mutation and tumors with wild-type CTNNB1 (Assie and TCGA datasets), between tumors with β-catenin nuclear accumulation or with β-catenin membrane localization (Heaton dataset), and between H295R cells with constitutive Wnt/β-catenin pathway activation or β-catenin expression inactivation (Lefevre dataset). Raw p-values representing the statistical significance of expression were calculated using the Wilcoxon test in the Assie, Heaton, and TCGA datasets and a t-test in the Lefevre dataset (n=3).

#### ABR

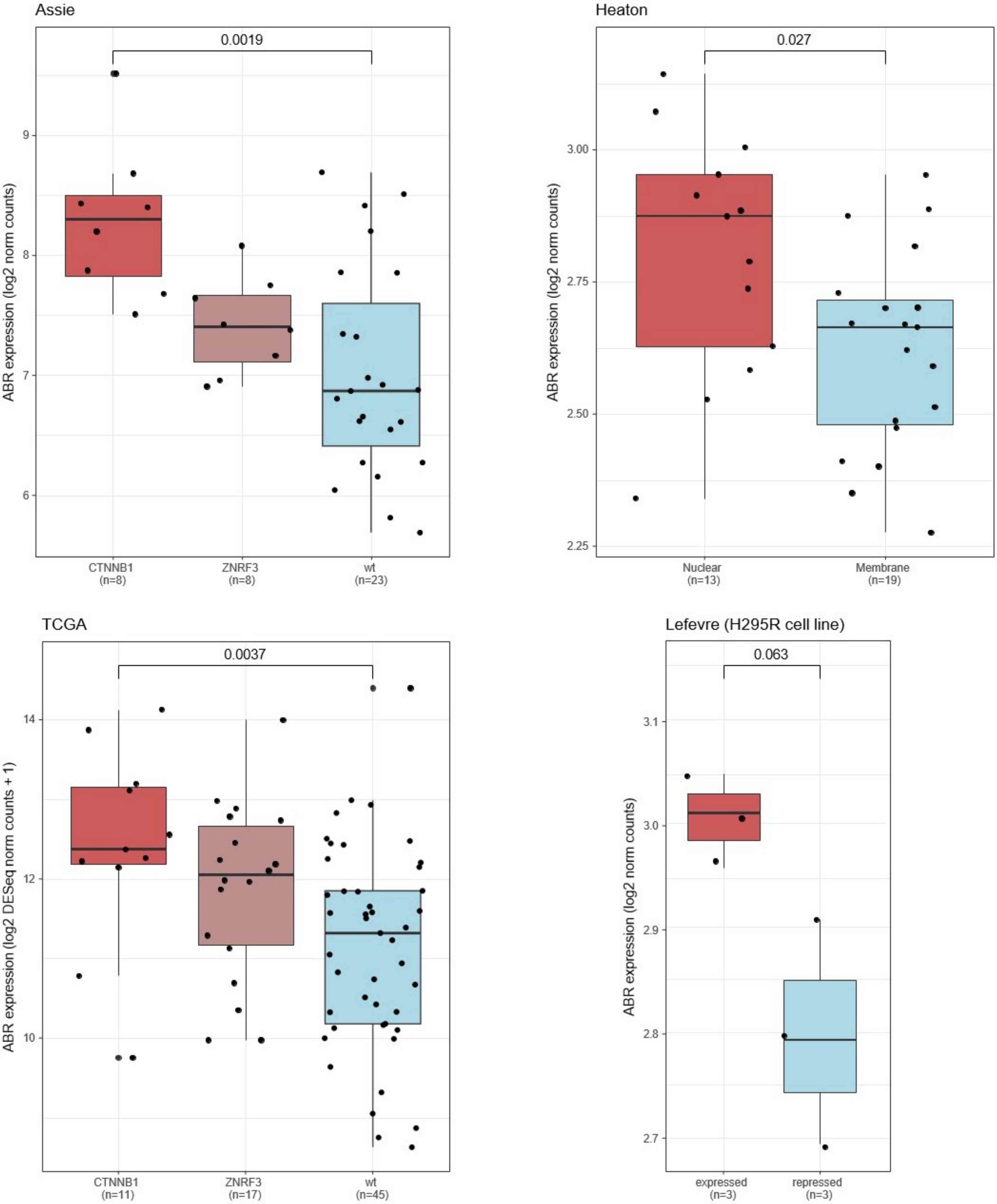

### CDK6

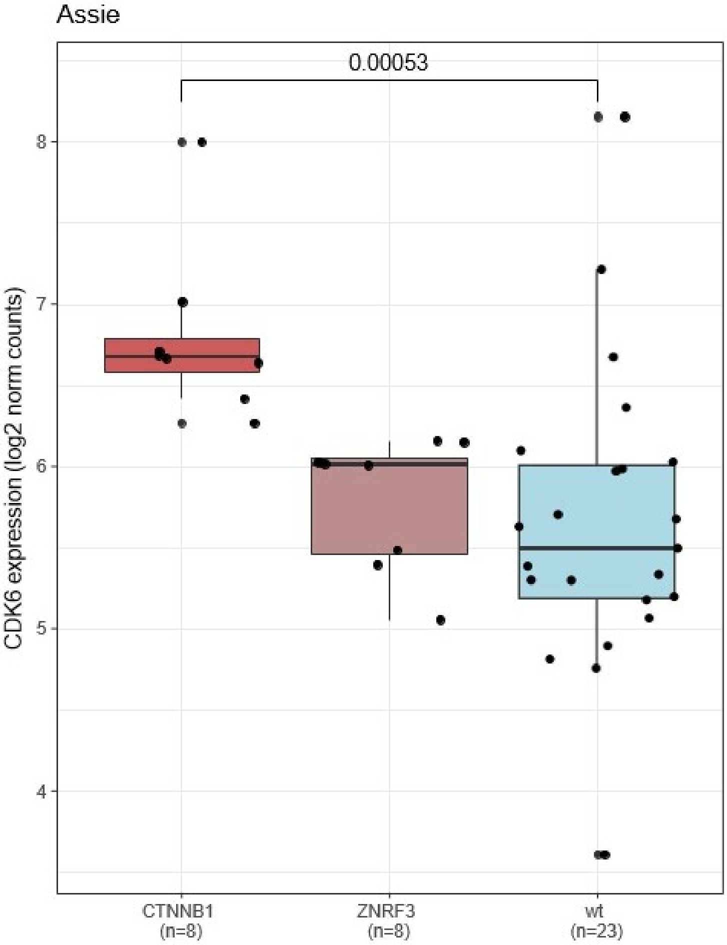

Assie
0.00053
CDK6 expression (log2 norm counts)
8
7
6
5
4
CTNNB1 (n=8)
ZNRF3 (n=8)
wt (n=23)


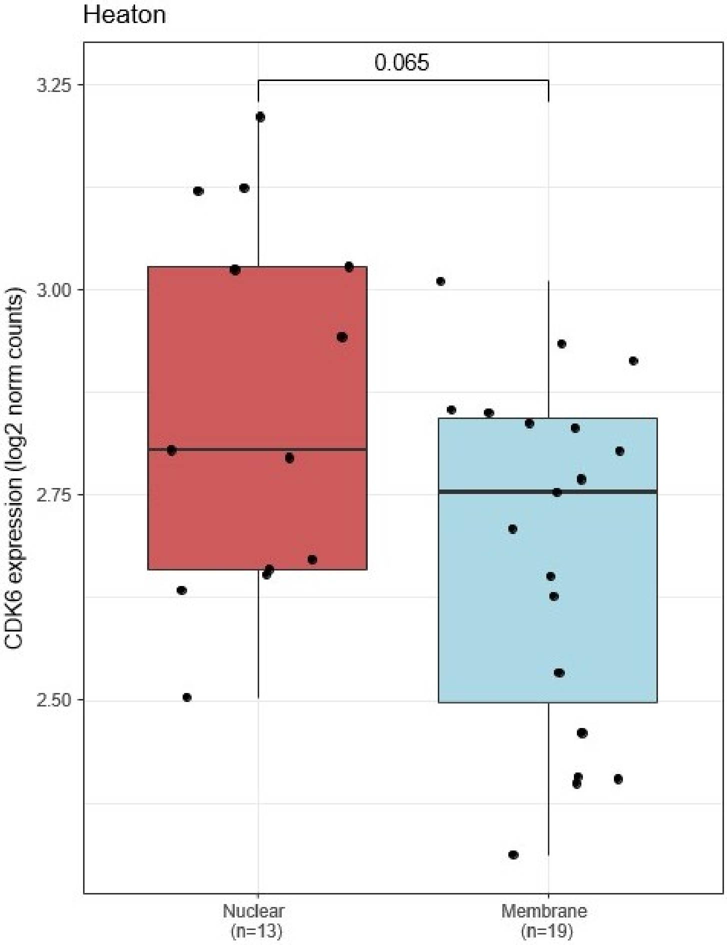

Heaton
0.065
CDK6 expression (log2 norm counts)
3.25
3.00
2.75
2.50
Nuclear (n=13)
Membrane (n=19)


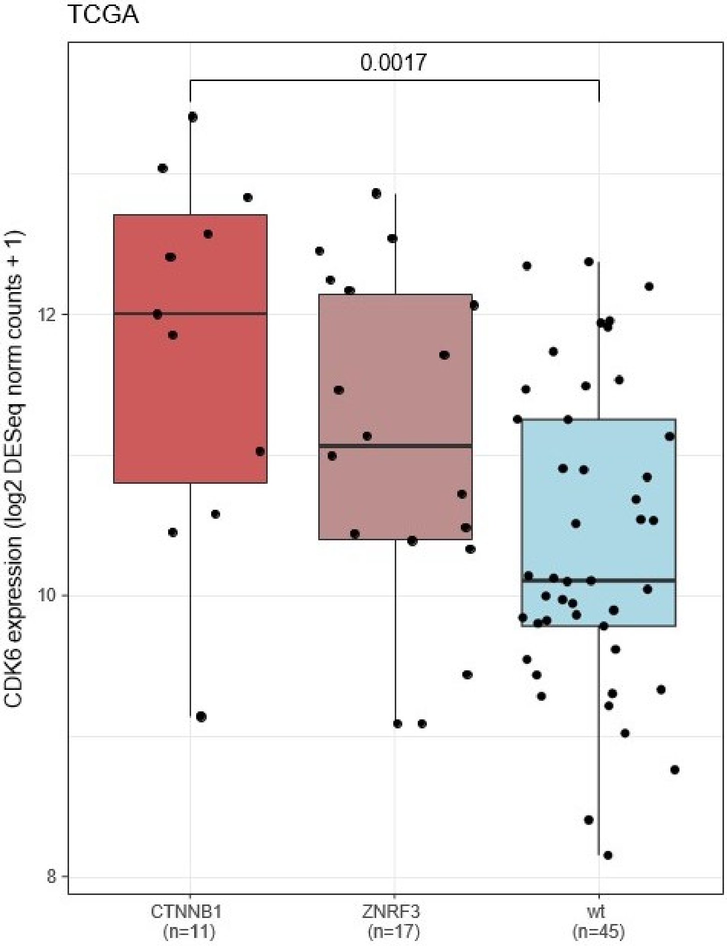

TCGA
0.0017
CDK6 expression (log2 DESeq norm counts + 1)
12
10
8
CTNNB1 (n=11)
ZNRF3 (n=17)
wt (n=45)


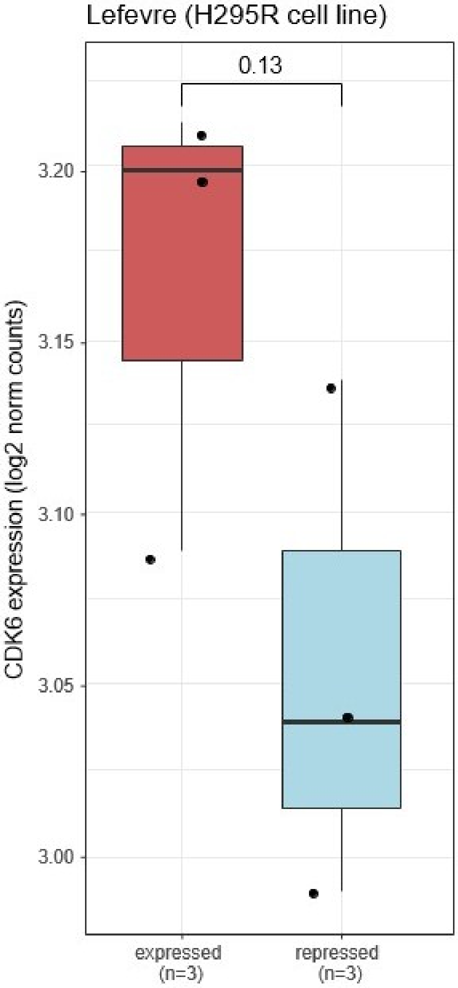

Lefevre (H295R cell line)
0.13
CDK6 expression (log2 norm counts)
3.20
3.15
3.10
3.05
3.00
expressed (n=3)
repressed (n=3)

### DACH1

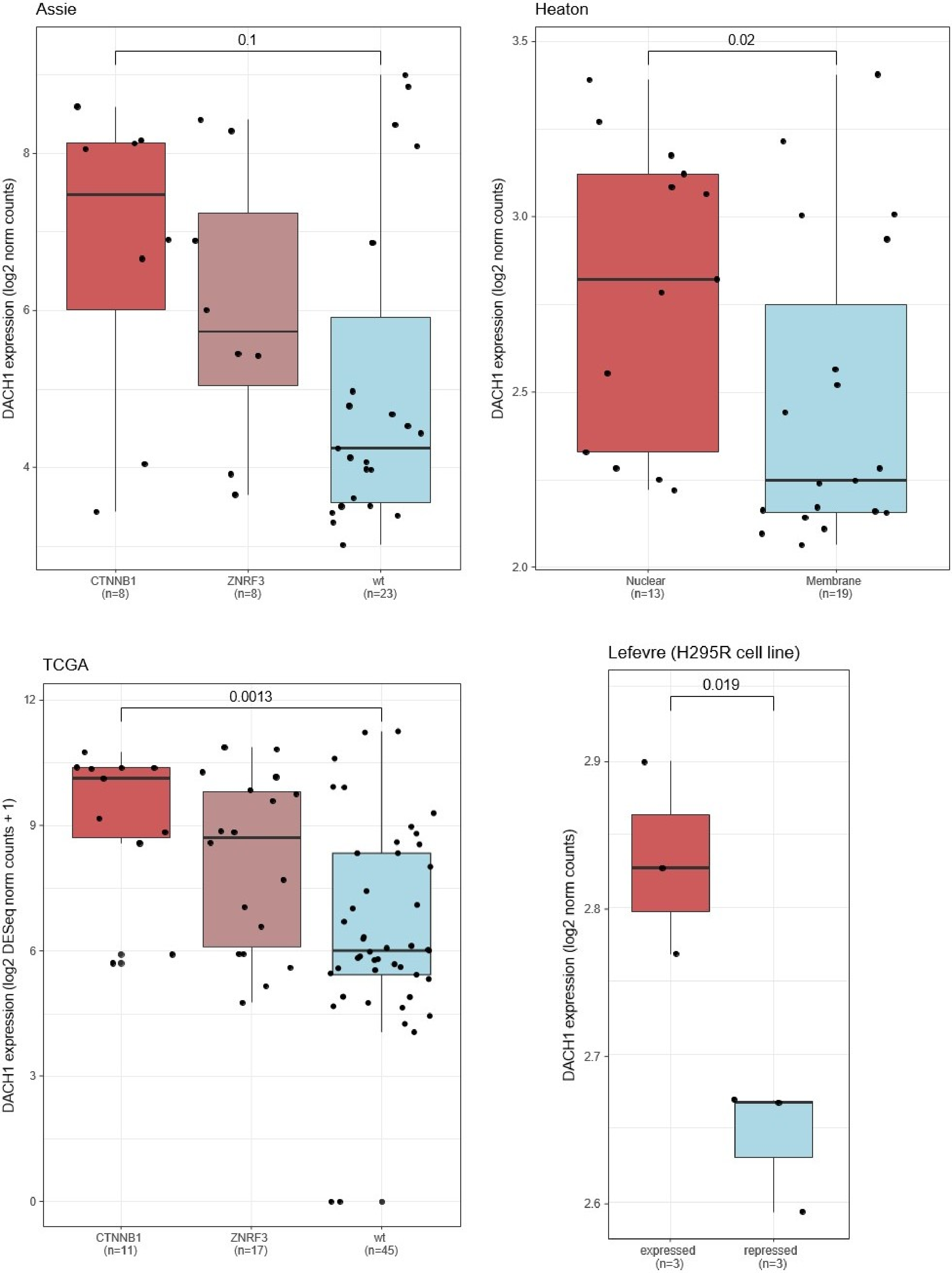

Assie
DACH1 expression (log2 norm counts)
0.1
8
6
4
CTNNB1 (n=8)
ZNRF3 (n=8)
wt (n=23)
Heaton
DACH1 expression (log2 norm counts)
0.02
3.5
3.0
2.5
2.0
Nuclear (n=13)
Membrane (n=19)
TCGA
DACH1 expression (log2 DESeq norm counts + 1)
0.0013
12
9
6
3
0
CTNNB1 (n=11)
ZNRF3 (n=17)
wt (n=45)
Lefevre (H295R cell line)
DACH1 expression (log2 norm counts)
0.019
2.9
2.8
2.7
2.6
expressed (n=3)
repressed (n=3)

### EFNA3

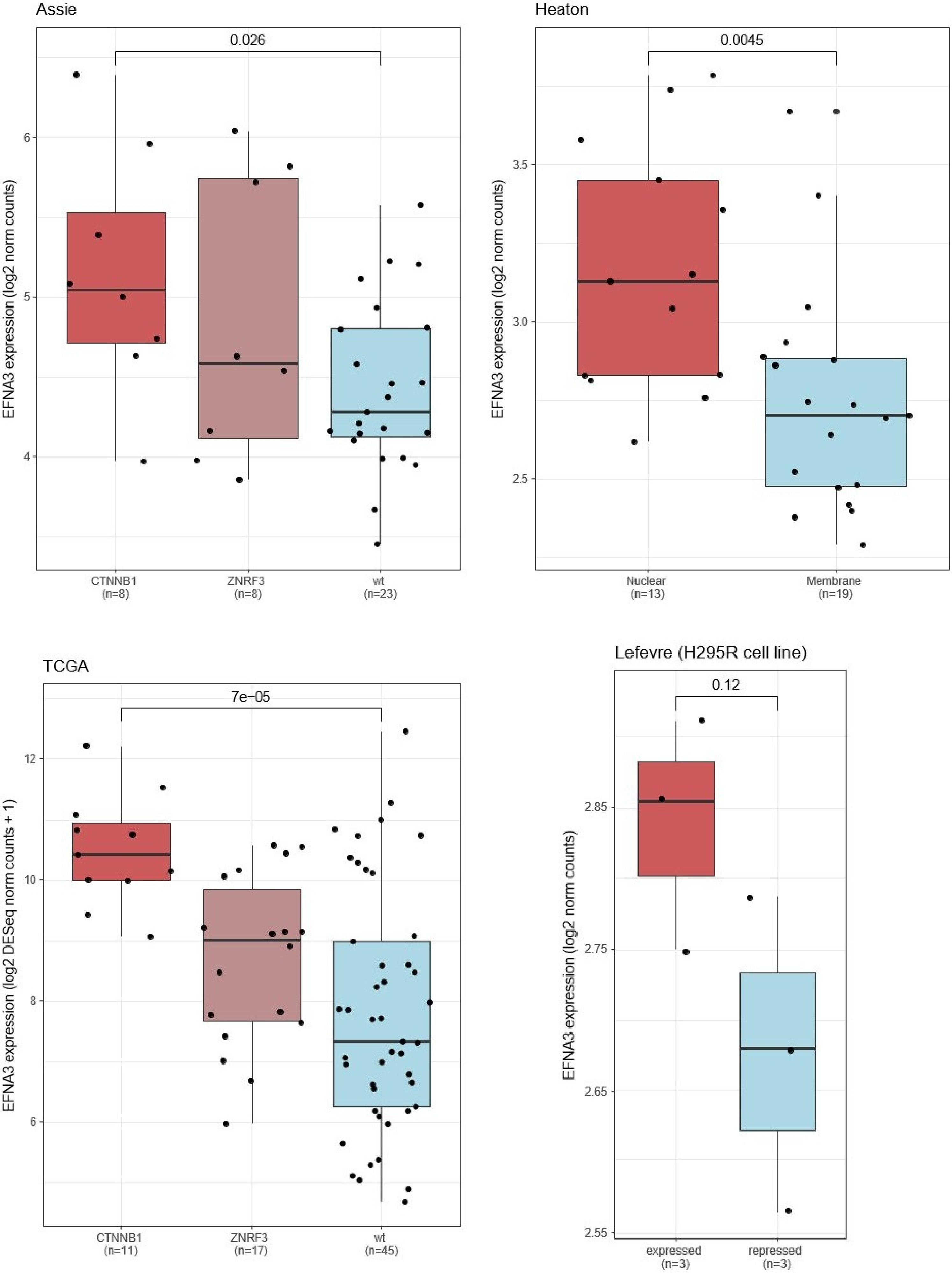

Assie
0.026
EFNA3 expression (log2 norm counts)
6
5
4
CTNNB1 (n=8)
ZNRF3 (n=8)
wt (n=23)
Heaton
0.0045
EFNA3 expression (log2 norm counts)
3.5
3.0
2.5
Nuclear (n=13)
Membrane (n=19)
TCGA
7e−05
EFNA3 expression (log2 DESeq norm counts + 1)
12
10
8
6
CTNNB1 (n=11)
ZNRF3 (n=17)
wt (n=45)
Lefevre (H295R cell line)
0.12
EFNA3 expression (log2 norm counts)
2.85
2.75
2.65
2.55
expressed (n=3)
repressed (n=3)

### FAM169A

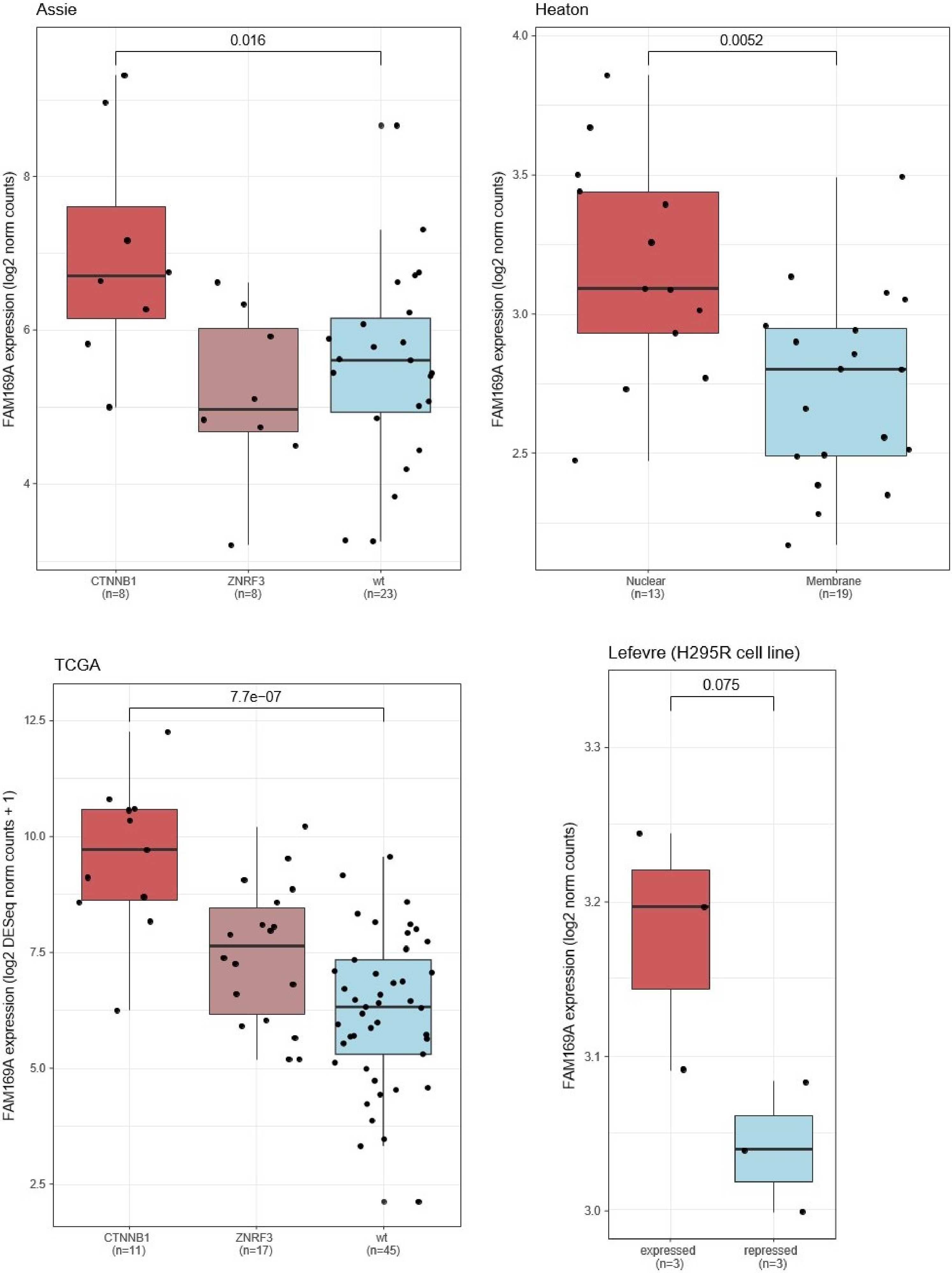

Assie
0.016
FAM169A expression (log2 norm counts)
8
6
4
CTNNB1 (n=8)
ZNRF3 (n=8)
wt (n=23)
Heaton
0.0052
FAM169A expression (log2 norm counts)
4.0
3.5
3.0
2.5
Nuclear (n=13)
Membrane (n=19)
TCGA
7.7e−07
FAM169A expression (log2 DESeq norm counts + 1)
12.5
10.0
7.5
5.0
2.5
CTNNB1 (n=11)
ZNRF3 (n=17)
wt (n=45)
Lefevre (H295R cell line)
0.075
FAM169A expression (log2 norm counts)
3.3
3.2
3.1
3.0
expressed (n=3)
repressed (n=3)

### JARID2

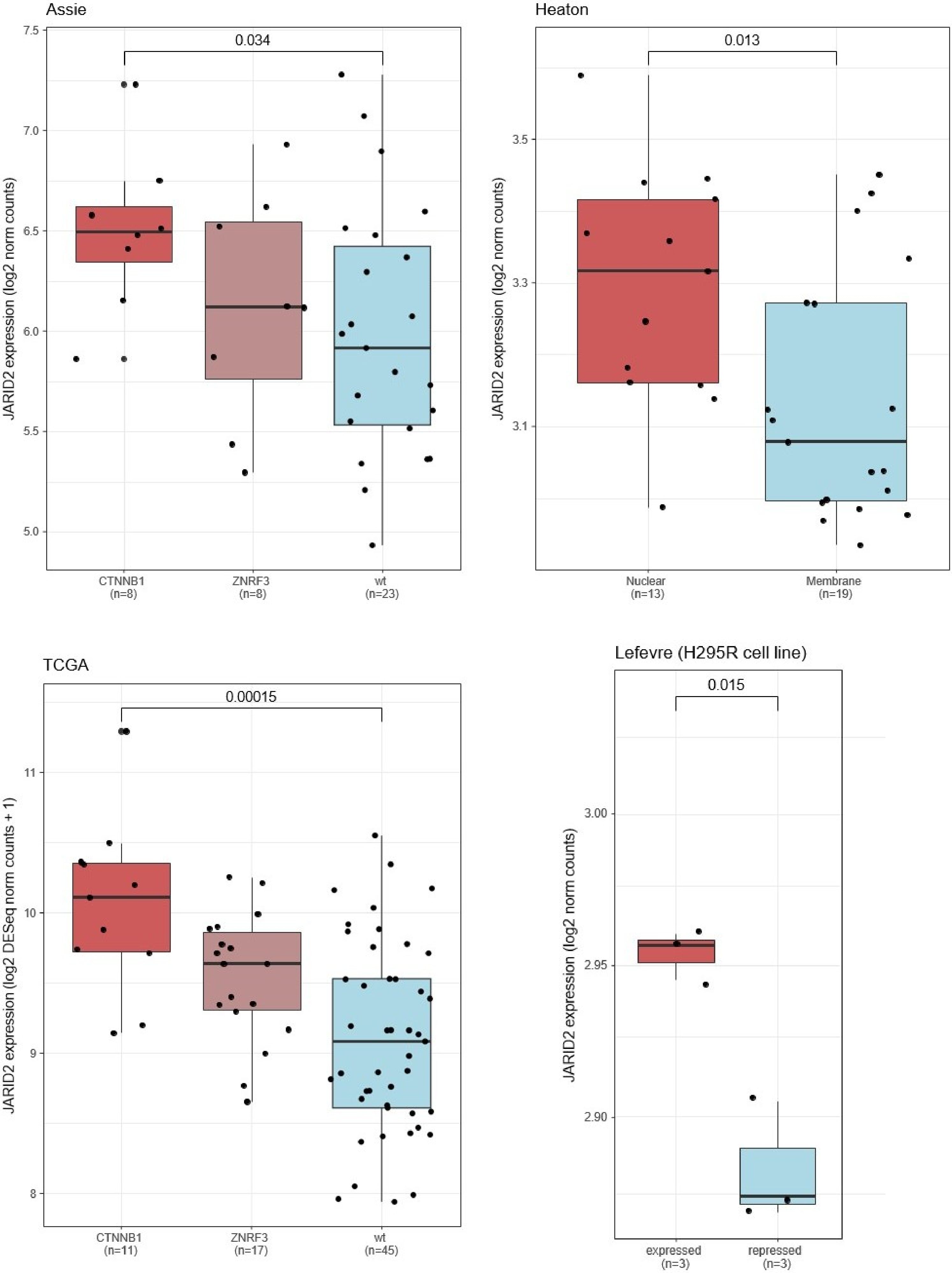

Assie
JARID2 expression (log2 norm counts)
7.5
7.0
6.5
6.0
5.5
5.0
0.034
CTNNB1 (n=8)
ZNRF3 (n=8)
wt (n=23)
Heaton
JARID2 expression (log2 norm counts)
3.5
3.3
3.1
0.013
Nuclear (n=13)
Membrane (n=19)
TCGA
JARID2 expression (log2 DESeq norm counts + 1)
11
10
9
8
0.00015
CTNNB1 (n=11)
ZNRF3 (n=17)
wt (n=45)
Lefevre (H295R cell line)
JARID2 expression (log2 norm counts)
3.00
2.95
2.90
0.015
expressed (n=3)
repressed (n=3)

### LTBP1

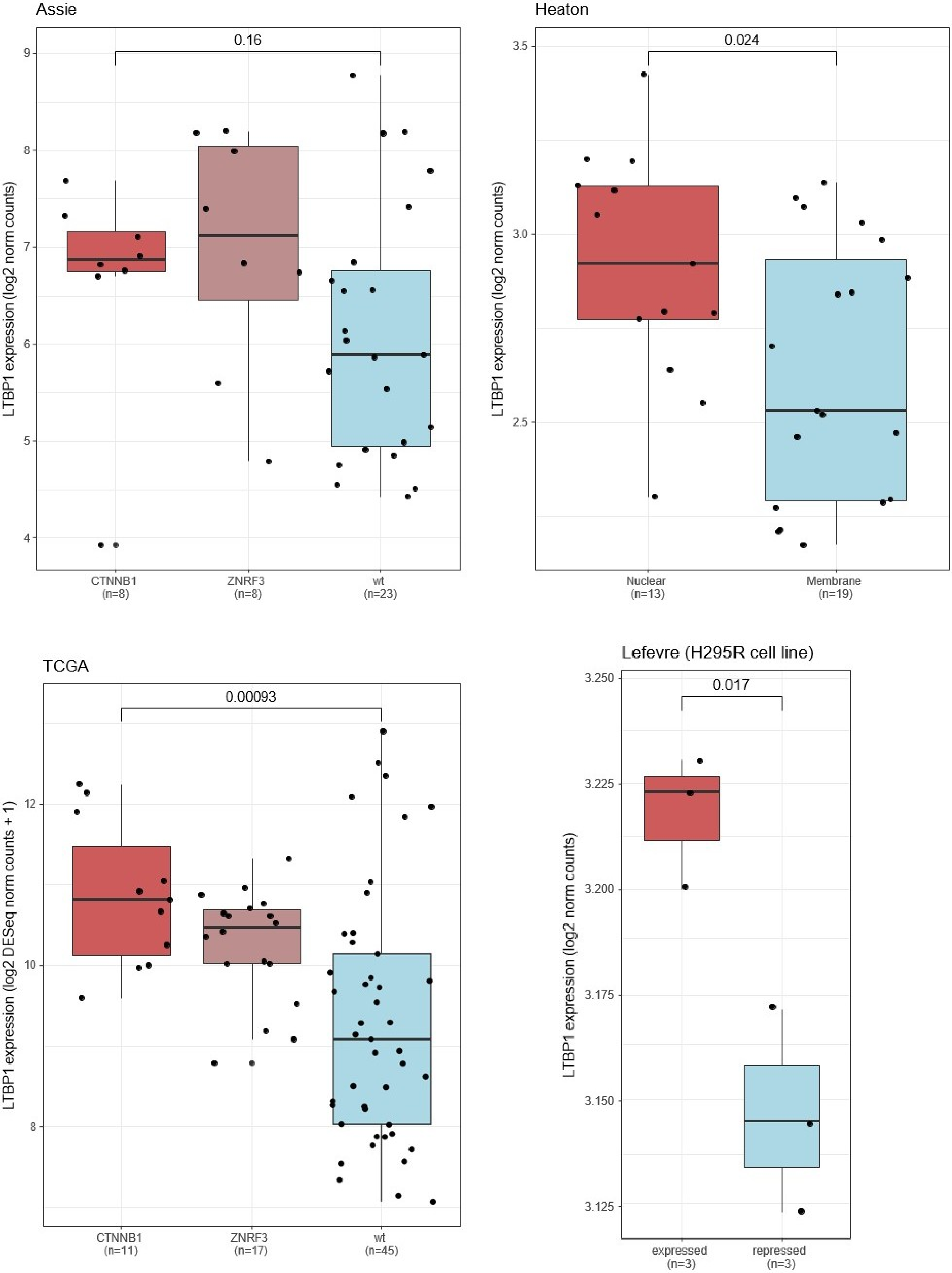

Assie
0.16
LTBP1 expression (log2 norm counts)
9
8
7
6
5
4
CTNNB1 (n=8)
ZNRF3 (n=8)
wt (n=23)
Heaton
0.024
LTBP1 expression (log2 norm counts)
3.5
3.0
2.5
Nuclear (n=13)
Membrane (n=19)
TCGA
0.00093
LTBP1 expression (log2 DESeq norm counts + 1)
12
10
8
CTNNB1 (n=11)
ZNRF3 (n=17)
wt (n=45)
Lefevre (H295R cell line)
0.017
LTBP1 expression (log2 norm counts)
3.250
3.225
3.200
3.175
3.150
3.125
expressed (n=3)
repressed (n=3)

### SYTL2

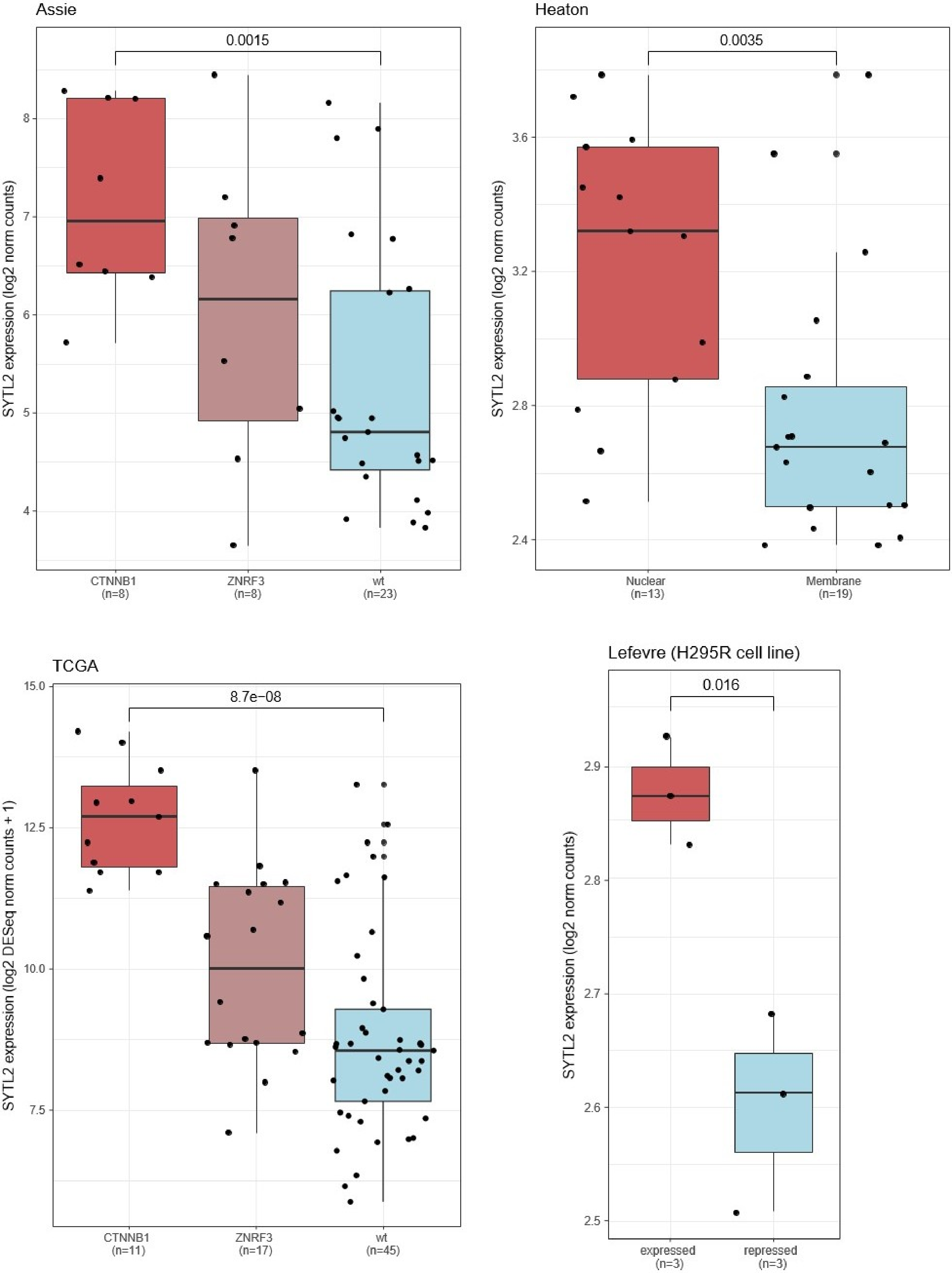

Assie
0.0015
SYTL2 expression (log2 norm counts)
8
7
6
5
4
CTNNB1 (n=8)
ZNRF3 (n=8)
wt (n=23)
Heaton
0.0035
SYTL2 expression (log2 norm counts)
3.6
3.2
2.8
2.4
Nuclear (n=13)
Membrane (n=19)
TCGA
8.7e−08
SYTL2 expression (log2 DESeq norm counts + 1)
15.0
12.5
10.0
7.5
CTNNB1 (n=11)
ZNRF3 (n=17)
wt (n=45)
Lefevre (H295R cell line)
0.016
SYTL2 expression (log2 norm counts)
2.9
2.8
2.7
2.6
2.5
expressed (n=3)
repressed (n=3)
